# Astrocytic aconitase 1 (*ACO1*) expression declines with the progression of Alzheimer’s disease neuropathology across ten regions of the human cerebral cortex

**DOI:** 10.64898/2026.12.19.775465

**Authors:** Bruna Klippel Ferreira, Patricia Fernanda Schuck, Gustavo Costa Ferreira, Hércules Rezende Freitas

## Abstract

We previously found that astrocytic expression of *ACO1*, the gene encoding cytosolic aconitase, which converts citrate into isocitrate, declines with the progression of Alzheimer’s disease (AD) neuropathology in the middle temporal gyrus (MTG). Here, we asked whether this decline extends across the cerebral cortex. To this end, we used the Seattle Alzheimer’s Disease Brain Cell Atlas (SEA-AD) Multiregion dataset, which added single-nucleus RNA sequencing (snRNA-seq) data from nine further regions of the same donors. We analyzed 6.0 million nuclei from 84 donors spanning the full range of AD neuropathology, from none to high. Each donor contributed to up to ten regions. Twenty-six genes of citrate transport and metabolism were studied and each individual gene was related to region-specific scores of neuropathological progression with a donor-level mixed model. Astrocytic *ACO1* declined as pathology advanced (*β* = −1.06 SD per score unit, *p* = 7.0 × 10^−5^). Out of the 26 genes tested in astrocytes, ACO1 was the only astrocytic gene to pass correction for multiple testing (false discovery rate < 0.05), its estimate was negative in all ten regions, and the decline persisted in every abundant astrocyte subtype and in nucleus-level models. Within-region significance was limited to MTG, the region with the most donors, which was estimated to reflect statistical power. *GLUD1* (glutamate dehydrogenase) and *MDH1* (cytosolic malate dehydrogenase) declined in the same direction with weaker evidence. *SLC13A5*, which encodes the sodium-coupled citrate transporter NaCT, was enriched in astrocytes but showed no detectable change. Independently of disease stage, *ACO1* covaried across donors with *GOT1* (cytosolic aspartate aminotransferase) and, less consistently, with the iron sensor *FBXL5*. Because *ACO1* also encodes iron regulatory protein 1, which controls cellular iron uptake and storage, these findings point to a loss of iron-regulatory capacity in astrocytes as AD advances, a hypothesis that requires protein and activity measurements.

## 1. Introduction

Citrate serves as a metabolic hub in brain metabolism. It is formed in mitochondria, where citrate synthase (EC 2.3.3.1) condenses acetyl-CoA with oxaloacetate in the tricarboxylic acid (TCA) cycle. Citrate can be converted into isocitrate by mitochondrial aconitase (*ACO2*; EC 4.2.1.3) or be exported to the cytosol by solute carriers. There it may inhibit phosphofructokinase-1 and consequently slow down glycolysis [1], or it may be cleaved by ATP-citrate lyase (ACLY; EC 2.3.3.8) into oxaloacetate and acetyl-CoA. In the cytosol, this acetyl-CoA is used for lipid synthesis, whereas acetyl-CoA produced by ACLY in the nucleus supports histone acetylation [2, 3]. Alternatively, cytosolic aconitase, which is encoded by *ACO1*, converts citrate into isocitrate, as ACO2 does in mitochondria. Cytosolic aconitase is a bifunctional protein. With an intact [4Fe-4S] cluster it catalyzes this reaction. When the cluster is lost, as under iron deficiency, oxidative stress or after phosphorylation, the protein becomes iron regulatory protein 1 (IRP1). IRP1 binds iron-responsive elements in the transcripts that encode ferritin and the transferrin receptor, controlling cellular iron storage and uptake [4, 5, 6].

Citrate also crosses the plasma membrane in both directions. Although citrate can be synthesized in both astrocytes and neurons depending on the metabolic status [7], cultured astrocytes synthesize and release larger amounts of citrate than neurons [8], and astrocytes are thought to be the main source of the high citrate concentration present in cerebrospinal fluid [9]. The sodium-coupled transporter NaCT, encoded by *SLC13A5*, is a high-affinity route for cellular uptake of extracellular citrate [10], and its deficiency causes severe neonatal epileptic encephalopathy [11, 12].

Astrocyte metabolism changes in Alzheimer’s disease (AD). Astrocytes differentiated from patient fibroblasts with sporadic and familial AD show mitochondrial and glycolytic deficits [13]. In human induced pluripotent stem cell-derived glia, the *APOE ε*4 allele disrupts lipid homeostasis [14]. Astrocytes also adopt transcriptionally distinct states with disease, such as the disease-associated astrocytes described in mouse models and in the aging human brain [15]. Single-nucleus transcriptomic studies of *post mortem* prefrontal and temporal cortex have resolved these changes by astrocyte subtype [16, 17, 18]. The Seattle Alzheimer’s Disease Brain Cell Atlas (SEA-AD) taxonomy, for example, divides cortical astrocytes into six transcriptomic supertypes, of which Astro 2 has a homeostatic profile [18]. In the middle temporal gyrus (MTG) of SEA-AD, we recently found that the fraction of astrocytic nuclei expressing *ACO1* declines across donors with Thal phase and CERAD score (*ρ* = −0.31 and −0.35). The same study found that *SLC13A5* transcripts are detected mainly in astrocytes, are concentrated in the Astro 2 supertype and show stable overall prevalence across AD pseudoprogression [19]. These observations were obtained from a single neocortical region and an eight-gene panel.

A decline in astrocytic *ACO1* may be relevant for AD beyond citrate metabolism. IRP1 binds an iron-responsive element in the 5*^′^*-untranslated region of the amyloid precursor protein transcript [20, 21]. Brain iron content is elevated in AD and is associated with faster cognitive decline, [22, 23], and cerebrospinal fluid ferritin predicts disease outcomes [24]. Reduced *ACO1* expression in astrocytes could therefore affect both their citrate handling and their regulation of iron.

AD pathology spreads through the cerebral cortex in a stereotyped order. Neurofibrillary tangles appear first in the transentorhinal and entorhinal cortex. They then reach the hippocampus and temporal neocortex, later the association cortices and, finally, the primary sensory areas [25, 26, 27]. Amyloid plaques follow a partly distinct sequence [28]. A finding from the MTG therefore cannot be assumed to hold across the cerebral cortex. The SEA-AD Multiregion dataset now adds single-nucleus RNA sequencing (snRNA-seq) of nine further cortical regions from the donors whose MTG had already been profiled. It also provides a continuous pseudoprogression score for each donor and region: a Bayesian model of quantitative amyloid-*β* and tau neuropathology that places donors along the disease continuum, from 0 (least) to 1 (most advanced pathology) [27].

Here we use this dataset to test whether the astrocytic *ACO1* decline found in MTG is also present in the other nine regions of the cerebral cortex covered by this dataset, and whether other citrate-handling genes change with it. We extended the panel to 26 genes covering citrate transport, mitochondrial carriers, the TCA cycle, cytosolic citrate metabolism, lipogenesis and anaplerosis, and took a donor-level mixed model across all regions as the primary test. Because the regions differ more than twofold in donor numbers, we also quantified the power of each analysis, so that the absence of significance in a region or gene could be read against the effects the data could detect. Finally, we re-examined the cellular distribution of *SLC13A5* and its relation to disease progression across the ten regions.

## 2. Materials and methods

### 2.1. Data source, donors and ethics

We used the SEA-AD Multiregion snRNA-seq dataset (files dated 2026-06-22) from the public Amazon Web Services Open Data bucket `s3://sea-ad-single-cell-profiling/`. The dataset covers the hippocampus (HIP), medial and lateral entorhinal cortex (MEC, LEC), inferior, middle and superior temporal gyri (ITG, MTG, STG), frontal insula (FI), dorsolateral prefrontal cortex (DFC; Brodmann area 9), angular gyrus (AnG) and primary visual cortex (V1C).

Donors were enrolled in the Adult Changes in Thought study and the University of Washington Alzheimer’s Disease Research Center. Brain donation and data sharing were approved by the institutional review boards of these studies, and donors or their legal representatives gave informed consent [18]. We analyzed only public, de-identified data, which under Brazilian National Health Council Resolution 510/2016 does not require review by a research ethics committee.

SEA-AD selected donors to span the full range of Alzheimer’s disease neuropathological change (ADNC); the analysis therefore treats disease as a continuum, with the donors with the least pathology as the reference. MTG, DFC and MEC were profiled in all 84 donors and the other seven regions in a subset of 43 donors [27]. We analyzed the quality-filtered (“final-nuclei”) objects, one per donor and region, with the cell-type annotations provided. The 84 donors (median age at death 90 years; 61% female) ranged from no to high ADNC, and half had dementia at their last evaluation (Table 1). Clinical variables (dementia status and the last Mini-Mental State Examination score before death) and neuropathological stages were taken from the donor metadata released with the dataset [18].

**Table 1:** Characteristics of the donors. The seven-region subset comprises the donors profiled in HIP, LEC, ITG, STG, FI, AnG and V1C; the remaining 41 donors were profiled in MTG and MEC and, for 38 of them, also in DFC.

|  | All donors<br>(*n* = 84) | Seven-region<br>(*n* = 43) | Remaining donors<br>(*n* = 41) |
|---|---|---|---|
| Age at death, years | 90 (84–94) | 91 (82–94) | 90 (86–94) |
| Sex (female) | 51 (61) | 28 (65) | 23 (56) |
| *APOE* *ε*4 carriers | 25 (30) | 11 (26) | 14 (34) |
| *Post mortem* interval, h<sup>*a*</sup> | 6.9 (5.0–8.7) | 7.3 (5.0–8.8) | 6.2 (4.7–8.6) |
| RNA integrity number | 8.6 (7.5–9.1) | 8.7 (8.1–9.1) | 8.3 (7.2–8.8) |
| Years of education | 16 (14–18) | 16 (14–18) | 16 (15–18) |
| Dementia at last evaluation | 42 (50) | 20 (47) | 22 (54) |
| Last MMSE score<sup>*b*</sup> | 25 (22–27) | 26 (23–28) | 25 (22–27) |
| ADNC |  |  |  |
| Not AD | 9 (11) | 4 (9) | 5 (12) |
| Low | 12 (14) | 8 (19) | 4 (10) |
| Intermediate | 21 (25) | 8 (19) | 13 (32) |
| High | 42 (50) | 23 (53) | 19 (46) |
| Braak stage |  |  |  |
| 0–II | 6 (7) | 5 (12) | 1 (2) |
| III–IV | 29 (35) | 13 (30) | 16 (39) |
| V–VI | 49 (58) | 25 (58) | 24 (59) |
| Thal phase |  |  |  |
| 0 | 9 (11) | 4 (9) | 5 (12) |
| 1–3 | 24 (29) | 13 (30) | 11 (27) |
| 4–5 | 51 (61) | 26 (60) | 25 (61) |
| LATE-NC<sup>*c*</sup> |  |  |  |
| Not identified | 27 (32) | 16 (37) | 11 (27) |
| Stage 1 | 15 (18) | 5 (12) | 10 (24) |
| Stage 2–3 | 41 (49) | 21 (49) | 20 (49) |
| Lewy body disease |  |  |  |
| Not identified | 47 (56) | 36 (84) | 11 (27) |
| Olfactory, brainstem or amygdala | 14 (17) | 7 (16) | 7 (17) |
| Limbic or neocortical | 23 (27) | 0 (0) | 23 (56) |
| Global CPS | 0.65 (0.38–0.83) | 0.62 (0.37–0.84) | 0.67 (0.40–0.83) |

Values are median (interquartile range) or *n* (%). ADNC, Alzheimer’s disease neuropathological change; AnG, angular gyrus; CPS, continuous pseudoprogression score; DFC, dorsolateral prefrontal cortex; FI, frontal insula; HIP, hippocampus; ITG, MTG and STG, inferior, middle and superior temporal gyri; LATE-NC, limbic-predominant age-related TDP-43 encephalopathy; LEC and MEC, lateral and medial entorhinal cortex; MMSE, Mini-Mental State Examination; V1C, primary visual cortex. <sup>*a*</sup>*Post mortem* interval (death to tissue preservation, in hours); <sup>*b*</sup>Available for 79 donors; <sup>*c*</sup>Unclassifiable in one donor.

### 2.2. Neuropathological progression scores

Each donor and region was assigned a Local continuous pseudoprogression score (CPS) published with the dataset. The CPS ranges from 0 to 1 and orders donors along the continuum of AD neuropathology. It was estimated by a Bayesian hierarchical model from quantitative measurements of amyloid-*β* and phosphorylated tau in each region. The model gave each donor a Global score and expresses the Local score of each region as a region-specific offset from it [27]. LEC was not assessed by quantitative neuropathology and has no Local score. For LEC we therefore used the donor’s Global CPS and flagged this in all tables. Local and Global scores were highly correlated within regions, and we repeated the main analyses with Global CPS.

### 2.3. Cell-type taxonomy

Nuclei were assigned to cell types with the SEA-AD reference taxonomy provided with the dataset [18]. It has two levels: 29 subclasses, which correspond to major cell types (for example, astrocytes, microglia, oligodendrocytes and classes of excitatory and inhibitory neurons, such as vasoactive intestinal polypeptide-expressing (Vip) interneurons), and 206 supertypes, which are transcriptionally distinct subpopulations within each subclass. Astrocytes comprise six supertypes (Astro 1 to Astro 5 and Astro 6-SEAAD). Astro 2 is the most abundant (in every region except HIP, where Astro 3 predominates).

### 2.4. Gene panel

We selected *a priori* 26 genes involved in citrate transport and metabolism, grouped by function: plasma-membrane transport, mitochondrial carriers, TCA cycle, cytosolic citrate metabolism, lipogenesis, and anaplerotic reactions (Table S1). All 26 genes were present among the 36,601 genes of the dataset. Malic enzymes (ME1–ME3) and iron-regulatory genes other than *ACO1* were not part of the panel and were examined only in the genome-wide co-variation analysis.

### 2.5. Data extraction

RNA expression data for each donor and region were read directly from the HDF5 files in blocks of 20,000 nuclei, keeping only the 26 panel genes from the log-normalized matrix (counts per 10,000, log1p) and from the raw unique molecular identifier (UMI) counts. For every donor × region × supertype we stored the number of nuclei, the summed log-normalized expression, the summed UMIs, the number of nuclei with at least one UMI and the summed library size. Raw counts of astrocytic nuclei were kept for nucleus-level models. The complete pipeline is provided as an executable Quarto notebook (Supplementary File 1).

### 2.6. Study design and detectable effects

Regions differ more than twofold in donor numbers, so a non-significant result in a small region may reflect low power rather than absence of an effect. We therefore estimated, for each analysis, the smallest effect it could detect with 80% power. For a correlation tested within one region at *α* = 0.05, this is *|ρ|* = 0.30 with 84 donors (MTG) but 0.42 to 0.46 with the 34 to 43 donors of seven regions. Within each region, correction for multiple testing applies to all subclass × gene combinations tested in that region (*m* = 516 to 650; Table S3), not to pairs of genes; when a single true association is present, the

Benjamini–Hochberg procedure reduces the threshold to *α*/*m*. When many associations are present, the threshold relaxes: in MTG, the largest raw *p* value declared significant at FDR < 0.05 was 0.0052, and we also report detectable effects at this level. For the pooled mixed model and the staging meta-regression, the minimum detectable effect at 80% power and *α* = 0.05 was 2.80 × SE, where SE is the standard error of the estimate (Tables S4 and S6). The minimum detectable correlation was computed from the Fisher *z* approximation and, because the tests use Spearman’s *ρ*, also with the Bonett–Wright variance [29]. Calculations are in Supplementary File 2.

### 2.7. Donor pseudobulk and per-region associations

Expression of each panel gene was summarized per donor, region and subclass (or supertype) as the mean log-normalized value; detection was the fraction of nuclei with UMI >0. Pseudobulk samples built from fewer than 10 nuclei were removed, to limit the sampling noise of donor means. Within each region, we computed Spearman’s *ρ* between donor-mean expression and Local CPS for every subclass × gene with at least 8 donors that met this criterion, because correlations from fewer donors are too imprecise to interpret, with 95% confidence intervals from the Fisher z transform using the Bonett–Wright variance [29]. Benjamini–Hochberg false discovery rate (FDR) was applied within region [30]. Two sensitivity analyses were run for every test: an aggregate-then-normalize pseudobulk and a linear model of standardized expression on CPS adjusted for sex, age at death, APOE *ε*4 carrier status and *post-mortem* interval.

### 2.8. Pooled donor-level model

Because each donor contributes up to ten regions, observations from the same donor are not independent. The primary test, and the basis for inference in this study, was a linear mixed model (LMM) on expression standardized within region, *z ∼* CPS + region + (1 | donor), fitted per subclass × gene with lme4 and lmerTest (Satterthwaite degrees of freedom) [31, 32].

FDR was applied across all 650 models (25 subclasses with enough donors × 26 genes). Differences in the CPS slope between regions were tested by a likelihood-ratio test of a CPS × region interaction, with FDR across the same 650 models. For astrocytes we ran sensitivity analyses with Global CPS, with rank-inverse-normal transformed expression, with adjustment for log mean library size and the Astro 2 fraction of astrocytes, and with each region excluded in turn (leave-one-region-out analysis). To describe between-region heterogeneity, region-level Fisher-z coefficients were also combined in random-effects meta-analyses (REML; metafor package [33]). Because these meta-analyses treat regions as independent, their *p* values are descriptive only. A meta-regression of region-level z on canonical staging rank (1: HIP/MEC/LEC; 2: ITG/MTG/STG; 3: FI/DFC/AnG; 4: V1C), based on the order of tau spread [25, 27], tested whether associations were ordered by staging.

### 2.9. Nucleus-level models

To check pseudobulk results while accounting for the nesting of nuclei within donors [34, 35], we fitted negative-binomial generalized linear mixed models (NB-GLMM; glmmTMB, `nbinom2` [36]) to raw UMI counts of astrocytic nuclei: count ∼ CPS + offset(log library size) + (1 | donor), where library size is the total UMI count of the nucleus. Models were fitted for all 26 panel genes, separately per region and for all astrocytes and Astro 2 nuclei. Genes detected (at least one UMI) in fewer than 1% of the astrocytic nuclei of a region (about five positive nuclei per donor among the up to 500 sampled) were not modeled in that region, because negative-binomial models of almost entirely zero counts are unstable; this excluded only *SLC13A2*, which was detected in at most 0.13% of astrocytic nuclei in any region. Fits that did not converge (non-positive-definite Hessian; 2 of 500) are reported in Table S12 and were excluded from FDR correction. FDR was applied across genes within each region and level. Up to 500 nuclei were sampled per donor and region with a fixed seed. A joint model across regions, fitted for the 25 genes that passed the same detection rule, added region as a fixed effect and random intercepts for donor and for donor within region, with FDR across genes. We also tested whether CPS slopes differed between *SLC13A5*-positive and -negative astrocytic nuclei (CPS *× SLC13A5*^+^ interaction).

### 2.10. Modifiers, neuropathology and external concordance

Effect modification by *APOE ε*4 carrier status and by sex was tested with CPS × modifier interaction terms in the pooled LMM. Associations with Braak stage and Thal phase, which are donor-level stages, were computed per region with Spearman’s *ρ* as descriptive analyses. We compared our supertype × region estimates with the nucleus-level GPBoost model released with the data, which models expression as region × Local CPS + sex + age + *APOE ε*4 + *post mortem* interval + 10x chemistry, with random intercepts for region and for donor nested within region and an offset for genes detected per nucleus [27].

### 2.11. Donor-level co-variation beyond pseudoprogression

Unadjusted donor-level correlations between panel genes (Table S11) can arise because two genes both change with CPS or both follow RNA quality or the supertype composition of the astrocytes. To identify genes that co-vary across donors beyond these factors, we used the astrocyte pseudobulk released with the data, which holds raw UMI sums for all 36,601 genes per library, supertype and region. UMIs were summed per donor × region (at least 10 astrocytic nuclei). Within each region, genes with at least one count per million in at least half of the donors were kept, a filter for lowly expressed genes similar to those commonly used for count data [37], normalized by median of ratios and log-transformed. The ranks of every gene were regressed on rank(CPS), sex, age at death, *post mortem* interval, log number of nuclei, 10x chemistry, RNA integrity number, sequencing depth, intronic read fraction, astrocyte supertype fractions and the top three principal components of the residuals, which capture hidden factors [38]. The correlation between the residuals of two genes is their partial Spearman *ρ*. Region-level estimates were combined by DerSimonian-Laird ran dom-effects meta-analysis of Fisher *z* [39], with Benjamini-Hochberg FDR over genes for each target gene. Genes analyzed in fewer than five regions were not meta-analyzed. Because regions share donors, we also averaged each donor’s standardized residuals over regions and computed one correlation across independent donors. A partner was classed as specific (tier 1) when *|ρ| ≥* 0.2, its sign was the same in at least two thirds of regions and in the donor-averaged correlation, and it passed FDR < 0.05 both in the meta-analysis and in the donor-averaged check. Partners that did not meet these criteria but met the *|ρ|*, sign and FDR criteria without the hidden factors were classed as following a broad donor-level axis (tier 2). For comparison, every correlation was also computed after adjustment for CPS and measured covariates only, and without adjustment. These unadjusted values (Table S18) use median-of-ratios normalized pseudobulk and are averaged over regions, so they differ from those in Table S11, which use donor-mean log-normalized expression and medians over regions.

Predefined gene sets (iron handling, Fe–S cluster assembly, malate–aspartate shuttle, glutamate–glutamine cycle, NRF2 targets and complex I) were compared with all other genes by Wilcoxon tests, which we treat as exploratory. *SLC13A2* did not pass the expression filter, so 25 panel genes were analyzed. The code for this analysis is provided as Supplementary File 3. Its results are reported in Tables S18 to S24 and shown in Figure 4 and Figure S5, which were generated from its outputs by the code in Supplementary File 1.

### 2.12. Pathway enrichment analysis

Tier-1 partners of *ACO1* with positive (199) and negative (178) partial correlations were tested separately for over-representation (ORA) with clusterProfiler [40], using the 17,993 genes that passed the expression filter as background. Gene sets were obtained from the Molecular Signatures Database [41]: Gene Ontology biological processes, Reactome and KEGG (legacy), restricted to sets of 10 to 500 background genes. Benjamini–Hochberg FDR was computed within each collection and direction. To describe shifts that do not depend on the tier-1 threshold, we also ran a preranked gene set enrichment analysis (GSEA) [42, 43] on the adjusted partial *ρ* of all background genes with *ACO1* (*ACO1* itself excluded), on the same collections. For display only, terms whose genes overlapped (Jaccard index *≥* 0.5, on partner genes for ORA and leading-edge genes for GSEA) with a term of lower adjusted *p* value were removed. Because genes within a set co-vary, GSEA *p* values are optimistic; both analyses are exploratory.

### 2.13. Software

Data extraction used Python 3.11.17 (h5py 3.16.0, pandas 3.0.6, SciPy 1.17.1) Statistical analyses used R 4.5.3 with lme4 2.1-0, lmerTest 3.2-1, metafor 5.2-1, glmmTMB 1.1.15.2, clusterProfiler 4.18.4 (with fgsea 1.36.2), msigdbr 26.1.1 (MSigDB release 2026.1), dplyr 1.2.1, tidyr 1.3.2 and ggplot2 4.0.4 and patchwork 1.3.2. The genome-wide co-variation analysis (Supplementary File 3) used R 4.5.3 with rhdf5 2.54.1 and data.table 1.18.6.1. Full session information is recorded in Supplementary Files 1 to 3.

### 2.14. Data and code availability

All data are public (`s3://sea-ad-single-cell-profiling/`; donor metadata and pseudoprogression scores at https://sea-ad.org). The pseudoprogression scores are in `Global_and_Local_CPS.20260105.csv`, and the co-variation analysis used the astrocyte pseudobulk file released with the data. The executable notebook that downloads the data, extracts the panel, fits every model, draws every figure and writes Supplementary Tables S1 to S25 is presented in Supplementary File 1; the power calculations are in Supplementary File 2; the genome-wide co-variation analysis is in Supplementary File 3.

## 3. Results

### 3.1. Donors and dataset

The analysis included 84 donors and 6,013,346 nuclei from 532 donor–region samples, with 84 donors in MTG, 81 in MEC, 80 in DFC and 34 to 43 in each of the other regions (Table S2). Donors had a median age at death of 90 years; 51 (61%) were female and 33 (39%) male, and 25 of the 84 (30%) carried at least one *APOE ε*4 allele (Table 1). Twenty-one had no or low ADNC and 42 had no dementia at their last evaluation. The 43 donors profiled in the seven additional regions are a subset of the 84; none of them had limbic or neocortical Lewy body disease, compared with 23 of the remaining 41 donors, who were profiled only in MTG, MEC and, for 38 of them, also in DFC. The two groups were otherwise similar in age, sex, *APOE ε*4 carriage, AD neuropathology and Global CPS.

### 3.2. Astrocytic ACO1 declines with pseudoprogression across the ten regions

In MTG, astrocytic *ACO1* declined with CPS (*ρ* = −0.54, 95% CI −0.68 to −0.35, FDR = 7.8 × 10^−5^; Table S3), in line with the decline in the fraction of *ACO1*-positive astrocytic nuclei with Thal phase and CERAD score in our earlier analysis of this region [19]. The present analysis uses mean log-normalized expression rather than detection, so the two results agree across expression metrics as well. Figure 1 summarizes the result.

**Figure 1:**
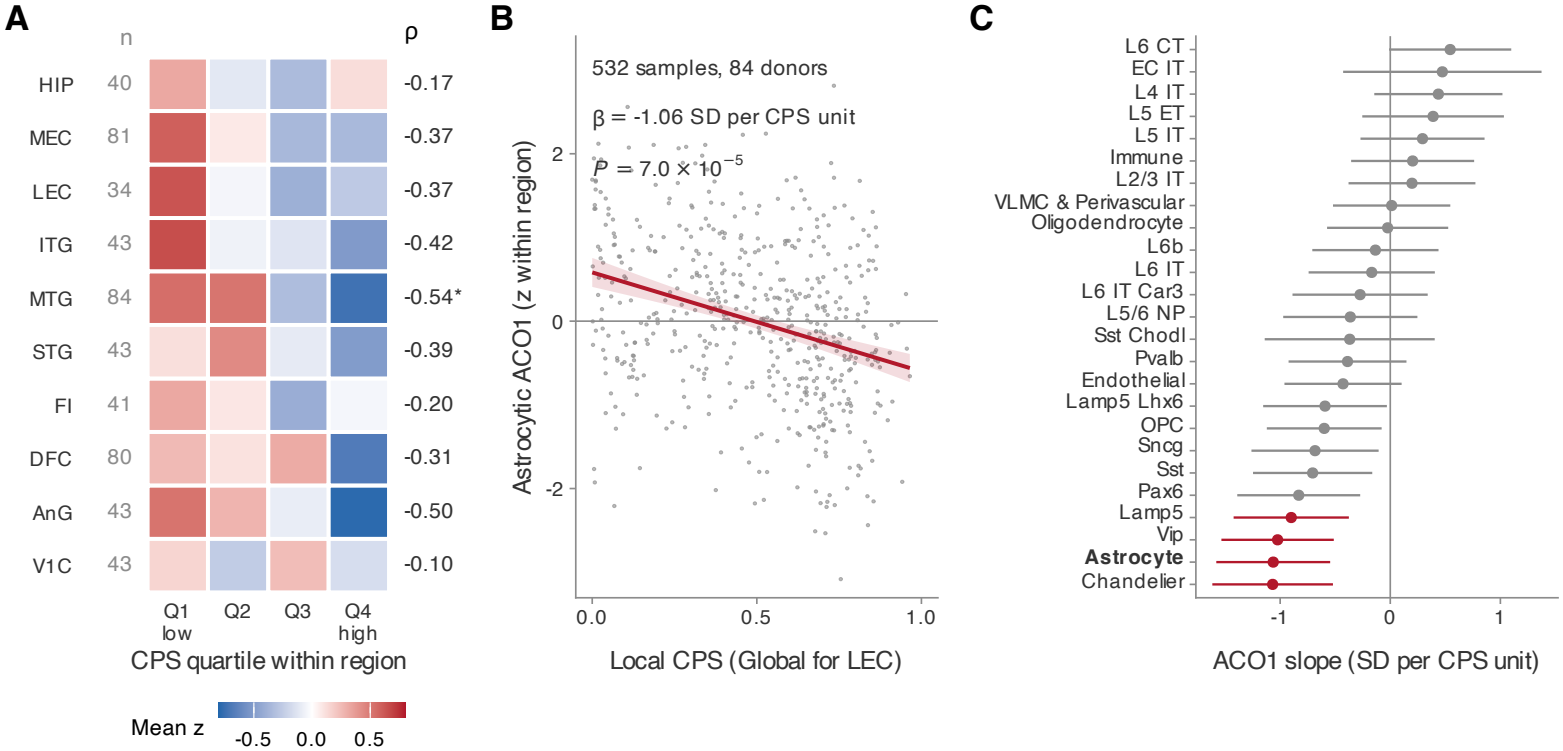
Astrocytic *ACO1* declines with pseudoprogression across the cerebral cortex. (A) Mean within-region z score of astrocytic ACO1 by CPS quartile (Q1, lowest to Q4, highest pseudoprogression) in each region (rows in staging order). Left column, number of donors (*n*); right column, Spearman *ρ* with CPS (* within-region FDR < 0.05). (B) Astrocytic *ACO1* (*z* within region) against CPS for all 532 donor-region samples, with a descriptive linear fit (95% band); the annotation gives the pooled donor-level LMM estimate. (C) Pooled LMM slope of *ACO1* (95% CI) in each of 25 subclasses; red, FDR < 0.05 across 650 subclass × gene models.

The correlation was negative in all ten regions (Figures 1A and 2). In the nine regions other than MTG, *ρ* ranged from −0.10 (V1C) to −0.50 (AnG), and six of them reached nominal *p <* 0.05 (AnG, MEC, DFC, ITG, STG and LEC; Table S3). Donor-level data for each region are shown in Figure S3.

**Figure 2:**
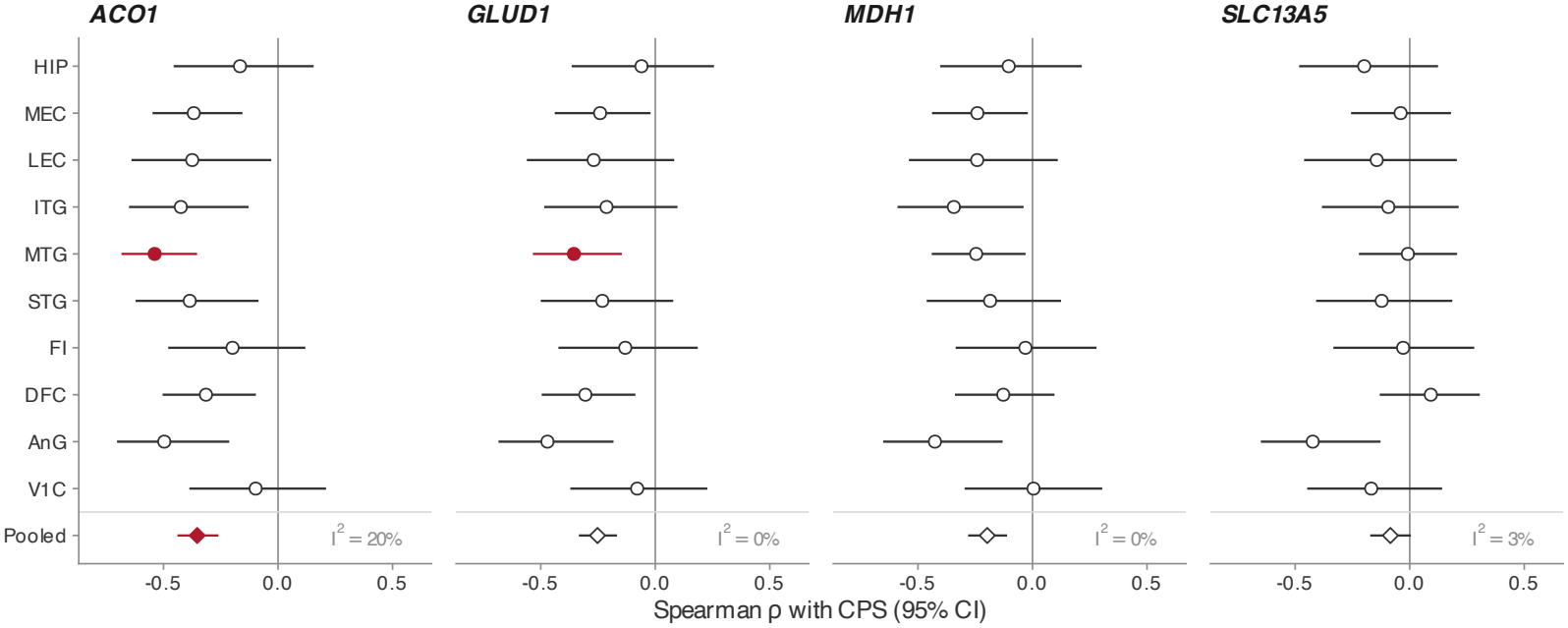
Region-level Spearman *ρ* (95% CI) between astrocytic expression and CPS (Global CPS for LEC) for *ACO1*, *GLUD1*, *MDH1* and *SLC13A5*. Circles: regions, red when within-region FDR < 0.05. Diamonds: random-effects pooled *ρ*, red when the donor-level LMM reaches FDR < 0.05 (*ACO1* only). *I*^2^: between-region heterogeneity.

In the pooled donor-level model, *ACO1* declined by 1.06 within-region standard deviations per unit of CPS (SE 0.26, *p* = 7.0 × 10^−5^, FDR = 0.027; Figure 1B and Table 2). It was the only astrocytic gene to pass FDR across the 650 subclass × gene models. Because MTG data also entered our earlier study, we checked that the result did not depend on that region: without MTG, the pooled estimate was *β* = −1.05 (*p* = 2.8 × 10^−4^; Table S17).

**Table 2:**
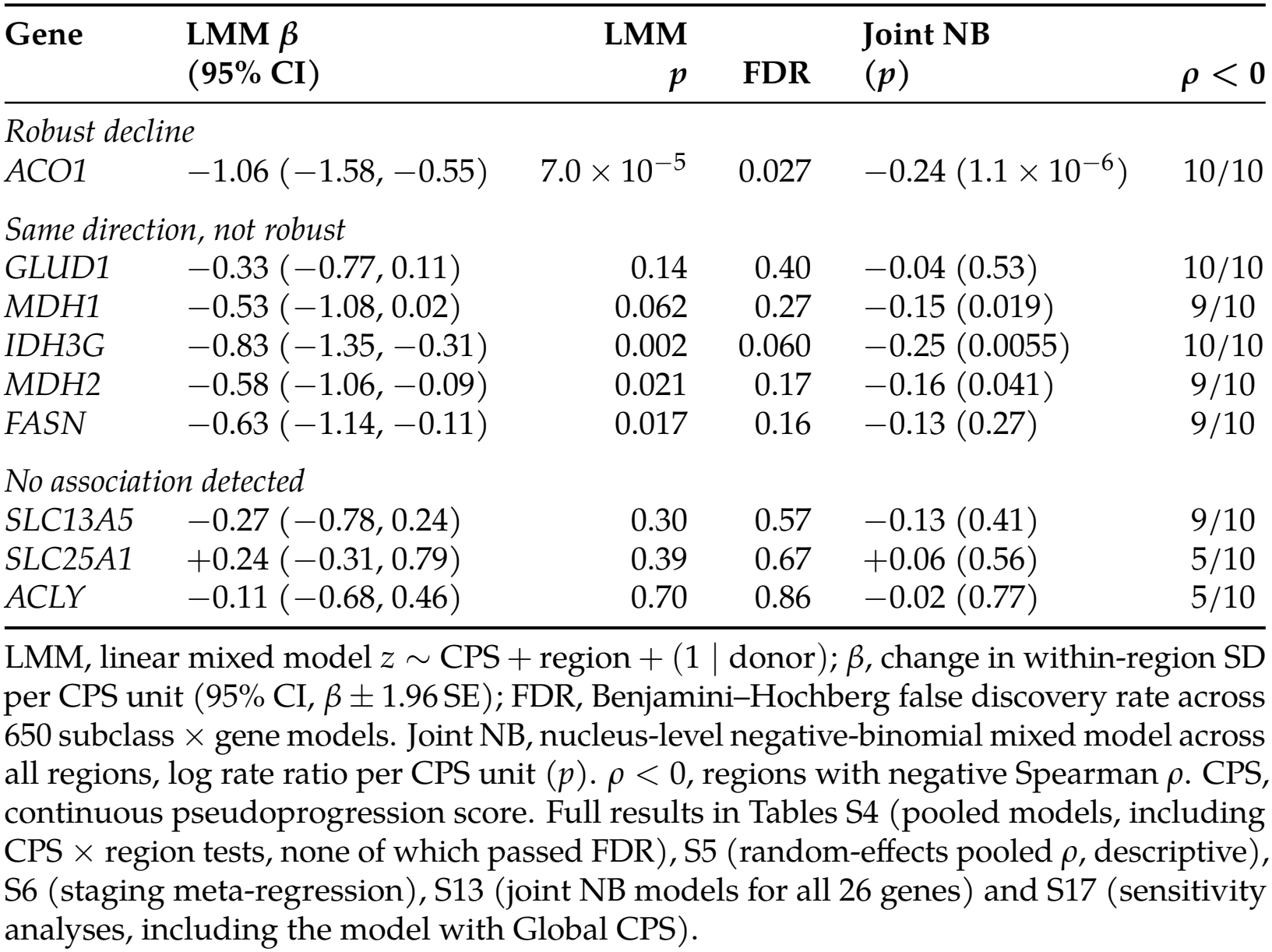
Pooled astrocytic associations with neuropathological progression across ten regions.

| **Gene** | **LMM *β*** | **LMM** |  | **Joint NB** |  |
|  | **(95% CI)** | ***p*** | **FDR** | **(*p*)** | ***ρ* < 0** |
|---|---|---|---|---|---|
| *Robust decline* |  |  |  |  |  |
| *ACO1* | −1.06 (−1.58, −0.55) | 7.0 × 10<sup>−5</sup> | 0.027 | −0.24 (1.1 × 10<sup>−6</sup>) | 10/10 |
| *Same direction, not robust* |  |  |  |  |  |
| *GLUD1* | −0.33 (−0.77, 0.11) | 0.14 | 0.40 | −0.04 (0.53) | 10/10 |
| *MDH1* | −0.53 (−1.08, 0.02) | 0.062 | 0.27 | −0.15 (0.019) | 9/10 |
| *IDH3G* | −0.83 (−1.35, −0.31) | 0.002 | 0.060 | −0.25 (0.0055) | 10/10 |
| *MDH2* | −0.58 (−1.06, −0.09) | 0.021 | 0.17 | −0.16 (0.041) | 9/10 |
| *FASN* | −0.63 (−1.14, −0.11) | 0.017 | 0.16 | −0.13 (0.27) | 9/10 |
| *No association detected* |  |  |  |  |  |
| *SLC13A5* | −0.27 (−0.78, 0.24) | 0.30 | 0.57 | −0.13 (0.41) | 9/10 |
| *SLC25A1* | +0.24 (−0.31, 0.79) | 0.39 | 0.67 | +0.06 (0.56) | 5/10 |
| *ACLY* | −0.11 (−0.68, 0.46) | 0.70 | 0.86 | −0.02 (0.77) | 5/10 |

LMM, linear mixed model *z* ∼ CPS + region + (1 | donor); *β*, change in within-region SD per CPS unit (95% CI, *β* ± 1.96 SE); FDR, Benjamini–Hochberg false discovery rate across 650 subclass × gene models. Joint NB, nucleus-level negative-binomial mixed model across all regions, log rate ratio per CPS unit (*p*). *ρ* < 0, regions with negative Spearman *ρ*. CPS, continuous pseudoprogression score. Full results in Tables S4 (pooled models, including CPS × region tests, none of which passed FDR), S5 (random-effects pooled *ρ*, descriptive), S6 (staging meta-regression), S13 (joint NB models for all 26 genes) and S17 (sensitivity analyses, including the model with Global CPS).

### 3.3. The ACO1 decline is robust to model choice and level of analysis

The pooled *ACO1* association remained significant in every sensitivity analysis (Figure 3A; Table S17). With Global CPS, *β* = −1.50 (*p* = 1.4 × 10^−6^); with rank-inverse-normal expression, *β* = −1.13 (*p* = 2.2 × 10^−5^); and after adjustment for library size and the Astro 2 fraction of astrocytes, *β* = −1.10 (*p* = 1.7 × 10^−6^). When each region was excluded in turn, *β* ranged from −1.02 to −1.23, all with *p ≤* 3 × 10^−4^. In the covariate-adjusted within-region analysis, MTG *ACO1* remained significant (FDR = 0.0067; Table S3).

**Figure 3:**
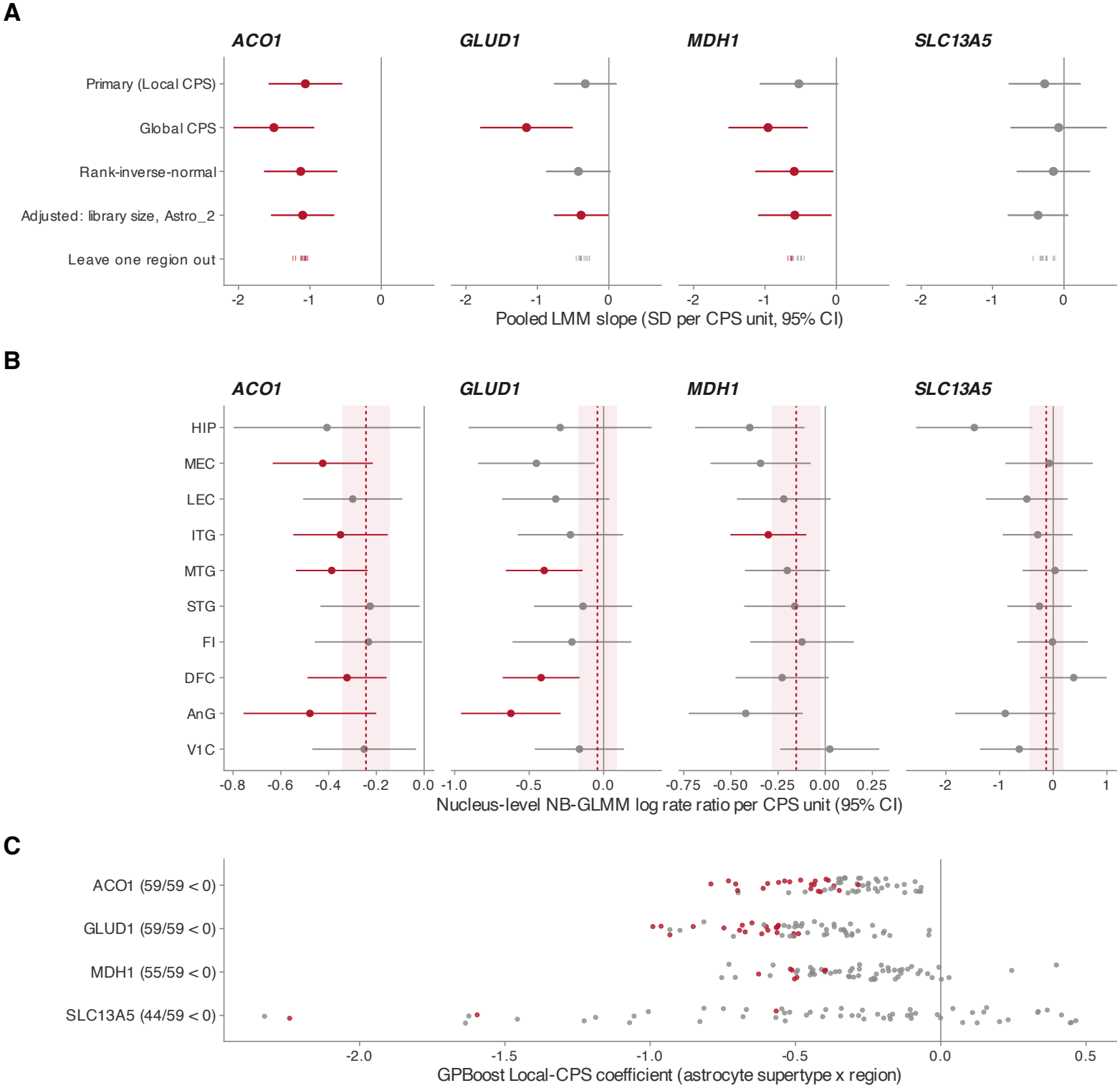
Robustness of the astrocytic associations. (A) Pooled LMM slope (95% CI) under the primary model and three sensitivity analyses; ticks, the ten leave-one-region-out estimates; red, *p <* 0.05 (Table S17). (B) Nucleus-level NB-GLMM coefficients (95% CI) in astrocytes of each region, red when FDR < 0.05 within region and level; dashed line and band, joint cross-region model (Tables S12 and S13). (C) Local-CPS coefficients of the GPBoost model released with the data for each astrocyte supertype × region; red, FDR < 0.05 in that model (Table S16).

The decline was also present at the nucleus level (Figure 3B). In negative-binomial mixed models fitted separately for each region, the *ACO1* coefficient was negative in all 20 fits (ten regions, all astrocytes and Astro 2 separately; log rate ratio per CPS unit from −0.23 to −0.67), reached *p <* 0.05 in 19 of the 20 fits and passed FDR across genes within region and level in 11 of them (Table S12). In a joint model across all regions, with random intercepts for donor and for donor within region, the log rate ratio was −0.24 per CPS unit (*p* = 1.1 × 10^−6^; Table S13). The nucleus-level GPBoost model released with the data uses the same nuclei and donors, so it is a check of model specification rather than an independent replication. All 59 of its astrocytic *ACO1* estimates were negative, and 21 passed its FDR threshold (Figure 3C; Table S16). Across all genes, the nucleus-level, aggregate-then-normalize and GPBoost estimates agreed in direction with the donor pseudobulk estimates in most comparisons (Figure S4).

The change was shared across astrocyte supertypes. *ACO1* declined in all ten regions within Astro 2 and Astro 3, and in nine of ten within Astro 1, Astro 5 and Astro 6-SEAAD, with median *ρ* from −0.18 to −0.35; the small Astro 4 supertype was negative in six of nine regions (Table S7). The CPS slope of *ACO1* did not differ between *SLC13A5*-positive and -negative astrocytic nuclei in any region (smallest interaction *p* = 0.12; Table S14). Against donor-level neuropathological stages, astrocytic *ACO1* was negatively correlated with Braak stage and Thal phase in all ten regions, with nominal *p <* 0.05 in six and seven regions respectively (Table S9). These stages and CPS derive from the same neuropathology, so we present this agreement as descriptive.

In other subclasses (Figure 1C), ACO1 also passed FDR in Vip (LMM slope *β* = −1.02), Chandelier (−1.07) and Lamp5 (−0.90) interneurons and was negative in 17 of 25 subclasses (Table S4). It did not decline in several excitatory neuron subclasses (for example L6 CT, *β* = +0.54, *p* = 0.056) or in oligodendrocytes (*β* = −0.02).

### 3.4. GLUD1 and MDH1 decline in the same direction, with weaker evidence

Astrocytic *GLUD1*, which encodes glutamate dehydrogenase, also passed FDR in MTG (*ρ* = −0.36, FDR = 0.028). After adjustment for sex, age, *APOE ε*4 and *post mortem* interval, it was FDR-significant in MTG, DFC and AnG (FDR = 0.031, 0.045 and 0.016; Table S3). Its correlation with CPS was negative in all ten regions (*ρ* from −0.06 to −0.47), in all 20 per-region nucleus-level fits and in all 59 astrocytic GPBoost estimates (Figure 3; Tables S12 and S16). The pooled donor-level association, however, was weak and not significant (*β* = −0.33, 95% CI −0.77 to 0.11, *p* = 0.14). It reached significance with Global CPS (*β* = −1.15, *p* = 7.9 × 10^−4^) and nominally after adjustment for library size and Astro 2 fraction (*p* = 0.046), but not with rank-inverse-normal expression (*p* = 0.066) or in the joint nucleus-level model (log rate ratio −0.04, *p* = 0.53; Tables S13 and S17). The *GLUD1* decline was therefore consistent in direction across regions and methods, but it did not reach significance in the primary pooled model or in the joint nucleus-level model.

Cytosolic malate dehydrogenase, *MDH1*, showed a similar pattern. Its pooled estimate was *β* = −0.53 (95% CI −1.08 to 0.02, *p* = 0.062), negative in nine of ten regions. It reached *p <* 0.05 with Global CPS (*p* = 0.001), with rank-inverse-normal expression (*p* = 0.035), after adjustment for library size and Astro 2 fraction (*p* = 0.028) and in the joint nucleus-level model (log rate ratio −0.15, *p* = 0.019; FDR across the 25 joint models 0.15). Within regions it passed FDR only in AnG after covariate adjustment (FDR = 0.020). *MDH1* was detected far more often in neurons than in astrocytes (in 27% of astrocytic nuclei but in 75 to 95% of nuclei of the neuronal subclasses with the highest expression). In single-nucleus data, RNA released from damaged cells during tissue dissociation (ambient RNA) is captured together with the nuclei of other cell types, and in brain tissue this contamination comes mostly from neurons [44, 45]. Part of the astrocytic *MDH1* signal, and of its decline as neurons are lost, could therefore be of neuronal origin.

Among the remaining panel genes, the TCA-cycle gene *IDH3G* declined in the pooled model (*β* = −0.83, *p* = 0.002, FDR = 0.060) and stayed at *p <* 0.01 in every sensitivity analysis (Table S17), although it did not pass FDR in any single region before covariate adjustment. At the nucleus level, *IDH3G* passed FDR only in DFC (all astrocytes and Astro 2), and its joint log rate ratio was −0.25 (*p* = 0.0055; FDR = 0.069; Table S13). *FASN*, *IDH3B*, *MDH2*, *SLC25A11* and *FH* reached nominal *p <* 0.05 in the pooled model, all with negative estimates (Table 2; Table S4). Across the full panel (Figure S2), the cytosolic citrate-metabolism group had the most negative mean *ρ* (−0.18), a summary driven largely by *ACO1* and *MDH1* (Table

S10).

### 3.5. Statistical power and the regional pattern

Across 5,941 region × subclass × gene tests, 65 reached FDR < 0.05 within their region, 56 of them negative, and all 65 were in MTG (Table S3). Table S25 and Figure S6A show why this pattern says little about regional specificity. With uncorrected *α* = 0.05, MTG (84 donors) had 80% power for *|ρ| ≥* 0.30, whereas the seven regions with 34 to 43 donors had it only for *|ρ| ≥* 0.42 to 0.46. Multiple testing within a region raises these thresholds. When a single association is present among about 600 tests, the Benjamini–Hochberg threshold approaches the Bonferroni level, and 80% power requires *|ρ| ≥* 0.49 with 84 donors and *|ρ| ≥* 0.64 with 43. When many associations are present the threshold relaxes; the largest *p* declared significant in MTG was 0.0052, at which 80% power still requires *|ρ| ≥* 0.38 with 84 donors and 0.52 with 43.

The astrocytic *ACO1* estimates outside MTG (*ρ* from −0.10 to −0.50) should be read against these values. In MEC and DFC, which have nearly as many donors as MTG, *ACO1* reached *p* = 7.3 × 10^−4^ and *p* = 0.0045. In a region where few other tests carry signal, a single association needs a *p* value of approximately 8 × 10^−5^ or smaller to pass FDR, which with 80 to 81 donors corresponds to an observed *|ρ|* of approximately 0.42; the MEC and DFC estimates (−0.37 and −0.31) fall short of this, and their confidence intervals overlap that of MTG (Table S3). If the true association in every region were the size of the pooled estimate (*ρ* = −0.35), the probability of detecting it at FDR level would be at most about 0.31 in a 43-donor region and at most about 0.66 in an 80-donor region (Table S25). Within-region significance in MTG alone is therefore what the design would produce under a shared effect. The covariate-adjusted analysis illustrates how sensitive the per-region pattern is: 127 tests reached FDR < 0.05, 124 of them negative, distributed across MTG (56), DFC (55), AnG (15) and STG (1) (Table S3). Formal tests of regional differences had limited power as well. No CPS × region interaction passed FDR in any of the 650 pooled models (smallest FDR 0.090; for the astrocytic genes in Table 2, FDR 0.09 to 0.79), and between-region heterogeneity in the meta-analyses was low (*I*^2^ = 20% for *ACO1*, 0% for *GLUD1* and *MDH1*; Table S5). The meta-regression on staging rank was non-significant for every astrocytic gene (*ACO1* slope +0.045 Fisher-*z* per rank, SE 0.055, *p* = 0.41; *GLUD1 p* = 0.92; *MDH1 p* = 0.33; *SLC13A5 p* = 0.91; Figure S6B; Table S6). With standard errors of 0.048 to 0.055, the minimum slope detectable with 80% power was 0.13 to 0.15 Fisher-*z* per rank for these four genes. Over the three steps from allocortex to V1C, a slope of 0.15 around the pooled *ACO1* estimate corresponds to *ρ* changing from about −0.54 to −0.14, a difference of 0.40. These standard errors treat regions as independent although they share donors, so the true minimum detectable slope is larger. The null gradient therefore excludes only steep gradients. Point estimates were most negative in MTG, AnG and ITG and least negative in V1C, HIP and FI (Figure S6B).

The pooled LMM is the best-powered test in this design because it uses all 532 donor-region samples while modeling the donors they share. Its power is still finite. With *α* = 0.05, the minimum detectable slope at 80% power was 0.74 SD per CPS unit for *ACO1*, 0.63 for *GLUD1*, 0.79 for *MDH1* and 0.72 for *SLC13A5* (2.80 × SE; Table S4). The pooled model therefore had about 31% power to detect a slope as large as the *GLUD1* estimate and about 47% for the *MDH1* estimate, so their non-significance is weak evidence against an effect.

### 3.6. SLC13A5 is astrocyte-enriched and shows no detectable association

*SLC13A5*, the focus of our earlier MTG study [19], had its highest mean expression in astrocytes in all ten regions (Table S15; Figure S1). Pooled across regions, 14.8% of astrocytic nuclei had detectable *SLC13A5*, and mean astrocytic expression was 9.9-fold above the next subclass. The astrocytic excess ranged from 2.3-fold in HIP, was the lowest (3.0%), to 12.9-fold in V1C. The next-highest subclass was oligodendrocyte precursor cells in six regions (MEC, LEC, ITG, MTG, STG and V1C), L5 extratelencephalic neurons in AnG, DFC and FI, and Sst Chodl interneurons in HIP. By detection rate rather than mean expression, L5 extratelencephalic neurons approached or exceeded astrocytes in some regions (Figure S1A). Within astrocytes, detection was concentrated in Astro 2 and Astro 6-SEAAD (Figure S1B).

No significant association was detected between *SLC13A5* and pseudoprogression in any region or in the pooled model (*β* = −0.27, 95% CI −0.78 to 0.24, *p* = 0.30), and it stayed null in every sensitivity analysis (Table S17). The interval excludes declines steeper than 0.78 SD per CPS unit, which places the *ACO1* point estimate (−1.06) outside it, and increases above 0.24 SD per CPS unit. It does not exclude declines of the size estimated for *GLUD1*, *MDH1* or *MDH2*, and over the CPS range of a single region (0.67 to 0.95 units; Table S2) it is compatible with a decline of up to about 0.5 to 0.7 SD. The point estimates leaned negative: nine of ten regional *ρ* values were negative (from −0.42 in AnG to +0.09 in DFC; pooled *ρ* = −0.08, 95% CI −0.17 to 0.00), 16 of 20 nucleus-level coefficients were negative, and the only FDR-significant nucleus-level decline was in hippocampal Astro 2 nuclei, where astrocytic detection was 3% (Table S12). The joint nucleus-level model was null (log rate ratio −0.13, *p* = 0.41; Table S13). The data therefore show no change in astrocytic *SLC13A5*, but a modest decline cannot be excluded.

### 3.7. Effect modifiers

Neither *APOE ε*4 carrier status nor sex showed evidence of modifying the CPS slope of *ACO1* (interaction *p* = 0.90 and 0.35), *GLUD1* (*p* = 0.20 and 0.11), *MDH1* (*p* = 0.42 and 0.088) or *SLC13A5* (*p* = 0.50 and 0.46; Table S8b). These interaction tests have less power than the main-effect tests, and the *MDH1 ×* sex estimate (+0.72 SD per CPS unit) is not small.

### 3.8. Donor-level co-variation beyond pseudoprogression

Without adjustment, astrocytic *ACO1* correlated across donors with *SUCLG1*, *GLUD1*, *IDH1*, *SDHA* and *MDH1* (median *ρ* across regions 0.51 to 0.60; Table S11), and only weakly with *SLC13A5* (0.14). We recomputed all panel correlations as partial correlations (Figure 4; Table S18). Adjustment for CPS and measured covariates changed little: the median *|ρ|* over the 300 panel pairs was 0.15 without adjustment and 0.15 after it. Removing three hidden factors roughly halved it, to 0.08. Of the 52 pairs with unadjusted *|ρ| ≥* 0.3, 14 remained at FDR < 0.05 with *|ρ| ≥* 0.2 (Figure 4B). *ACO1*–*GLUD1* fell from 0.39 without adjustment to 0.30 after CPS and covariates and to 0.00 after hidden factors. *FH*–*GLUD1* (0.52 to 0.04), *ACLY*–*GLUD1* (−0.45 to 0.00) and *PC*–*PDHA1* (−0.41 to −0.01) behaved alike. Most of the unadjusted co-variation among panel genes therefore follows broad donor-level axes rather than links between particular genes. These axes may be technical or biological, and the analysis cannot tell which.

**Figure 4:**
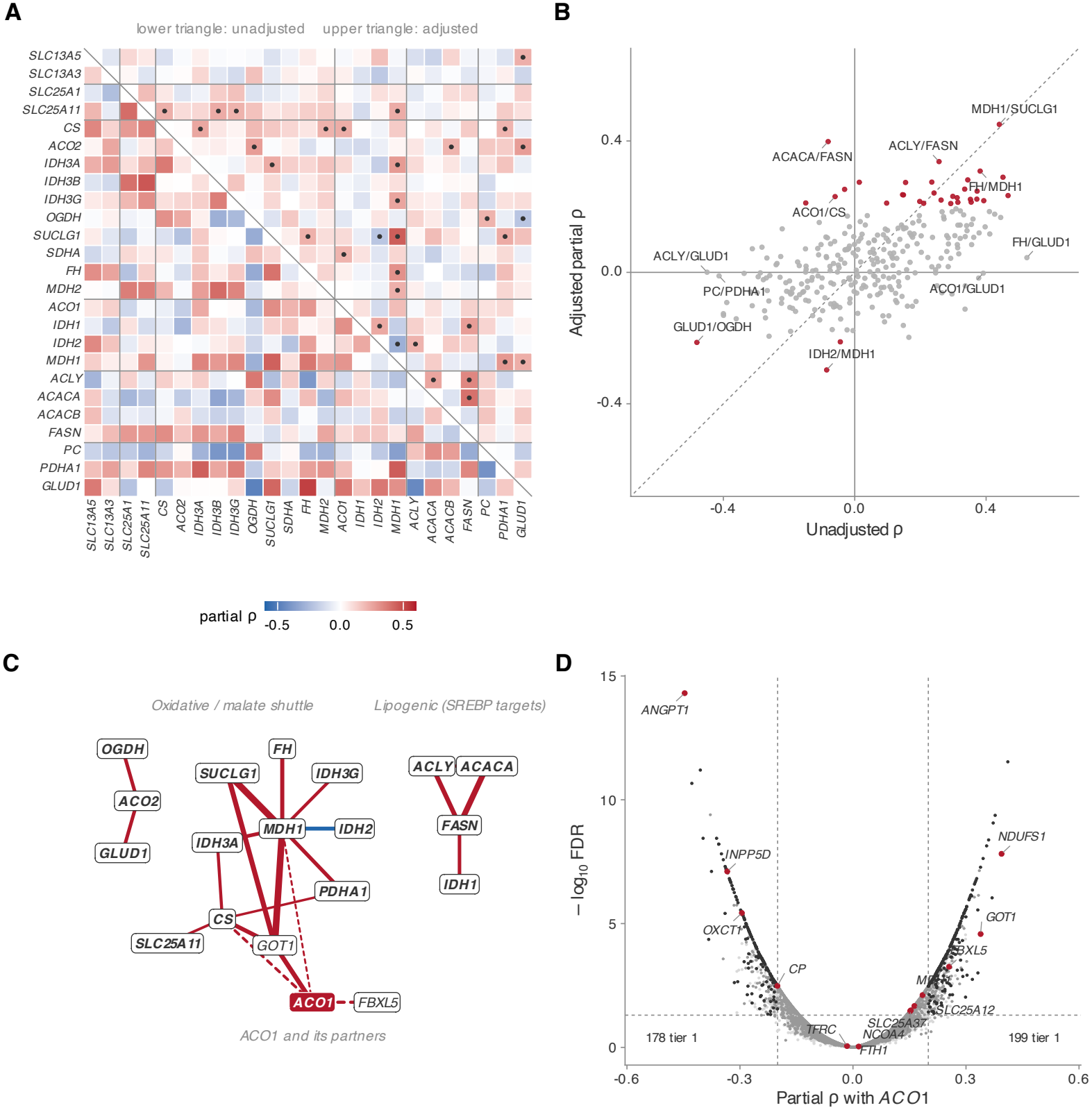
Donor-level co-variation in astrocytes beyond pseudoprogression. (A) Partial Spearman *ρ* between panel genes across donors, meta-analyzed over ten regions: below the diagonal without adjustment, above it adjusted for CPS, donor and technical covariates, astrocyte supertype composition and three hidden factors; dots, adjusted FDR < 0.05 and *|ρ| ≥* 0.2. Grey lines separate functional groups. (B) Adjusted against unadjusted *ρ* for the 300 panel pairs; red, retained after adjustment. (C) Panel pairs classed as specific (tier 1) and the main links of *ACO1*; line width, *|ρ|*; red, positive; blue, negative; dashed, *ACO1* links that are not tier 1. (D) Genome-wide partners of astrocytic *ACO1*: adjusted *ρ* against FDR; black, tier 1; grey, tier 2; red, genes named in the text. Dashed lines, *|ρ|* = 0.2 and FDR = 0.05 (Tables S18 to S21).

Two groups of panel genes co-varied beyond these axes (Figure 4A and C). In a group of genes of mitochondrial oxidative metabolism (TCA cycle and pyruvate dehydrogenase) and of the malate–aspartate shuttle, *MDH1* co-varied with *SUCLG1* (*ρ* = 0.45, FDR = 7.0 × 10^−9^), *FH* (0.31), *PDHA1* (0.29), *IDH3A* (0.28) and *IDH3G* (0.25), and *CS* with *IDH3A*, *SLC25A11* and *PDHA1* (0.21 to 0.25). *IDH2* was negatively related to *MDH1* (−0.30). These genes also shared partners across the genome. *GOT1* was a specific partner of *MDH1* (0.45), *SUCLG1* (0.36), *CS* (0.31) and *ACO1* (0.34), and complex I genes were shifted towards positive correlation with most genes of the group (Tables S20 and S22; Figure S5A). In a lipogenic group, *FASN* co-varied with *ACACA* (0.40), *ACLY* (0.34) and *IDH1* (0.27), and *ACLY* with *ACACA* (0.25). The strongest genome-wide partners of *FASN* were genes regulated by sterol regulatory element-binding proteins [46], among them *SCD* (0.68), *SREBF2* (0.64), *INSIG1* (0.63) and *SREBF1* (0.50). *ACACA*–*FASN* and *ACLY*–*ACACA* were close to zero before adjustment and appeared only after the hidden factors were removed. Such adjustment can induce correlations as well as remove them, although agreement with a known transcriptional program supports this group.

Genome-wide, astrocytic *ACO1* had 377 specific partners, 199 positive and 178 negative (Figure 4D; Table S21; partner counts for every panel gene in Table S19). Of the genes adjacent to the panel, *GOT1* had the strongest support (*ρ* = 0.34, FDR = 2.6 × 10^−5^, same sign in all ten regions, donor-averaged *ρ* = 0.42). *MDH1* (*ρ* = 0.18, FDR = 0.008) and the aspartate–glutamate carrier *SLC25A12* (0.16, FDR = 0.021) were weaker, and *ACO1* was unrelated to mitochondrial *GOT2* (0.03). Among iron-handling genes, *ACO1* co-varied with *FBXL5* in the meta-analysis (*ρ* = 0.26, FDR = 5.5 × 10^−4^), but not significantly in the donor-averaged check (*ρ* = 0.31, FDR = 0.08), so *FBXL5* did not meet the tier-1 criterion. *ACO1* co-varied more weakly with *NCOA4* and *SLC25A37* (0.15 each), and negatively with *CP* (−0.20). The iron-handling set as a whole was shifted slightly upwards (median *ρ* = 0.06, *p* = 0.011), whereas *FTH1*, *FTL*, *TFRC* and *IREB2* showed no co-variation (*|ρ| ≤* 0.05). The strongest partners overall were *ANGPT1* (−0.45), *NDUFS1* (+0.39), *INPP5D* (−0.33) and *OXCT1* (−0.30); *NDUFS1* (0.08 before adjustment) appeared only after hidden factors were removed. Within regions, *ACO1* correlated with the hidden factors up to *|ρ|* = 0.56, whereas its residual correlations with RNA integrity, sequencing depth, intronic fraction and supertype fractions were at most 0.20. Part of the donor-level variation in *ACO1* therefore lies on the broad axes that this adjustment removes, and the specific partners describe only what remains. *ACO1* did not co-vary with *SLC13A5* (0.07 before and −0.02 after adjustment).

The tier-1 partners of *ACO1* were not over-represented in any GO, Reactome or KEGG pathway after correction (Table S23). In the rank-based analysis of all 17,993 genes, 227 gene sets were shifted towards positive (177) or negative (50) co-variation with *ACO1* (FDR < 0.05; Figure S5B; Table S24). The most significant positive sets concerned proteasome-mediated protein catabolism, chromatin regulation and RNA processing, and the negative sets ciliary, microtubule-based and neuronal functions. Positive sets also included aerobic respiration and electron transport (FDR = 0.001), whose leading edge contained the oxidative and malate-shuttle genes of Figure 4C together with iron-sulfur cluster assembly genes, mitochondrial biogenesis (FDR = 0.005), fatty acid metabolism and *β*-oxidation (FDR = 0.014 to 0.047) and intracellular iron ion homeostasis (FDR = 0.013). The leading edge of the iron set included *FBXL5* with *SKP1* and *CUL1*, which together form the ubiquitin ligase that degrades IRP2, and genes of iron transport (*SLC11A2*, *SLC40A1*, *SLC39A14*), ferritinophagy (*NCOA4*) and heme handling (*HMOX1*), but not ferritin or *TFRC*. This agrees with the upward shift of the predefined iron-handling set (Table S22). The neuronal and ciliary signal may partly reflect ambient RNA from neurons in the astrocyte pseudobulk [45].

## 4. Discussion

The main finding of this study is that astrocytic *ACO1* expression declines with AD pseudoprogression across the cerebral cortex. In our earlier MTG analysis, the fraction of astrocytic nuclei expressing *ACO1* declined with

Thal phase and CERAD score [19]. Here the decline was negative in all ten regions, passed correction in a donor-level model across 650 cell-type × gene tests, and held without MTG, with a global instead of a regional score, after adjustment for library size and astrocyte composition, in every abundant astrocyte supertype and in nucleus-level count models. The nucleus-level model released by the SEA-AD consortium gave a negative estimate in all 59 astrocytic comparisons. The nine regions added in this dataset therefore replicate the MTG observation and extend it from temporal neocortex to allocortex, association cortex and primary visual cortex.

Other genes changed in the same direction with less certainty. *GLUD1* passed FDR in MTG and, after covariate adjustment, in DFC and AnG, and it was as consistent in direction as *ACO1*. Its pooled effect was small, however, and it disappeared in the joint nucleus-level model, so we treat it as a supporting observation. *MDH1* and *IDH3G* showed comparable or stronger pooled evidence than *GLUD1* without passing correction. *MDH1* is expressed more highly in neurons, and its astrocytic signal could partly reflect neuronal transcripts released during tissue dissociation and captured with astrocytic nuclei (ambient RNA; [45]), a contribution that would decline as neurons are lost. The direction of these changes agrees with the lower expression of TCA-cycle enzymes reported in AD brain [47] and with the mitochondrial and glycolytic deficits of patient-derived AD astrocytes [13]. The *ACO1* decline was not confined to astrocytes. It also appeared in Vip, Chandelier and Lamp5 interneurons, but not in several excitatory neuron subclasses. Inhibitory neuron populations are lost as AD progresses [18], so surviving interneuron nuclei may not be representative, and we read these neuronal results with caution.

*ACO1* encodes a bifunctional protein. With a [4Fe-4S] cluster, it functions as the cytosolic aconitase that interconverts citrate and isocitrate. Without the cluster, under iron deficiency or oxidative stress, it acts as IRP1, which binds iron-responsive elements to control ferritin translation and transferrin receptor mRNA stability [5, 6]. IRP1 also binds an iron-responsive element in the 5*^′^*-untranslated region of the amyloid precursor protein transcript [20, 21]. Brain iron is elevated in AD and associated with faster cognitive decline [22, 23], and cerebrospinal fluid ferritin predicts AD outcomes [24, 48]. Our data cannot determine which *ACO1* function is affected, or whether both are. The switch between the two forms is set post-translationally by the iron-sulfur cluster [5], the panel did not include other iron-regulatory genes such as *IREB2*, *TFRC* or the ferritin genes, and transcript levels in nuclei do not report protein abundance or activity. In the genome-wide co-variation analysis, *ACO1* co-varied across donors with *GOT1* and *FBXL5* (an iron sensor that controls the stability of IRP2 [49, 50]), but not with ferritin, *TFRC* or *IREB2* transcripts. At the level of gene sets, iron-homeostasis genes shifted towards positive co-variation with *ACO1*, led by *FBXL5*, the other components of its ubiquitin ligase and iron transporters, whereas ferritin and *TFRC* did not. Because IRPs act on ferritin translation and on *TFRC* mRNA stability rather than on transcription, nuclear transcript levels may not reveal such effects. A link between the *ACO1* decline and astrocytic iron handling is therefore a hypothesis for direct testing, not a conclusion of this study.

The co-variation analysis also changes how the correlations between panel genes should be read. Without adjustment, *ACO1* appeared to move with *GLUD1* and several TCA-cycle genes, which would suggest a coordinated metabolic decline. After adjustment for pseudoprogression, technical covariates and hidden factors, most of these correlations disappeared, including *ACO1*–*GLUD1*. What remained was a link between *ACO1* and *GOT1*, and a group in which *MDH1* co-varied with TCA-cycle and pyruvate dehydrogenase genes and shared *GOT1* as a partner. *GOT1* and *MDH1* are the cytosolic enzymes of the malate–aspartate shuttle, which transfers reducing equivalents from the cytosol into mitochondria. Co-variation of cytosolic aconitase with these enzymes fits a common donor-level program for cytosolic citrate and oxaloacetate handling, but co-variation across donors does not show that the genes regulate one another or that their products interact. The lipogenic group of *ACLY*, *ACACA* and *FASN*, with *FASN* tracking sterol regulatory element-binding protein targets, agrees with known co-regulation of lipogenic genes [46]. That group was unrelated to *ACO1*. The regional pattern needs careful reading. Within-region significance appeared only in MTG, the largest region, but this is what the design predicts if the effect is shared. Most regions had 80% power only for correlations of 0.42 or larger before correction, and an association of the pooled size would reach FDR in a 43-donor region about one time in three at best. MEC and DFC have nearly as many donors as MTG, yet their *ACO1* estimates were somewhat smaller and, because few other tests in those regions carried signal, their FDR threshold was close to the Bonferroni level. No test of regional difference passed correction, and the staging meta-regression could detect only gradients of about 0.4 in *ρ* between allocortex and V1C. The data are thus consistent with a cortex-wide decline but cannot exclude moderate regional differences, including a gradient along the staging sequence. The pooled donor-level model, which uses all 532 samples and the shared donor structure, is the appropriate basis for inference, and we have based our conclusions on it. The SEA-AD multiregional analyses themselves describe both shared and region-specific cellular vulnerability [27], so a cortex-wide astrocytic change is compatible with the wider dataset.

*SLC13A5* remained astrocyte-enriched in every region, as in MTG [19], and showed no detectable association with pseudoprogression. The data do not show a change, but they cannot exclude a modest one: the confidence interval excludes a decline as steep as that of *ACO1*, but it includes declines of the size estimated for *GLUD1* and *MDH1*, and most point estimates were negative. *SLC13A5* is detected in about 15% of astrocytic nuclei, so donor means are noisy, which further limits the power to detect a modest change. Within these limits, the data give no sign that astrocytic *SLC13A5* expression falls in step with *ACO1*, and the two genes correlated only weakly across donors.

Several limitations apply. Power was the main one, as quantified above: seven of ten regions had 34 to 43 donors, and the pooled model had less than 50% power for effects of the size estimated for *GLUD1* and *MDH1*. Because CPS varies mainly between donors, most of the information on the CPS slope comes from the 84 donors, not from the 532 donor–region samples. All associations are cross-sectional, and CPS is a model-derived ordering of donors. The gene-set analysis of *ACO1* partners was exploratory: over-representation among specific partners was not significant, the rank-based test does not account for correlation between genes, and its neuronal and ciliary signal may partly reflect ambient RNA from neurons. Local and Global scores were highly correlated within regions, so the analysis does not separate local from global burden, although the main results held with either. Lewy body disease was present only among donors profiled in MTG, DFC and MEC (Table 1), and LEC lacks a Local score. MTG data also entered our earlier study, so the MTG estimate is not an independent replication; the leave-MTG-out analysis addresses this. In the co-variation analysis, meta-analytic *p* values are optimistic because regions share donors, which is why we required the donor-averaged check, and removing hidden factors can both remove real biology and induce correlations; the partner lists are therefore hypotheses. Ambient RNA from neurons could contribute to astrocytic signals for neuron-enriched genes such as *MDH1* [45]. The panel was chosen *a priori* and nucleus-level models were fitted for all its genes, but transcript abundance in nuclei does not measure protein level, activity or flux.

These results point to specific experiments. Cytosolic aconitase activity and IRP1 RNA-binding activity [5] could be measured in astrocytes isolated from the cerebral cortex of donors with AD and of age-matched donors without AD neuropathology, together with FBXL5 and IRP2 protein levels [49, 50]. Immunohistochemistry for ACO1/IRP1 and ferritin across Braak stages would show whether the transcript decline reaches the protein. In human iPSC-derived astrocytes, including those from patients with AD [13], stable-isotope tracing, in which ^13^C-labeled glucose or glutamate is followed into citrate and its products by NMR or mass spectrometry [8], would show whether lower *ACO1* changes how citrate is partitioned among TCA-cycle oxidation, extracellular release and cytosolic use.

## 5. Conclusion

In summary, astrocytic *ACO1*, which encodes cytosolic aconitase and IRP1, declines with AD pseudoprogression across ten cortical regions of the SEA-AD cohort. *GLUD1* and *MDH1* decline in the same direction with weaker and less robust evidence, and *SLC13A5* shows no detectable change. Beyond pseudoprogression, *ACO1* co-varies across donors with *GOT1* and, less consistently, with *FBXL5*, whereas its correlations with *GLUD1* and TCA-cycle genes follow broader donor-level axes. Larger regional cohorts will be needed to tell whether the *ACO1* decline differs between regions, and protein and activity measurements to tell whether it reflects a change in astrocytic citrate metabolism, iron regulation or both.

## Acknowledgments

We thank the Allen Institute for Brain Science, the University of Washington and Kaiser Permanente Washington Health Research Institute, and the participants of the Adult Changes in Thought study and the UW ADRC, for making the SEA-AD data publicly available.

## Author contributions

Bruna Klippel Ferreira, Patricia Fernanda Schuck and Gustavo Costa Ferreira: Conceptualization; Writing – original draft; Writing – review and editing. Hércules Rezende Freitas: Conceptualization; Formal analysis; Writing – original draft; Writing – review and editing.

## Data availability

The SEA-AD snRNA-seq data analyzed in this study are publicly available from the Registry of Open Data on AWS (`s3://sea-ad-single-cell-profiling/`); donor metadata and pseudoprogression scores are available at https://sea-ad.org. The executable analysis notebook (Supplementary File 1), the power calculations (Supplementary File 2) and the genome-wide co-variation notebook (Supplementary File 3) and all result tables (Supplementary Tables S1 to S25) accompany this article.

## Declaration of generative AI and AI-assisted technologies in the writing process

During the preparation of this work the authors used Claude Opus 5.5 (Anthropic) to assist with writing and reviewing analysis code, cross-checking numerical results against the analysis outputs, and editing the language of the manuscript. After using this tool, the authors reviewed and edited the content as needed and take full responsibility for the content of the published article.

## Supplementary material

**Supplementary Tables S1–S25** (Excel workbook; one sheet per table, captions in the first sheet). S1, genes of the citrate-handling panel: protein, EC number, compartment and function. S2, donors, nuclei, astrocytic nuclei, subclasses and CPS range by region. S3, Spearman associations with CPS for every region × subclass × gene, with sensitivity analyses. S4, pooled donor-level linear mixed models for every subclass × gene, with CPS × region tests. S5, random-effects meta-analyses across all regions, neocortex and allocortex (descriptive). S6, meta-regression on canonical staging rank. S7, Spearman associations at supertype level. S8, stratification by *APOE ε*4 and sex, and pooled interaction tests (S8b). S9, associations with Braak stage and Thal phase. S10, functional-group summaries by region. S11, donor-level gene–gene correlations in astrocytes, unadjusted. S12, nucleus-level NB-GLMMs for the 26 panel genes by region and cell level. S13, joint cross-region NB-GLMMs. S14, CPS *× SLC13A5*^+^ interaction models. S15, *SLC13A5* cellular specificity by region. S16, concordance with the GPBoost model released with the data. S17, sensitivity analyses of the pooled astrocytic models. S18, panel × panel donor-level correlations: unadjusted, adjusted for CPS and covariates, and adjusted for CPS, covariates and hidden factors. S19, summary of genome-wide partners for each panel gene. S20, specific (tier 1) genome-wide partners of the 25 analyzed panel genes. S21, genome-wide partial correlations with astrocytic *ACO1*. S22, predefined gene sets: median partial *ρ* with each panel gene. S23, overrepresentation analysis of tier-1 partners of *ACO1*. S24, preranked gene set enrichment analysis of partial correlations with *ACO1*. S25, power of the within-region Spearman tests by region.

**Supplementary Figures S1–S6** (PDF). S1, *SLC13A5* cellular specificity. S2, all 26 panel genes in astrocytes. S3, donor-level trajectories. S4, agreement between analytical approaches. S5, predefined gene sets and gene set enrichment analysis of *ACO1* partners. S6, statistical power and the regional pattern.

**Supplementary Files 1–3.** Executable notebooks that reproduce all analyses, tables and figures (1, main analysis; 2, power calculations; 3, genome-wide co-variation).

