## Supplemental Data 1 for "Astrocytic aconitase 1 (*ACO1*) expression declines with the progression of Alzheimer’s disease neuropathology across ten regions of the human cerebral cortex"

### Supplementary Figures S1–S6

Astrocytic aconitase 1 (*ACO1*) expression declines with the progression of Alzheimer’s disease neuropathology across ten regions of the human cerebral cortex


Bruna Klippel Ferreira[a], Patricia Fernanda Schuck[a], Gustavo da Costa Ferreira[a], Hércules Rezende Freitas[b].

[a]Laboratório de Erros Inatos do Metabolismo, Programa de Bioquímica e Biofísica Celular, Instituto de Bioquímica Médica Leopoldo de Meis, Universidade Federal do Rio de Janeiro, 21941-599, Rio de Janeiro, Brazil.

[b]Laboratório de Informática em Saúde (LabInfoS), Departamento de Ciências Médicas Integradas, Faculdade de Ciências Médicas, Universidade do Estado do Rio de Janeiro, 28905-320, Cabo Frio, Brazil.


Region abbreviations: HIP, hippocampus; MEC and LEC, medial and lateral entorhinal cortex; ITG, MTG and STG, inferior, middle and superior temporal gyri; FI, frontal insula; DFC, dorsolateral prefrontal cortex; AnG, angular gyrus; V1C, primary visual cortex. Other abbreviations: CPS, continuous pseudoprogression score; FDR, Benjamini–Hochberg false discovery rate; LMM, linear mixed model; NB-GLMM, negative-binomial generalized linear mixed model.

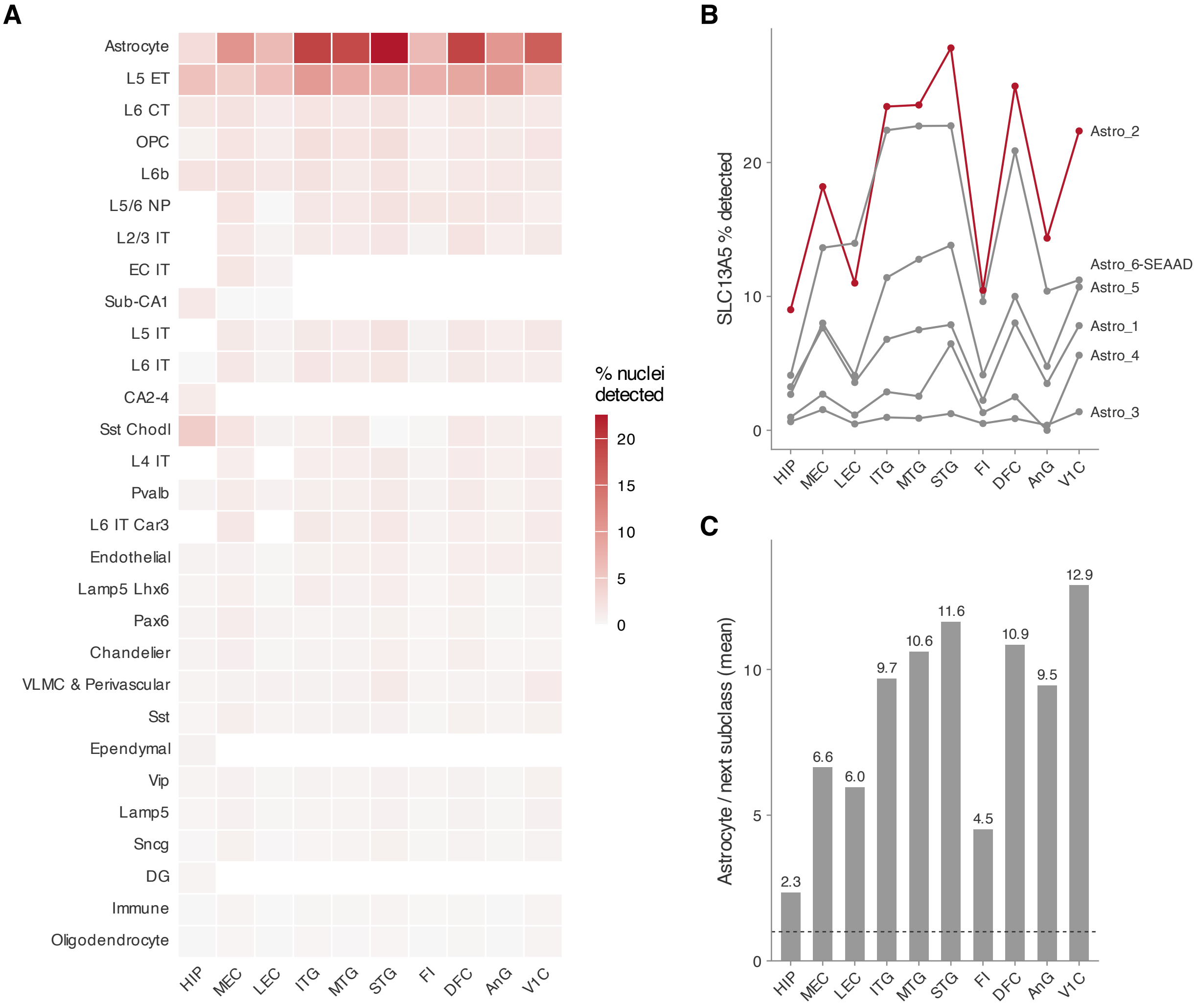


**Figure S1.** *SLC13A5* cellular specificity across ten regions. (A) Percentage of nuclei with *SLC13A5* detected, by subclass and region. (B) Detection in the six astrocyte supertypes by region; Astro_2 in red. (C) Ratio of astrocytic mean expression to that of the next-highest subclass (Table S15).

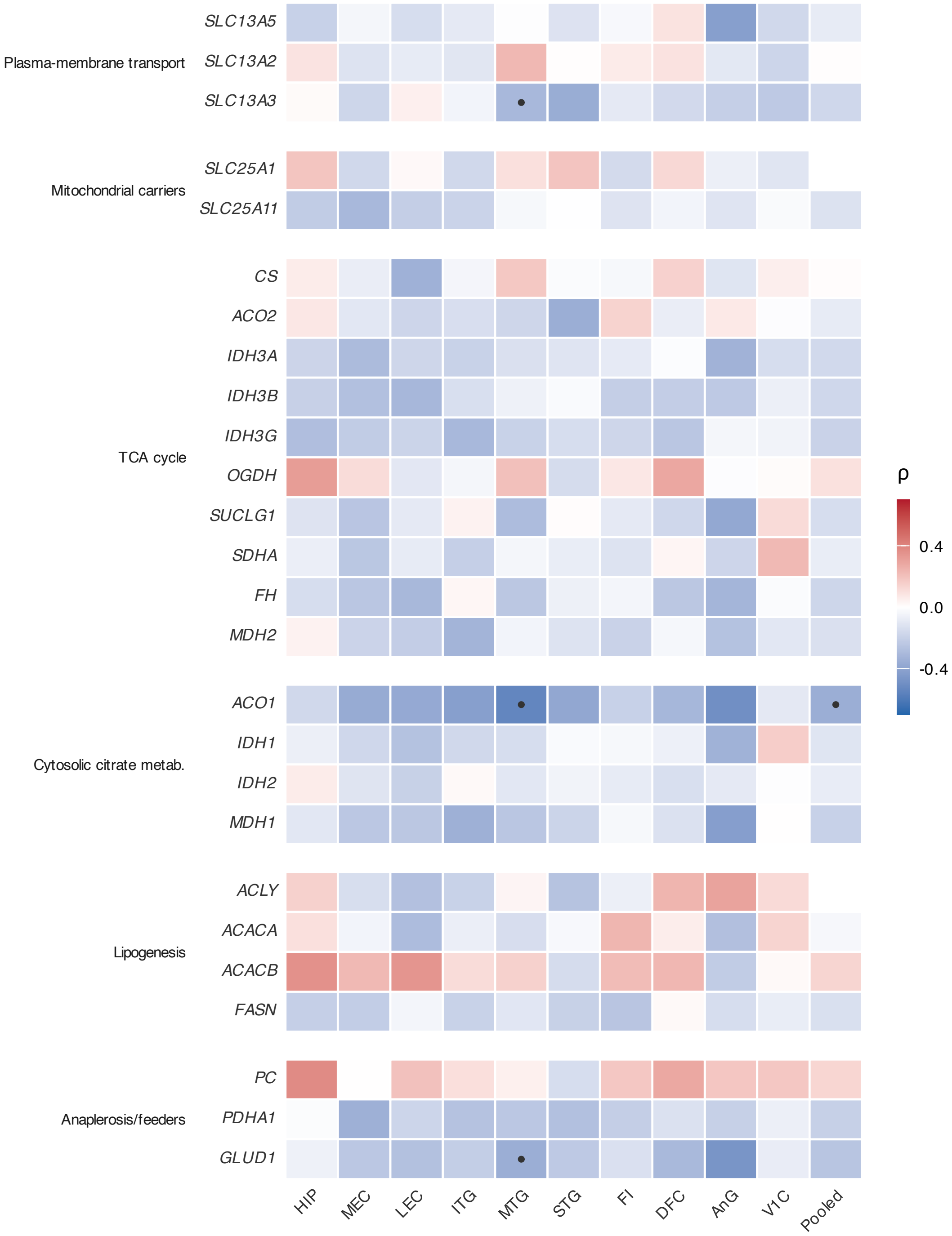



**Figure S2.** Astrocytic Spearman $\rho$ with CPS for all 26 panel genes in each region, grouped by function, with the random-effects pooled $\rho$. Dots mark within-region FDR $< 0.05$ and, in the pooled column, donor-level LMM FDR $< 0.05$ (Tables S3 to S5).

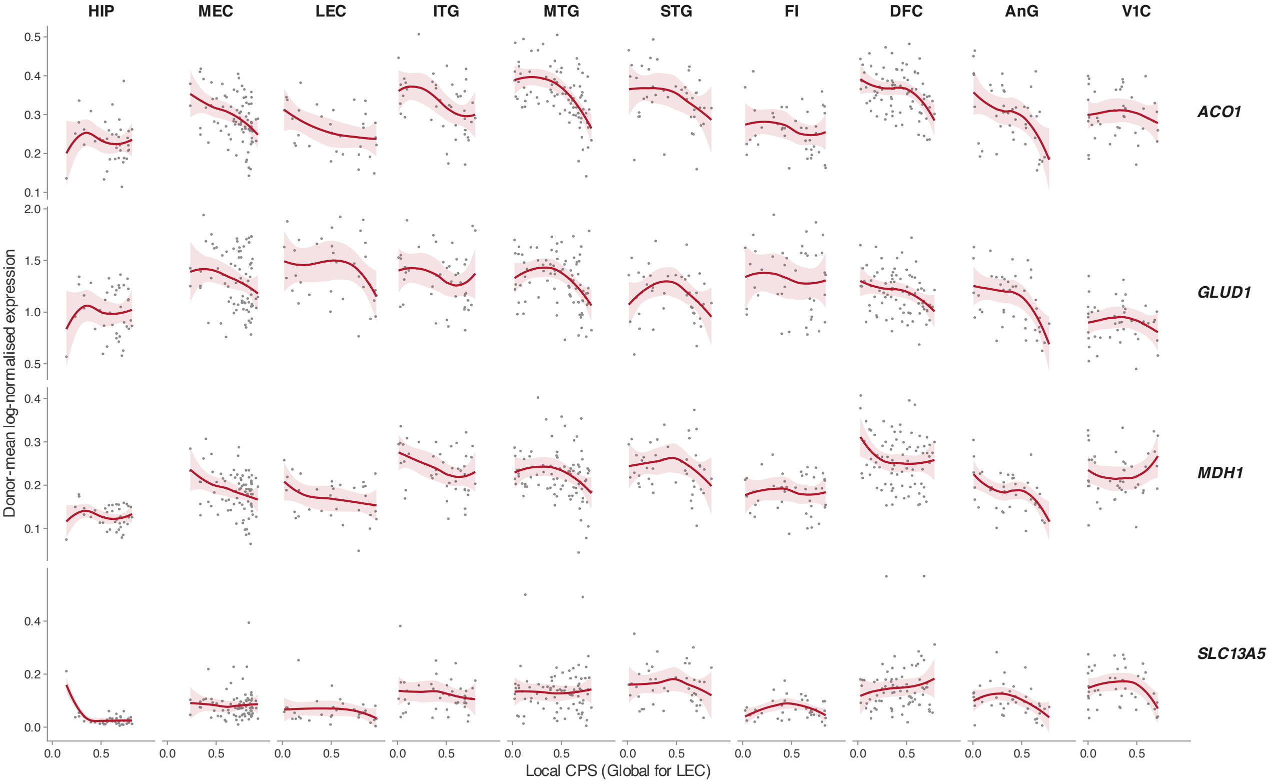



**Figure S3.** Donor-mean astrocytic expression of *ACO1*, *GLUD1*, *MDH1* and *SLC13A5* against CPS in each region (Global CPS for LEC), with LOESS fits and 95% bands.

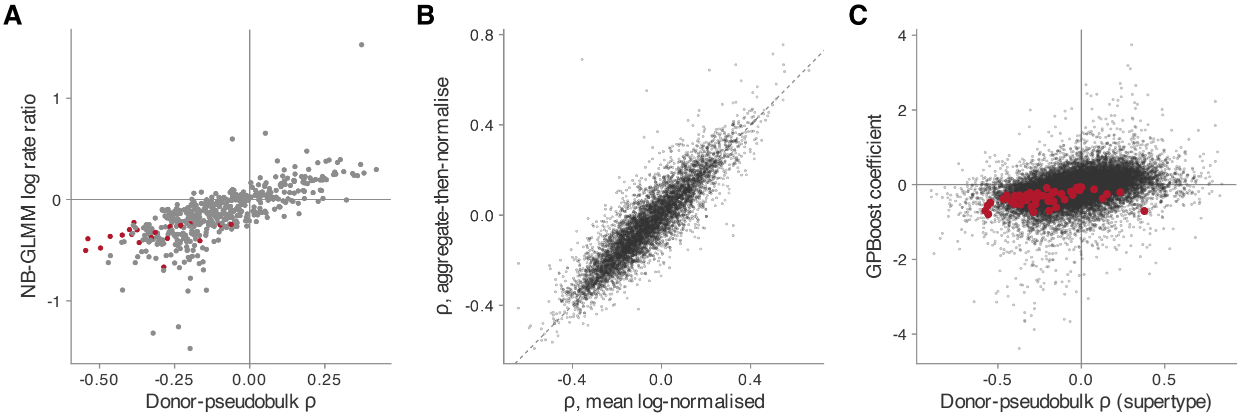


**Figure S4.** Agreement between analytical approaches. (A) Nucleus-level NB-GLMM log rate ratio against donor-pseudobulk $\rho$ for converged fits of the 26 panel genes in astrocytes and Astro_2 nuclei (Table S12). (B) Aggregate-then-normalise against mean log-normalized pseudobulk $\rho$ for all region $\times$ subclass $\times$ gene tests (Table S3). (C) Local-CPS coefficient of the GPBoost model released with the data against supertype-level pseudobulk $\rho$ (Table S16). *ACO1* in red.

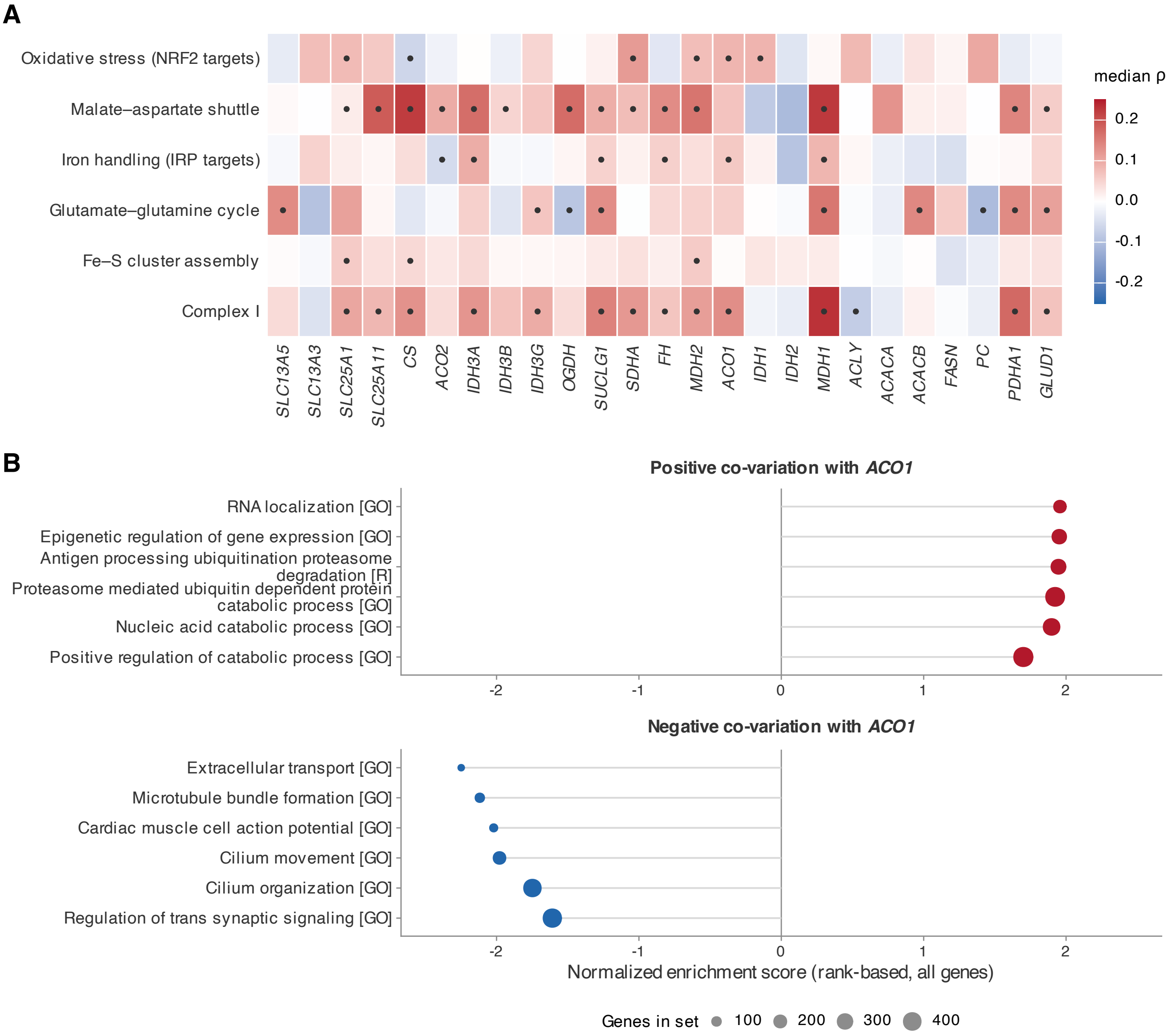


**Figure S5.** Gene sets and co-variation with astrocytic *ACO1*. (A) Median partial $\rho$ of predefined gene sets with each panel gene (adjusted for CPS, covariates and hidden factors; a panel gene that belongs to a set is left out of it). Dots, Wilcoxon $p < 0.05$ against all other genes (exploratory; Table S22). (B) Gene sets shifted towards positive or negative co-variation with *ACO1* in a preranked gene set enrichment analysis of the partial $\rho$ of all 17,993 genes tested (up to six non-redundant terms per direction, FDR $< 0.05$; GO, Gene Ontology biological process; R, Reactome; K, KEGG). Point size, genes in the set. Over-representation among tier-1 partners was not significant (Table S23). $p$ values are optimistic because genes within a set co-vary (Table S24).

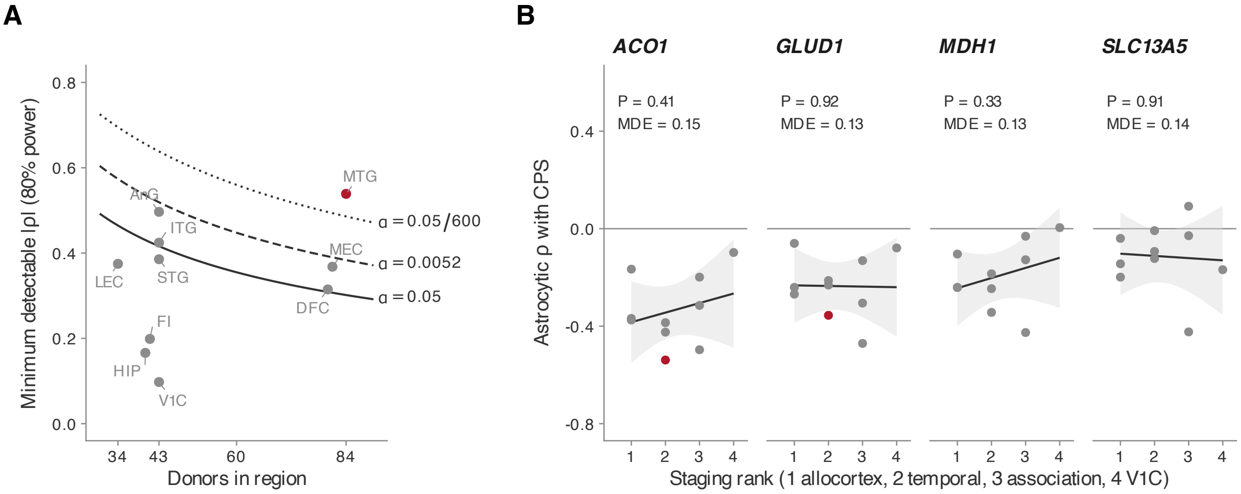



**Figure S6.** Statistical power and the regional pattern. (A) Smallest true $|\rho|$ detectable with 80% power, by number of donors per region (Fisher $z$), at three two-sided $\alpha$ levels: uncorrected (0.05); the largest raw $p$ declared significant at FDR $< 0.05$ in MTG (0.0052); and the Bonferroni level that the Benjamini–Hochberg procedure approaches when a single association is present among about 600 tests. Points, observed astrocytic *ACO1* $|\rho|$ in each region (red, within-region FDR $< 0.05$; Table S25). (B) Region-level astrocytic $\rho$ against canonical staging rank (1, allocortex; 2, temporal neocortex; 3, association cortex; 4, V1C), with the meta-regression $p$ and the minimum detectable slope (MDE; Fisher $z$ per rank, 80% power; Table S6).
