## Supplemental Data 3 for "Astrocytic aconitase 1 (*ACO1*) expression declines with the progression of Alzheimer’s disease neuropathology across ten regions of the human cerebral cortex": README.md

# Supplementary Files 1–3

Astrocytic aconitase 1 (ACO1) expression declines with the progression of Alzheimer’s disease neuropathology across ten regions of the human cerebral cortex. Ferreira BK, Schuck PF, Ferreira GC, Freitas HR.

| Supplementary File | Files in this folder | What it does |
|---|---|---|
| 1. Main analysis | `Supplementary_File_1_SLC13A5_multiregion_supplementary.qmd` (notebook), `Supplementary_File_1_SLC13A5_multiregion_supplementary.html` (rendered), `Supplementary_File_1_run_multiregion.sh`, `Supplementary_File_1_environment.yml`, `Supplementary_File_1_build_supplementary_tables.R` | Downloads the SEA-AD Multiregion data, extracts the 26-gene panel, fits every model and writes all figures and Supplementary Tables S1–S25 (CSV). `Supplementary_File_1_build_supplementary_tables.R` assembles the CSVs into `Supplementary_Tables_S1-S25.xlsx`. |
| 2. Power calculations | `Supplementary_File_2_power_calculations.py` | Reproduces Supplementary Table S25 and the power figures quoted in the text from Tables S3–S6. |
| 3. Genome-wide co-variation | `Supplementary_File_3_panel_donor_partners.qmd`, `Supplementary_File_3_partner_helpers.R`, `Supplementary_File_3_run_partners.sh` | Partial correlations of each panel gene with all genes in the astrocyte pseudobulk. Its results feed section 8 of File 1 (Figure 4, Figure S5, Tables S18–S24). |

## Order of execution

The rendered report of File 1 shows `<project folder>` and `~` in place of local paths on the authors' computer; paths are set when the notebook runs and do not need editing.

1. `bash Supplementary_File_3_run_partners.sh` (File 3). Results go to `~/SEAAD_aco1_partners_work/results/`.
2. `bash Supplementary_File_1_run_multiregion.sh` (File 1). The first run takes several hours, mostly downloads. Tables go to `supplementary_tables/` and figures to `figs_multiregion/` in this folder.
3. `Rscript Supplementary_File_1_build_supplementary_tables.R` (optional). Writes the Excel workbook here.
4. `python Supplementary_File_2_power_calculations.py` (File 2).

File 2 reads the CSVs in `supplementary_tables/` (this folder or one level up). If they are absent, it reads the sheets of `Supplementary_Tables_S1-S25.xlsx` (this folder or one level up). It therefore runs directly from the submission folder without rerunning File 1.

## Requirements

- Quarto.
- R ≥ 4.3 with dplyr, tidyr, ggplot2, patchwork, scales, metafor, lme4, lmerTest, glmmTMB, jsonlite, knitr, openxlsx, data.table, Matrix, rhdf5 (Bioconductor) and ggrepel. enrichR is optional.
- Python 3.11 with the environment in `Supplementary_File_1_environment.yml` for the extraction engine.
- For File 2: numpy, pandas, scipy and openpyxl.

## Data

All data are public. The SEA-AD Multiregion snRNA-seq release is at `s3://sea-ad-single-cell-profiling/` (files dated 2026-06-22), together with the continuous pseudoprogression scores (`Global_and_Local_CPS.20260105.csv`).
