## Supplemental Data 3 for "Astrocytic aconitase 1 (*ACO1*) expression declines with the progression of Alzheimer’s disease neuropathology across ten regions of the human cerebral cortex": Supplementary_File_1_build_supplementary_tables.R

```
# Supplementary_File_1_build_supplementary_tables.R
# Builds one Excel workbook with Supplementary Tables S1-S25 (one sheet per table)
# from the CSV files written by Supplementary_File_1_SLC13A5_multiregion_supplementary.qmd.
# Run from this folder after Supplementary File 1. Requires: openxlsx

suppressPackageStartupMessages(library(openxlsx))

in_dir  <- "supplementary_tables"
out_dir <- "."   # workbook is written next to this script
dir.create(out_dir, showWarnings = FALSE, recursive = TRUE)
out_file <- file.path(out_dir, "Supplementary_Tables_S1-S25.xlsx")

# ---- files in table order: S1, S2, ..., S8, S8b, ..., S25 ----------------------------
f   <- list.files(in_dir, "^TableS\\d+b?_.*\\.csv$", full.names = TRUE)
num <- as.integer(sub("^TableS(\\d+).*", "\\1", basename(f)))
suf <- sub("^TableS\\d+(b?)_.*", "\\1", basename(f))
o   <- order(num, suf)
f   <- f[o]; sheet <- paste0("S", num, suf)[o]

# ---- titles and descriptions ------------------------------------------------------------
TITLE <- c(
  S1  = "Genes of the citrate-handling panel",
  S2  = "Donors, nuclei and pseudoprogression scores by region",
  S3  = "Within-region associations with CPS by subclass and gene",
  S4  = "Pooled donor-level linear mixed models by subclass and gene",
  S5  = "Random-effects meta-analyses across regions (descriptive)",
  S6  = "Meta-regression on canonical staging rank",
  S7  = "Within-region associations with CPS by supertype and gene",
  S8  = "Associations stratified by APOE \u03b54 carrier status and sex",
  S8b = "CPS \u00d7 APOE \u03b54 and CPS \u00d7 sex interactions in the pooled model",
  S9  = "Associations with Braak stage and Thal phase",
  S10 = "Functional-group summaries of astrocytic associations",
  S11 = "Donor-level gene\u2013gene correlations in astrocytes, unadjusted",
  S12 = "Nucleus-level negative-binomial mixed models by region",
  S13 = "Joint cross-region nucleus-level negative-binomial mixed models",
  S14 = "CPS \u00d7 SLC13A5-positive interaction in astrocytic nuclei",
  S15 = "SLC13A5 cellular specificity by region",
  S16 = "Concordance with the GPBoost model released with the data",
  S17 = "Sensitivity analyses of the pooled astrocytic models",
  S18 = "Panel \u00d7 panel donor-level correlations before and after adjustment",
  S19 = "Summary of genome-wide partners of each panel gene",
  S20 = "Specific (tier 1) genome-wide partners of the panel genes",
  S21 = "Genome-wide partial correlations with astrocytic ACO1",
  S22 = "Predefined gene sets: median partial correlation with each panel gene",
  S23 = "Over-representation analysis of tier-1 partners of ACO1",
  S24 = "Preranked gene set enrichment analysis of partial correlations with ACO1",
  S25 = "Power of the within-region Spearman tests")

DESC <- c(
  S1  = "One row per gene of the 26-gene panel, in analysis order. group, functional group; EC, Enzyme Commission number (empty for transporters); compartment, main subcellular location; function_in_citrate_handling, role of the gene product in citrate transport or metabolism.",
  S2  = "One row per region and one for all regions (ALL). staging_rank, canonical staging rank (1, allocortex; 2, temporal neocortex; 3, association cortex; 4, V1C); APOE4_carriers, donors with at least one APOE \u03b54 allele; CPS_type, Local CPS, or Global CPS for LEC, which has no Local score; CPS_min/median/max, range of CPS; nuclei and astrocyte_nuclei, after quality control; subclasses, subclasses with pseudobulk samples of at least 10 nuclei.",
  S3  = "Spearman correlation between donor-mean expression and CPS for every region \u00d7 subclass \u00d7 gene with at least 8 donors. rho_lo/rho_hi, 95% CI (Fisher z with Bonett\u2013Wright variance); z/vz, Fisher z and its variance; ols_slope, least-squares slope; rho_cpm/p_cpm, aggregate-then-normalise pseudobulk; adj_beta_sd/adj_p, linear model of standardised expression on CPS adjusted for sex, age at death, APOE \u03b54 and post-mortem interval; FDR, FDR_cpm, adj_FDR, Benjamini\u2013Hochberg FDR within region.",
  S4  = "Linear mixed model z ~ CPS + region + (1 | donor) on expression standardised within region, for every subclass \u00d7 gene. beta_sd_per_cps, change in SD per CPS unit; p_cps_x_region, likelihood-ratio test of a CPS \u00d7 region interaction; FDR and FDR_interaction, Benjamini\u2013Hochberg FDR across the 650 models.",
  S5  = "Random-effects (REML) meta-analyses of region-level Fisher z for all regions, neocortex and allocortex (column set). Regions share donors, so p values are descriptive. k, regions; I2 and tau2, heterogeneity; Q_p, p value of Cochran's Q; n_neg, regions with negative rho; n_sig_regions, regions with within-region FDR < 0.05.",
  S6  = "Meta-regression of region-level Fisher z on canonical staging rank (1 to 4). slope_z_per_stage, change in Fisher z per rank; R2, proportion of between-region heterogeneity explained; rho_stage, Spearman correlation of region-level rho with rank.",
  S7  = "As Table S3, at the level of supertypes within each subclass.",
  S8  = "Spearman correlations with CPS within strata of APOE \u03b54 carrier status and of sex, by region and cell level.",
  S8b = "Interaction terms (CPS \u00d7 APOE \u03b54 carrier status, CPS \u00d7 sex) added to the pooled astrocytic mixed model.",
  S9  = "Spearman correlations of astrocytic expression with Braak stage and Thal phase by region. These stages and CPS derive from the same neuropathology; descriptive.",
  S10 = "Astrocytic associations summarised by functional group and region. mean_rho, mean Spearman rho of the group's genes; se, standard error; prop_negative, proportion of negative rho; n_sig, genes with within-region FDR < 0.05.",
  S11 = "Spearman correlations between panel genes across donors in astrocytes, by region, without adjustment.",
  S12 = "Model count ~ CPS + offset(log library size) + (1 | donor), fitted per region and gene for all astrocytes and for Astro_2 nuclei (up to 500 nuclei per donor and region, fixed seed). detection, fraction of astrocytic nuclei with at least one UMI in the region; status, converged, not converged, or below detection (< 1%, not fitted); nb_glmm_log_coef, log rate ratio per CPS unit; nb_glmm_FDR, Benjamini\u2013Hochberg FDR across converged fits within region and level; pseudobulk_rho/FDR, the corresponding values of Table S3 or S7; direction_agree, same sign in both analyses.",
  S13 = "Model given in the model column, fitted across all regions with random intercepts for donor and for donor within region. detection, fraction of all astrocytic nuclei with at least one UMI; status as in Table S12; coef, log rate ratio per CPS unit; FDR, Benjamini\u2013Hochberg FDR across converged genes.",
  S14 = "Model count ~ CPS \u00d7 SLC13A5-positive + offset(log library size) + (1 | donor) by region and gene. cps_coef_in_neg, CPS coefficient in SLC13A5-negative nuclei; pos_vs_neg, difference at CPS = 0; cps_x_pos, interaction; FDR_interaction, Benjamini\u2013Hochberg FDR of the interaction.",
  S15 = "Astrocytic SLC13A5 expression by region. astro_mean and astro_pct, mean expression and percentage of nuclei detected in astrocytes; next_subclass and next_mean, subclass with the next-highest mean; fold, astrocytic mean divided by next_mean; astro_rank, rank of astrocytes among subclasses.",
  S16 = "Local-CPS coefficients of the nucleus-level GPBoost model released with the data (gp_coef; gp_p_adj, its adjusted p) and our supertype-level Spearman rho and FDR, by region \u00d7 supertype \u00d7 gene.",
  S17 = "Pooled astrocytic mixed model under the primary specification and sensitivity analyses: Global CPS, rank-inverse-normal expression, adjustment for log library size and Astro_2 fraction, and each region left out in turn. beta, SD per CPS unit.",
  S18 = "Partial Spearman correlations between panel genes across donors, meta-analysed over regions. rho_unadjusted, no adjustment; rho_cps_covariates, adjusted for CPS and measured covariates; rho_adjusted, additionally adjusted for three hidden factors; I2, heterogeneity; same_sign, regions with the same sign; rho_donor_avg, correlation of donor-averaged residuals; tier, 1 specific or 2 broad axis; retained, FDR < 0.05 and |rho| >= 0.2 after full adjustment.",
  S19 = "For each panel gene analysed (25; SLC13A2 did not pass the expression filter): regions, regions analysed; rho_with_CPS, correlation with CPS; tier1_pos/tier1_neg, specific positive and negative partners; tier2, broad-axis partners; max_hidden, largest |rho| with a hidden factor; top_positive/top_negative, strongest partners.",
  S20 = "All tier-1 partners of each panel gene, with the columns of Table S21.",
  S21 = "Partial Spearman correlation of every gene passing the expression filter (17,993) with astrocytic ACO1. rho_meta, fully adjusted (CPS, covariates, three hidden factors), random-effects meta-analysis over k regions; *_no_pcs, without hidden factors; rho_raw_mean, unadjusted mean over regions; rho_donor_avg, donor-averaged check; fdr columns, Benjamini\u2013Hochberg FDR over genes; tier, 1 specific or 2 broad axis.",
  S22 = "Median adjusted partial rho of predefined gene sets (iron handling, Fe\u2013S cluster assembly, malate\u2013aspartate shuttle, glutamate\u2013glutamine cycle, NRF2 targets, complex I) with each panel gene; p, Wilcoxon test against all other genes (exploratory).",
  S23 = "Tier-1 partners of ACO1, positive (199) and negative (178) separately, tested against the 17,993 genes analysed in MSigDB GO biological process, Reactome and KEGG (legacy) sets of 10 to 500 genes. GeneRatio, partners in set / partners annotated; BgRatio, background genes in set / background annotated; p.adjust, Benjamini\u2013Hochberg FDR within collection and direction; gsea_NES/gsea_FDR, the same term in Table S24; kept_after_pruning, retained after removal of redundant terms (display only).",
  S24 = "Preranked gene set enrichment analysis of the adjusted partial rho of all 17,993 genes with ACO1 (ACO1 itself excluded), same collections as Table S23. gsea_NES, normalized enrichment score; gsea_FDR, Benjamini\u2013Hochberg FDR within collection; core_enrichment, leading-edge genes; kept_after_pruning, as in Table S23. p values are optimistic because genes within a set co-vary.",
  S25 = "Minimum true |rho| detectable with 80% power (two-sided) in the within-region Spearman tests, by region. tests_m, tests in the region (Table S3); alpha_MTG_threshold, largest raw p declared significant at FDR < 0.05 in MTG; min_rho_* columns, Fisher approximation unless stated (Bonett\u2013Wright variance (1 + rho^2/2)/(n - 3)); power_rho035_*, power to detect rho = 0.35, the size of the pooled astrocytic ACO1 association.")

ABBREV <- paste(
  "Abbreviations: AnG, angular gyrus; CPS, continuous pseudoprogression score; DFC, dorsolateral prefrontal cortex;",
  "FDR, false discovery rate; FI, frontal insula; GSEA, gene set enrichment analysis; HIP, hippocampus;",
  "ITG, MTG, STG, inferior, middle and superior temporal gyri; LEC, MEC, lateral and medial entorhinal cortex;",
  "LMM, linear mixed model; NB-GLMM, negative-binomial generalized linear mixed model; ORA, over-representation analysis;",
  "SD, standard deviation; UMI, unique molecular identifier; V1C, primary visual cortex.")

stopifnot(length(f) == 26, all(sheet %in% names(TITLE)), all(sheet %in% names(DESC)))

# ---- workbook --------------------------------------------------------------------------
wb   <- createWorkbook()
s_tt <- createStyle(textDecoration = "bold", fontSize = 12)
s_hd <- createStyle(textDecoration = "bold", border = "bottom", wrapText = TRUE, valign = "top")
s_wr <- createStyle(wrapText = TRUE, valign = "top")

col_widths <- function(d) {                       # width from header and first 500 rows, capped
  w <- vapply(seq_along(d), function(j) {
    x <- c(names(d)[j], format(head(d[[j]], 500)))
    max(nchar(x, type = "width"), na.rm = TRUE)
  }, numeric(1))
  pmin(pmax(w + 2, 8), 45)
}

tabs <- lapply(f, read.csv, check.names = FALSE, stringsAsFactors = FALSE)
names(tabs) <- sheet

addWorksheet(wb, "Contents")
writeData(wb, "Contents", "Supplementary Tables S1\u2013S25", startRow = 1)
addStyle(wb, "Contents", s_tt, rows = 1, cols = 1)
writeData(wb, "Contents", ABBREV, startRow = 2)
contents <- data.frame(Sheet = sheet, Title = unname(TITLE[sheet]), Description = unname(DESC[sheet]),
                       Rows = vapply(tabs, nrow, integer(1)), Columns = vapply(tabs, ncol, integer(1)))
writeData(wb, "Contents", contents, startRow = 4, headerStyle = s_hd)
setColWidths(wb, "Contents", cols = 1:5, widths = c(7, 45, 110, 8, 9))
addStyle(wb, "Contents", s_wr, rows = 5:(4 + nrow(contents)), cols = 2:3, gridExpand = TRUE)
freezePane(wb, "Contents", firstActiveRow = 5)

for (s in sheet) {
  d <- tabs[[s]]
  addWorksheet(wb, s)
  writeData(wb, s, sprintf("Table %s. %s", s, TITLE[[s]]), startRow = 1)
  addStyle(wb, s, s_tt, rows = 1, cols = 1)
  writeData(wb, s, d, startRow = 3, headerStyle = s_hd, keepNA = FALSE)
  setColWidths(wb, s, cols = seq_along(d), widths = col_widths(d))
  freezePane(wb, s, firstActiveRow = 4)
}
saveWorkbook(wb, out_file, overwrite = TRUE)

# ---- check: every sheet matches its CSV -----------------------------------------------
chk <- do.call(rbind, lapply(sheet, function(s) {
  x <- read.xlsx(out_file, sheet = s, startRow = 3, check.names = FALSE)
  data.frame(sheet = s, csv_rows = nrow(tabs[[s]]), xlsx_rows = nrow(x),
             csv_cols = ncol(tabs[[s]]), xlsx_cols = ncol(x))
}))
chk$ok <- with(chk, csv_rows == xlsx_rows & csv_cols == xlsx_cols)
print(chk, row.names = FALSE)
cat(if (all(chk$ok)) "\nPASS: all 26 sheets match their CSV files.\n" else "\nFAIL: see rows with ok = FALSE.\n")
cat("Written:", normalizePath(out_file), "\n")
```
