## Supplemental Data 3 for "Astrocytic aconitase 1 (*ACO1*) expression declines with the progression of Alzheimer’s disease neuropathology across ten regions of the human cerebral cortex": Supplementary_File_1_environment.yml

```
# conda env create -f environment.yml && conda activate seaad-mr
name: seaad-mr
channels: [conda-forge]
dependencies:
  - python=3.11
  - numpy
  - pandas>=2
  - scipy
  - h5py
  - pyarrow
  - requests
  - tqdm          # progress bar | barra de progresso
  - fsspec        # only for stream: true
  - aiohttp       # only for stream: true
```
