## Supplemental Data 3 for "Astrocytic aconitase 1 (*ACO1*) expression declines with the progression of Alzheimer’s disease neuropathology across ten regions of the human cerebral cortex": Supplementary_File_1_run_multiregion.sh

```
#!/usr/bin/env bash
# Supplementary_File_1_run_multiregion.sh -- Supplementary File 1: complete analysis notebook (extraction, statistics, figures, tables).
#   bash Supplementary_File_1_run_multiregion.sh                    # full run (several hours on the first run, mostly downloads)
#   bash Supplementary_File_1_run_multiregion.sh -P max_files:3     # quick trial on 3 donor objects (checks download and extraction only)
# Run Supplementary_File_3_run_partners.sh (Supplementary File 3) first so that section 8 (Figure 4, Figure S5, Tables S18-S24) is included.
# Safe to re-run at any time: finished donor objects are skipped and slow model fits are cached.
set -uo pipefail
cd "$(dirname "$0")"
if command -v conda >/dev/null 2>&1; then
  eval "$(conda shell.bash hook)" && conda activate seaad-mr 2>/dev/null || true
fi
export SEAAD_PYTHON="$(command -v python3 || command -v python)"
mkdir -p render_logs
LOG="render_logs/render_$(date +%Y%m%d_%H%M).log"
echo "Rendering Supplementary_File_1_SLC13A5_multiregion_supplementary.qmd -- full log in $LOG"
echo "Status at any time: cat ~/SEAAD_multiregion_work/progress.txt"
KEEP_AWAKE=""; command -v caffeinate >/dev/null 2>&1 && KEEP_AWAKE="caffeinate -dims"
for attempt in 1 2 3; do
  $KEEP_AWAKE quarto render Supplementary_File_1_SLC13A5_multiregion_supplementary.qmd "$@" >>"$LOG" 2>&1 && {
    echo "Finished. Open Supplementary_File_1_SLC13A5_multiregion_supplementary.html"
    echo "Tables: supplementary_tables/ ; figures: figs_multiregion/"; exit 0; }
  echo "Render attempt $attempt ended with an error; retrying in 5 min (see $LOG)"
  sleep 300
done
exit 1
```
