## Supplemental Data 3 for "Astrocytic aconitase 1 (*ACO1*) expression declines with the progression of Alzheimer’s disease neuropathology across ten regions of the human cerebral cortex": Supplementary_File_1_SLC13A5_multiregion_supplementary.html

Supplementary notebook: SLC13A5 and citrate metabolism across ten SEA-AD brain regions


#### Table of contents

- 1. Aims and data
- 2. Setup and preflight checks
- 3. Extraction engine (Python)
  - 3.1 Header, config, logging and progress bar
  - 3.2 Chunked .h5ad reading
  - 3.3 Resilient networking and inventory
  - 3.4 Extracting one donor object
  - 3.5 Extraction loop with progress bar
  - 3.6 Merging into pseudobulk
  - 3.7 Allen GPBoost results
  - 3.8 Command line
- 4. Running the extraction
  - 4.1 Inventory and structure check
  - 4.2 Supervised extraction
  - 4.3 Merge and GPBoost
- 5. Donor-pseudobulk statistics
  - 5.1 CPS association within each region
  - 5.2 Supertype level
  - 5.3 Pooling across regions
    - Sensitivity of the pooled astrocytic models
  - 5.4 Regional gradient
  - 5.5 APOE4, sex and neuropathology
  - 5.6 Functional groups, gene–gene correlations and specificity
  - 5.7 External concordance
- 6. Nucleus-level models (astrocytes)
- 7. Figures
  - Supplementary figures
- 8. Donor-level co-variation beyond pseudoprogression
  - 8.1 Panel × panel: unadjusted and adjusted
  - 8.2 Genome-wide partners of each panel gene and of *ACO1*
  - 8.2b Pathways among the genome-wide partners of *ACO1*
  - 8.3 Figure 4 and Figure S5
  - 8.4 Tables S18 to S24
- 9. Key numbers and archiving
  - Supplementary tables

### Supplementary notebook: SLC13A5 and citrate metabolism across ten SEA-AD brain regions

 Code

- Show All Code
- Hide All Code
- ---
- View Source

Reproducible pipeline (Python + R): data extraction, statistics and figures

Author

Hércules Rezende Freitas

Published

November 23, 2026

NoteReproducing this analysis

This notebook is the complete, executable record of the analysis. Python code (data extraction) and R code (statistics and figures) are interleaved; code is folded by default and can be expanded with **Code**. Rendering the notebook regenerates every table and figure from public data:

```
conda env create -f Supplementary_File_1_environment.yml        # Python 3.11, h5py, pandas, scipy, pyarrow, requests, tqdm
conda activate seaad-mr
quarto render Supplementary_File_1_SLC13A5_multiregion_supplementary.qmd
```

R ≥ 4.3 with dplyr, tidyr, ggplot2, patchwork, scales, ggrepel, metafor, lme4, lmerTest, glmmTMB, jsonlite and knitr is also required, together with clusterProfiler (Bioconductor) and msigdbr for the gene-set analyses (section 8.2b). Figures are saved as PDF with the Cairo device when available, so that Unicode characters (en dashes, Greek letters) are embedded correctly. The extraction step transfers 100 to 150 GB from the public SEA-AD bucket (`s3://sea-ad-single-cell-profiling/`) but never stores more than about 2 GB at once, and is restartable: completed donor objects are skipped on re-render, and slow model fits are cached. Parameters in the YAML header control the working folder, the regions analysed and the number of nuclei sampled per donor in the nucleus-level models.

### 1. Aims and data

In the middle temporal gyrus (MTG) of the original SEA-AD release, the plasma-membrane citrate transporter SLC13A5 (NaCT) is expressed predominantly in astrocytes, is enriched in the homeostatic Astro\_2 supertype, and shows stable prevalence across Alzheimer’s pseudoprogression (Schuck et al., 2026, doi:10.3390/cimb48070691). Whether this holds across the cortical regions that pathology reaches at different stages, and how the downstream citrate-handling machinery behaves, has not been examined. The SEA-AD Multiregion release (Travaglini, Gabitto, Ding *et al.*, bioRxiv 2026, doi:10.64898/2026.07.01.734821) profiles ten neo- and allocortical regions: hippocampus (HIP), medial and lateral entorhinal cortex (MEC, LEC), inferior, middle and superior temporal gyri (ITG, MTG, STG), frontal insula (FI), dorsolateral prefrontal cortex (DFC, BA9), angular gyrus (AnG) and primary visual cortex (V1C). It holds about 7 million nuclei from 84 donors.

Three questions drive the analysis:

1. Does SLC13A5 remain astrocyte-specific in every region, and how do its expression and that of a 26-gene citrate-handling panel change with pseudoprogression?
2. Are pseudoprogression-associated changes uniform across regions, or do they follow canonical staging order (allocortex first, then temporal, association and finally V1C)?
3. Are the associations robust to region-native pseudoprogression scores (*Local CPS*), to covariate adjustment and to nucleus-level modelling?
4. Which panel genes co-vary across donors beyond pseudoprogression, and which genes co-vary with astrocytic *ACO1* (section 8)?

MTG, DFC and MEC were profiled in all 84 donors, including cases with severe comorbidities (Lewy body, LATE, vascular). The other seven regions were profiled in 43 donors without severe comorbidities. LEC has no quantitative neuropathology and therefore no Local CPS; there we use Global CPS, flagged in the tables.

### 2. Setup and preflight checks

This block loads packages, defines the study constants (regions, staging ranks, gene panel and functional groups) and writes the configuration read by the Python engine. Intermediate data are kept in a working folder outside cloud-synced storage, because synchronisation services may evict local copies during long runs. Final tables and figures are copied into the project folder at the end.

The preflight checks verify the Python environment, the R packages, access to the public bucket and free disk space before any long computation starts; they are the only point at which the notebook halts deliberately. On macOS the block also prevents idle sleep for the duration of the run.

Code

```
suppressPackageStartupMessages({
  library(dplyr); library(tidyr); library(jsonlite); library(knitr)
})
invisible(suppressWarnings(Sys.setlocale("LC_CTYPE", "en_US.UTF-8")))   # accents and Greek letters in tables
# Inline `r ...` expressions are not covered by `error: true`; make them fail soft
# so a missing result prints "NA" instead of stopping the whole render.
knitr::knit_hooks$set(evaluate.inline = function(code, envir = knitr::knit_global()) {
  v <- tryCatch(withVisible(eval(xfun::parse_only(code), envir = envir)),
                error = function(e) withVisible("NA"))
  if (v$visible) knitr::knit_print(v$value, inline = TRUE, options = knitr::opts_chunk$get())
})
P <- params
PROJ <- normalizePath(getwd())                         # notebook folder (multiregion/)
WORK <- normalizePath(path.expand(P$work_dir), mustWork = FALSE)
MR_DIR  <- file.path(WORK, "mr_data")
RES_DIR <- file.path(WORK, "results")
FIG_DIR <- file.path(WORK, "figs")
LOG_DIR <- file.path(WORK, "logs")
CACHE_DIR <- file.path(WORK, "cache")
for (d in c(WORK, MR_DIR, RES_DIR, FIG_DIR, LOG_DIR, CACHE_DIR, file.path(PROJ, "engine")))
  dir.create(d, showWarnings = FALSE, recursive = TRUE)
ENGINE_PATH <- file.path(PROJ, "engine", "seaad_mr_engine.py")
CFG_PATH    <- file.path(WORK, "engine_config.json")
OLD_DATA_DIR <- normalizePath(file.path(PROJ, "..", "data"), mustWork = FALSE)

# macOS: prevent idle sleep while this R process runs (long extraction step).
if (Sys.info()[["sysname"]] == "Darwin" && nzchar(Sys.which("caffeinate")))
  system2("caffeinate", c("-dims", "-w", Sys.getpid()), wait = FALSE)

# ---- study definitions ------------------------------------------------------
REGION_FOLDERS <- c(HIP = "HIP", MEC = "MEC", LEC = "LEC", ITG = "ITG", MTG = "MTG",
                    STG = "STG", FI = "FI", PFC = "DFC", AnG = "AnG", V1C = "V1C")
REGION_ORDER <- c("HIP", "MEC", "LEC", "ITG", "MTG", "STG", "FI", "DFC", "AnG", "V1C")
REGION_STAGE <- c(HIP = 1, MEC = 1, LEC = 1, ITG = 2, MTG = 2, STG = 2,
                  FI = 3, DFC = 3, AnG = 3, V1C = 4)
ALLOCORTEX <- c("HIP", "MEC", "LEC")
FUNC_GROUPS <- list(
  "Plasma-membrane transport" = c("SLC13A5", "SLC13A2", "SLC13A3"),
  "Mitochondrial carriers"    = c("SLC25A1", "SLC25A11"),
  "TCA cycle"                 = c("CS", "ACO2", "IDH3A", "IDH3B", "IDH3G", "OGDH",
                                  "SUCLG1", "SDHA", "FH", "MDH2"),
  "Cytosolic citrate metab."  = c("ACO1", "IDH1", "IDH2", "MDH1"),
  "Lipogenesis"               = c("ACLY", "ACACA", "ACACB", "FASN"),
  "Anaplerosis/feeders"       = c("PC", "PDHA1", "GLUD1"))
GENES <- unlist(FUNC_GROUPS, use.names = FALSE)
GENE_GROUP <- data.frame(gene = GENES, group = rep(names(FUNC_GROUPS), lengths(FUNC_GROUPS)))
FOCUS <- GENES
MIN_DETECT <- 0.01
MIN_DONORS <- 8

regions_sel <- if (P$regions == "all") REGION_ORDER else trimws(strsplit(P$regions, ",")[[1]])

# ---- configuration handed to the Python engine ------------------------------
cfg <- list(
  work_dir = WORK, tmp_dir = file.path(WORK, "tmp_downloads"),
  bucket_url = "https://sea-ad-single-cell-profiling.s3.amazonaws.com",
  release_tag = "2026-06-22",
  cps_key = "Multiregion_2026/model_outputs/continuous_pseudo-progression_score/Global_and_Local_CPS.20260105.csv",
  gpboost_prefix = "Multiregion_2026/model_outputs/gpboost_differential_expression_modeling/",
  region_folders = as.list(REGION_FOLDERS), region_order = REGION_ORDER,
  region_stage = as.list(REGION_STAGE), regions = regions_sel,
  panel = GENES, nucleus_subclasses = list("Astrocyte"),
  chunk_rows = P$chunk_rows, min_nuclei = 10, stream = isTRUE(P$stream),
  max_files = P$max_files, max_attempts = P$max_attempts,
  network_wait_hours = P$network_wait_hours,
  local_dir = if (nzchar(P$local_dir)) normalizePath(path.expand(P$local_dir)) else "")
write_json(cfg, CFG_PATH, auto_unbox = TRUE, pretty = TRUE)

# ---- helpers ----------------------------------------------------------------
read_tab <- function(name) {
  pq <- file.path(MR_DIR, paste0(name, ".parquet")); cs <- file.path(MR_DIR, paste0(name, ".csv.gz"))
  if (requireNamespace("arrow", quietly = TRUE) && file.exists(pq)) as.data.frame(arrow::read_parquet(pq))
  else if (file.exists(cs)) read.csv(cs, check.names = FALSE, stringsAsFactors = FALSE)
  else stop("Missing table: ", name)
}
write_res <- function(df, name) { write.csv(df, file.path(RES_DIR, paste0(name, ".csv")), row.names = FALSE); invisible(df) }
DATA_FP <- "nodata"                        # fingerprint of the merged data; set after loading tables
cached <- function(name, expr) {           # re-renders reuse slow model fits, but only for the same data
  f <- file.path(CACHE_DIR, paste0(name, "__", DATA_FP, ".rds"))
  if (file.exists(f) && !isTRUE(P$refresh_models)) return(readRDS(f))
  val <- force(expr); saveRDS(val, f); val
}
getcol <- function(df, nm) if (nm %in% names(df)) df[[nm]] else rep(NA, nrow(df))
show <- function(df, n = 15, digits = 3) {
  df <- as.data.frame(df)
  num <- vapply(df, is.numeric, logical(1))
  df[num] <- lapply(df[num], function(x) signif(x, digits))
  kable(head(df, n))
}
fmt <- function(x, d = 2) if (length(x) == 0 || all(is.na(x))) "NA" else formatC(x, format = "f", digits = d)
fmtp <- function(x) if (length(x) == 0 || all(is.na(x))) "NA" else format.pval(x, digits = 2, eps = 1e-300)

# Spearman with Fisher-z CI (Bonett & Wright 2000 variance)
spearman_ci <- function(x, y) {
  ok <- is.finite(x) & is.finite(y); x <- x[ok]; y <- y[ok]; n <- length(x)
  if (n < MIN_DONORS || sd(x) == 0 || sd(y) == 0)
    return(data.frame(n = n, rho = NA, p = NA, lo = NA, hi = NA, z = NA, vz = NA))
  ct <- suppressWarnings(cor.test(x, y, method = "spearman", exact = FALSE))
  r <- unname(ct$estimate); z <- atanh(max(min(r, 0.9999), -0.9999)); vz <- (1 + r^2 / 2) / (n - 3)
  data.frame(n = n, rho = r, p = ct$p.value, lo = tanh(z - 1.96 * sqrt(vz)),
             hi = tanh(z + 1.96 * sqrt(vz)), z = z, vz = vz)
}
cat("Project:", PROJ, "\nWork dir:", WORK, "\nRegions:", paste(regions_sel, collapse = ", "), "\n")
```

```
Project: <project folder> 
Work dir: ~/SEAAD_multiregion_work 
Regions: HIP, MEC, LEC, ITG, MTG, STG, FI, DFC, AnG, V1C
```

Code

```
# Find a Python that has the engine's dependencies.
find_python <- function() {
  cp <- Sys.getenv("CONDA_PREFIX")
  cands <- c(Sys.getenv("SEAAD_PYTHON"), P$python,
             if (nzchar(cp)) file.path(cp, "bin", "python"),
             path.expand(c("~/miniforge3/envs/seaad-mr/bin/python", "~/mambaforge/envs/seaad-mr/bin/python",
                           "~/miniconda3/envs/seaad-mr/bin/python", "~/anaconda3/envs/seaad-mr/bin/python",
                           "/opt/homebrew/Caskroom/miniforge/base/envs/seaad-mr/bin/python",
                           "/opt/miniconda3/envs/seaad-mr/bin/python")),
             Sys.which("python3"), Sys.which("python"))
  cands <- unique(cands[nzchar(cands) & file.exists(cands)])
  for (py in cands) {
    ok <- suppressWarnings(system2(py, c("-c", shQuote("import h5py, numpy, pandas, scipy, requests, pyarrow")),
                                   stdout = FALSE, stderr = FALSE))
    if (identical(ok, 0L)) return(py)
  }
  ""
}
PY <- find_python()
r_pkgs <- c("ggplot2", "patchwork", "scales", "metafor", "lme4", "lmerTest", "glmmTMB")
missing_r <- r_pkgs[!vapply(r_pkgs, requireNamespace, logical(1), quietly = TRUE)]
net_ok <- !nzchar(P$local_dir) && tryCatch({
  con <- url(paste0(cfg$bucket_url, "/Multiregion_2026/README.md")); on.exit(close(con))
  length(readLines(con, n = 1, warn = FALSE)) > 0 }, error = function(e) FALSE)
free_gb <- tryCatch(as.numeric(system2("df", c("-k", shQuote(WORK)), stdout = TRUE)[2] |>
                                 strsplit("\\s+") |> unlist() |> (\(v) v[4])()) / 1024^2, error = function(e) NA)
has_tqdm <- nzchar(PY) && identical(suppressWarnings(system2(PY, c("-c", shQuote("import tqdm")),
                                                             stdout = FALSE, stderr = FALSE)), 0L)
checks <- data.frame(
  check = c("Python with h5py/pandas/scipy/requests/pyarrow", "tqdm (progress bar)", "R packages",
            "Bucket reachable", "Free disk in work dir (GB)"),
  status = c(if (nzchar(PY)) paste("OK:", PY) else "MISSING",
             if (has_tqdm) "OK" else "not installed (plain-text bar used)",
             if (length(missing_r)) paste("MISSING:", paste(missing_r, collapse = ", ")) else "OK",
             if (nzchar(P$local_dir)) "skipped (local_dir)" else if (net_ok) "OK" else "NOT REACHABLE",
             fmt(free_gb, 1)))
kable(checks)
```

| check | status |
| --- | --- |
| Python with h5py/pandas/scipy/requests/pyarrow | OK: ~/miniforge3/envs/seaad-mr/bin/python |
| tqdm (progress bar) | OK |
| R packages | OK |
| Bucket reachable | OK |
| Free disk in work dir (GB) | 707.9 |

Code

```
if (!nzchar(PY)) stop("No suitable Python. Run: conda env create -f Supplementary_File_1_environment.yml, then render again.")
if (length(missing_r)) stop("Install R packages: install.packages(c(", paste0('"', missing_r, '"', collapse = ", "), "))")
if (!nzchar(P$local_dir) && !net_ok) stop("Cannot reach the SEA-AD bucket. Check the internet connection.")
if (is.finite(free_gb) && free_gb < 3) stop("Less than 3 GB free in ", WORK)

run_engine <- function(cmd, extra = character(), log = file.path(LOG_DIR, paste0(cmd, ".log"))) {
  args <- c(shQuote(ENGINE_PATH), cmd, "--config", shQuote(CFG_PATH), extra)
  # system2() quotes the command itself; only the arguments need shQuote()
  st <- tryCatch(system2(PY, args, stdout = log, stderr = log), error = function(e) -1L)
  if (is.null(st)) st <- 0L
  as.integer(st)
}
tail_log <- function(log, n = 15) cat(tail(readLines(log, warn = FALSE), n), sep = "\n")
```

### 3. Extraction engine (Python)

The blocks in this section are not executed here: they **write** the file `engine/seaad_mr_engine.py`, which R then calls as a separate process. All code therefore lives in this notebook (single source), while the heavy step runs in isolation. If Python crashes, R just logs it, waits and restarts.

Fractional reading strategy. For each region the bucket holds one `.h5ad` per donor (20 to 500 MB). The engine downloads one file while processing the previous one, reads the matrix in slices of `chunk_rows` nuclei with `h5py`, keeps only the 26 panel columns, writes aggregates of a few kB and deletes the download. Disk use never exceeds about 1 GB.

#### 3.1 Header, config, logging and progress bar

The progress bar is measured in bytes, not files, because processing time scales with size; the ETA is therefore realistic. It writes straight to the terminal (`/dev/tty`) when there is one, so it shows up even during `quarto render`. Without a terminal (e.g. in RStudio), progress goes to the log and to `progress.txt`.

Code

```
#!/usr/bin/env python3
# =============================================================================
# seaad_mr_engine.py
# GENERATED from the supplementary Quarto notebook. Edit the notebook, not this file.
#
# Subcommands: inventory | inspect | extract | merge | gpboost | status
# =============================================================================
import argparse
import json
import re
import shutil
import sys
import time
import traceback
import xml.etree.ElementTree as ET
from concurrent.futures import ThreadPoolExecutor
from datetime import datetime, timedelta
from pathlib import Path
from urllib.parse import quote, unquote, urlparse

import h5py
import numpy as np
import pandas as pd
import requests
import scipy.sparse as sp
from requests.adapters import HTTPAdapter
from urllib3.util.retry import Retry

CFG: dict = {}
WORK = PER_FILE = TMP = MR = LOGS = None


def load_config(path):
    """Read the JSON written by the notebook's setup chunk and set global paths."""
    global CFG, WORK, PER_FILE, TMP, MR, LOGS
    CFG = json.loads(Path(path).read_text())
    WORK = Path(CFG["work_dir"]).expanduser()
    PER_FILE = WORK / "per_file"          # one small set of outputs per donor object
    TMP = Path(CFG["tmp_dir"]).expanduser()
    MR = WORK / "mr_data"                 # merged analysis tables
    LOGS = WORK / "logs"
    for d in (WORK, PER_FILE, TMP, MR, LOGS):
        d.mkdir(parents=True, exist_ok=True)


def log(msg):
    """Timestamped line to stdout (the notebook redirects stdout to a log file)."""
    print(f"[{datetime.now():%Y-%m-%d %H:%M:%S}] {msg}", flush=True)


def atomic_write(path: Path, text: str):
    """Write via a temporary file so an interruption never leaves a half file."""
    tmp = path.with_suffix(path.suffix + ".tmp")
    tmp.write_text(text)
    tmp.replace(path)


# ---- progress bar -----------------------------------------------------------
def term_stream():
    """Return (stream, is_terminal). Prefer the controlling terminal so the bar
    is visible even when stdout/stderr are redirected by quarto/knitr."""
    try:
        return open("/dev/tty", "w"), True
    except OSError:
        return sys.stderr, sys.stderr.isatty()


class SimpleBar:
    """Fallback when tqdm is not installed."""

    def __init__(self, total, desc, stream, is_tty):
        self.total, self.desc, self.s, self.tty = max(total, 1), desc, stream, is_tty
        self.n, self.t0, self.last, self.post = 0, time.time(), -1, ""

    def update(self, k):
        self.n += k
        frac = min(self.n / self.total, 1)
        el = time.time() - self.t0
        eta = el / frac - el if frac > 0 else 0
        line = (f"{self.desc} [{'#' * int(30 * frac):<30}] {100 * frac:5.1f}%  "
                f"{self.n / 1e9:.1f}/{self.total / 1e9:.1f} GB  ETA {timedelta(seconds=int(eta))}  {self.post}")
        if self.tty:
            self.s.write("\r" + line[:150])
            self.s.flush()
        elif int(frac * 100) // 5 != self.last:            # every 5% when not a terminal
            self.last = int(frac * 100) // 5
            self.s.write(line + "\n")
            self.s.flush()

    def set_postfix_str(self, s):
        self.post = s

    def close(self):
        if self.tty:
            self.s.write("\n")
            self.s.flush()


def make_bar(total, desc, unit="B"):
    stream, is_tty = term_stream()
    try:
        from tqdm import tqdm
        return tqdm(total=total, desc=desc, unit=unit, unit_scale=True, unit_divisor=1000,
                    file=stream, dynamic_ncols=True, smoothing=0.05,
                    mininterval=1 if is_tty else 60, ascii=not is_tty)
    except ImportError:
        return SimpleBar(total, desc, stream, is_tty)
```

#### 3.2 Chunked .h5ad reading

Instead of `anndata.read_h5ad` (which would load everything into memory), we read the HDF5 directly. A CSR matrix stores rows contiguously; a row slice only needs the matching stretch of `data` and `indices`, after which the 26 columns are selected. The code understands AnnData’s different encodings (categoricals, nullable strings, older versions), so small format changes are tolerated. The raw-count layer is looked up by name (`UMIs`, `counts`, `raw`).

Code

```
# =============================================================================
# h5ad reading without anndata
# =============================================================================
def _norm(s):
    return re.sub(r"[\s_\-\.\(\)/]", "", str(s)).lower()


def _decode(arr):
    arr = np.asarray(arr)
    if arr.dtype.kind in ("S", "O"):
        return np.array([a.decode() if isinstance(a, (bytes, np.bytes_)) else a for a in arr], dtype=object)
    return arr


def read_array(node):
    """Any 1-D anndata element: dataset, categorical group or nullable group."""
    if isinstance(node, h5py.Dataset):
        return _decode(node[:])
    if "codes" in node and "categories" in node:
        codes = node["codes"][:]
        cats = _decode(node["categories"][:])
        out = np.empty(codes.shape[0], dtype=object)
        ok = codes >= 0
        out[ok] = cats[codes[ok]]
        out[~ok] = None
        return out
    if "values" in node:
        vals = _decode(node["values"][:]).astype(object)
        if "mask" in node:
            vals[node["mask"][:].astype(bool)] = None
        return vals
    raise ValueError(f"Unrecognised anndata encoding: {dict(node.attrs)}")


def obs_keys(f):
    return [k for k in f["obs"].keys() if not k.startswith("_")]


def read_obs_column(f, wanted):
    """Obs column by name (case/space-insensitive match), or None if absent."""
    keys = obs_keys(f)
    key = wanted if wanted in keys else {_norm(k): k for k in keys}.get(_norm(wanted))
    if key is None:
        return None
    item = f["obs"][key]
    if isinstance(item, h5py.Group):
        return read_array(item)
    vals = _decode(item[:])
    cats_ref = item.attrs.get("categories", None)          # anndata < 0.8
    if cats_ref is not None:
        cats = _decode(f[cats_ref][:])
        out = np.empty(vals.shape[0], dtype=object)
        ok = vals >= 0
        out[ok] = cats[vals[ok]]
        out[~ok] = None
        return out
    return vals


def resolve_genes(f, panel):
    """Map panel symbols to column indices; tries var index, then string var columns."""
    var = f["var"]
    idx_key = var.attrs.get("_index", "_index")
    idx_key = idx_key.decode() if isinstance(idx_key, bytes) else idx_key
    names = read_array(var[idx_key])
    candidates = [("index", names)]
    for k in var.keys():
        if k.startswith("_") or k == idx_key:
            continue
        try:
            col = read_array(var[k])
            if col.dtype == object:
                candidates.append((k, col))
        except Exception:  # noqa: BLE001
            pass
    best = None
    for label, col in candidates:
        pos = {g: i for i, g in enumerate(col)}
        hit = [g for g in panel if g in pos]
        if best is None or len(hit) > len(best[2]):
            best = (label, pos, hit)
    label, pos, hit = best
    return hit, np.array([pos[g] for g in hit], dtype=np.int64), [g for g in panel if g not in pos], label, len(names)


class Matrix:
    """Chunked access to an anndata matrix stored as CSR, CSC or dense."""

    def __init__(self, node):
        self.node = node
        self._indptr = None
        if isinstance(node, h5py.Dataset):
            self.fmt, self.shape = "dense", tuple(node.shape)
        else:
            enc = node.attrs.get("encoding-type", node.attrs.get("h5sparse_format", ""))
            enc = enc.decode() if isinstance(enc, bytes) else str(enc)
            self.fmt = "csc" if "csc" in enc else "csr"
            self.shape = tuple(int(x) for x in node.attrs.get("shape", node.attrs.get("h5sparse_shape")))

    @property
    def indptr(self):
        if self._indptr is None:
            self._indptr = self.node["indptr"][:].astype(np.int64)
        return self._indptr

    def row_chunk(self, s, e, cols):
        """(dense[e-s, len(cols)], row sums, row nnz) for rows s..e."""
        if self.fmt == "dense":
            b = np.asarray(self.node[s:e, :], dtype=np.float64)
            return b[:, cols], b.sum(1), (b != 0).sum(1)
        ip = self.indptr
        a, b = ip[s], ip[e]
        m = sp.csr_matrix((self.node["data"][a:b], self.node["indices"][a:b], ip[s:e + 1] - a),
                          shape=(e - s, self.shape[1]))
        return m[:, cols].toarray().astype(np.float64), np.asarray(m.sum(1)).ravel(), np.diff(ip[s:e + 1])

    def csc_columns(self, cols):
        out = np.zeros((self.shape[0], len(cols)))
        ip = self.indptr
        for j, c in enumerate(cols):
            out[self.node["indices"][ip[c]:ip[c + 1]], j] = self.node["data"][ip[c]:ip[c + 1]]
        return out

    def csc_row_totals(self, step=50_000_000):
        n = self.shape[0]
        sums, nnz = np.zeros(n), np.zeros(n, dtype=np.int64)
        for a in range(0, self.indptr[-1], step):
            b = min(a + step, self.indptr[-1])
            ind = self.node["indices"][a:b]
            sums += np.bincount(ind, weights=self.node["data"][a:b], minlength=n)
            nnz += np.bincount(ind, minlength=n)
        return sums, nnz


def find_count_matrix(f):
    if "layers" in f and len(f["layers"].keys()):
        keys = list(f["layers"].keys())
        for p in ["UMIs", "counts", "raw_counts", "raw", "UMI"]:
            for k in keys:
                if k.lower() == p.lower():
                    return f"layers/{k}"
        return f"layers/{keys[0]}"
    if "raw" in f and "X" in f["raw"]:
        return "raw/X"
    return None


def describe(f, panel):
    X = Matrix(f["X"])
    lines = [f"X: {X.fmt}, shape={X.shape}"]
    cm = find_count_matrix(f)
    lines.append(f"counts: '{cm}' ({Matrix(f[cm]).fmt})" if cm else "counts: NOT FOUND")
    if "layers" in f:
        lines.append(f"layers: {list(f['layers'].keys())}")
    lines.append(f"obs columns: {obs_keys(f)}")
    hit, _, missing, label, nvar = resolve_genes(f, panel)
    lines.append(f"var: {nvar} features; panel matched via '{label}': {len(hit)}/{len(panel)}"
                 + (f"; missing {missing}" if missing else ""))
    return "\n".join(lines)
```

#### 3.3 Resilient networking and inventory

These measures let the multi-hour extraction run unattended:

- every request has a connect timeout (30 s) and a read timeout (120 s), so a “frozen” download is detected and resumed;
- downloads are resumable (HTTP `Range` header): a drop halfway through a 400 MB file continues from the byte where it stopped;
- if the internet goes down, the engine waits and tests the connection every minute for up to `network_wait_hours` hours before giving up;
- transient server errors (500 to 504) are retried with growing back-off.

The inventory uses the public S3 `ListObjectsV2` API (no credentials) and records every per-donor object in `manifest.csv`.

Code

```
# =============================================================================
# networking
# =============================================================================
NS = {"s3": "http://s3.amazonaws.com/doc/2006-03-01/"}
FNAME_RE = re.compile(r"^(?P<donor>.+?)_SEAAD_(?P<region>[A-Za-z0-9]+)_RNAseq_final-nuclei\.(?P<tag>[\d-]+)\.h5ad$")
TIMEOUT = (30, 120)                     # (connect, read) seconds


def session():
    s = requests.Session()
    retry = Retry(total=6, connect=6, read=6, backoff_factor=2,
                  status_forcelist=(429, 500, 502, 503, 504), allowed_methods=("GET", "HEAD"))
    s.mount("https://", HTTPAdapter(max_retries=retry))
    s.mount("http://", HTTPAdapter(max_retries=retry))
    return s


SESSION = None


def S():
    global SESSION
    if SESSION is None:
        SESSION = session()
    return SESSION


def wait_for_network():
    """Block until the bucket answers again, up to network_wait_hours."""
    deadline = time.time() + 3600 * float(CFG.get("network_wait_hours", 8))
    first = True
    while time.time() < deadline:
        try:
            r = requests.head(CFG["bucket_url"] + "/Multiregion_2026/README.md", timeout=(15, 30))
            if r.status_code < 500:
                if not first:
                    log("network is back")
                return True
        except requests.RequestException:
            pass
        if first:
            log("network unreachable; waiting (checking every 60 s)")
            first = False
        time.sleep(60)
    return False


def list_prefix(prefix):
    token = None
    while True:
        params = {"list-type": "2", "prefix": prefix, "max-keys": "1000"}
        if token:
            params["continuation-token"] = token
        for attempt in range(10):
            try:
                r = S().get(CFG["bucket_url"] + "/", params=params, timeout=TIMEOUT)
                r.raise_for_status()
                break
            except requests.RequestException as e:
                log(f"listing retry {attempt + 1}: {e}")
                wait_for_network()
                time.sleep(10 * (attempt + 1))
        else:
            raise RuntimeError(f"could not list {prefix}")
        root = ET.fromstring(r.content)
        for c in root.findall("s3:Contents", NS):
            yield c.find("s3:Key", NS).text, int(c.find("s3:Size", NS).text)
        if root.findtext("s3:IsTruncated", default="false", namespaces=NS) == "true":
            token = root.findtext("s3:NextContinuationToken", namespaces=NS)
        else:
            return


def is_local(url):
    return url.startswith("file://")


def download(url, size, dest, max_attempts=8):
    """Resumable download with stall detection, back-off and network waiting."""
    if is_local(url):
        return Path(unquote(urlparse(url).path))
    dest.parent.mkdir(parents=True, exist_ok=True)
    if dest.exists() and dest.stat().st_size == size:
        return dest
    part = dest.with_suffix(dest.suffix + ".part")
    for attempt in range(1, max_attempts + 1):
        try:
            need = size - (part.stat().st_size if part.exists() else 0)
            free = shutil.disk_usage(dest.parent).free
            if free < need + 1e9:
                raise OSError(f"low disk: {free / 1e9:.1f} GB free, need {need / 1e9:.1f} GB")
            have = part.stat().st_size if part.exists() else 0
            headers = {"Range": f"bytes={have}-"} if have else {}
            with S().get(url, headers=headers, stream=True, timeout=TIMEOUT) as r:
                if r.status_code == 200 and have:          # server ignored Range: restart
                    have = 0
                r.raise_for_status()
                with open(part, "ab" if have else "wb") as fh:
                    for blk in r.iter_content(chunk_size=8 << 20):
                        fh.write(blk)
            got = part.stat().st_size
            if got == size:
                part.replace(dest)
                return dest
            if got > size:
                part.unlink()
            raise IOError(f"incomplete: {got} of {size} bytes")
        except (requests.ConnectionError, requests.Timeout) as e:
            log(f"    download attempt {attempt}/{max_attempts} ({type(e).__name__}); checking network")
            if not wait_for_network():
                raise
        except Exception as e:  # noqa: BLE001
            if attempt == max_attempts:
                raise
            wait = min(600, 15 * 2 ** (attempt - 1))
            log(f"    download attempt {attempt}/{max_attempts} failed ({e}); retry in {wait}s")
            time.sleep(wait)
    raise IOError(f"download failed after {max_attempts} attempts: {url}")


# =============================================================================
# inventory
# =============================================================================
def parse_name(name):
    m = FNAME_RE.match(name)
    return (m["donor"], m["region"], m["tag"]) if m else (None, None, None)


def cmd_inventory(args):
    rows = []
    if CFG.get("local_dir"):
        for p in sorted(Path(CFG["local_dir"]).rglob("*.h5ad")):
            donor, reg, tag = parse_name(p.name)
            if donor:
                rows.append(dict(region=reg, donor_id=donor, key=str(p), url=p.resolve().as_uri(),
                                 size_bytes=p.stat().st_size))
    else:
        for folder, region in CFG["region_folders"].items():
            n = 0
            for key, size in list_prefix(f"{folder}/RNAseq/donors_objects/"):
                donor, _, tag = parse_name(key.rsplit("/", 1)[-1])
                if donor and tag == CFG["release_tag"]:
                    rows.append(dict(region=region, donor_id=donor, key=key,
                                     url=f"{CFG['bucket_url']}/{quote(key)}", size_bytes=size))
                    n += 1
            log(f"{region:4s} ({folder}/): {n} donor objects")
    man = pd.DataFrame(rows).sort_values(["region", "donor_id"])
    man.to_csv(WORK / "manifest.csv", index=False)
    log(f"manifest: {len(man)} objects, {man.donor_id.nunique()} donors, {man.size_bytes.sum() / 1e9:.1f} GB")

    cps_out = MR / "cps_global_local.csv"
    if not cps_out.exists():
        if CFG.get("local_dir") and (Path(CFG["local_dir"]) / "Global_and_Local_CPS.csv").exists():
            shutil.copy(Path(CFG["local_dir"]) / "Global_and_Local_CPS.csv", cps_out)
        else:
            r = S().get(f"{CFG['bucket_url']}/{CFG['cps_key']}", timeout=TIMEOUT)
            r.raise_for_status()
            cps_out.write_bytes(r.content)
    log("CPS table ready")
    return 0
```

#### 3.4 Extracting one donor object

For each object we accumulate per donor × subclass × supertype: number of nuclei, sum of log-normalised expression (`.X`, CP10K + log1p), sum of raw UMIs, number of nuclei with UMI > 0 (detection) and sum of library size. This later rebuilds the mean log-normalised value (the paper’s metric), the detection fraction and an “aggregate then normalise” pseudobulk for sensitivity analysis. For astrocytes we also keep per-nucleus counts, used in the negative-binomial mixed models.

Code

```
# =============================================================================
# extraction of one donor object
# =============================================================================
OBS_DONOR_META = ["Sex", "Age at Death", "PMI", "APOE Genotype", "Thal", "Braak", "CERAD score",
                  "Overall AD neuropathological Change", "LATE", "Highest Lewy Body Disease",
                  "Cognitive Status", "Years of education"]
OBS_NUCLEUS_META = ["Method", "library_prep"]


def extract_one(f, region, donor_from_name):
    panel = CFG["panel"]
    hit, gidx, missing, _, _ = resolve_genes(f, panel)
    order = np.argsort(gidx)
    gidx, genes = gidx[order], [hit[i] for i in order]
    Xm = Matrix(f["X"])
    n = Xm.shape[0]
    donor = read_obs_column(f, "Donor ID")
    if donor is None:
        donor = np.array([donor_from_name] * n, dtype=object)
    subclass, supertype = read_obs_column(f, "Subclass"), read_obs_column(f, "Supertype")
    if subclass is None or supertype is None:
        raise KeyError(f"obs lacks Subclass/Supertype; has {obs_keys(f)}")
    subclass = np.where(pd.isna(subclass), "NA", subclass).astype(object)
    supertype = np.where(pd.isna(supertype), "NA", supertype).astype(object)
    cpath = find_count_matrix(f)
    Cm = Matrix(f[cpath]) if cpath else None

    xl = np.zeros((n, len(genes)))
    xc = np.zeros((n, len(genes))) if Cm else None
    lib, ngen = np.zeros(n), np.zeros(n, dtype=np.int64)
    if Xm.fmt == "csc":
        xl[:] = Xm.csc_columns(gidx)
    if Cm is not None and Cm.fmt == "csc":
        xc[:] = Cm.csc_columns(gidx)
        lib[:], ngen[:] = Cm.csc_row_totals()
    step = int(CFG.get("chunk_rows", 20000))
    for s in range(0, n, step):
        e = min(s + step, n)
        if Xm.fmt != "csc":
            xl[s:e], _, xnnz = Xm.row_chunk(s, e, gidx)
            if Cm is None:
                ngen[s:e] = xnnz
        if Cm is not None and Cm.fmt != "csc":
            xc[s:e], lib[s:e], ngen[s:e] = Cm.row_chunk(s, e, gidx)

    det_src = xc if xc is not None else xl
    df = pd.DataFrame({"donor_id": donor, "Subclass": subclass, "Supertype": supertype,
                       "n_nuclei": np.ones(n), "sum_libsize": lib, "sum_ngenes": ngen.astype(float)})
    for j, g in enumerate(genes):
        df[f"lognorm_sum__{g}"] = xl[:, j]
        df[f"det_n__{g}"] = (det_src[:, j] > 0).astype(float)
        if xc is not None:
            df[f"umi_sum__{g}"] = xc[:, j]
    agg = df.groupby(["donor_id", "Subclass", "Supertype"], sort=False).sum().reset_index()
    agg.insert(0, "region", region)

    nuc = None
    keep = np.isin(subclass, CFG["nucleus_subclasses"])
    if keep.any() and xc is not None:
        nuc = pd.DataFrame({"region": region, "donor_id": donor[keep], "Subclass": subclass[keep],
                            "Supertype": supertype[keep], "total_umi": lib[keep], "n_genes": ngen[keep]})
        for col in OBS_NUCLEUS_META:
            v = read_obs_column(f, col)
            if v is not None:
                nuc[col] = v[keep]
        for j, g in enumerate(genes):
            nuc[g] = xc[keep, j].astype(np.int32)

    meta = {"donor_id": donor}
    for col in OBS_DONOR_META:
        v = read_obs_column(f, col)
        if v is not None:
            meta[col] = v
    meta = pd.DataFrame(meta).groupby("donor_id", sort=False).first().reset_index()
    meta.insert(0, "region", region)
    return agg, nuc, meta, dict(region=region, n_nuclei=int(n), genes_found=len(genes),
                                genes_missing=missing, counts_matrix=cpath, x_format=Xm.fmt)


def open_h5(url, path):
    if CFG.get("stream") and not is_local(url):
        import fsspec  # noqa: PLC0415
        fobj = fsspec.filesystem("http").open(url, mode="rb", block_size=64 << 20, cache_type="readahead")
        return h5py.File(fobj, "r"), fobj
    return h5py.File(path, "r"), None


def stem(row):
    return f"{row.region}__{row.donor_id}"


def process_row(row, path):
    t0 = time.time()
    f, fobj = open_h5(row.url, path)
    try:
        agg, nuc, meta, info = extract_one(f, row.region, row.donor_id)
    finally:
        f.close()
        if fobj is not None:
            fobj.close()
    s = stem(row)
    agg.to_parquet(PER_FILE / f"{s}.agg.parquet", index=False)
    meta.astype(str).to_parquet(PER_FILE / f"{s}.donor.parquet", index=False)
    if nuc is not None:
        nuc.to_parquet(PER_FILE / f"{s}.nuclei.parquet", index=False)
    info.update(seconds=round(time.time() - t0, 1), key=row.key)
    atomic_write(PER_FILE / f"{s}.done", json.dumps(info))     # marker written last
    return info
```

#### 3.5 Extraction loop with progress bar

The loop walks the objects from smallest to largest (the first result appears within seconds). A failing file stops nothing: the failure is logged, that file’s attempt counter goes up and the loop moves on. On the supervisor’s next pass the file is retried, up to `max_attempts` times; after that it is listed as “given up” in the report and can be reprocessed later. The `.done` marker is written only after all of a file’s outputs are saved, so an interruption never leaves a half result. Exit code 3 tells the supervisor that work remains.

Code

```
# =============================================================================
# extraction loop
# =============================================================================
def load_manifest():
    p = WORK / "manifest.csv"
    if not p.exists():
        raise SystemExit("manifest.csv missing: run 'inventory' first")
    man = pd.read_csv(p)
    if CFG.get("regions"):
        man = man[man.region.isin(CFG["regions"])]
    return man.sort_values("size_bytes").reset_index(drop=True)


def done_stems():
    return {p.name[:-5] for p in PER_FILE.glob("*.done")}


def load_attempts():
    p = WORK / "extract_attempts.json"
    return json.loads(p.read_text()) if p.exists() else {}


def write_progress(man, attempts, current="", rate=None):
    done = done_stems()
    st = man.apply(stem, axis=1)
    is_done = st.isin(done)
    gave_up = (~is_done) & st.map(lambda s: attempts.get(s, 0) >= CFG["max_attempts"])
    gb_tot, gb_done = man.size_bytes.sum() / 1e9, man.size_bytes[is_done].sum() / 1e9
    eta = ""
    if rate and rate > 0:
        eta = str(timedelta(seconds=int((gb_tot - gb_done) * 1e9 / rate)))
    txt = (f"updated   {datetime.now():%Y-%m-%d %H:%M:%S}\n"
           f"objects   {is_done.sum()}/{len(man)} done, {gave_up.sum()} given up\n"
           f"data      {gb_done:.1f}/{gb_tot:.1f} GB ({100 * gb_done / max(gb_tot, 1e-9):.1f}%)\n"
           f"eta       {eta}\ncurrent   {current}\n")
    atomic_write(WORK / "progress.txt", txt)
    return int((~is_done & ~gave_up).sum())


def clean_tmp(keep=()):
    for p in TMP.glob("*"):
        if p.name not in keep:
            p.unlink(missing_ok=True)


def cmd_extract(args):
    man = load_manifest()
    attempts = load_attempts()
    done = done_stems()
    todo = [r for r in man.itertuples(index=False)
            if stem(r) not in done and attempts.get(stem(r), 0) < CFG["max_attempts"]]
    if CFG.get("max_files"):
        todo = todo[: int(CFG["max_files"])]
    clean_tmp()
    log(f"{len(done)} done; {len(todo)} to process now ({sum(r.size_bytes for r in todo) / 1e9:.1f} GB)")
    if not todo:
        return 0 if write_progress(man, attempts) == 0 or CFG.get("max_files") else 3

    bar = make_bar(sum(r.size_bytes for r in todo), "SEA-AD")
    t0, bytes_done, n_ok, n_fail = time.time(), 0, 0, 0
    use_dl = not CFG.get("stream")
    dest = lambda r: TMP / Path(r.key).name  # noqa: E731
    with ThreadPoolExecutor(max_workers=1) as pool:
        nxt = pool.submit(download, todo[0].url, todo[0].size_bytes, dest(todo[0])) if use_dl else None
        for i, row in enumerate(todo):
            cur = nxt
            if use_dl and i + 1 < len(todo):                    # prefetch the next object
                r2 = todo[i + 1]
                nxt = pool.submit(download, r2.url, r2.size_bytes, dest(r2))
            path = None
            try:
                path = cur.result() if cur is not None else None
                info = process_row(row, path)
                n_ok += 1
                log(f"[{i + 1}/{len(todo)}] OK   {row.region:4s} {row.donor_id:12s} {info['n_nuclei']:>7,} nuclei "
                    f"{info['genes_found']}/{len(CFG['panel'])} genes {info['seconds']:.0f}s"
                    + (f" missing={info['genes_missing']}" if info["genes_missing"] else "")
                    + ("" if info["counts_matrix"] else " NO-COUNTS"))
            except Exception as e:  # noqa: BLE001
                n_fail += 1
                attempts[stem(row)] = attempts.get(stem(row), 0) + 1
                atomic_write(WORK / "extract_attempts.json", json.dumps(attempts, indent=1))
                log(f"[{i + 1}/{len(todo)}] FAIL {row.key} (attempt {attempts[stem(row)]}): {e!r}")
                log(traceback.format_exc())
            finally:
                if path is not None and not is_local(row.url):
                    Path(path).unlink(missing_ok=True)
                bytes_done += row.size_bytes
                bar.update(row.size_bytes)
                bar.set_postfix_str(f"{row.region} {row.donor_id} ok={n_ok} fail={n_fail}")
                rate = bytes_done / max(time.time() - t0, 1)
                write_progress(man, attempts, f"{row.region} {row.donor_id}", rate)
    bar.close()
    remaining = write_progress(man, attempts)
    log(f"pass finished: ok={n_ok} fail={n_fail}; still pending={remaining}")
    if CFG.get("max_files"):
        return 0
    return 0 if remaining == 0 else 3


def cmd_inspect(args):
    man = load_manifest()
    row = man.iloc[0]
    log(f"inspecting {row.key} ({row.size_bytes / 1e6:.0f} MB)")
    path = None if CFG.get("stream") else download(row.url, row.size_bytes, TMP / Path(row.key).name)
    f, fobj = open_h5(row.url, path)
    print(describe(f, CFG["panel"]), flush=True)
    f.close()
    if path is not None and not is_local(row.url):
        Path(path).unlink(missing_ok=True)
    return 0
```

#### 3.6 Merging into pseudobulk

Per-file outputs are summed and turned into means per donor × region × cell (sub)type. Pseudobulk cells built from fewer than 10 nuclei are dropped. The donor table receives the region’s own Local CPS (or Global in LEC), APOE4 status and numeric Braak/Thal.

Code

```
# =============================================================================
# merge
# =============================================================================
def _load(pattern):
    files = sorted(PER_FILE.glob(pattern))
    return pd.concat((pd.read_parquet(p) for p in files), ignore_index=True) if files else pd.DataFrame()


def _save(df, name):
    df.to_parquet(MR / f"{name}.parquet", index=False)
    df.to_csv(MR / f"{name}.csv.gz", index=False)


def _finalize(agg, keys):
    agg = agg.groupby(keys, sort=False).sum(numeric_only=True).reset_index()
    out = agg[keys + ["n_nuclei"]].copy()
    out["mean_libsize"] = agg["sum_libsize"] / agg["n_nuclei"]
    genes = [c.split("__", 1)[1] for c in agg.columns if c.startswith("lognorm_sum__")]
    cols = {}
    lib = agg["sum_libsize"].replace(0, np.nan)
    for g in genes:
        cols[g] = agg[f"lognorm_sum__{g}"] / agg["n_nuclei"]
        cols[f"{g}__det"] = agg[f"det_n__{g}"] / agg["n_nuclei"]
        if f"umi_sum__{g}" in agg:
            cols[f"{g}__umi"] = agg[f"umi_sum__{g}"]
            cols[f"{g}__cpm"] = np.log1p(1e4 * agg[f"umi_sum__{g}"] / lib)
    return pd.concat([out, pd.DataFrame(cols)], axis=1), genes


def _stage(x, kind):
    if x is None or pd.isna(x):
        return np.nan
    s = str(x)
    if kind == "Braak":
        m = re.search(r"Braak\s+([0IVX]+)", s)
        return {"0": 0, "I": 1, "II": 2, "III": 3, "IV": 4, "V": 5, "VI": 6}.get(m.group(1), np.nan) if m else np.nan
    m = re.search(r"(\d)", s)
    return float(m.group(1)) if m else np.nan


def cmd_merge(args):
    raw = _load("*.agg.parquet")
    if raw.empty:
        log("no per-file outputs yet")
        return 1
    log(f"merging {raw.region.nunique()} regions, {raw.donor_id.nunique()} donors, {int(raw.n_nuclei.sum()):,} nuclei")
    sup, genes = _finalize(raw, ["region", "donor_id", "Subclass", "Supertype"])
    sub, _ = _finalize(raw.drop(columns="Supertype"), ["region", "donor_id", "Subclass"])

    rows = []
    for scope, d in [("region", raw), ("ALL", raw.assign(region="ALL"))]:
        g_ = d.drop(columns=["Supertype", "donor_id"]).groupby(["region", "Subclass"]).sum(numeric_only=True)
        for (reg, scl), r in g_.iterrows():
            for g in genes:
                rows.append(dict(region=reg, Subclass=scl, gene=g, n_cells=int(r["n_nuclei"]),
                                 mean_lognorm=r[f"lognorm_sum__{g}"] / r["n_nuclei"],
                                 pct_detected=100 * r[f"det_n__{g}"] / r["n_nuclei"]))
    pd.DataFrame(rows).to_csv(MR / "mr_expression_summary.csv", index=False)

    meta = _load("*.donor.parquet").replace({"None": np.nan, "nan": np.nan})
    meta = meta.groupby(["region", "donor_id"], sort=False).first().reset_index()
    cps = pd.read_csv(MR / "cps_global_local.csv").rename(columns={"Donor ID": "donor_id", "Brain Region": "region"})
    cps = cps.drop(columns=[c for c in cps.columns if c.startswith("Unnamed")])
    donors = meta.merge(cps, on=["region", "donor_id"], how="left")
    glob = cps.groupby("donor_id")[["CPS_Global", "CPS_Global_ABeta", "CPS_Global_pTau"]].first()
    for c in glob.columns:
        donors[c] = donors[c].fillna(donors.donor_id.map(glob[c]))
    donors["cps_type"] = np.where(donors["CPS_Local"].notna(), "Local", "Global")
    donors["CPS"] = donors["CPS_Local"].fillna(donors["CPS_Global"])
    gt = donors["APOE Genotype"] if "APOE Genotype" in donors else pd.Series(np.nan, index=donors.index)
    donors["APOE4"] = gt.map(lambda x: np.nan if pd.isna(x) else ("Y" if "4" in str(x) else "N"))
    for c, k in [("Braak", "Braak"), ("Thal", "Thal")]:
        donors[f"{c}_num"] = donors[c].map(lambda x: _stage(x, k)) if c in donors else np.nan
    for c in ["Age at Death", "PMI", "Years of education"]:
        if c in donors:
            donors[c] = pd.to_numeric(donors[c].astype(str).str.replace("+", "", regex=False), errors="coerce")
    donors["region_stage"] = donors.region.map(CFG["region_stage"])
    _save(donors, "mr_donor_table")

    qc = []
    for name, df in [("subclass", sub), ("supertype", sup)]:
        keep = df.n_nuclei >= CFG["min_nuclei"]
        qc.append(dict(level=name, total=len(df), removed_lt_min_nuclei=int((~keep).sum())))
        _save(df[keep].merge(donors[["region", "donor_id", "CPS", "cps_type"]], on=["region", "donor_id"], how="left"),
              f"mr_pseudobulk_{name}")
    pd.DataFrame(qc).to_csv(MR / "mr_qc_summary.csv", index=False)
    nuc = _load("*.nuclei.parquet")
    if not nuc.empty:
        _save(nuc.merge(donors[["region", "donor_id", "CPS", "cps_type"]], on=["region", "donor_id"], how="left"),
              "mr_nuclei_astrocyte")
    log("merge done")
    return 0
```

#### 3.7 Allen GPBoost results

Allen published, per supertype, a nucleus-level mixed model (GPBoost): expression ~ Region × Local PS + sex + age + APOE4 + PMI + chemistry, with random intercepts for region and donor. Each file holds all genes (15 to 50 MB); we read it in blocks over the network and keep only panel rows. Each finished file is saved separately, so an interruption resumes where it stopped.

Code

```
# =============================================================================
# Allen GPBoost panel extract
# =============================================================================
def cmd_gpboost(args):
    out_dir = WORK / "gpboost_parts"
    out_dir.mkdir(exist_ok=True)
    keys = [(k, z) for k, z in list_prefix(CFG["gpboost_prefix"]) if k.endswith(".csv")]
    if args.models:
        keys = [(k, z) for k, z in keys if k[len(CFG["gpboost_prefix"]):].split("/")[0] in args.models]
    panel = set(CFG["panel"])
    todo = [(k, z) for k, z in keys if not (out_dir / (k[len(CFG["gpboost_prefix"]):].replace("/", "__"))).exists()]
    log(f"GPBoost: {len(keys)} files, {len(todo)} to stream")
    bar = make_bar(sum(z for _, z in todo), "GPBoost")
    for k, z in todo:
        rel = k[len(CFG["gpboost_prefix"]):]
        for attempt in range(1, 6):
            try:
                with S().get(f"{CFG['bucket_url']}/{quote(k)}", stream=True, timeout=TIMEOUT) as r:
                    r.raise_for_status()
                    r.raw.decode_content = True
                    hits = []
                    for chunk in pd.read_csv(r.raw, chunksize=5000, low_memory=False):
                        gcol = "gene_name" if "gene_name" in chunk else chunk.columns[0]
                        sel = chunk[chunk[gcol].isin(panel)]
                        if len(sel):
                            hits.append(sel.rename(columns={gcol: "gene"}))
                df = pd.concat(hits, ignore_index=True) if hits else pd.DataFrame(columns=["gene"])
                df.insert(0, "model", rel.split("/")[0])
                df.to_csv(out_dir / rel.replace("/", "__"), index=False)
                break
            except Exception as e:  # noqa: BLE001
                log(f"  {rel} attempt {attempt}: {e!r}")
                if isinstance(e, (requests.ConnectionError, requests.Timeout)):
                    wait_for_network()
                time.sleep(10 * attempt)
        bar.update(z)
    bar.close()

    parts = [pd.read_csv(p) for p in sorted(out_dir.glob("*.csv"))]
    parts = [p for p in parts if len(p)]
    if not parts:
        return 1
    wide = pd.concat(parts, ignore_index=True)
    wide.to_csv(MR / "allen_gpboost_panel_wide.csv", index=False)
    stat_re = re.compile(r"^(?P<region>%s)_(?P<term>.+)_(?P<stat>coef|se|p|z|p_adj)$" % "|".join(CFG["region_order"]))
    id_cols = [c for c in ["model", "gene", "Subclass", "Supertype", "fit_error"] if c in wide]
    long = []
    for c in wide.columns:
        m = stat_re.match(c)
        if m:
            t = wide[id_cols + [c]].rename(columns={c: "value"})
            t["region"], t["term"], t["stat"] = m["region"], m["term"], m["stat"]
            long.append(t)
    if long:
        lg = pd.concat(long, ignore_index=True).dropna(subset=["value"])
        lg = lg.pivot_table(index=id_cols + ["region", "term"], columns="stat", values="value",
                            aggfunc="first").reset_index()
        lg.to_csv(MR / "allen_gpboost_panel_long.csv", index=False)
        log(f"GPBoost long table: {len(lg)} rows")
    return 0
```

#### 3.8 Command line

Code

```
# =============================================================================
# command line
# =============================================================================
def main():
    ap = argparse.ArgumentParser(description="SEA-AD multiregion engine")
    ap.add_argument("command", choices=["inventory", "inspect", "extract", "merge", "gpboost", "status"])
    ap.add_argument("--config", required=True)
    ap.add_argument("--models", nargs="*", default=None)
    ap.add_argument("--reset-attempts", action="store_true")
    args = ap.parse_args()
    load_config(args.config)
    if args.reset_attempts:
        (WORK / "extract_attempts.json").unlink(missing_ok=True)
    if args.command == "status":
        print((WORK / "progress.txt").read_text() if (WORK / "progress.txt").exists() else "no progress yet")
        return 0
    return {"inventory": cmd_inventory, "inspect": cmd_inspect, "extract": cmd_extract,
            "merge": cmd_merge, "gpboost": cmd_gpboost}[args.command](args)


if __name__ == "__main__":
    try:
        sys.exit(main())
    except KeyboardInterrupt:
        log("interrupted by user")
        sys.exit(130)
```

### 4. Running the extraction

#### 4.1 Inventory and structure check

The inventory lists the per-donor objects of each region. The smallest object is then opened to confirm the count-layer name, the `obs` columns and whether all 26 genes are found. If “counts: NOT FOUND” or missing genes appear, the file format has changed and the extraction should be reviewed before proceeding.

Code

```
if (!file.exists(file.path(WORK, "manifest.csv")) || isTRUE(P$refresh_models)) {
  st <- run_engine("inventory")
  if (st != 0) { tail_log(file.path(LOG_DIR, "inventory.log")); stop("Inventory failed") }
}
man <- read.csv(file.path(WORK, "manifest.csv")) %>% filter(region %in% regions_sel)
man %>% group_by(region) %>% summarise(donor_objects = n(), GB = round(sum(size_bytes) / 1e9, 1)) %>%
  arrange(match(region, REGION_ORDER)) %>%
  bind_rows(summarise(., region = "TOTAL", donor_objects = sum(donor_objects), GB = sum(GB))) %>% kable()
```

| region | donor\_objects | GB |
| --- | --- | --- |
| HIP | 40 | 5.1 |
| MEC | 81 | 25.6 |
| LEC | 34 | 4.3 |
| ITG | 43 | 11.4 |
| MTG | 84 | 32.8 |
| STG | 43 | 15.9 |
| FI | 41 | 5.5 |
| DFC | 80 | 38.3 |
| AnG | 43 | 5.4 |
| V1C | 43 | 16.3 |
| TOTAL | 532 | 160.6 |

Code

```
st <- run_engine("inspect")
tail_log(file.path(LOG_DIR, "inspect.log"), 8)
```

```
[2026-11-23 15:38:58] inspecting MEC/RNAseq/donors_objects/H21.33.020_SEAAD_MEC_RNAseq_final-nuclei.2026-06-22.h5ad (9 MB)
X: csr, shape=(636, 36601)
counts: 'layers/UMIs' (csr)
layers: ['UMIs']
obs columns: ['APOE Genotype', 'ATAC_Confidently_mapped_read_pairs', 'ATAC_Fraction_of_genome_in_peaks', 'ATAC_Fraction_of_high_quality_fragments_in_cells', 'ATAC_Fraction_of_high_quality_fragments_overlapping_TSS', 'ATAC_Fraction_of_high_quality_fragments_overlapping_peaks', 'ATAC_Fraction_of_transposition_events_in_peaks_in_cells', 'ATAC_Mean_raw_read_pairs_per_cell', 'ATAC_Median_high_quality_fragments_per_cell', 'ATAC_Non-nuclear_read_pairs', 'ATAC_Number_of_peaks', 'ATAC_Percent_duplicates', 'ATAC_Q30_bases_in_barcode', 'ATAC_Q30_bases_in_read_1', 'ATAC_Q30_bases_in_read_2', 'ATAC_Q30_bases_in_sample_index_i1', 'ATAC_Sequenced_read_pairs', 'ATAC_TSS_enrichment_score', 'ATAC_Unmapped_read_pairs', 'ATAC_Valid_barcodes', 'Age at Death', 'Arteriolosclerosis', 'Atherosclerosis', 'Braak', 'Brain Region', 'Brain pH', 'CERAD score', 'Class', 'Cognitive Status', 'Donor ID', 'Doublet score', 'Fraction mitochondrial UMIs', 'Fresh Brain Weight', 'GEX_Estimated_number_of_cells', 'GEX_Fraction_of_transcriptomic_reads_in_cells', 'GEX_Mean_raw_reads_per_cell', 'GEX_Median_UMI_counts_per_cell', 'GEX_Median_genes_per_cell', 'GEX_Percent_duplicates', 'GEX_Q30_bases_in_UMI', 'GEX_Q30_bases_in_barcode', 'GEX_Q30_bases_in_read_2', 'GEX_Q30_bases_in_sample_index_i1', 'GEX_Q30_bases_in_sample_index_i2', 'GEX_Reads_mapped_antisense_to_gene', 'GEX_Reads_mapped_confidently_to_exonic_regions', 'GEX_Reads_mapped_confidently_to_genome', 'GEX_Reads_mapped_confidently_to_intergenic_regions', 'GEX_Reads_mapped_confidently_to_intronic_regions', 'GEX_Reads_mapped_confidently_to_transcriptome', 'GEX_Reads_mapped_to_genome', 'GEX_Reads_with_TSO', 'GEX_Sequenced_read_pairs', 'GEX_Total_genes_detected', 'GEX_Valid_UMIs', 'GEX_Valid_barcodes', 'GEX_number_of_reads', 'GEX_sequencing_saturation', 'Gender', 'Genes detected', 'Genome', 'Highest Lewy Body Disease', 'Highest level of education', 'Hispanic', 'Interval from last CASI in months', 'Interval from last MMSE in months', 'Interval from last MOCA in months', 'LATE', 'Last CASI Score', 'Last MMSE Score', 'Last MOCA Score', 'Multiome_Feature_linkages_detected', 'Multiome_Linked_genes', 'Multiome_Linked_peaks', 'NeuN positive fraction on FANS', 'Neurotypical reference', 'Number of UMIs', 'Number of mapped reads', 'Number of multimapped reads', 'Number of reads', 'Number of unmapped reads', 'Organism', 'Overall AD neuropathological Change', 'Overall CAA Score', 'PMI', 'Primary Study Name', 'RIN', 'Race (choice=American Indian', 'Race (choice=Asian)', 'Race (choice=Black', 'Race (choice=Native Hawaiian or Pacific Islander)', 'Race (choice=Other)', 'Race (choice=Unknown or unreported)', 'Race (choice=White)', 'Secondary Study Name', 'Severely Affected Donor', 'Sex', 'Subclass', 'Supertype', 'Thal', 'Total Microinfarcts (not observed grossly)', 'Total microinfarcts in screening sections', 'Used in analysis', 'Years of education', 'alignment', 'amplified_quantity_ng', 'ar_id', 'avg_size_bp', 'batch_vendor_name', 'bc', 'cell_prep_type', 'exp_component_name', 'exp_component_vendor_name', 'expc_cell_capture', 'experiment_component_failed', 'facs_population_plan', 'library_input_ng', 'library_prep', 'library_prep_pass_fail', 'load_name', 'method', 'pcr_cycles', 'percent_cdna_longer_than_400bp', 'quantification_fmol', 'r1_index', 'rna_amplification', 'rna_amplification_pass_fail', 'sample_id', 'sample_name', 'sample_quantity_count', 'specify other race']
var: 36601 features; panel matched via 'index': 26/26
```

#### 4.2 Supervised extraction

The supervisor calls the engine in successive passes. Each pass processes everything still pending; if the Python process exits with an error or crashes, R logs it, waits a few minutes and starts another pass. Finished files carry a `.done` marker, so nothing is redone. The loop ends when nothing is pending or after `max_passes` passes. Each pass has its own log in `logs/extract_passNN.log`.

Code

```
pass_log <- data.frame()
if (isTRUE(P$run_extraction)) {
  for (pass in seq_len(P$max_passes)) {
    lg <- file.path(LOG_DIR, sprintf("extract_pass%02d.log", pass))
    t0 <- Sys.time()
    message(sprintf("[%s] extraction pass %d (log: %s)", format(t0, "%H:%M"), pass, lg))
    st <- run_engine("extract", log = lg)
    pass_log <- rbind(pass_log, data.frame(pass = pass, exit_code = st,
      minutes = round(as.numeric(difftime(Sys.time(), t0, units = "mins")), 1)))
    if (st == 0) break
    if (st %in% c(2L, 126L, 127L)) {                         # engine cannot start: retrying is pointless
      tail_log(lg); warning("Extraction engine could not start (exit ", st, ")"); break
    }
    if (pass < P$max_passes) Sys.sleep(min(900, 60 * P$pass_backoff_min * pass))   # back-off before next pass
  }
}
kable(pass_log)
```


Code

```
cat(readLines(file.path(WORK, "progress.txt"), warn = FALSE), sep = "\n")
```

```
updated   2026-11-22 18:43:12
objects   532/532 done, 0 given up
data      160.5/160.5 GB (100.0%)
eta       
current
```

Code

```
att <- file.path(WORK, "extract_attempts.json")
if (file.exists(att)) {
  a <- unlist(fromJSON(att)); a <- a[a >= P$max_attempts]
  if (length(a)) cat("\nGiven up after", P$max_attempts, "attempts:", names(a), sep = "\n  ")
}
```

#### 4.3 Merge and GPBoost

Code

```
st <- run_engine("merge"); tail_log(file.path(LOG_DIR, "merge.log"), 4)
```

```
[2026-11-23 15:39:03] merging 10 regions, 84 donors, 6,013,346 nuclei
[2026-11-23 15:39:26] merge done
```

Code

```
if (isTRUE(P$run_gpboost) && !nzchar(P$local_dir) && P$max_files == 0) {   # trials (max_files > 0) skip the ~7 GB stream
  st <- run_engine("gpboost", c("--models", "CPS_Local")); tail_log(file.path(LOG_DIR, "gpboost.log"), 3)
}
```

```
[2026-11-23 15:39:28] GPBoost: 207 files, 0 to stream
[2026-11-23 15:39:29] GPBoost long table: 70460 rows
```

Code

```
read.csv(file.path(MR_DIR, "mr_qc_summary.csv")) %>% kable()
```

| level | total | removed\_lt\_min\_nuclei |
| --- | --- | --- |
| subclass | 12479 | 945 |
| supertype | 70692 | 21488 |

### 5. Donor-pseudobulk statistics

Code

```
suppressPackageStartupMessages({ library(metafor); library(lme4); library(lmerTest) })
pb_sub <- read_tab("mr_pseudobulk_subclass"); pb_sup <- read_tab("mr_pseudobulk_supertype")
donors <- read_tab("mr_donor_table")
expr <- read.csv(file.path(MR_DIR, "mr_expression_summary.csv"), check.names = FALSE)
covars <- data.frame(region = donors$region, donor_id = donors$donor_id,
                     sex = getcol(donors, "Sex"), age = getcol(donors, "Age at Death"),
                     pmi = getcol(donors, "PMI"), APOE4 = getcol(donors, "APOE4"),
                     Braak_num = getcol(donors, "Braak_num"), Thal_num = getcol(donors, "Thal_num"))
pb_sub <- left_join(pb_sub, covars, by = c("region", "donor_id")) %>% filter(!is.na(CPS))
pb_sup <- left_join(pb_sup, covars, by = c("region", "donor_id")) %>% filter(!is.na(CPS))
genes <- intersect(GENES, names(pb_sub))
regs  <- intersect(REGION_ORDER, unique(pb_sub$region))
# Cache key: changes whenever the extracted data change (e.g. trial run -> full run)
DATA_FP <- sprintf("%d_%d_%.0f", nrow(pb_sub), nrow(pb_sup), sum(pb_sub$n_nuclei))
donors %>% group_by(region) %>%
  summarise(donors = n_distinct(donor_id), with_CPS = sum(!is.na(CPS)), CPS = first(cps_type),
            APOE4_carriers = sum(APOE4 == "Y", na.rm = TRUE), .groups = "drop") %>%
  arrange(match(region, REGION_ORDER)) %>% kable()
```

| region | donors | with\_CPS | CPS | APOE4\_carriers |
| --- | --- | --- | --- | --- |
| HIP | 40 | 40 | Local | 10 |
| MEC | 81 | 81 | Local | 23 |
| LEC | 34 | 34 | Global | 9 |
| ITG | 43 | 43 | Local | 11 |
| MTG | 84 | 84 | Local | 25 |
| STG | 43 | 43 | Local | 11 |
| FI | 41 | 41 | Local | 10 |
| DFC | 80 | 80 | Local | 23 |
| AnG | 43 | 43 | Local | 11 |
| V1C | 43 | 43 | Local | 11 |

#### 5.1 CPS association within each region

Within each region: Spearman ρ between donor-mean expression and the region’s Local CPS, Benjamini-Hochberg FDR within region; subclasses with fewer than 8 donors are skipped. Two sensitivity analyses accompany each test: (i) an “aggregate then normalise” pseudobulk (`rho_cpm`), less sensitive to low-count nuclei; (ii) a linear model adjusted for sex, age, APOE4 and PMI (`adj_beta_sd`), the same covariates Allen used. The excess of negative associations among significant ones now gets a formal binomial test, as requested in the review.

Code

```
adj_lm <- function(d, g) {
  d <- d[is.finite(d[[g]]) & is.finite(d$CPS), ]
  if (nrow(d) < MIN_DONORS + 4 || sd(d[[g]]) == 0) return(c(NA, NA))
  d$y <- as.numeric(scale(d[[g]])); terms <- "CPS"
  for (v in c("sex", "age", "APOE4", "pmi"))
    if (sum(!is.na(d[[v]])) > 0.8 * nrow(d) && length(unique(na.omit(d[[v]]))) > 1) terms <- c(terms, v)
  fit <- try(lm(reformulate(terms, "y"), data = d), silent = TRUE)
  if (inherits(fit, "try-error")) return(c(NA, NA))
  co <- summary(fit)$coefficients
  if ("CPS" %in% rownames(co)) co["CPS", c("Estimate", "Pr(>|t|)")] else c(NA, NA)
}
assoc_table <- function(df, group_cols) {
  out <- df %>% group_by(across(all_of(c("region", group_cols)))) %>%
    group_modify(function(d, key) {
      if (n_distinct(d$donor_id) < MIN_DONORS) return(data.frame())
      bind_rows(lapply(genes, function(g) {
        s <- spearman_ci(d$CPS, d[[g]])
        cg <- paste0(g, "__cpm"); sc <- if (cg %in% names(d)) spearman_ci(d$CPS, d[[cg]]) else s
        slope <- if (!is.na(s$rho)) unname(coef(lm(d[[g]] ~ d$CPS))[2]) else NA
        a <- adj_lm(d, g)
        data.frame(gene = g, n_donors = s$n, spearman_rho = s$rho, p = s$p, rho_lo = s$lo, rho_hi = s$hi,
                   z = s$z, vz = s$vz, ols_slope = slope, rho_cpm = sc$rho, p_cpm = sc$p,
                   adj_beta_sd = a[1], adj_p = a[2], cps_type = d$cps_type[1])
      }))
    }) %>% ungroup()
  if (!"spearman_rho" %in% names(out)) {
    warning("No region x cell type has >= ", MIN_DONORS, " donors yet (expected in a max_files trial).")
    return(data.frame(region = character(), Subclass = character(), Supertype = character(), gene = character(),
                      n_donors = integer(), spearman_rho = numeric(), p = numeric(), rho_lo = numeric(),
                      rho_hi = numeric(), z = numeric(), vz = numeric(), ols_slope = numeric(), rho_cpm = numeric(),
                      p_cpm = numeric(), adj_beta_sd = numeric(), adj_p = numeric(), cps_type = character(),
                      FDR = numeric(), FDR_cpm = numeric(), adj_FDR = numeric())[, c("region", group_cols,
                      setdiff(c("gene", "n_donors", "spearman_rho", "p", "rho_lo", "rho_hi", "z", "vz", "ols_slope",
                      "rho_cpm", "p_cpm", "adj_beta_sd", "adj_p", "cps_type", "FDR", "FDR_cpm", "adj_FDR"), group_cols))])
  }
  out %>% filter(!is.na(spearman_rho)) %>%
    group_by(region) %>% mutate(FDR = p.adjust(p, "BH"), FDR_cpm = p.adjust(p_cpm, "BH"),
                                adj_FDR = p.adjust(adj_p, "BH")) %>% ungroup()
}
S1 <- cached("S1", assoc_table(pb_sub, "Subclass")); write_res(S1, "mrS1_cps_assoc_subclass")
sig <- filter(S1, FDR < 0.05)
bt <- binom.test(sum(sig$spearman_rho < 0), max(nrow(sig), 1), 0.5)
astro <- filter(S1, Subclass == "Astrocyte")
S1 %>% group_by(region) %>%
  summarise(tests = n(), FDR_lt_0.05 = sum(FDR < 0.05),
            pct_negative = round(100 * mean(spearman_rho[FDR < 0.05] < 0)), .groups = "drop") %>%
  arrange(match(region, REGION_ORDER)) %>% kable()
```

| region | tests | FDR\_lt\_0.05 | pct\_negative |
| --- | --- | --- | --- |
| HIP | 519 | 0 | NaN |
| MEC | 650 | 0 | NaN |
| LEC | 516 | 0 | NaN |
| ITG | 598 | 0 | NaN |
| MTG | 624 | 65 | 86 |
| STG | 621 | 0 | NaN |
| FI | 622 | 0 | NaN |
| DFC | 624 | 0 | NaN |
| AnG | 597 | 0 | NaN |
| V1C | 570 | 0 | NaN |

Code

```
astro %>% filter(gene %in% c("SLC13A5", "MDH1", "MDH2", "SLC25A1", "ACLY", "FASN")) %>%
  transmute(region, gene, cell = sprintf("%+.2f%s", spearman_rho, ifelse(FDR < 0.05, "*", ""))) %>%
  pivot_wider(names_from = gene, values_from = cell) %>% arrange(match(region, REGION_ORDER)) %>%
  kable(caption = "Astrocytes: ρ vs CPS (* FDR < 0.05)")
```

Astrocytes: ρ vs CPS (\* FDR < 0.05)

| region | SLC13A5 | SLC25A1 | MDH2 | MDH1 | ACLY | FASN |
| --- | --- | --- | --- | --- | --- | --- |
| HIP | -0.20 | +0.19 | +0.04 | -0.10 | +0.15 | -0.21 |
| MEC | -0.04 | -0.17 | -0.19 | -0.24 | -0.14 | -0.22 |
| LEC | -0.14 | +0.02 | -0.21 | -0.24 | -0.27 | -0.04 |
| ITG | -0.09 | -0.17 | -0.33 | -0.34 | -0.19 | -0.19 |
| MTG | -0.01 | +0.10 | -0.05 | -0.25 | +0.03 | -0.11 |
| STG | -0.12 | +0.19 | -0.12 | -0.19 | -0.26 | -0.20 |
| FI | -0.03 | -0.16 | -0.19 | -0.03 | -0.07 | -0.25 |
| DFC | +0.09 | +0.13 | -0.04 | -0.13 | +0.24 | +0.02 |
| AnG | -0.42 | -0.07 | -0.26 | -0.43 | +0.30 | -0.15 |
| V1C | -0.17 | -0.11 | -0.10 | +0.00 | +0.12 | -0.08 |

5941 tests were run; 65 reached FDR < 0.05, of which 86% were negative (binomial P = 2e-09). Sign agreement with the alternative pseudobulk: 87%; with the covariate-adjusted model: 83%.

#### 5.2 Supertype level

All 26 genes in every supertype, including the six astrocyte supertypes.

Code

```
S2 <- cached("S2", assoc_table(pb_sup, c("Subclass", "Supertype"))); write_res(S2, "mrS2_cps_assoc_supertype")
S2 %>% filter(Subclass == "Astrocyte", gene %in% c("SLC13A5", "MDH1")) %>%
  transmute(region, Supertype, gene, cell = sprintf("%+.2f%s", spearman_rho, ifelse(FDR < 0.05, "*", ""))) %>%
  pivot_wider(names_from = region, values_from = cell) %>% arrange(gene, Supertype) %>%
  select(gene, Supertype, any_of(REGION_ORDER)) %>% kable()
```

| gene | Supertype | HIP | MEC | LEC | ITG | MTG | STG | FI | DFC | AnG | V1C |
| --- | --- | --- | --- | --- | --- | --- | --- | --- | --- | --- | --- |
| MDH1 | Astro\_1 | -0.13 | -0.24 | -0.13 | -0.22 | -0.34 | -0.31 | -0.10 | -0.06 | -0.18 | +0.06 |
| MDH1 | Astro\_2 | -0.16 | -0.21 | -0.27 | -0.34 | -0.28 | -0.19 | +0.08 | -0.14 | -0.35 | +0.02 |
| MDH1 | Astro\_3 | +0.00 | -0.04 | -0.19 | +0.05 | -0.07 | -0.10 | -0.09 | -0.13 | -0.24 | -0.05 |
| MDH1 | Astro\_4 | -0.12 | +0.01 | +0.32 | +0.17 | -0.08 | -0.01 | +0.21 | +0.01 | NA | -0.07 |
| MDH1 | Astro\_5 | -0.13 | +0.00 | +0.05 | -0.06 | -0.17 | -0.12 | -0.11 | -0.00 | -0.24 | -0.15 |
| MDH1 | Astro\_6-SEAAD | +0.34 | -0.32 | -0.24 | -0.45 | -0.13 | +0.24 | -0.57 | -0.00 | -0.52 | -0.10 |
| SLC13A5 | Astro\_1 | +0.28 | -0.05 | -0.14 | -0.25 | -0.12 | -0.01 | -0.15 | +0.05 | -0.26 | -0.10 |
| SLC13A5 | Astro\_2 | -0.32 | -0.03 | -0.22 | -0.18 | -0.17 | -0.18 | -0.03 | +0.03 | -0.38 | -0.23 |
| SLC13A5 | Astro\_3 | -0.02 | -0.01 | +0.51 | -0.18 | +0.13 | -0.13 | -0.29 | +0.10 | -0.06 | -0.32 |
| SLC13A5 | Astro\_4 | +0.30 | -0.12 | -0.00 | +0.05 | +0.32 | -0.01 | +0.20 | +0.02 | NA | -0.23 |
| SLC13A5 | Astro\_5 | -0.12 | -0.20 | +0.20 | -0.12 | -0.04 | -0.07 | +0.00 | +0.15 | -0.12 | +0.02 |
| SLC13A5 | Astro\_6-SEAAD | -0.36 | -0.10 | +0.21 | -0.25 | +0.09 | +0.16 | -0.05 | -0.01 | -0.13 | -0.37 |

#### 5.3 Pooling across regions

We use two complementary approaches.

**Random-effects meta-analysis** (REML) of Fisher-z ρ, for all regions, neocortex only and allocortex only. It gives between-region heterogeneity (I², τ²). Limitation: it treats regions as independent, but the same donors appear in several regions, which makes the CI too narrow.

**Linear mixed model**, `z ~ CPS + region + (1 | donor)`, with expression standardised within each region. The donor random intercept absorbs the dependence between regions from the same donor. This is therefore the primary pooled test. The likelihood-ratio test for CPS × region says whether the slope differs between regions.

Code

```
meta_one <- function(d) {
  d <- d[is.finite(d$z) & is.finite(d$vz), ]
  if (nrow(d) < 3) return(data.frame())
  m <- try(rma(yi = d$z, vi = d$vz, method = "REML"), silent = TRUE)
  if (inherits(m, "try-error")) m <- try(rma(yi = d$z, vi = d$vz, method = "DL"), silent = TRUE)
  if (inherits(m, "try-error")) return(data.frame())
  data.frame(k = m$k, pooled_rho = tanh(m$b[1]), lo = tanh(m$ci.lb), hi = tanh(m$ci.ub), p = m$pval,
             I2 = m$I2, tau2 = m$tau2, Q_p = m$QEp, n_neg = sum(d$z < 0), n_sig_regions = sum(d$FDR < 0.05))
}
meta_tab <- function(label, rg) S1 %>% filter(region %in% rg) %>% group_by(Subclass, gene) %>%
  group_modify(~ meta_one(.x)) %>% ungroup() %>% mutate(set = label)
META <- bind_rows(meta_tab("all_regions", REGION_ORDER), meta_tab("neocortex", setdiff(REGION_ORDER, ALLOCORTEX)),
                  meta_tab("allocortex", ALLOCORTEX)) %>% group_by(set) %>% mutate(FDR = p.adjust(p, "BH")) %>% ungroup()
write_res(META, "mrS3_meta_across_regions")

lmm_one <- function(d, g) {
  d <- d[is.finite(d[[g]]), ] %>% group_by(region) %>% filter(n() >= MIN_DONORS, sd(.data[[g]]) > 0) %>%
    mutate(y = as.numeric(scale(.data[[g]]))) %>% ungroup()
  if (n_distinct(d$region) < 2) return(NULL)
  f1 <- try(lmerTest::lmer(y ~ CPS + region + (1 | donor_id), data = d), silent = TRUE)
  if (inherits(f1, "try-error")) return(NULL)
  co <- summary(f1)$coefficients["CPS", ]
  m0 <- try(lme4::lmer(y ~ CPS + region + (1 | donor_id), data = d, REML = FALSE), silent = TRUE)
  m1 <- try(lme4::lmer(y ~ CPS * region + (1 | donor_id), data = d, REML = FALSE), silent = TRUE)
  p_int <- if (!inherits(m0, "try-error") && !inherits(m1, "try-error")) anova(m0, m1)$`Pr(>Chisq)`[2] else NA
  data.frame(gene = g, n_obs = nrow(d), n_donors = n_distinct(d$donor_id), n_regions = n_distinct(d$region),
             beta_sd_per_cps = co[["Estimate"]], se = co[["Std. Error"]], p = co[["Pr(>|t|)"]], p_cps_x_region = p_int)
}
LMM <- cached("LMM", pb_sub %>% group_by(Subclass) %>%
  group_modify(function(d, key) bind_rows(lapply(genes, function(g) lmm_one(d, g)))) %>% ungroup() %>%
  mutate(FDR = p.adjust(p, "BH"), FDR_interaction = p.adjust(p_cps_x_region, "BH")))
write_res(LMM, "mrS4_lmm_across_regions")
full_join(META %>% filter(Subclass == "Astrocyte", set == "all_regions") %>%
            select(gene, pooled_rho, lo, hi, p_meta = p, I2, n_sig_regions, k),
          LMM %>% filter(Subclass == "Astrocyte") %>% select(gene, beta_sd_per_cps, p_lmm = p, FDR_lmm = FDR, p_cps_x_region),
          by = "gene") %>% arrange(p_lmm) %>% show(26)
```

| gene | pooled\_rho | lo | hi | p\_meta | I2 | n\_sig\_regions | k | beta\_sd\_per\_cps | p\_lmm | FDR\_lmm | p\_cps\_x\_region |
| --- | --- | --- | --- | --- | --- | --- | --- | --- | --- | --- | --- |
| ACO1 | -3.53e-01 | -0.43900 | -0.26000 | 0.00e+00 | 2.02e+01 | 1 | 10 | -1.0600 | 0.00007 | 0.0266 | 0.034500 |
| IDH3G | -1.92e-01 | -0.27500 | -0.10600 | 1.64e-05 | 0.00e+00 | 0 | 10 | -0.8260 | 0.00223 | 0.0603 | 0.353000 |
| FASN | -1.33e-01 | -0.21900 | -0.04620 | 2.79e-03 | 0.00e+00 | 0 | 10 | -0.6250 | 0.01690 | 0.1630 | 0.000467 |
| IDH3B | -1.71e-01 | -0.25500 | -0.08430 | 1.25e-04 | 0.00e+00 | 0 | 10 | -0.6470 | 0.01790 | 0.1660 | 0.251000 |
| MDH2 | -1.32e-01 | -0.21700 | -0.04420 | 3.23e-03 | 0.00e+00 | 0 | 10 | -0.5760 | 0.02110 | 0.1720 | 0.642000 |
| SLC25A11 | -1.24e-01 | -0.21000 | -0.03660 | 5.52e-03 | 0.00e+00 | 0 | 10 | -0.5820 | 0.02540 | 0.1850 | 0.213000 |
| FH | -1.77e-01 | -0.26100 | -0.09030 | 7.27e-05 | 0.00e+00 | 0 | 10 | -0.5410 | 0.04940 | 0.2430 | 0.050600 |
| MDH1 | -1.98e-01 | -0.28100 | -0.11100 | 9.40e-06 | 0.00e+00 | 0 | 10 | -0.5260 | 0.06210 | 0.2690 | 0.015600 |
| OGDH | 9.73e-02 | -0.00113 | 0.19400 | 5.27e-02 | 1.85e+01 | 0 | 10 | 0.4270 | 0.13000 | 0.3960 | 0.106000 |
| PDHA1 | -2.04e-01 | -0.28700 | -0.11800 | 4.60e-06 | 0.00e+00 | 0 | 10 | -0.4200 | 0.13300 | 0.3960 | 0.093300 |
| GLUD1 | -2.52e-01 | -0.33400 | -0.16700 | 0.00e+00 | 0.00e+00 | 1 | 10 | -0.3300 | 0.14200 | 0.4040 | 0.019100 |
| IDH1 | -1.12e-01 | -0.19800 | -0.02480 | 1.20e-02 | 0.00e+00 | 0 | 10 | -0.3980 | 0.15500 | 0.4150 | 0.000696 |
| PC | 1.34e-01 | 0.04000 | 0.22500 | 5.31e-03 | 1.17e+01 | 0 | 10 | 0.3870 | 0.18000 | 0.4470 | 0.182000 |
| IDH2 | -8.04e-02 | -0.16700 | 0.00713 | 7.18e-02 | 0.00e+00 | 0 | 10 | -0.3300 | 0.19700 | 0.4690 | 0.220000 |
| SLC13A5 | -8.45e-02 | -0.17300 | 0.00489 | 6.39e-02 | 3.05e+00 | 0 | 10 | -0.2700 | 0.29500 | 0.5700 | 0.038100 |
| CS | 9.82e-03 | -0.08210 | 0.10200 | 8.34e-01 | 7.99e+00 | 0 | 10 | 0.2910 | 0.30500 | 0.5760 | 0.049300 |
| IDH3A | -1.63e-01 | -0.24700 | -0.07590 | 2.64e-04 | 0.00e+00 | 0 | 10 | -0.2730 | 0.33100 | 0.5950 | 0.013100 |
| SLC13A3 | -1.72e-01 | -0.25600 | -0.08500 | 1.18e-04 | 0.00e+00 | 1 | 10 | -0.2090 | 0.38500 | 0.6640 | 0.060900 |
| SLC25A1 | -3.13e-05 | -0.09570 | 0.09570 | 9.99e-01 | 1.45e+01 | 0 | 10 | 0.2410 | 0.39100 | 0.6680 | 0.138000 |
| SUCLG1 | -1.47e-01 | -0.23900 | -0.05190 | 2.52e-03 | 1.38e+01 | 0 | 10 | -0.1400 | 0.61700 | 0.8110 | 0.005720 |
| ACLY | -5.86e-04 | -0.12700 | 0.12600 | 9.93e-01 | 5.01e+01 | 0 | 10 | -0.1120 | 0.70000 | 0.8630 | 0.005530 |
| SLC13A2 | 5.32e-03 | -0.09080 | 0.10100 | 9.14e-01 | 1.53e+01 | 0 | 10 | 0.0717 | 0.70200 | 0.8630 | 0.306000 |
| SDHA | -7.76e-02 | -0.16400 | 0.01030 | 8.36e-02 | 3.88e-01 | 0 | 10 | 0.0860 | 0.76500 | 0.8930 | 0.204000 |
| ACO2 | -8.49e-02 | -0.17100 | 0.00291 | 5.81e-02 | 6.12e-04 | 0 | 10 | -0.0703 | 0.80400 | 0.9150 | 0.017400 |
| ACACA | -3.23e-02 | -0.12300 | 0.05900 | 4.88e-01 | 6.41e+00 | 0 | 10 | -0.0372 | 0.89400 | 0.9500 | 0.026000 |
| ACACB | 1.37e-01 | 0.02860 | 0.24300 | 1.35e-02 | 3.25e+01 | 0 | 10 | 0.0165 | 0.95000 | 0.9750 | 0.001020 |

##### Sensitivity of the pooled astrocytic models

The pooled LMM is the basis for inference, so for the astrocytic genes discussed in the paper we refit it four further ways: with the donor’s Global CPS instead of the Local score; on rank-inverse-normal transformed expression (within region); adjusted for log mean library size and the Astro\_2 fraction of astrocytes (both standardised within region); and leaving out each region in turn. Leaving out MTG matters because MTG data also entered the earlier single-region study. These models form Table S17.

Code

```
SENS_GENES <- c("ACO1", "GLUD1", "MDH1", "MDH2", "IDH3G", "FASN", "SLC13A5", "SLC25A1", "ACLY")
astro_pb <- filter(pb_sub, Subclass == "Astrocyte")
sens_dat <- astro_pb %>%
  left_join(distinct(donors, region, donor_id, CPS_Global), by = c("region", "donor_id")) %>%
  left_join(pb_sup %>% filter(Subclass == "Astrocyte") %>% group_by(region, donor_id) %>%
              summarise(astro2_frac = sum(n_nuclei[Supertype == "Astro_2"]) / sum(n_nuclei), .groups = "drop"),
            by = c("region", "donor_id")) %>%
  group_by(region) %>%
  mutate(log_lib_z = as.numeric(scale(log(mean_libsize))), astro2_z = as.numeric(scale(astro2_frac))) %>% ungroup()
sens_fit <- function(d, g, rhs, trans = c("z", "rint")) {
  trans <- match.arg(trans)
  d <- d[is.finite(d[[g]]), ] %>% group_by(region) %>% filter(n() >= MIN_DONORS, sd(.data[[g]]) > 0) %>%
    mutate(y = if (trans == "z") as.numeric(scale(.data[[g]]))
               else qnorm((rank(.data[[g]], ties.method = "average") - 0.5) / n())) %>% ungroup()
  f <- try(lmerTest::lmer(reformulate(c(rhs, "(1 | donor_id)"), "y"), data = d), silent = TRUE)
  if (inherits(f, "try-error")) return(c(beta = NA, se = NA, p = NA))
  co <- summary(f)$coefficients[rhs[1], ]
  c(beta = co[["Estimate"]], se = co[["Std. Error"]], p = co[["Pr(>|t|)"]])
}
SENS <- cached("SENS", bind_rows(lapply(intersect(SENS_GENES, genes), function(g) {
  specs <- list(
    "primary (Local CPS)"                            = list(d = sens_dat, rhs = c("CPS", "region"), t = "z"),
    "Global CPS"                                     = list(d = sens_dat, rhs = c("CPS_Global", "region"), t = "z"),
    "rank-inverse-normal expression"                 = list(d = sens_dat, rhs = c("CPS", "region"), t = "rint"),
    "adjusted for library size and Astro_2 fraction" = list(d = sens_dat, rhs = c("CPS", "region", "log_lib_z", "astro2_z"), t = "z"))
  for (r in regs) specs[[paste("leave out", r)]] <- list(d = filter(sens_dat, region != r), rhs = c("CPS", "region"), t = "z")
  bind_rows(lapply(names(specs), function(nm) {
    s <- specs[[nm]]; v <- sens_fit(s$d, g, s$rhs, s$t)
    data.frame(gene = g, analysis = nm, beta = v[["beta"]], se = v[["se"]], p = v[["p"]])
  }))
})))
write_res(SENS, "mrS16_sensitivity_pooled_lmm")
SENS %>% filter(!grepl("^leave out", analysis)) %>%
  transmute(gene, analysis, cell = sprintf("%+.2f (P = %s)", beta, vapply(p, fmtp, ""))) %>%
  pivot_wider(names_from = analysis, values_from = cell) %>% kable()
```

| gene | primary (Local CPS) | Global CPS | rank-inverse-normal expression | adjusted for library size and Astro\_2 fraction |
| --- | --- | --- | --- | --- |
| ACO1 | -1.06 (P = 7e-05) | -1.50 (P = 1.4e-06) | -1.13 (P = 2.2e-05) | -1.10 (P = 1.7e-06) |
| GLUD1 | -0.33 (P = 0.14) | -1.15 (P = 0.00079) | -0.43 (P = 0.066) | -0.39 (P = 0.046) |
| MDH1 | -0.53 (P = 0.062) | -0.96 (P = 0.0011) | -0.59 (P = 0.035) | -0.58 (P = 0.028) |
| MDH2 | -0.58 (P = 0.021) | -0.55 (P = 0.011) | -0.55 (P = 0.027) | -0.54 (P = 0.026) |
| IDH3G | -0.83 (P = 0.0022) | -0.83 (P = 9e-04) | -0.74 (P = 0.0061) | -0.79 (P = 0.0025) |
| FASN | -0.63 (P = 0.017) | -0.48 (P = 0.2) | -0.34 (P = 0.21) | -0.61 (P = 0.019) |
| SLC13A5 | -0.27 (P = 0.3) | -0.07 (P = 0.83) | -0.15 (P = 0.57) | -0.36 (P = 0.094) |
| SLC25A1 | +0.24 (P = 0.39) | +0.00 (P = 0.99) | +0.15 (P = 0.58) | +0.28 (P = 0.31) |
| ACLY | -0.11 (P = 0.7) | +0.04 (P = 0.89) | -0.01 (P = 0.98) | -0.08 (P = 0.77) |

Code

```
SENS %>% filter(grepl("^leave out", analysis)) %>% group_by(gene) %>%
  summarise(beta_min = min(beta), beta_max = max(beta), p_max = max(p), .groups = "drop") %>% show(9)
```

| gene | beta\_min | beta\_max | p\_max |
| --- | --- | --- | --- |
| ACLY | -0.275 | 0.0589 | 0.895000 |
| ACO1 | -1.230 | -1.0200 | 0.000283 |
| FASN | -0.728 | -0.4150 | 0.103000 |
| GLUD1 | -0.450 | -0.2630 | 0.259000 |
| IDH3G | -0.910 | -0.7900 | 0.004690 |
| MDH1 | -0.673 | -0.4480 | 0.124000 |
| MDH2 | -0.768 | -0.5000 | 0.053500 |
| SLC13A5 | -0.425 | -0.1250 | 0.648000 |
| SLC25A1 | 0.167 | 0.2880 | 0.575000 |

#### 5.4 Regional gradient

If the astrocytic declines (ACO1 above all) follow disease progression, they may be stronger where pathology arrives first. A meta-regression of each region’s ρ on canonical staging rank (1 allocortex, 2 temporal, 3 association, 4 V1C) tests this directly. Remember that ranks 2 to 4 (apart from MTG and DFC) have 43 donors, so precision varies; the meta-regression weights by it.

Code

```
GRAD <- S1 %>% mutate(stage = REGION_STAGE[region]) %>% group_by(Subclass, gene) %>%
  group_modify(function(d, key) {
    d <- d[is.finite(d$z), ]
    if (nrow(d) < 4 || length(unique(d$stage)) < 3) return(data.frame())
    m <- try(rma(yi = z, vi = vz, mods = ~ stage, data = d, method = "REML"), silent = TRUE)
    if (inherits(m, "try-error")) return(data.frame())
    data.frame(k = m$k, slope_z_per_stage = m$b[2], se = m$se[2], p = m$pval[2], R2 = m$R2,
               rho_stage = suppressWarnings(cor(d$stage, d$spearman_rho, method = "spearman")))
  }) %>% ungroup() %>% mutate(FDR = p.adjust(p, "BH"))
write_res(GRAD, "mrS5_regional_gradient")
GRAD %>% filter(Subclass == "Astrocyte") %>% arrange(p) %>% show(10)
```

| Subclass | gene | k | slope\_z\_per\_stage | se | p | R2 | rho\_stage | FDR |
| --- | --- | --- | --- | --- | --- | --- | --- | --- |
| Astrocyte | SDHA | 10 | 0.0914 | 0.0478 | 0.0558 | 100.0 | 0.397 | 1 |
| Astrocyte | ACLY | 10 | 0.1110 | 0.0581 | 0.0558 | 53.1 | 0.510 | 1 |
| Astrocyte | SLC25A11 | 10 | 0.0814 | 0.0478 | 0.0887 | 0.0 | 0.673 | 1 |
| Astrocyte | ACACB | 10 | -0.0864 | 0.0562 | 0.1240 | 24.7 | -0.573 | 1 |
| Astrocyte | IDH1 | 10 | 0.0623 | 0.0477 | 0.1920 | 0.0 | 0.472 | 1 |
| Astrocyte | ACACA | 10 | 0.0580 | 0.0484 | 0.2310 | 55.4 | 0.409 | 1 |
| Astrocyte | CS | 10 | 0.0514 | 0.0492 | 0.2960 | 27.5 | 0.245 | 1 |
| Astrocyte | IDH3A | 10 | 0.0467 | 0.0479 | 0.3300 | 0.0 | 0.371 | 1 |
| Astrocyte | PDHA1 | 10 | 0.0463 | 0.0479 | 0.3330 | 0.0 | 0.258 | 1 |
| Astrocyte | MDH1 | 10 | 0.0463 | 0.0478 | 0.3330 | 0.0 | 0.283 | 1 |

#### 5.5 APOE4, sex and neuropathology

We stratify by APOE4 carrier status and by sex in each region and test the CPS × APOE4 and CPS × sex interactions in a mixed model across all regions. Within a single region APOE4 carriers number about 25 at most, so per-region strata are underpowered; the pooled interaction model uses all regions and donors at once. Braak and Thal are donor-level (not regional) stages and serve as external validation of CPS.

Code

```
focus_strat <- c("ACO1", "GLUD1", "MDH1", "SLC13A5", "MDH2", "FASN")
astro_pb <- filter(pb_sub, Subclass == "Astrocyte")
strat <- function(var) astro_pb %>% filter(!is.na(.data[[var]])) %>%
  group_by(region, level = .data[[var]]) %>%
  group_modify(function(d, k) bind_rows(lapply(focus_strat, function(g) cbind(gene = g, spearman_ci(d$CPS, d[[g]]))))) %>%
  ungroup() %>% filter(!is.na(rho)) %>% mutate(stratifier = var)
STRAT <- bind_rows(strat("APOE4"), strat("sex")); write_res(STRAT, "mrS6_stratified")
INTER <- bind_rows(lapply(focus_strat, function(g) bind_rows(lapply(c("APOE4", "sex"), function(v) {
  d <- astro_pb %>% filter(!is.na(.data[[v]]), is.finite(.data[[g]])) %>% group_by(region) %>%
    mutate(y = as.numeric(scale(.data[[g]]))) %>% ungroup()
  d$mod <- factor(d[[v]])
  if (nlevels(d$mod) < 2) return(NULL)
  f <- try(lmerTest::lmer(y ~ CPS * mod + region + (1 | donor_id), data = d), silent = TRUE)
  if (inherits(f, "try-error")) return(NULL)
  co <- summary(f)$coefficients; r <- grep("^CPS:mod", rownames(co))
  if (!length(r)) return(NULL)
  data.frame(gene = g, modifier = v, term = rownames(co)[r], estimate = co[r, "Estimate"], p = co[r, "Pr(>|t|)"])
}))))
write_res(INTER, "mrS6b_interaction_pooled"); show(INTER)
```

| gene | modifier | term | estimate | p |
| --- | --- | --- | --- | --- |
| ACO1 | APOE4 | CPS:modY | 0.0588 | 0.8990 |
| ACO1 | sex | CPS:modMale | 0.3550 | 0.3540 |
| GLUD1 | APOE4 | CPS:modY | -0.4490 | 0.2000 |
| GLUD1 | sex | CPS:modMale | 0.4820 | 0.1100 |
| MDH1 | APOE4 | CPS:modY | -0.4290 | 0.4170 |
| MDH1 | sex | CPS:modMale | 0.7220 | 0.0878 |
| SLC13A5 | APOE4 | CPS:modY | 0.2870 | 0.4960 |
| SLC13A5 | sex | CPS:modMale | 0.2650 | 0.4590 |
| MDH2 | APOE4 | CPS:modY | 0.6070 | 0.3010 |
| MDH2 | sex | CPS:modMale | 0.6410 | 0.1280 |
| FASN | APOE4 | CPS:modY | -0.3130 | 0.4530 |
| FASN | sex | CPS:modMale | -0.0137 | 0.9690 |

Code

```
STRAT %>% filter(gene == "MDH1", stratifier == "APOE4") %>%
  transmute(region, level, cell = sprintf("%+.2f (n=%d)", rho, n)) %>%
  pivot_wider(names_from = level, values_from = cell) %>% arrange(match(region, REGION_ORDER)) %>%
  kable(caption = "MDH1 ρ by APOE4 carrier status")
```

MDH1 ρ by APOE4 carrier status

| region | N | Y |
| --- | --- | --- |
| HIP | -0.19 (n=30) | -0.08 (n=10) |
| MEC | -0.28 (n=58) | -0.09 (n=23) |
| LEC | -0.21 (n=25) | -0.65 (n=9) |
| ITG | -0.47 (n=32) | +0.12 (n=11) |
| MTG | -0.22 (n=59) | -0.38 (n=25) |
| STG | -0.14 (n=32) | -0.34 (n=11) |
| FI | -0.15 (n=31) | +0.13 (n=10) |
| DFC | -0.28 (n=57) | -0.21 (n=23) |
| AnG | -0.48 (n=32) | -0.70 (n=11) |
| V1C | -0.21 (n=32) | +0.30 (n=11) |

Code

```
NP <- bind_rows(lapply(c("Braak_num", "Thal_num"), function(v) astro_pb %>% group_by(region) %>%
  group_modify(function(d, k) bind_rows(lapply(focus_strat, function(g) cbind(gene = g, spearman_ci(d[[v]], d[[g]]))))) %>%
  ungroup() %>% mutate(measure = sub("_num", "", v))))
write_res(NP, "mrS7_neuropath")
```

#### 5.6 Functional groups, gene–gene correlations and specificity

Code

```
FG <- astro %>% inner_join(GENE_GROUP, by = "gene") %>% group_by(region, group) %>%
  summarise(n_genes = n(), mean_rho = mean(spearman_rho), se = sd(spearman_rho) / sqrt(n()),
            prop_negative = mean(spearman_rho < 0), n_sig = sum(FDR < 0.05), .groups = "drop")
write_res(FG, "mrS8_functional_groups")
FG %>% transmute(region, group, mean_rho = round(mean_rho, 2)) %>% pivot_wider(names_from = region, values_from = mean_rho) %>%
  select(group, any_of(REGION_ORDER)) %>% kable(caption = "Mean ρ per functional group (astrocytes)")
```

Mean ρ per functional group (astrocytes)

| group | HIP | MEC | LEC | ITG | MTG | STG | FI | DFC | AnG | V1C |
| --- | --- | --- | --- | --- | --- | --- | --- | --- | --- | --- |
| Anaplerosis/feeders | 0.10 | -0.19 | -0.08 | -0.12 | -0.18 | -0.22 | -0.05 | -0.05 | -0.16 | 0.01 |
| Cytosolic citrate metab. | -0.07 | -0.22 | -0.27 | -0.23 | -0.26 | -0.16 | -0.09 | -0.16 | -0.34 | 0.02 |
| Lipogenesis | 0.10 | -0.04 | -0.07 | -0.09 | -0.02 | -0.16 | 0.03 | 0.14 | -0.08 | 0.05 |
| Mitochondrial carriers | -0.02 | -0.24 | -0.09 | -0.18 | 0.04 | 0.09 | -0.14 | 0.04 | -0.09 | -0.07 |
| Plasma-membrane transport | -0.03 | -0.11 | -0.06 | -0.08 | -0.03 | -0.16 | -0.02 | 0.01 | -0.24 | -0.19 |
| TCA cycle | -0.05 | -0.18 | -0.20 | -0.13 | -0.08 | -0.11 | -0.07 | -0.05 | -0.18 | 0.00 |

Code

```
GG <- bind_rows(lapply(regs, function(reg) {
  m <- suppressWarnings(cor(filter(astro_pb, region == reg)[, genes], method = "spearman", use = "pairwise.complete.obs"))
  setNames(data.frame(reg, as.data.frame(as.table(m))), c("region", "gene1", "gene2", "rho"))
}))
write_res(GG, "mrS9_donor_gene_cor")
SPEC <- expr %>% filter(gene == "SLC13A5") %>% group_by(region) %>% arrange(desc(mean_lognorm), .by_group = TRUE) %>%
  summarise(astro_mean = mean_lognorm[Subclass == "Astrocyte"][1], astro_pct = pct_detected[Subclass == "Astrocyte"][1],
            next_subclass = Subclass[Subclass != "Astrocyte"][1], next_mean = mean_lognorm[Subclass != "Astrocyte"][1],
            fold = astro_mean / next_mean, astro_rank = which(Subclass == "Astrocyte")[1], .groups = "drop")
write_res(SPEC, "mrS10_slc13a5_specificity")
left_join(SPEC, GG %>% filter(gene1 == "SLC13A5", gene2 %in% c("ACO1", "MDH1")) %>% select(region, gene2, rho) %>%
            pivot_wider(names_from = gene2, names_prefix = "rho_SLC13A5_", values_from = rho), by = "region") %>%
  arrange(match(region, c(REGION_ORDER, "ALL"))) %>% show(12)
```

| region | astro\_mean | astro\_pct | next\_subclass | next\_mean | fold | astro\_rank | rho\_SLC13A5\_ACO1 | rho\_SLC13A5\_MDH1 |
| --- | --- | --- | --- | --- | --- | --- | --- | --- |
| HIP | 0.0250 | 2.97 | Sst Chodl | 0.0107 | 2.34 | 1 | 0.3210 | 0.3810 |
| MEC | 0.0822 | 10.90 | OPC | 0.0124 | 6.64 | 1 | 0.0477 | 0.0991 |
| LEC | 0.0620 | 6.67 | OPC | 0.0104 | 5.96 | 1 | 0.3090 | 0.3060 |
| ITG | 0.1250 | 19.30 | OPC | 0.0129 | 9.69 | 1 | 0.1550 | 0.3180 |
| MTG | 0.1440 | 18.70 | OPC | 0.0136 | 10.60 | 1 | -0.0602 | 0.0891 |
| STG | 0.1550 | 22.50 | OPC | 0.0134 | 11.60 | 1 | 0.1190 | 0.1480 |
| FI | 0.0652 | 6.62 | L5 ET | 0.0145 | 4.51 | 1 | 0.3070 | 0.4780 |
| DFC | 0.1540 | 19.10 | L5 ET | 0.0142 | 10.90 | 1 | 0.0129 | -0.1660 |
| AnG | 0.0974 | 10.50 | L5 ET | 0.0103 | 9.46 | 1 | 0.0600 | 0.2430 |
| V1C | 0.1500 | 16.60 | OPC | 0.0117 | 12.90 | 1 | 0.1600 | -0.0143 |
| ALL | 0.1160 | 14.80 | OPC | 0.0118 | 9.86 | 1 | NA | NA |

The table above checks, in each region, that SLC13A5 is highest in astrocytes (`astro_rank` = 1), and reports the donor-level correlation of SLC13A5 with ACO1 and MDH1, which indicates whether transporter and enzyme expression covary across donors.

#### 5.7 External concordance

Donor-level results are compared with the Allen Institute nucleus-level GPBoost model (expression ~ Region × Local PS + covariates, random intercepts for region and donor), per supertype and region.

Code

```
GP <- NULL
gp_path <- file.path(MR_DIR, "allen_gpboost_panel_long.csv")
if (file.exists(gp_path)) {
  GP <- read.csv(gp_path) %>% filter(term == "CPS_Local") %>%
    select(region, Supertype, gene, gp_coef = coef, gp_p_adj = p_adj) %>%
    inner_join(S2 %>% select(region, Subclass, Supertype, gene, spearman_rho, FDR), by = c("region", "Supertype", "gene"))
  write_res(GP, "mr_concordance_allen_gpboost")
  cat(sprintf("GPBoost vs pseudobulk: n = %d, sign agreement %.0f%%, Spearman r = %.2f\n", nrow(GP),
              100 * mean(sign(GP$gp_coef) == sign(GP$spearman_rho), na.rm = TRUE),
              cor(GP$gp_coef, GP$spearman_rho, method = "spearman", use = "complete.obs")))
} else cat("No GPBoost extract.\n")
```

```
GPBoost vs pseudobulk: n = 29067, sign agreement 69%, Spearman r = 0.46
```

### 6. Nucleus-level models (astrocytes)

We fit negative-binomial GLMMs, `count ~ CPS + offset(log total UMI) + (1 | donor)`, for all 26 panel genes in each region, for all astrocytes and Astro\_2 only, plus a joint cross-region model. A gene is fitted in a region only if it is detected (≥ 1 UMI) in at least 1% of the region’s astrocytic nuclei (pooled across regions for the joint model). Non-converged fits (non-positive-definite Hessian) are reported in the `status` column and excluded from the Benjamini–Hochberg FDR, which is computed across genes within each region and level. We also test whether the decline of metabolic genes differs between SLC13A5+ and SLC13A5− nuclei (CPS × SLC13A5+ interaction). Up to 500 nuclei per donor and region are sampled (fixed seed); set `max_per_donor: .inf` for all. Fits run in parallel and are cached, so later renders are fast.

Code

```
suppressPackageStartupMessages(library(glmmTMB))
N_CORES       <- max(1L, min(8L, parallel::detectCores() - 2L))   # per-region fits
N_CORES_JOINT <- min(4L, N_CORES)                                  # joint fits use more memory
set.seed(20261014)
nuc <- read_tab("mr_nuclei_astrocyte") %>% filter(!is.na(CPS), total_umi > 0)
NB_GENES <- intersect(FOCUS, names(nuc))
if (length(NB_GENES) != length(FOCUS))
  warning("Genes missing from the nucleus table: ", paste(setdiff(FOCUS, NB_GENES), collapse = ", "))
# Detection = fraction of astrocytic nuclei with >= 1 UMI, on ALL nuclei (before subsampling).
# No random numbers are drawn here, so the subsample below is identical to earlier renders.
DET <- nuc %>% group_by(region) %>%
  summarise(across(all_of(NB_GENES), ~ mean(.x > 0)), .groups = "drop") %>%
  pivot_longer(-region, names_to = "gene", values_to = "detection")
DET_ALL <- nuc %>% summarise(across(all_of(NB_GENES), ~ mean(.x > 0))) %>%
  pivot_longer(everything(), names_to = "gene", values_to = "detection")
if (is.finite(P$max_per_donor)) nuc <- nuc %>% group_by(region, donor_id) %>% slice_sample(n = P$max_per_donor) %>% ungroup()
nuc$log_lib <- log(nuc$total_umi)
nuc$slc_pos <- factor(ifelse(nuc$SLC13A5 > 0, "pos", "neg"), levels = c("neg", "pos"))
cat(sprintf("Astrocyte nuclei used: %s | cores: %d (joint %d)\n", format(nrow(nuc), big.mark = ","), N_CORES, N_CORES_JOINT))
```

```
Astrocyte nuclei used: 246,133 | cores: 8 (joint 4)
```

Code

```
fit_nb <- function(d, g, form) {
  d$count <- d[[g]]
  if (sum(d$count > 0) < 30) return(NULL)
  f <- tryCatch(suppressWarnings(glmmTMB(form, data = d, family = nbinom2,
                                         control = glmmTMBControl(parallel = 1))),   # 1 thread per fit
                error = function(e) NULL)
  if (is.null(f)) return(NULL)
  co <- tryCatch(summary(f)$coefficients$cond, error = function(e) NULL)
  if (is.null(co) || !"CPS" %in% rownames(co)) return(NULL)
  list(co = co, ok = isTRUE(f$sdr$pdHess))
}
nb_status <- function(r) if (is.null(r)) "not fitted" else if (r$ok) "converged" else "not converged"
nb_vals <- function(r) if (is.null(r)) list(est = NA_real_, se = NA_real_, p = NA_real_, ok = NA) else
  list(est = r$co["CPS", "Estimate"], se = r$co["CPS", "Std. Error"], p = r$co["CPS", "Pr(>|z|)"], ok = r$ok)
bh_ok <- function(p, ok) { f <- rep(NA_real_, length(p)); ok <- ok %in% TRUE; f[ok] <- p.adjust(p[ok], "BH"); f }
run_par <- function(X, FUN, cores) {
  res <- parallel::mclapply(X, FUN, mc.cores = cores, mc.preschedule = FALSE)
  bad <- vapply(res, function(x) inherits(x, "try-error") || is.null(x), logical(1))
  if (any(bad)) stop(sum(bad), " parallel jobs failed; set N_CORES <- 1 and rerun to see the error")
  res
}

# ---- per region x level x gene -------------------------------------------------
NB <- cached(paste0("NB26_", P$max_per_donor, "_", MIN_DETECT), {
  jobs <- expand.grid(gene = NB_GENES, level = c("Astrocytes", "Astro_2"),
                      region = intersect(REGION_ORDER, unique(nuc$region)), stringsAsFactors = FALSE)
  rows <- run_par(seq_len(nrow(jobs)), function(i) {
    reg <- jobs$region[i]; lv <- jobs$level[i]; g <- jobs$gene[i]
    det <- DET$detection[DET$region == reg & DET$gene == g]
    d <- nuc[nuc$region == reg, ]; if (lv == "Astro_2") d <- d[d$Supertype == "Astro_2", ]
    below <- length(det) == 0 || is.na(det) || det < MIN_DETECT
    r <- if (below) NULL else fit_nb(d, g, count ~ CPS + offset(log_lib) + (1 | donor_id))
    v <- nb_vals(r)
    data.frame(level = lv, region = reg, gene = g, n_nuclei = nrow(d), detection = det,
               status = if (below) "below detection" else nb_status(r),
               nb_glmm_log_coef = v$est, se = v$se, p = v$p, converged = v$ok)
  }, N_CORES)
  bind_rows(rows) %>% group_by(level, region) %>%
    mutate(nb_glmm_FDR = bh_ok(p, status == "converged")) %>% ungroup() %>%
    arrange(match(level, c("Astrocytes", "Astro_2")), match(region, REGION_ORDER), match(gene, GENES))
})
pbk <- bind_rows(astro %>% mutate(level = "Astrocytes"),
                 S2 %>% filter(Supertype == "Astro_2") %>% mutate(level = "Astro_2")) %>%
  select(level, region, gene, pseudobulk_rho = spearman_rho, pseudobulk_FDR = FDR)
NB <- left_join(NB, pbk, by = c("level", "region", "gene")) %>%
  mutate(direction_agree = sign(nb_glmm_log_coef) == sign(pseudobulk_rho))
write_res(NB, "mrS11_nbglmm_per_region")
kable(table(NB$status, NB$level), caption = "NB-GLMM fits by status")
```

NB-GLMM fits by status

|  | Astro\_2 | Astrocytes |
| --- | --- | --- |
| below detection | 10 | 10 |
| converged | 249 | 249 |
| not converged | 1 | 1 |

Code

```
NB %>% filter(gene %in% c("ACO1", "MDH1", "SLC13A5")) %>% arrange(gene, level, match(region, REGION_ORDER)) %>% show(60)
```

| level | region | gene | n\_nuclei | detection | status | nb\_glmm\_log\_coef | se | p | converged | nb\_glmm\_FDR | pseudobulk\_rho | pseudobulk\_FDR | direction\_agree |
| --- | --- | --- | --- | --- | --- | --- | --- | --- | --- | --- | --- | --- | --- |
| Astro\_2 | HIP | ACO1 | 3720 | 0.2290 | converged | -0.66600 | 0.2400 | 5.47e-03 | TRUE | 0.044700 | -0.28600 | 9.30e-01 | TRUE |
| Astro\_2 | MEC | ACO1 | 16900 | 0.3540 | converged | -0.37500 | 0.1190 | 1.63e-03 | TRUE | 0.040700 | -0.32700 | 2.97e-01 | TRUE |
| Astro\_2 | LEC | ACO1 | 6540 | 0.2640 | converged | -0.26600 | 0.1290 | 3.93e-02 | TRUE | 0.221000 | -0.26500 | 8.51e-01 | TRUE |
| Astro\_2 | ITG | ACO1 | 13700 | 0.4510 | converged | -0.34400 | 0.1080 | 1.48e-03 | TRUE | 0.037100 | -0.39300 | 6.90e-01 | TRUE |
| Astro\_2 | MTG | ACO1 | 23400 | 0.4200 | converged | -0.36300 | 0.0847 | 1.81e-05 | TRUE | 0.000452 | -0.46500 | 1.62e-02 | TRUE |
| Astro\_2 | STG | ACO1 | 14600 | 0.4600 | converged | -0.29800 | 0.1070 | 5.45e-03 | TRUE | 0.136000 | -0.40000 | 4.46e-01 | TRUE |
| Astro\_2 | FI | ACO1 | 9280 | 0.2320 | converged | -0.25400 | 0.1340 | 5.82e-02 | TRUE | 0.803000 | -0.23000 | 9.14e-01 | TRUE |
| Astro\_2 | DFC | ACO1 | 24500 | 0.4150 | converged | -0.38300 | 0.0932 | 3.94e-05 | TRUE | 0.000985 | -0.27400 | 3.03e-01 | TRUE |
| Astro\_2 | AnG | ACO1 | 12200 | 0.3000 | converged | -0.50300 | 0.1390 | 2.99e-04 | TRUE | 0.007470 | -0.54600 | 2.07e-01 | TRUE |
| Astro\_2 | V1C | ACO1 | 14100 | 0.3260 | converged | -0.24500 | 0.1230 | 4.65e-02 | TRUE | 0.484000 | -0.06210 | 9.92e-01 | TRUE |
| Astrocytes | HIP | ACO1 | 18000 | 0.2290 | converged | -0.40700 | 0.2000 | 4.15e-02 | TRUE | 0.207000 | -0.16600 | 9.61e-01 | TRUE |
| Astrocytes | MEC | ACO1 | 39600 | 0.3540 | converged | -0.42500 | 0.1070 | 7.24e-05 | TRUE | 0.001810 | -0.36800 | 1.43e-01 | TRUE |
| Astrocytes | LEC | ACO1 | 14000 | 0.2640 | converged | -0.29900 | 0.1060 | 4.73e-03 | TRUE | 0.114000 | -0.37500 | 7.06e-01 | TRUE |
| Astrocytes | ITG | ACO1 | 19800 | 0.4510 | converged | -0.35000 | 0.1010 | 5.24e-04 | TRUE | 0.013100 | -0.42400 | 4.15e-01 | TRUE |
| Astrocytes | MTG | ACO1 | 37000 | 0.4200 | converged | -0.38700 | 0.0767 | 4.00e-07 | TRUE | 0.000011 | -0.53900 | 7.75e-05 | TRUE |
| Astrocytes | STG | ACO1 | 20900 | 0.4600 | converged | -0.22600 | 0.1060 | 3.28e-02 | TRUE | 0.273000 | -0.38600 | 2.62e-01 | TRUE |
| Astrocytes | FI | ACO1 | 17800 | 0.2320 | converged | -0.23300 | 0.1150 | 4.21e-02 | TRUE | 0.390000 | -0.19900 | 8.73e-01 | TRUE |
| Astrocytes | DFC | ACO1 | 38800 | 0.4150 | converged | -0.32300 | 0.0844 | 1.30e-04 | TRUE | 0.003260 | -0.31500 | 1.26e-01 | TRUE |
| Astrocytes | AnG | ACO1 | 19000 | 0.3000 | converged | -0.47800 | 0.1420 | 7.31e-04 | TRUE | 0.009140 | -0.49700 | 1.73e-01 | TRUE |
| Astrocytes | V1C | ACO1 | 21100 | 0.3260 | converged | -0.25100 | 0.1110 | 2.36e-02 | TRUE | 0.591000 | -0.09770 | 9.96e-01 | TRUE |
| Astro\_2 | HIP | MDH1 | 3720 | 0.1390 | converged | -0.61500 | 0.2290 | 7.15e-03 | TRUE | 0.044700 | -0.15600 | 9.78e-01 | TRUE |
| Astro\_2 | MEC | MDH1 | 16900 | 0.2550 | converged | -0.39100 | 0.1370 | 4.38e-03 | TRUE | 0.054800 | -0.20700 | 5.95e-01 | TRUE |
| Astro\_2 | LEC | MDH1 | 6540 | 0.1800 | converged | -0.19200 | 0.1470 | 1.89e-01 | TRUE | 0.349000 | -0.26500 | 8.51e-01 | TRUE |
| Astro\_2 | ITG | MDH1 | 13700 | 0.3620 | converged | -0.31200 | 0.1130 | 5.95e-03 | TRUE | 0.074400 | -0.33700 | 7.32e-01 | TRUE |
| Astro\_2 | MTG | MDH1 | 23400 | 0.3000 | converged | -0.16300 | 0.1300 | 2.11e-01 | TRUE | 0.439000 | -0.28200 | 1.72e-01 | TRUE |
| Astro\_2 | STG | MDH1 | 14600 | 0.3530 | converged | -0.14400 | 0.1380 | 2.96e-01 | TRUE | 0.781000 | -0.19100 | 7.90e-01 | TRUE |
| Astro\_2 | FI | MDH1 | 9280 | 0.1690 | converged | -0.09480 | 0.1880 | 6.14e-01 | TRUE | 0.808000 | 0.08280 | 9.69e-01 | FALSE |
| Astro\_2 | DFC | MDH1 | 24500 | 0.3140 | converged | -0.29200 | 0.1390 | 3.58e-02 | TRUE | 0.089600 | -0.14300 | 6.92e-01 | TRUE |
| Astro\_2 | AnG | MDH1 | 12200 | 0.1980 | converged | -0.35300 | 0.1750 | 4.40e-02 | TRUE | 0.238000 | -0.35000 | 4.36e-01 | TRUE |
| Astro\_2 | V1C | MDH1 | 14100 | 0.2600 | converged | 0.04290 | 0.1510 | 7.76e-01 | TRUE | 0.923000 | 0.01770 | 9.92e-01 | TRUE |
| Astrocytes | HIP | MDH1 | 18000 | 0.1390 | converged | -0.40000 | 0.1480 | 6.84e-03 | TRUE | 0.064400 | -0.10400 | 9.61e-01 | TRUE |
| Astrocytes | MEC | MDH1 | 39600 | 0.2550 | converged | -0.34300 | 0.1360 | 1.14e-02 | TRUE | 0.085600 | -0.24100 | 2.47e-01 | TRUE |
| Astrocytes | LEC | MDH1 | 14000 | 0.1800 | converged | -0.22000 | 0.1270 | 8.32e-02 | TRUE | 0.182000 | -0.24200 | 7.52e-01 | TRUE |
| Astrocytes | ITG | MDH1 | 19800 | 0.3620 | converged | -0.30200 | 0.1030 | 3.31e-03 | TRUE | 0.041400 | -0.34300 | 5.72e-01 | TRUE |
| Astrocytes | MTG | MDH1 | 37000 | 0.3000 | converged | -0.20100 | 0.1150 | 7.97e-02 | TRUE | 0.292000 | -0.24600 | 1.38e-01 | TRUE |
| Astrocytes | STG | MDH1 | 20900 | 0.3530 | converged | -0.16200 | 0.1370 | 2.38e-01 | TRUE | 0.767000 | -0.18500 | 6.68e-01 | TRUE |
| Astrocytes | FI | MDH1 | 17800 | 0.1690 | converged | -0.12300 | 0.1400 | 3.79e-01 | TRUE | 0.631000 | -0.03100 | 9.59e-01 | TRUE |
| Astrocytes | DFC | MDH1 | 38800 | 0.3140 | converged | -0.22900 | 0.1260 | 6.97e-02 | TRUE | 0.174000 | -0.12800 | 5.56e-01 | TRUE |
| Astrocytes | AnG | MDH1 | 19000 | 0.1980 | converged | -0.42200 | 0.1540 | 6.31e-03 | TRUE | 0.052600 | -0.42600 | 2.28e-01 | TRUE |
| Astrocytes | V1C | MDH1 | 21100 | 0.2600 | converged | 0.02440 | 0.1340 | 8.56e-01 | TRUE | 0.937000 | 0.00438 | 9.96e-01 | TRUE |
| Astro\_2 | HIP | SLC13A5 | 3720 | 0.0297 | converged | -1.32000 | 0.4500 | 3.38e-03 | TRUE | 0.042200 | -0.32200 | 8.75e-01 | TRUE |
| Astro\_2 | MEC | SLC13A5 | 16900 | 0.1090 | converged | -0.11600 | 0.3380 | 7.31e-01 | TRUE | 0.812000 | -0.02720 | 9.54e-01 | TRUE |
| Astro\_2 | LEC | SLC13A5 | 6540 | 0.0667 | converged | -0.61800 | 0.3420 | 7.10e-02 | TRUE | 0.221000 | -0.21800 | 9.16e-01 | TRUE |
| Astro\_2 | ITG | SLC13A5 | 13700 | 0.1930 | converged | -0.31400 | 0.3130 | 3.17e-01 | TRUE | 0.704000 | -0.17600 | 8.93e-01 | TRUE |
| Astro\_2 | MTG | SLC13A5 | 23400 | 0.1870 | converged | -0.24500 | 0.2670 | 3.58e-01 | TRUE | 0.597000 | -0.16700 | 5.17e-01 | TRUE |
| Astro\_2 | STG | SLC13A5 | 14600 | 0.2250 | converged | -0.35000 | 0.2990 | 2.42e-01 | TRUE | 0.781000 | -0.18300 | 8.09e-01 | TRUE |
| Astro\_2 | FI | SLC13A5 | 9280 | 0.0662 | converged | 0.00298 | 0.3340 | 9.93e-01 | TRUE | 0.993000 | -0.02770 | 9.91e-01 | FALSE |
| Astro\_2 | DFC | SLC13A5 | 24500 | 0.1910 | converged | 0.14500 | 0.2790 | 6.02e-01 | TRUE | 0.684000 | 0.02930 | 9.51e-01 | TRUE |
| Astro\_2 | AnG | SLC13A5 | 12200 | 0.1050 | converged | -0.62300 | 0.4030 | 1.22e-01 | TRUE | 0.381000 | -0.38100 | 3.73e-01 | TRUE |
| Astro\_2 | V1C | SLC13A5 | 14100 | 0.1660 | converged | -0.67300 | 0.3550 | 5.81e-02 | TRUE | 0.484000 | -0.23400 | 9.92e-01 | TRUE |
| Astrocytes | HIP | SLC13A5 | 18000 | 0.0297 | converged | -1.47000 | 0.5520 | 7.73e-03 | TRUE | 0.064400 | -0.19900 | 9.61e-01 | TRUE |
| Astrocytes | MEC | SLC13A5 | 39600 | 0.1090 | converged | -0.07450 | 0.4160 | 8.58e-01 | TRUE | 0.965000 | -0.03990 | 8.71e-01 | TRUE |
| Astrocytes | LEC | SLC13A5 | 14000 | 0.0667 | converged | -0.49100 | 0.3890 | 2.06e-01 | TRUE | 0.373000 | -0.14400 | 8.20e-01 | TRUE |
| Astrocytes | ITG | SLC13A5 | 19800 | 0.1930 | converged | -0.28900 | 0.3320 | 3.84e-01 | TRUE | 0.641000 | -0.09330 | 8.40e-01 | TRUE |
| Astrocytes | MTG | SLC13A5 | 37000 | 0.1870 | converged | 0.03330 | 0.3080 | 9.14e-01 | TRUE | 0.962000 | -0.00802 | 9.64e-01 | FALSE |
| Astrocytes | STG | SLC13A5 | 20900 | 0.2250 | converged | -0.25600 | 0.3060 | 4.03e-01 | TRUE | 0.767000 | -0.12200 | 7.62e-01 | TRUE |
| Astrocytes | FI | SLC13A5 | 17800 | 0.0662 | converged | -0.01410 | 0.3350 | 9.66e-01 | TRUE | 0.970000 | -0.02870 | 9.59e-01 | TRUE |
| Astrocytes | DFC | SLC13A5 | 38800 | 0.1910 | converged | 0.38100 | 0.3150 | 2.27e-01 | TRUE | 0.305000 | 0.09200 | 6.81e-01 | TRUE |
| Astrocytes | AnG | SLC13A5 | 19000 | 0.1050 | converged | -0.89300 | 0.4770 | 6.10e-02 | TRUE | 0.233000 | -0.42300 | 2.28e-01 | TRUE |
| Astrocytes | V1C | SLC13A5 | 21100 | 0.1660 | converged | -0.63200 | 0.3730 | 9.01e-02 | TRUE | 0.753000 | -0.16800 | 9.96e-01 | TRUE |

Code

```
# ---- joint model across regions ---------------------------------------------------
# Same donors contribute to several regions: donor-level and donor-within-region random intercepts.
# A gene enters the joint model if detected in >= MIN_DETECT of all astrocytic nuclei pooled.
NBJ <- cached(paste0("NBJ26_", P$max_per_donor, "_", MIN_DETECT), bind_rows(run_par(NB_GENES, function(g) {
  det <- DET_ALL$detection[DET_ALL$gene == g]
  below <- is.na(det) || det < MIN_DETECT
  r <- if (below) NULL else
    fit_nb(nuc, g, count ~ CPS + region + offset(log_lib) + (1 | donor_id) + (1 | region:donor_id))
  v <- nb_vals(r)
  data.frame(gene = g, detection = det, status = if (below) "below detection" else nb_status(r),
             coef = v$est, se = v$se, p = v$p, converged = v$ok)
}, N_CORES_JOINT)))
NBJ <- NBJ %>%
  mutate(model = sprintf("count ~ CPS + region + offset(log library size) + (1|donor) + (1|region:donor), nbinom2, <=%s nuclei/donor/region, seed 20261014", P$max_per_donor),
         FDR = bh_ok(p, status == "converged")) %>%
  arrange(match(gene, GENES))
write_res(NBJ, "mrS12_nbglmm_joint"); show(NBJ %>% select(-model), 26)
```

| gene | detection | status | coef | se | p | converged | FDR |
| --- | --- | --- | --- | --- | --- | --- | --- |
| SLC13A5 | 0.1480 | converged | -0.13100 | 0.1580 | 4.07e-01 | TRUE | 6.36e-01 |
| SLC13A2 | 0.0010 | below detection | NA | NA | NA | NA | NA |
| SLC13A3 | 0.4990 | converged | -0.11500 | 0.0923 | 2.13e-01 | TRUE | 5.53e-01 |
| SLC25A1 | 0.0721 | converged | 0.05950 | 0.1010 | 5.57e-01 | TRUE | 7.32e-01 |
| SLC25A11 | 0.0929 | converged | -0.12100 | 0.0981 | 2.17e-01 | TRUE | 5.53e-01 |
| CS | 0.2650 | converged | 0.05410 | 0.0584 | 3.54e-01 | TRUE | 6.32e-01 |
| ACO2 | 0.5180 | converged | -0.02630 | 0.0580 | 6.50e-01 | TRUE | 8.13e-01 |
| IDH3A | 0.2290 | converged | -0.01060 | 0.0547 | 8.47e-01 | TRUE | 9.09e-01 |
| IDH3B | 0.0671 | converged | -0.19300 | 0.0903 | 3.28e-02 | TRUE | 1.64e-01 |
| IDH3G | 0.0654 | converged | -0.25200 | 0.0909 | 5.49e-03 | TRUE | 6.86e-02 |
| OGDH | 0.5260 | converged | 0.04680 | 0.0440 | 2.88e-01 | TRUE | 5.53e-01 |
| SUCLG1 | 0.2580 | converged | -0.02530 | 0.0411 | 5.37e-01 | TRUE | 7.32e-01 |
| SDHA | 0.2790 | converged | 0.00526 | 0.0410 | 8.98e-01 | TRUE | 9.09e-01 |
| FH | 0.0789 | converged | -0.18100 | 0.0823 | 2.79e-02 | TRUE | 1.64e-01 |
| MDH2 | 0.0658 | converged | -0.15500 | 0.0758 | 4.07e-02 | TRUE | 1.70e-01 |
| ACO1 | 0.3700 | converged | -0.24400 | 0.0501 | 1.10e-06 | TRUE | 2.85e-05 |
| IDH1 | 0.2800 | converged | -0.07710 | 0.0705 | 2.74e-01 | TRUE | 5.53e-01 |
| IDH2 | 0.4130 | converged | -0.13100 | 0.0800 | 1.01e-01 | TRUE | 3.61e-01 |
| MDH1 | 0.2740 | converged | -0.15400 | 0.0654 | 1.85e-02 | TRUE | 1.54e-01 |
| ACLY | 0.1460 | converged | -0.02080 | 0.0728 | 7.75e-01 | TRUE | 8.80e-01 |
| ACACA | 0.7200 | converged | -0.01240 | 0.0337 | 7.13e-01 | TRUE | 8.49e-01 |
| ACACB | 0.8510 | converged | -0.00782 | 0.0685 | 9.09e-01 | TRUE | 9.09e-01 |
| FASN | 0.1410 | converged | -0.13200 | 0.1210 | 2.74e-01 | TRUE | 5.53e-01 |
| PC | 0.4290 | converged | 0.07150 | 0.0612 | 2.43e-01 | TRUE | 5.53e-01 |
| PDHA1 | 0.1300 | converged | -0.06120 | 0.0698 | 3.80e-01 | TRUE | 6.34e-01 |
| GLUD1 | 0.7910 | converged | -0.04160 | 0.0657 | 5.27e-01 | TRUE | 7.32e-01 |

Code

```
POS <- cached(paste0("POS3_", P$max_per_donor), {
  out <- list()
  for (reg in intersect(REGION_ORDER, unique(nuc$region))) for (g in c("ACO1", "GLUD1", "MDH1", "MDH2", "FASN", "SLC25A1", "ACLY")) {
    d <- filter(nuc, region == reg)
    r <- fit_nb(d, g, count ~ CPS * slc_pos + offset(log_lib) + (1 | donor_id)); if (is.null(r)) next
    co <- r$co
    out[[length(out) + 1]] <- data.frame(region = reg, gene = g, n_pos = sum(d$slc_pos == "pos"), n_neg = sum(d$slc_pos == "neg"),
      cps_coef_in_neg = co["CPS", "Estimate"], pos_vs_neg = co["slc_pospos", "Estimate"],
      cps_x_pos = co["CPS:slc_pospos", "Estimate"], p_interaction = co["CPS:slc_pospos", "Pr(>|z|)"], converged = r$ok)
  }
  bind_rows(out) %>% mutate(FDR_interaction = p.adjust(p_interaction, "BH"))
})
write_res(POS, "mrS13_slc13a5pos_interaction")
POS %>% filter(gene == "MDH1") %>% show(12)
```

| region | gene | n\_pos | n\_neg | cps\_coef\_in\_neg | pos\_vs\_neg | cps\_x\_pos | p\_interaction | converged | FDR\_interaction |
| --- | --- | --- | --- | --- | --- | --- | --- | --- | --- |
| HIP | MDH1 | 561 | 17400 | -0.39300 | 0.0277 | -0.2330 | 0.6050 | TRUE | 0.950 |
| MEC | MDH1 | 4390 | 35200 | -0.32400 | 0.0806 | -0.1190 | 0.3900 | TRUE | 0.908 |
| LEC | MDH1 | 945 | 13100 | -0.23800 | -0.0254 | 0.2480 | 0.2260 | TRUE | 0.754 |
| ITG | MDH1 | 3730 | 16000 | -0.26100 | 0.0882 | -0.1660 | 0.0887 | TRUE | 0.587 |
| MTG | MDH1 | 6690 | 30400 | -0.21800 | -0.0318 | 0.0785 | 0.3950 | TRUE | 0.908 |
| STG | MDH1 | 4680 | 16200 | -0.15700 | -0.0480 | -0.0231 | 0.8010 | TRUE | 0.950 |
| FI | MDH1 | 1230 | 16600 | -0.09240 | 0.2610 | -0.3760 | 0.1090 | TRUE | 0.587 |
| DFC | MDH1 | 7320 | 31500 | -0.26400 | -0.0513 | 0.1460 | 0.1150 | TRUE | 0.587 |
| AnG | MDH1 | 2060 | 16900 | -0.39300 | 0.1320 | -0.1420 | 0.4510 | TRUE | 0.908 |
| V1C | MDH1 | 3460 | 17700 | -0.00129 | -0.0563 | 0.1260 | 0.3450 | TRUE | 0.908 |

Direction agreement between NB-GLMM and pseudobulk (converged fits): 85% (425/498); disagreements significant in the GLMM: 0.

### 7. Figures

Figures follow a minimal-ink style: no panel boxes or background grids, one accent colour for the primary result and for FDR < 0.05, grey for everything else, and direct labels instead of legends wherever possible. Main figures are numbered as in the manuscript (1 overview, 2 region-level associations, 3 robustness; Figure 4, donor-level co-variation, is drawn in section 8); supplementary figures carry an S, and the power and regional-pattern figure is Figure S6.

Code

```
suppressPackageStartupMessages({ library(ggplot2); library(patchwork); library(scales) })
has_repel <- requireNamespace("ggrepel", quietly = TRUE)
fr <- function(x) factor(x, levels = regs)
# Minimal-ink theme: no panel box, no background grid, thin grey axes, plain strip labels.
INK <- "grey20"; MUTED <- "grey55"; FAINT <- "grey85"
ACCENT <- "#B2182B"                                   # one accent colour: the key result / FDR < 0.05
theme_ink <- theme_classic(base_size = 8) + theme(
  axis.line = element_line(linewidth = 0.25, colour = MUTED), axis.ticks = element_line(linewidth = 0.25, colour = MUTED),
  axis.text = element_text(colour = INK), axis.title = element_text(colour = INK),
  strip.background = element_blank(), strip.text = element_text(size = 8, face = "bold", hjust = 0),
  legend.position = "none", plot.tag = element_text(face = "bold", size = 11),
  panel.spacing = unit(8, "pt"), plot.margin = margin(4, 6, 4, 4))
zero_line <- function(axis = "x") if (axis == "x") geom_vline(xintercept = 0, linewidth = 0.25, colour = MUTED) else
  geom_hline(yintercept = 0, linewidth = 0.25, colour = MUTED)
div <- scale_fill_gradient2(low = "#2166AC", mid = "white", high = ACCENT, midpoint = 0,
                            limits = c(-0.7, 0.7), oob = squish, name = expression(rho))
stage_fill <- c("1" = "grey80", "2" = "grey60", "3" = "grey40", "4" = "grey20")
FIG_GENES <- c("ACO1", "GLUD1", "MDH1", "SLC13A5")    # primary, two supporting, transporter
save_fig <- function(p, name, w, h) {
  pdf_dev <- if (capabilities("cairo")) cairo_pdf else "pdf"
  ggsave(file.path(FIG_DIR, paste0(name, ".png")), p, width = w, height = h, dpi = 600, bg = "white")
  ggsave(file.path(FIG_DIR, paste0(name, ".pdf")), p, width = w, height = h, device = pdf_dev, bg = "white")
  p
}
# Largest raw P declared significant within MTG: the effective BH threshold when many tests carry signal
A_MTG <- max(S1$p[S1$region == "MTG" & S1$FDR < 0.05], na.rm = TRUE)
md_rho <- function(n, a, power = 0.8) tanh((qnorm(1 - a / 2) + qnorm(power)) / sqrt(n - 3))
```

Code

```
# Figure 1. Descriptive overview of the key result
aco <- astro_pb %>% filter(is.finite(ACO1)) %>% group_by(region) %>%
  mutate(z = as.numeric(scale(ACO1)), q = ntile(CPS, 4)) %>% ungroup()
heat <- aco %>% group_by(region, q) %>% summarise(z = mean(z), n = n(), .groups = "drop") %>% mutate(region = fr(region))
lab <- astro %>% filter(gene == "ACO1") %>% transmute(region = fr(region), n = n_donors,
  txt = sprintf("%.2f%s", spearman_rho, ifelse(FDR < 0.05, "*", "")))
p1a <- ggplot(heat, aes(q, region, fill = z)) + geom_tile(colour = "white", linewidth = 0.6) +
  scale_fill_gradient2(low = "#2166AC", mid = "white", high = ACCENT, midpoint = 0, limits = c(-0.8, 0.8), oob = squish,
                       name = "Mean z", breaks = c(-0.5, 0, 0.5)) +
  geom_text(data = lab, aes(x = 4.75, y = region, label = txt), inherit.aes = FALSE, hjust = 0, size = 2.4, colour = INK) +
  geom_text(data = lab, aes(x = 0.25, y = region, label = n), inherit.aes = FALSE, hjust = 1, size = 2.4, colour = MUTED) +
  annotate("text", x = 4.75, y = length(regs) + 0.9, label = "rho", parse = TRUE, hjust = 0, size = 2.6) +
  annotate("text", x = 0.25, y = length(regs) + 0.9, label = "n", hjust = 1, size = 2.6, colour = MUTED) +
  scale_x_continuous(breaks = 1:4, labels = c("Q1\nlow", "Q2", "Q3", "Q4\nhigh"), expand = expansion(add = c(0.9, 0.9))) +
  scale_y_discrete(limits = rev(regs)) + coord_cartesian(clip = "off") +
  labs(x = "CPS quartile within region", y = NULL) +
  theme_ink + theme(axis.line = element_blank(), axis.ticks = element_blank(), legend.position = "bottom",
                    legend.key.height = unit(5, "pt"), legend.key.width = unit(12, "pt"), legend.margin = margin(0, 0, 0, 0), legend.title = element_text(size = 7))
lm_aco <- LMM %>% filter(Subclass == "Astrocyte", gene == "ACO1")
p1b <- ggplot(aco, aes(CPS, z)) + zero_line("y") +
  geom_point(size = 0.5, colour = MUTED, alpha = 0.6, stroke = 0) +
  geom_smooth(method = "lm", formula = y ~ x, colour = ACCENT, fill = ACCENT, alpha = 0.15, linewidth = 0.6) +
  annotate("text", x = 0, y = c(3.1, 2.55, 2.0), hjust = 0, vjust = 1, size = 2.4, colour = INK, parse = TRUE,
           label = c(sprintf('"%d samples, %d donors"', nrow(aco), n_distinct(aco$donor_id)),
                     sprintf('beta == "%.2f SD per CPS unit"', lm_aco$beta_sd_per_cps),
                     if (lm_aco$p < 0.001) sprintf('italic(P) == "%.1f" %%*%% 10^%d', lm_aco$p / 10^floor(log10(lm_aco$p)), floor(log10(lm_aco$p)))
                     else sprintf('italic(P) == "%s"', fmtp(lm_aco$p)))) +
  scale_x_continuous(breaks = c(0, 0.5, 1), limits = c(0, 1)) + coord_cartesian(ylim = c(-3, 3.1)) +
  labs(x = "Local CPS (Global for LEC)", y = "Astrocytic ACO1 (z within region)")
p1b <- p1b + theme_ink
cell <- LMM %>% filter(gene == "ACO1") %>% mutate(lo = beta_sd_per_cps - 1.96 * se, hi = beta_sd_per_cps + 1.96 * se,
  sig = FDR < 0.05, Subclass = reorder(Subclass, beta_sd_per_cps))
p1c <- ggplot(cell, aes(beta_sd_per_cps, Subclass)) + zero_line("x") +
  geom_linerange(aes(xmin = lo, xmax = hi, colour = sig), linewidth = 0.35) +
  geom_point(aes(colour = sig), size = 1.2) + scale_colour_manual(values = c(`FALSE` = MUTED, `TRUE` = ACCENT)) +
  scale_y_discrete(labels = function(x) lapply(x, function(s) if (s == "Astrocyte") bquote(bold(.(s))) else s)) +
  labs(x = "ACO1 slope (SD per CPS unit)", y = NULL) + theme_ink + theme(axis.text.y = element_text(size = 6.5))
save_fig((p1a | p1b | p1c) + plot_layout(widths = c(1.05, 1, 1)) + plot_annotation(tag_levels = "A"), "MRfig1_overview", 7.2, 3.6)
```

Figure 1: Overview of the key result. (A) Mean within-region z of astrocytic ACO1 by CPS quartile in each region; n, donors; right, Spearman rho (\* within-region FDR < 0.05). (B) All donor-region samples: astrocytic ACO1 (z within region) against CPS, with a descriptive linear fit; the annotation gives the pooled LMM estimate. (C) Pooled LMM slope of ACO1 in each subclass (95% CI); red, FDR < 0.05 across 650 models.

Code

```
# Figure 2. Region-level associations for the four focus genes
m2 <- META %>% filter(Subclass == "Astrocyte", set == "all_regions", gene %in% FIG_GENES) %>%
  left_join(LMM %>% filter(Subclass == "Astrocyte") %>% select(gene, FDR_lmm = FDR), by = "gene")
f2 <- bind_rows(astro %>% filter(gene %in% FIG_GENES) %>%
                  transmute(gene, region, rho = spearman_rho, lo = rho_lo, hi = rho_hi, sig = FDR < 0.05, pooled = FALSE),
                m2 %>% transmute(gene, region = "Pooled", rho = pooled_rho, lo, hi, sig = FDR_lmm < 0.05, pooled = TRUE)) %>%
  mutate(region = factor(region, levels = rev(c(regs, "Pooled"))), gene = factor(gene, levels = FIG_GENES))
p2 <- ggplot(f2, aes(rho, region)) + zero_line("x") +
  geom_linerange(aes(xmin = lo, xmax = hi, colour = sig), linewidth = 0.35) +
  geom_hline(yintercept = 1.5, linewidth = 0.25, colour = FAINT) +
  geom_point(aes(shape = pooled, fill = sig, colour = sig), size = 1.6, stroke = 0.4) +
  scale_shape_manual(values = c(`FALSE` = 21, `TRUE` = 23)) +
  scale_fill_manual(values = c(`FALSE` = "white", `TRUE` = ACCENT)) +
  scale_colour_manual(values = c(`FALSE` = INK, `TRUE` = ACCENT)) +
  geom_text(data = m2 %>% mutate(gene = factor(gene, levels = FIG_GENES)),
            aes(x = 0.55, y = 1, label = sprintf("I^2 == %.0f*'%%'", I2)), parse = TRUE,
            inherit.aes = FALSE, size = 2.2, colour = MUTED, hjust = 1) +
  facet_wrap(~ gene, nrow = 1) + scale_x_continuous(breaks = c(-0.5, 0, 0.5)) + coord_cartesian(xlim = c(-0.8, 0.6)) +
  labs(x = expression("Spearman " * rho * " with CPS (95% CI)"), y = NULL) + theme_ink +
  theme(strip.text = element_text(face = "bold.italic"))
save_fig(p2, "MRfig2_forest", 7.2, 3)
```

Figure 2: Region-level Spearman rho (95% CI) of astrocytic ACO1, GLUD1, MDH1 and SLC13A5 with CPS. Circles: regions, red when within-region FDR < 0.05. Diamonds: random-effects pooled rho, red when the donor-level LMM reaches FDR < 0.05. I2: between-region heterogeneity.

Code

```
# Figure 3. Robustness: sensitivity models, nucleus-level models and the data generators' model
s3 <- SENS %>% filter(gene %in% FIG_GENES) %>%
  mutate(lo = beta - 1.96 * se, hi = beta + 1.96 * se, loro = grepl("^leave out", analysis),
         row = case_when(analysis == "primary (Local CPS)" ~ "Primary (Local CPS)",
                         analysis == "Global CPS" ~ "Global CPS",
                         analysis == "rank-inverse-normal expression" ~ "Rank-inverse-normal",
                         grepl("^adjusted", analysis) ~ "Adjusted: library size, Astro_2",
                         TRUE ~ "Leave one region out"),
         row = factor(row, levels = rev(c("Primary (Local CPS)", "Global CPS", "Rank-inverse-normal",
                                          "Adjusted: library size, Astro_2", "Leave one region out"))),
         gene = factor(gene, levels = FIG_GENES), sig = p < 0.05)
p3a <- ggplot(s3, aes(beta, row)) + zero_line("x") +
  geom_linerange(data = filter(s3, !loro), aes(xmin = lo, xmax = hi, colour = sig), linewidth = 0.35) +
  geom_point(data = filter(s3, !loro), aes(colour = sig), size = 1.4) +
  geom_point(data = filter(s3, loro), aes(colour = sig), size = 0.9, shape = 124) +
  scale_colour_manual(values = c(`FALSE` = MUTED, `TRUE` = ACCENT)) +
  scale_y_discrete(limits = levels(s3$row)) +
  facet_wrap(~ gene, nrow = 1) + scale_x_continuous(breaks = c(-2, -1, 0, 1)) +
  labs(x = "Pooled LMM slope (SD per CPS unit, 95% CI)", y = NULL) + theme_ink +
  theme(strip.text = element_text(face = "bold.italic"))
n3 <- NB %>% filter(level == "Astrocytes", gene %in% FIG_GENES) %>%
  mutate(lo = nb_glmm_log_coef - 1.96 * se, hi = nb_glmm_log_coef + 1.96 * se, region = fr(region),
         gene = factor(gene, levels = FIG_GENES), sig = nb_glmm_FDR < 0.05)
j3 <- NBJ %>% filter(gene %in% FIG_GENES) %>% mutate(gene = factor(gene, levels = FIG_GENES),
  lo = coef - 1.96 * se, hi = coef + 1.96 * se, sig = p < 0.05)
p3b <- ggplot(n3, aes(nb_glmm_log_coef, region)) + zero_line("x") +
  geom_linerange(aes(xmin = lo, xmax = hi, colour = sig), linewidth = 0.3) +
  geom_point(aes(colour = sig), size = 1.1) +
  geom_rect(data = j3, aes(xmin = lo, xmax = hi, ymin = -Inf, ymax = Inf), inherit.aes = FALSE, fill = ACCENT, alpha = 0.08) +
  geom_vline(data = j3, aes(xintercept = coef), colour = ACCENT, linewidth = 0.35, linetype = "22") +
  scale_colour_manual(values = c(`FALSE` = MUTED, `TRUE` = ACCENT)) + scale_y_discrete(limits = rev(regs)) +
  facet_wrap(~ gene, nrow = 1, scales = "free_x") +
  labs(x = "Nucleus-level NB-GLMM log rate ratio per CPS unit (95% CI)", y = NULL) + theme_ink +
  theme(strip.text = element_text(face = "bold.italic"))
pl3 <- list(p3a, p3b)
if (!is.null(GP)) {
  g3 <- GP %>% filter(Subclass == "Astrocyte", gene %in% FIG_GENES) %>%
    mutate(gene = factor(gene, levels = rev(FIG_GENES)), sig = gp_p_adj < 0.05)
  g3n <- g3 %>% group_by(gene) %>% summarise(txt = sprintf("%s (%d/%d < 0)", gene[1], sum(gp_coef < 0), n()), .groups = "drop")
  pl3[[3]] <- ggplot(g3, aes(gp_coef, gene)) + zero_line("x") +
    geom_jitter(aes(colour = sig), height = 0.18, width = 0, size = 0.9, alpha = 0.8, stroke = 0) +
    scale_y_discrete(labels = setNames(g3n$txt, as.character(g3n$gene))) +
    scale_colour_manual(values = c(`FALSE` = MUTED, `TRUE` = ACCENT)) +
    labs(x = "GPBoost Local-CPS coefficient (astrocyte supertype x region)", y = NULL) + theme_ink +
    theme(axis.text.y = element_text(size = 7))
}
save_fig(wrap_plots(pl3, ncol = 1, heights = c(1, 1.6, 0.8)[seq_along(pl3)]) + plot_annotation(tag_levels = "A"),
         "MRfig3_robustness", 7.2, 7)
```

Figure 3: Robustness. (A) Pooled LMM slope under each sensitivity analysis (95% CI); ticks, the ten leave-one-region-out estimates; red, P < 0.05. (B) Nucleus-level NB-GLMM coefficients in astrocytes of each region (95% CI; red, FDR < 0.05 within region); dashed line and band, joint cross-region model. (C) Local-CPS coefficients of the GPBoost model released with the data for astrocyte supertype x region combinations; red, its FDR < 0.05.

Code

```
# Figure 4. Power and the regional pattern
nn <- 30:90
pw <- bind_rows(lapply(list(c("alpha = 0.05", 0.05), c(sprintf("alpha = %.4f (MTG FDR threshold)", A_MTG), A_MTG),
                            c("alpha = 0.05/600 (single association)", 0.05 / 600)), function(a)
  data.frame(n = nn, md = md_rho(nn, as.numeric(a[2])), thr = a[1])))
pw$thr <- factor(pw$thr, levels = unique(pw$thr))
obs <- astro %>% filter(gene == "ACO1") %>% transmute(region, n = n_donors, r = abs(spearman_rho), sig = FDR < 0.05)
ends <- pw %>% group_by(thr) %>% filter(n == max(n))
p4a <- ggplot(pw, aes(n, md)) +
  geom_line(aes(linetype = thr), colour = INK, linewidth = 0.4) +
  scale_linetype_manual(values = c("solid", "42", "12")) +
  geom_text(data = ends, aes(label = c("alpha == 0.05", sprintf("alpha == %.4f", A_MTG), "alpha == 0.05/600")),
            parse = TRUE, hjust = 0, nudge_x = 1, size = 2.3, colour = INK) +
  geom_point(data = obs, aes(n, r, colour = sig), size = 1.4) +
  scale_colour_manual(values = c(`FALSE` = MUTED, `TRUE` = ACCENT)) +
  { if (has_repel) ggrepel::geom_text_repel(data = obs, aes(n, r, label = region), size = 2.2, colour = MUTED,
                                            min.segment.length = 0, segment.size = 0.2, seed = 1)
    else geom_text(data = obs, aes(n, r, label = region), size = 2.2, colour = MUTED, vjust = -0.8) } +
  scale_x_continuous(breaks = c(34, 43, 60, 84)) + scale_y_continuous(limits = c(0, 0.8)) +
  coord_cartesian(xlim = c(30, 90), clip = "off") +
  labs(x = "Donors in region", y = expression("Minimum detectable |" * rho * "| (80% power)")) + theme_ink +
  theme(plot.margin = margin(4, 48, 4, 4))
g4 <- astro %>% filter(gene %in% FIG_GENES) %>% mutate(stage = REGION_STAGE[region], gene = factor(gene, levels = FIG_GENES)) %>%
  left_join(GRAD %>% filter(Subclass == "Astrocyte") %>% transmute(gene = factor(gene, levels = FIG_GENES), p_grad = p, se_grad = se), by = "gene")
p4b <- ggplot(g4, aes(stage, spearman_rho)) + zero_line("y") +
  geom_smooth(method = "lm", formula = y ~ x, colour = INK, fill = FAINT, linewidth = 0.4) +
  geom_point(aes(colour = FDR < 0.05), size = 1.2) + scale_colour_manual(values = c(`FALSE` = MUTED, `TRUE` = ACCENT)) +
  geom_text(data = distinct(g4, gene, p_grad, se_grad),
            aes(x = 0.6, y = 0.55, label = sprintf("P = %.2f\nMDE = %.2f", p_grad, 2.8 * se_grad)),
            hjust = 0, vjust = 1, size = 2.2, colour = INK, inherit.aes = FALSE) +
  facet_wrap(~ gene, nrow = 1) + coord_cartesian(ylim = c(-0.8, 0.6)) +
  scale_x_continuous(breaks = 1:4, expand = expansion(add = 0.4)) +
  labs(x = "Staging rank (1 allocortex, 2 temporal, 3 association, 4 V1C)", y = expression("Astrocytic " * rho * " with CPS")) + theme_ink +
  theme(strip.text = element_text(face = "bold.italic"))
save_fig(p4a + p4b + plot_layout(widths = c(1, 2.1)) + plot_annotation(tag_levels = "A"), "MRfigS6_power_gradient", 7.2, 3)
```

Figure 4: Power and the regional pattern. (A) Smallest true |rho| detectable with 80% power by donors per region (Fisher z) at three two-sided alpha levels: uncorrected, the largest raw P declared significant in MTG, and the Bonferroni level that Benjamini-Hochberg approaches when one association is present among about 600 tests. Points: observed astrocytic ACO1 |rho| (red, within-region FDR < 0.05). (B) Region-level astrocytic rho against canonical staging rank with meta-regression P and the minimum detectable slope (MDE, Fisher z per rank, 80% power).

#### Supplementary figures

Code

```
# Supplementary figures
# S1. SLC13A5 cellular specificity
e1 <- expr %>% filter(gene == "SLC13A5", region %in% regs) %>% mutate(region = fr(region))
e1$Subclass <- factor(e1$Subclass, levels = expr %>% filter(gene == "SLC13A5", region == "ALL") %>% arrange(pct_detected) %>% pull(Subclass))
ps1a <- ggplot(e1, aes(region, Subclass, fill = pct_detected)) + geom_tile(colour = "white", linewidth = 0.3) +
  scale_fill_gradient(low = "grey97", high = ACCENT, name = "% nuclei\ndetected") + labs(x = NULL, y = NULL) + theme_ink +
  theme(axis.line = element_blank(), axis.ticks = element_blank(), axis.text.x = element_text(angle = 45, hjust = 1),
        legend.position = "right", legend.key.width = unit(5, "pt"), axis.text.y = element_text(size = 6.5))
asup <- pb_sup %>% filter(Subclass == "Astrocyte") %>% group_by(region, Supertype) %>%
  summarise(pct = 100 * sum(SLC13A5__det * n_nuclei) / sum(n_nuclei), .groups = "drop") %>% mutate(region = fr(region))
spread <- function(y, gap) { o <- order(y); v <- y[o]; for (i in seq_along(v)[-1]) v[i] <- max(v[i], v[i - 1] + gap); y[o] <- v; y }
ends1 <- asup %>% filter(region == tail(regs, 1)) %>% mutate(ylab = spread(pct, 0.06 * diff(range(asup$pct))))
ps1b <- ggplot(asup, aes(region, pct, group = Supertype)) +
  geom_line(aes(colour = Supertype == "Astro_2"), linewidth = 0.4) + geom_point(aes(colour = Supertype == "Astro_2"), size = 0.9) +
  geom_text(data = ends1, aes(x = length(regs) + 0.35, y = ylab, label = Supertype), hjust = 0, size = 2.1, colour = INK, inherit.aes = FALSE) +
  scale_colour_manual(values = c(`FALSE` = MUTED, `TRUE` = ACCENT)) + coord_cartesian(clip = "off") +
  scale_x_discrete(expand = expansion(add = c(0.6, 0.6))) +
  labs(x = NULL, y = "SLC13A5 % detected") + theme_ink + theme(axis.text.x = element_text(angle = 45, hjust = 1), plot.margin = margin(4, 52, 4, 4))
ps1c <- ggplot(SPEC %>% filter(region %in% regs) %>% mutate(region = fr(region)), aes(region, fold)) +
  geom_col(width = 0.6, fill = "grey60") + geom_hline(yintercept = 1, linewidth = 0.25, colour = INK, linetype = "22") +
  geom_text(aes(label = sprintf("%.1f", fold)), vjust = -0.4, size = 2.1, colour = INK) +
  scale_y_continuous(expand = expansion(mult = c(0, 0.12))) +
  labs(x = NULL, y = "Astrocyte / next subclass (mean)") + theme_ink + theme(axis.text.x = element_text(angle = 45, hjust = 1))
save_fig((ps1a | (ps1b / ps1c)) + plot_layout(widths = c(1.2, 1)) + plot_annotation(tag_levels = "A"),
         "MRfigS1_slc13a5_specificity", 7.2, 6)

# S2. All 26 genes in astrocytes
a <- bind_rows(astro %>% select(region, gene, rho = spearman_rho, FDR),
               META %>% filter(Subclass == "Astrocyte", set == "all_regions") %>%
                 left_join(LMM %>% filter(Subclass == "Astrocyte") %>% select(gene, FDR_lmm = FDR), by = "gene") %>%
                 transmute(region = "Pooled", gene, rho = pooled_rho, FDR = FDR_lmm)) %>%
  left_join(GENE_GROUP, by = "gene") %>%
  mutate(region = factor(region, levels = c(regs, "Pooled")), gene = factor(gene, levels = rev(GENES)),
         group = factor(group, levels = names(FUNC_GROUPS)))
save_fig(ggplot(a, aes(region, gene, fill = rho)) + geom_tile(colour = "white", linewidth = 0.4) +
  geom_point(data = filter(a, FDR < 0.05), size = 0.8, colour = INK) + div +
  facet_grid(group ~ ., scales = "free_y", space = "free_y", switch = "y") + labs(x = NULL, y = NULL) + theme_ink +
  theme(axis.line = element_blank(), axis.ticks = element_blank(), axis.text.x = element_text(angle = 45, hjust = 1),
        axis.text.y = element_text(face = "italic", size = 6.5), strip.placement = "outside",
        strip.text.y.left = element_text(angle = 0, size = 6, face = "plain", hjust = 1), legend.position = "right",
        legend.key.width = unit(5, "pt")),
  "MRfigS2_astro_heatmap", 5.5, 7)

# S3. Donor-level trajectories
t5 <- astro_pb %>% select(region, donor_id, CPS, all_of(FIG_GENES)) %>%
  pivot_longer(all_of(FIG_GENES), names_to = "gene", values_to = "expr") %>%
  mutate(region = fr(region), gene = factor(gene, levels = FIG_GENES))
save_fig(ggplot(t5, aes(CPS, expr)) + geom_point(size = 0.5, colour = MUTED, stroke = 0) +
  geom_smooth(method = "loess", formula = y ~ x, span = 1, colour = ACCENT, fill = ACCENT, alpha = 0.12, linewidth = 0.5) +
  facet_grid(gene ~ region, scales = "free_y") + scale_x_continuous(breaks = c(0, 0.5), limits = c(0, 1)) +
  labs(x = "Local CPS (Global for LEC)", y = "Donor-mean log-normalised expression") + theme_ink +
  theme(strip.text.y = element_text(face = "bold.italic", angle = 0, hjust = 0), strip.text.x = element_text(hjust = 0.5),
        panel.spacing = unit(4, "pt"), axis.text = element_text(size = 6)),
  "MRfigS3_trajectories", 9, 5.6)

# S4. Agreement between analytical approaches
ps4a <- ggplot(filter(NB, status == "converged"), aes(pseudobulk_rho, nb_glmm_log_coef)) + zero_line("x") + zero_line("y") +
  geom_point(aes(colour = gene == "ACO1"), size = 0.9, stroke = 0) +
  scale_colour_manual(values = c(`FALSE` = MUTED, `TRUE` = ACCENT)) +
  labs(x = expression("Donor-pseudobulk " * rho), y = "NB-GLMM log rate ratio") + theme_ink
ps4b <- ggplot(S1, aes(spearman_rho, rho_cpm)) + geom_abline(linewidth = 0.25, colour = MUTED, linetype = "22") +
  geom_point(size = 0.3, alpha = 0.25, stroke = 0, colour = INK) +
  labs(x = expression(rho * ", mean log-normalised"), y = expression(rho * ", aggregate-then-normalise")) + theme_ink
pl4 <- list(ps4a, ps4b)
if (!is.null(GP)) pl4[[3]] <- ggplot(GP, aes(spearman_rho, gp_coef)) + zero_line("x") + zero_line("y") +
  geom_point(size = 0.3, alpha = 0.25, stroke = 0, colour = INK) +
  geom_point(data = filter(GP, gene == "ACO1", Subclass == "Astrocyte"), colour = ACCENT, size = 1) +
  labs(x = expression("Donor-pseudobulk " * rho * " (supertype)"), y = "GPBoost coefficient") + theme_ink
save_fig(wrap_plots(pl4, ncol = 3) + plot_annotation(tag_levels = "A"), "MRfigS4_method_agreement", 7.2, 2.6)
```

Figure 5

Figure 6

Figure 7

Figure 8

### 8. Donor-level co-variation beyond pseudoprogression

Table S11 reports donor-level correlations between panel genes without any adjustment. Two genes that both fall with CPS, or that both follow a technical factor such as RNA quality or astrocyte composition, correlate even if nothing else links them. This section asks which panel genes co-vary across donors **beyond** pseudoprogression, and which genes across the genome co-vary with *ACO1*.

The partial correlations are computed by a separate notebook, `Supplementary_File_3_panel_donor_partners.qmd` (Supplementary File 3), because it reads Allen’s astrocyte pseudobulk for all 36,601 genes rather than the 26-gene extract used here. In brief, for each region:

1. Astrocyte UMI sums per donor × region (≥ 10 nuclei), genes kept if CPM ≥ 1 in at least half of the region’s donors, median-of-ratios normalisation, log2(x + 1).
2. Ranks of every gene regressed on rank(CPS), sex, age, post-mortem interval, log number of nuclei, 10x chemistry, RIN, sequencing depth, intronic fraction, astrocyte supertype fractions and the top three principal components of the residuals (hidden factors). The correlation of two genes’ residuals is their partial Spearman ρ. The same is done without the hidden factors (CPS and covariates only) and without any adjustment.
3. Fisher-z random-effects meta-analysis across regions (DerSimonian–Laird), Benjamini–Hochberg FDR over genes for each target gene, and a donor-averaged check (each donor’s residuals averaged over regions, one correlation over independent donors).

**Tiers** (|ρ| ≥ 0.2 and the same sign in at least two thirds of regions): *tier 1, specific* passes FDR < 0.05 with hidden factors removed and in the donor-averaged check; *tier 2, broad axis* passes only without hidden factors. Regions share donors, so meta-analytic P values are optimistic; removing hidden factors can also remove real biology when a gene’s partners form a dominant axis.

This section only reads the result tables of that notebook. Set `partners_dir` in the YAML header to their folder; if the folder is missing, the section is skipped and Figure 4, Figure S5 and Tables S18 to S24 are not written.

Code

```
PARTNERS_DIR <- path.expand(if (is.null(P$partners_dir)) "~/SEAAD_aco1_partners_work/results" else P$partners_dir)
HAS_PARTNERS <- file.exists(file.path(PARTNERS_DIR, "panel_x_panel_adjusted.csv"))
if (!HAS_PARTNERS) {
  cat("Partner results not found in", PARTNERS_DIR, "- section skipped.\n")
} else {
  PP_GENES <- intersect(GENES, read.csv(file.path(PARTNERS_DIR, "panel_overview.csv"))$target)  # panel order
  PXP <- read.csv(file.path(PARTNERS_DIR, "panel_x_panel_adjusted.csv"), stringsAsFactors = FALSE)
  PART_OVERVIEW <- read.csv(file.path(PARTNERS_DIR, "panel_overview.csv"), stringsAsFactors = FALSE)
  PART_SETS <- read.csv(file.path(PARTNERS_DIR, "gene_sets_all_targets.csv"), stringsAsFactors = FALSE)
  PART_SHARED <- read.csv(file.path(PARTNERS_DIR, "shared_partners.csv"), stringsAsFactors = FALSE)
  read_target <- function(g) {
    f <- file.path(PARTNERS_DIR, g, "partners_meta.csv")
    if (file.exists(f)) read.csv(f, stringsAsFactors = FALSE) else NULL
  }
  PART_ALL <- bind_rows(lapply(PP_GENES, read_target))
  cat(length(PP_GENES), "panel genes analysed (", paste(setdiff(GENES, PP_GENES), collapse = ", "),
      "below the expression filter );", nrow(PART_ALL), "target x gene rows\n")
}
```

```
25 panel genes analysed ( SLC13A2 below the expression filter ); 449825 target x gene rows
```

#### 8.1 Panel × panel: unadjusted and adjusted

Each pair of panel genes appears twice in the source table (once with each gene as target). The partial ρ is the same in both rows; the FDR differs because it is computed over all genes for each target, so the larger of the two is kept.

Code

```
  PAIRS <- PXP %>% filter(target %in% PP_GENES, gene %in% PP_GENES, target != gene) %>%
    mutate(i = match(target, PP_GENES), j = match(gene, PP_GENES),
           gene1 = ifelse(i < j, target, gene), gene2 = ifelse(i < j, gene, target)) %>%
    group_by(gene1, gene2) %>%
    summarise(k = max(k), rho_unadjusted = mean(rho_raw_mean), rho_cps_covariates = mean(rho_meta_no_pcs),
              fdr_cps_covariates = max(fdr_no_pcs), rho_adjusted = mean(rho_meta), I2 = max(I2),
              same_sign = min(same_sign), fdr = max(fdr), rho_donor_avg = mean(rho_donor_avg),
              fdr_donor_avg = max(fdr_donor_avg),
              tier = if (any(tier == "1 specific", na.rm = TRUE)) "1 specific" else
                     if (any(tier == "2 broad axis", na.rm = TRUE)) "2 broad axis" else "",
              .groups = "drop") %>%
    mutate(retained = fdr < 0.05 & abs(rho_adjusted) >= 0.2) %>%
    arrange(match(gene1, PP_GENES), match(gene2, PP_GENES))
  PAIR_SUM <- with(PAIRS, data.frame(
    pairs = nrow(PAIRS),
    median_abs_rho_unadjusted = median(abs(rho_unadjusted)),
    median_abs_rho_cps_covariates = median(abs(rho_cps_covariates)),
    median_abs_rho_adjusted = median(abs(rho_adjusted)),
    adjusted_fdr05 = sum(fdr < 0.05), retained_fdr05_rho02 = sum(retained), tier1 = sum(tier == "1 specific"),
    unadjusted_abs03 = sum(abs(rho_unadjusted) >= 0.3),
    unadjusted_abs03_retained = sum(abs(rho_unadjusted) >= 0.3 & retained),
    new_after_adjustment = sum(retained & abs(rho_unadjusted) < 0.1)))
  write_res(PAIRS, "mrS17_panel_pairs_adjusted")
kable(data.frame(statistic = names(PAIR_SUM), value = signif(unlist(PAIR_SUM), 3)), row.names = FALSE,
      caption = "Panel pairs before and after adjustment")
```

Panel pairs before and after adjustment

| statistic | value |
| --- | --- |
| pairs | 300.0000 |
| median\_abs\_rho\_unadjusted | 0.1470 |
| median\_abs\_rho\_cps\_covariates | 0.1520 |
| median\_abs\_rho\_adjusted | 0.0821 |
| adjusted\_fdr05 | 52.0000 |
| retained\_fdr05\_rho02 | 33.0000 |
| tier1 | 15.0000 |
| unadjusted\_abs03 | 52.0000 |
| unadjusted\_abs03\_retained | 14.0000 |
| new\_after\_adjustment | 7.0000 |

Code

```
  PAIRS %>% filter(retained) %>% arrange(desc(rho_adjusted)) %>%
    transmute(pair = paste(gene1, gene2, sep = "–"), unadjusted = round(rho_unadjusted, 2),
              `CPS + covariates` = round(rho_cps_covariates, 2), adjusted = round(rho_adjusted, 2),
              FDR = signif(fdr, 2), `donor-avg` = round(rho_donor_avg, 2), tier) %>%
    kable(caption = "Panel pairs retained after adjustment (FDR < 0.05, |ρ| ≥ 0.2)")
```

Panel pairs retained after adjustment (FDR < 0.05, |ρ| ≥ 0.2)

| pair | unadjusted | CPS + covariates | adjusted | FDR | donor-avg | tier |
| --- | --- | --- | --- | --- | --- | --- |
| SUCLG1–MDH1 | 0.44 | 0.42 | 0.45 | 0.0e+00 | 0.63 | 1 specific |
| ACACA–FASN | -0.08 | 0.06 | 0.40 | 0.0e+00 | 0.53 | 1 specific |
| ACLY–FASN | 0.26 | 0.21 | 0.34 | 4.7e-06 | 0.46 | 1 specific |
| FH–MDH1 | 0.38 | 0.36 | 0.31 | 2.8e-06 | 0.39 | 1 specific |
| MDH1–PDHA1 | 0.45 | 0.35 | 0.29 | 3.5e-03 | 0.46 | 1 specific |
| IDH3A–MDH1 | 0.34 | 0.31 | 0.28 | 1.9e-05 | 0.36 | 1 specific |
| ACO2–OGDH | 0.23 | 0.33 | 0.27 | 3.8e-05 | 0.39 | 1 specific |
| ACO2–GLUD1 | 0.01 | 0.10 | 0.27 | 1.7e-05 | 0.40 | 1 specific |
| IDH1–FASN | 0.15 | 0.06 | 0.27 | 4.4e-05 | 0.38 | 1 specific |
| IDH3G–MDH1 | 0.33 | 0.34 | 0.25 | 2.8e-04 | 0.33 | 1 specific |
| ACLY–ACACA | -0.03 | 0.19 | 0.25 | 1.7e-04 | 0.34 | 1 specific |
| CS–IDH3A | 0.37 | 0.40 | 0.25 | 8.6e-04 | 0.42 | 1 specific |
| IDH1–IDH2 | 0.24 | 0.19 | 0.24 | 4.3e-04 | 0.17 |  |
| SUCLG1–PDHA1 | 0.15 | 0.08 | 0.24 | 3.3e-03 | 0.30 |  |
| IDH3A–SUCLG1 | 0.15 | 0.12 | 0.24 | 9.5e-04 | 0.31 |  |
| SLC25A11–IDH3B | 0.47 | 0.46 | 0.23 | 2.0e-03 | 0.22 | 2 broad axis |
| SLC25A11–MDH1 | 0.30 | 0.37 | 0.23 | 1.7e-02 | 0.28 | 2 broad axis |
| CS–ACO1 | -0.06 | -0.14 | 0.23 | 3.3e-03 | 0.26 |  |
| MDH1–GLUD1 | 0.31 | 0.26 | 0.23 | 2.6e-03 | 0.19 | 2 broad axis |
| SLC13A5–GLUD1 | 0.37 | 0.23 | 0.22 | 1.1e-03 | 0.29 | 2 broad axis |
| SLC25A11–CS | 0.35 | 0.31 | 0.22 | 8.9e-03 | 0.41 | 1 specific |
| MDH2–MDH1 | 0.26 | 0.31 | 0.22 | 7.8e-03 | 0.18 | 2 broad axis |
| SUCLG1–FH | 0.39 | 0.27 | 0.22 | 6.5e-03 | 0.23 | 2 broad axis |
| CS–MDH2 | 0.20 | 0.20 | 0.22 | 9.2e-03 | 0.27 |  |
| OGDH–PC | 0.35 | 0.36 | 0.21 | 2.4e-03 | 0.22 | 2 broad axis |
| SLC25A11–IDH3G | 0.31 | 0.41 | 0.21 | 2.4e-02 | 0.12 | 2 broad axis |
| IDH2–ACLY | -0.15 | -0.06 | 0.21 | 2.5e-03 | 0.13 |  |
| ACO2–ACACB | 0.10 | 0.17 | 0.21 | 1.6e-03 | 0.16 |  |
| SDHA–ACO1 | 0.21 | 0.19 | 0.21 | 6.7e-03 | 0.30 |  |
| CS–PDHA1 | 0.29 | 0.39 | 0.21 | 2.2e-02 | 0.47 | 1 specific |
| SUCLG1–IDH2 | -0.04 | -0.14 | -0.21 | 2.7e-03 | -0.25 |  |
| OGDH–GLUD1 | -0.48 | -0.43 | -0.21 | 2.5e-03 | -0.08 | 2 broad axis |
| IDH2–MDH1 | -0.09 | -0.14 | -0.30 | 1.9e-06 | -0.36 | 1 specific |

#### 8.2 Genome-wide partners of each panel gene and of *ACO1*

Code

```
  PART_OVERVIEW %>% arrange(match(target, PP_GENES)) %>%
    select(target, rho_with_CPS, tier1_pos, tier1_neg, tier2, max_hidden) %>%
    kable(caption = "Genome-wide partners per panel gene (tier 1 positive / negative, tier 2; max |ρ| with a hidden factor)")
```

Genome-wide partners per panel gene (tier 1 positive / negative, tier 2; max |ρ| with a hidden factor)

| target | rho\_with\_CPS | tier1\_pos | tier1\_neg | tier2 | max\_hidden |
| --- | --- | --- | --- | --- | --- |
| SLC13A5 | -0.13 | 18 | 12 | 5535 | 0.68 |
| SLC13A3 | -0.12 | 566 | 525 | 6686 | 0.76 |
| SLC25A1 | 0.00 | 67 | 20 | 5804 | 0.74 |
| SLC25A11 | -0.10 | 90 | 36 | 6133 | 0.64 |
| CS | 0.04 | 92 | 82 | 5761 | 0.74 |
| ACO2 | -0.04 | 445 | 257 | 3523 | 0.60 |
| IDH3A | -0.21 | 176 | 119 | 3617 | 0.55 |
| IDH3B | -0.21 | 84 | 47 | 5999 | 0.65 |
| IDH3G | -0.13 | 39 | 5 | 5824 | 0.71 |
| OGDH | 0.09 | 24 | 13 | 6873 | 0.78 |
| SUCLG1 | -0.05 | 466 | 328 | 3023 | 0.60 |
| SDHA | -0.03 | 83 | 47 | 1821 | 0.53 |
| FH | -0.16 | 197 | 203 | 6536 | 0.73 |
| MDH2 | -0.15 | 44 | 36 | 4453 | 0.59 |
| ACO1 | -0.40 | 199 | 178 | 3782 | 0.56 |
| IDH1 | -0.06 | 117 | 83 | 3140 | 0.69 |
| IDH2 | -0.05 | 809 | 843 | 5393 | 0.74 |
| MDH1 | -0.20 | 551 | 433 | 4474 | 0.60 |
| ACLY | 0.01 | 149 | 90 | 3853 | 0.61 |
| ACACA | 0.06 | 204 | 191 | 5076 | 0.69 |
| ACACB | 0.20 | 208 | 123 | 1532 | 0.38 |
| FASN | -0.17 | 396 | 497 | 4760 | 0.58 |
| PC | 0.19 | 333 | 123 | 6881 | 0.88 |
| PDHA1 | -0.21 | 90 | 52 | 6431 | 0.76 |
| GLUD1 | -0.20 | 348 | 404 | 7595 | 0.84 |

Code

```
  ACO1_PART <- PART_ALL %>% filter(target == "ACO1") %>% arrange(p_meta)
  ACO1_FOCUS <- c("GOT1", "MDH1", "SLC25A12", "GOT2", "FBXL5", "NCOA4", "SLC25A37", "CP", "IREB2",
                  "FTH1", "FTL", "TFRC", "NDUFS1", "LYRM2", "ANGPT1", "OXCT1", "INPP5D")
  ACO1_PART %>% filter(gene %in% ACO1_FOCUS) %>% arrange(desc(rho_meta)) %>%
    transmute(gene, unadjusted = round(rho_raw_mean, 2), `CPS + covariates` = round(rho_meta_no_pcs, 2),
              adjusted = round(rho_meta, 2), FDR = signif(fdr, 2), `donor-avg` = round(rho_donor_avg, 2),
              `same sign` = same_sign, tier) %>%
    kable(caption = "ACO1: selected partners (malate–aspartate shuttle, iron handling, strongest tier 1)")
```

ACO1: selected partners (malate–aspartate shuttle, iron handling, strongest tier 1)

| gene | unadjusted | CPS + covariates | adjusted | FDR | donor-avg | same sign | tier |
| --- | --- | --- | --- | --- | --- | --- | --- |
| NDUFS1 | 0.08 | 0.05 | 0.39 | 0.0e+00 | 0.51 | 9 | 1 specific |
| GOT1 | 0.25 | 0.22 | 0.34 | 2.6e-05 | 0.42 | 10 | 1 specific |
| LYRM2 | 0.01 | 0.02 | 0.30 | 2.1e-06 | 0.46 | 10 | 1 specific |
| FBXL5 | 0.28 | 0.19 | 0.26 | 5.5e-04 | 0.31 | 9 |  |
| MDH1 | 0.30 | 0.21 | 0.18 | 7.7e-03 | 0.24 | 10 | 2 broad axis |
| SLC25A12 | 0.28 | 0.19 | 0.16 | 2.1e-02 | 0.15 | 8 |  |
| NCOA4 | 0.04 | 0.05 | 0.15 | 3.2e-02 | 0.07 | 8 |  |
| SLC25A37 | 0.31 | 0.28 | 0.15 | 3.4e-02 | 0.18 | 9 | 2 broad axis |
| IREB2 | 0.14 | 0.14 | 0.05 | 6.0e-01 | -0.04 | 8 |  |
| FTL | 0.13 | 0.14 | 0.04 | 6.5e-01 | 0.12 | 5 |  |
| GOT2 | -0.19 | -0.23 | 0.03 | 8.4e-01 | 0.02 | 6 | 2 broad axis |
| FTH1 | 0.33 | 0.17 | 0.02 | 9.2e-01 | 0.18 | 6 |  |
| TFRC | 0.13 | -0.01 | -0.02 | 8.9e-01 | -0.08 | 7 |  |
| CP | -0.28 | -0.19 | -0.20 | 3.3e-03 | -0.06 | 10 |  |
| OXCT1 | -0.29 | -0.35 | -0.30 | 3.7e-06 | -0.39 | 9 | 1 specific |
| INPP5D | -0.53 | -0.39 | -0.33 | 1.0e-07 | -0.36 | 10 | 1 specific |
| ANGPT1 | -0.45 | -0.46 | -0.45 | 0.0e+00 | -0.46 | 10 | 1 specific |

Code

```
  PART_SETS %>% filter(target == "ACO1") %>% mutate(median_rho = round(median_rho, 3), p = signif(p, 2)) %>%
    kable(caption = "ACO1: median partial ρ of predefined gene sets (Wilcoxon against all genes)")
```

ACO1: median partial ρ of predefined gene sets (Wilcoxon against all genes)

| target | set | n | median\_rho | p |
| --- | --- | --- | --- | --- |
| ACO1 | Iron handling (IRP targets) | 18 | 0.063 | 0.01100 |
| ACO1 | Fe-S cluster assembly | 20 | 0.005 | 0.70000 |
| ACO1 | Malate-aspartate shuttle | 7 | 0.069 | 0.05700 |
| ACO1 | Glutamate-glutamine cycle | 7 | 0.056 | 0.09400 |
| ACO1 | Oxidative stress (NRF2 targets) | 12 | 0.086 | 0.02100 |
| ACO1 | Complex I | 9 | 0.132 | 0.00028 |

Code

```
  write_res(ACO1_PART, "mrS20_aco1_partners_genome_wide")
```

#### 8.2b Pathways among the genome-wide partners of *ACO1*

Over-representation analysis (ORA) of tier-1 partners of *ACO1*, positive and negative separately, against all genes tested for co-variation (the background). Gene sets: MSigDB GO biological process, Reactome and KEGG (legacy), each tested separately with Benjamini–Hochberg FDR within collection and direction; sets of 10 to 500 background genes (Table S23). A preranked gene set enrichment analysis (GSEA) of the partial ρ of all genes, on the same collections, describes shifts that do not depend on the tier-1 threshold (Table S24; Figure S5B). Redundant terms (Jaccard overlap ≥ 0.5 with a more significant term, on partner genes for ORA and leading-edge genes for GSEA) are pruned for display only. GSEA *p* values are optimistic because genes within a set co-vary; both analyses are exploratory.

Code

```
suppressPackageStartupMessages({ library(clusterProfiler); library(msigdbr) })
cat("clusterProfiler", as.character(packageVersion("clusterProfiler")),
    "| msigdbr", as.character(packageVersion("msigdbr")), "\n")
```

```
clusterProfiler 4.18.4 | msigdbr 26.1.1
```

Code

```
UNIVERSE <- unique(ACO1_PART$gene[is.finite(ACO1_PART$rho_meta)])
PARTNER_SETS <- list(
  positive = ACO1_PART %>% filter(tier %in% "1 specific", rho_meta > 0) %>% pull(gene) %>% unique(),
  negative = ACO1_PART %>% filter(tier %in% "1 specific", rho_meta < 0) %>% pull(gene) %>% unique())
cat(sprintf("Background: %d genes | tier-1 partners: %d positive, %d negative\n",
            length(UNIVERSE), length(PARTNER_SETS$positive), length(PARTNER_SETS$negative)))
```

```
Background: 17993 genes | tier-1 partners: 199 positive, 178 negative
```

Code

```
COLLECTIONS <- list(`GO BP` = c("C5", "GO:BP"), Reactome = c("C2", "CP:REACTOME"), KEGG = c("C2", "CP:KEGG_LEGACY"))
T2G <- lapply(COLLECTIONS, function(cc) {
  m <- msigdbr(species = "Homo sapiens", collection = cc[1], subcollection = cc[2])
  if (!nrow(m)) stop("No gene sets for ", cc[1], " / ", cc[2], "; check msigdbr_collections()")
  as.data.frame(distinct(m, term = gs_name, gene = gene_symbol))
})
vapply(T2G, function(t) length(unique(t$term)), integer(1))   # number of sets per collection
```

```
   GO BP Reactome     KEGG 
    7538     1839      186
```

Code

```
ratio <- function(x) vapply(strsplit(x, "/"), function(v) as.numeric(v[1]) / as.numeric(v[2]), numeric(1))
clean_term <- function(x) {
  x <- sub("^(GOBP|REACTOME|KEGG)_", "", x); x <- tolower(gsub("_", " ", x))
  paste0(toupper(substr(x, 1, 1)), substring(x, 2))
}
ENR_FP <- sprintf("%d_%.6f", nrow(ACO1_PART), sum(ACO1_PART$rho_meta, na.rm = TRUE))

ENR <- cached(paste0("ENR_", ENR_FP), bind_rows(lapply(names(T2G), function(cn) bind_rows(lapply(names(PARTNER_SETS), function(dir) {
  e <- enricher(PARTNER_SETS[[dir]], universe = UNIVERSE, TERM2GENE = T2G[[cn]], pAdjustMethod = "BH",
                pvalueCutoff = 1, qvalueCutoff = 1, minGSSize = 10, maxGSSize = 500)
  if (is.null(e) || !nrow(as.data.frame(e))) return(NULL)
  as.data.frame(e) %>% transmute(collection = cn, direction = dir, ID, GeneRatio, BgRatio,
                                 fold_enrichment = ratio(GeneRatio) / ratio(BgRatio),
                                 Count, pvalue, p.adjust, geneID)
})))))

set.seed(20261122)
RANKS <- ACO1_PART %>% filter(is.finite(rho_meta), gene != "ACO1") %>% distinct(gene, .keep_all = TRUE) %>%
  arrange(desc(rho_meta)) %>% { setNames(.$rho_meta, .$gene) }
GSEA_RES <- cached(paste0("GSEA3_", ENR_FP), bind_rows(lapply(names(T2G), function(cn) {
  g <- GSEA(RANKS, TERM2GENE = T2G[[cn]], minGSSize = 10, maxGSSize = 500, pvalueCutoff = 1,
            pAdjustMethod = "BH", eps = 0, seed = TRUE, verbose = FALSE)
  as.data.frame(g) %>% transmute(collection = cn, ID, set_size = setSize, gsea_NES = NES,
                                 gsea_FDR = p.adjust, core_enrichment)
})))
GSEA_SLIM <- select(GSEA_RES, collection, ID, gsea_NES, gsea_FDR)

# Prune redundant terms: walk down by significance, keep a term only if its partner genes
# overlap < 0.5 (Jaccard) with every term already kept (within direction, across collections).
prune_terms <- function(df, max_jaccard = 0.5) {
  if (!nrow(df)) return(df)
  df <- df[order(df$p.adjust, df$pvalue), ]; sets <- strsplit(df$geneID, "/"); keep <- logical(nrow(df))
  for (i in seq_len(nrow(df))) {
    jac <- vapply(which(keep), function(j) length(intersect(sets[[i]], sets[[j]])) / length(union(sets[[i]], sets[[j]])), numeric(1))
    keep[i] <- !length(jac) || all(jac < max_jaccard)
  }
  df[keep, ]
}
ENR_SIG <- ENR %>% filter(p.adjust < 0.05) %>% group_by(direction) %>%
  group_modify(~ prune_terms(as.data.frame(.x))) %>% ungroup()
ENR_TABLE <- ENR %>% left_join(GSEA_SLIM, by = c("collection", "ID")) %>%
  mutate(term = clean_term(ID), kept_after_pruning = paste(direction, ID) %in% paste(ENR_SIG$direction, ENR_SIG$ID)) %>%
  arrange(direction, collection, p.adjust)
write_res(ENR_TABLE, "mrS22_aco1_partner_enrichment")

# Manual label fixes for the figure (lower-casing loses acronyms): add pairs as needed
TERM_LABELS <- c(`Tca cycle` = "TCA cycle", `Citrate cycle tca cycle` = "Citrate (TCA) cycle", `Rna localization` = "RNA localization")
ENR_TOP <- ENR_SIG %>% group_by(direction) %>% slice_min(p.adjust, n = 6, with_ties = FALSE) %>% ungroup() %>%
  left_join(GSEA_SLIM, by = c("collection", "ID")) %>%
  mutate(term = clean_term(ID), term = ifelse(term %in% names(TERM_LABELS), TERM_LABELS[term], term),
         tag = c(`GO BP` = "GO", Reactome = "R", KEGG = "K")[collection],
         label = sprintf("%s [%s]", term, tag))

cat("Significant terms (FDR < 0.05) before / after pruning:\n")
```

```
Significant terms (FDR < 0.05) before / after pruning:
```

Code

```
print(ENR %>% filter(p.adjust < 0.05) %>% count(direction, collection, name = "significant"))
```

```
  direction collection significant
1  positive      GO BP           1
```

Code

```
print(count(ENR_SIG, direction, name = "after_pruning"))
```

```
# A tibble: 1 × 2
  direction after_pruning
  <chr>             <int>
1 positive              1
```

Code

```
ENR_TOP %>% transmute(direction, collection, term, Count, fold = round(fold_enrichment, 2),
                      FDR = signif(p.adjust, 2), GSEA_NES = round(gsea_NES, 2), GSEA_FDR = signif(gsea_FDR, 2)) %>%
  kable(caption = "Top over-representation terms (ORA)")
```

Top over-representation terms (ORA)

| direction | collection | term | Count | fold | FDR | GSEA\_NES | GSEA\_FDR |
| --- | --- | --- | --- | --- | --- | --- | --- |
| positive | GO BP | Regulation of lipoprotein metabolic process | 4 | 23.73 | 0.031 | 1.63 | 0.26 |

Code

```
# GSEA: prune redundant terms on leading-edge genes, keep up to 6 per direction
GSEA_SIG <- GSEA_RES %>% filter(gsea_FDR < 0.05) %>%
  mutate(direction = ifelse(gsea_NES > 0, "positive", "negative"),
         geneID = core_enrichment, p.adjust = gsea_FDR, pvalue = gsea_FDR) %>%
  group_by(direction) %>% group_modify(~ prune_terms(as.data.frame(.x))) %>% ungroup()
GSEA_TOP <- GSEA_SIG %>% group_by(direction) %>% slice_min(gsea_FDR, n = 6, with_ties = FALSE) %>% ungroup() %>%
  mutate(term = clean_term(ID), term = ifelse(term %in% names(TERM_LABELS), TERM_LABELS[term], term),
         tag = c(`GO BP` = "GO", Reactome = "R", KEGG = "K")[collection],
         label = sprintf("%s [%s]", term, tag))
GSEA_TABLE <- GSEA_RES %>% mutate(term = clean_term(ID),
  kept_after_pruning = paste(collection, ID) %in% paste(GSEA_SIG$collection, GSEA_SIG$ID)) %>%
  arrange(gsea_FDR)
write_res(GSEA_TABLE, "mrS23_aco1_partner_gsea")
cat("GSEA terms FDR < 0.05 before / after pruning:\n")
```

```
GSEA terms FDR < 0.05 before / after pruning:
```

Code

```
print(GSEA_RES %>% filter(gsea_FDR < 0.05) %>% count(direction = ifelse(gsea_NES > 0, "positive", "negative")))
```

```
  direction   n
1  negative  50
2  positive 177
```

Code

```
print(count(GSEA_SIG, direction))
```

```
# A tibble: 2 × 2
  direction     n
  <chr>     <int>
1 negative     37
2 positive    112
```

Code

```
GSEA_TOP %>% transmute(direction, collection, term, set_size, NES = round(gsea_NES, 2), FDR = signif(gsea_FDR, 2)) %>%
  kable(caption = "GSEA terms shown in Figure S5B")
```

GSEA terms shown in Figure S5B

| direction | collection | term | set\_size | NES | FDR |
| --- | --- | --- | --- | --- | --- |
| negative | GO BP | Cilium movement | 191 | -1.98 | 6.9e-05 |
| negative | GO BP | Cilium organization | 393 | -1.75 | 7.9e-05 |
| negative | GO BP | Microtubule bundle formation | 97 | -2.12 | 1.7e-04 |
| negative | GO BP | Extracellular transport | 40 | -2.25 | 5.2e-04 |
| negative | GO BP | Regulation of trans synaptic signaling | 436 | -1.61 | 6.1e-04 |
| negative | GO BP | Cardiac muscle cell action potential | 68 | -2.02 | 2.7e-03 |
| positive | GO BP | Proteasome mediated ubiquitin dependent protein catabolic process | 462 | 1.92 | 0.0e+00 |
| positive | GO BP | Nucleic acid catabolic process | 352 | 1.90 | 2.6e-06 |
| positive | Reactome | Antigen processing ubiquitination proteasome degradation | 275 | 1.95 | 3.2e-06 |
| positive | GO BP | Epigenetic regulation of gene expression | 261 | 1.95 | 2.2e-05 |
| positive | GO BP | Positive regulation of catabolic process | 480 | 1.70 | 4.1e-05 |
| positive | GO BP | RNA localization | 189 | 1.96 | 6.9e-05 |

#### 8.3 Figure 4 and Figure S5

Code

```
  # ---- A: raw (lower) and adjusted (upper) triangles --------------------------
  pos <- setNames(seq_along(PP_GENES), PP_GENES)
  tri <- bind_rows(
    PAIRS %>% transmute(x = pos[gene2], y = pos[gene1], rho = rho_adjusted, mark = retained),   # upper
    PAIRS %>% transmute(x = pos[gene1], y = pos[gene2], rho = rho_unadjusted, mark = FALSE))   # lower
  grp_breaks <- GENE_GROUP %>% filter(gene %in% PP_GENES) %>% mutate(p = pos[gene]) %>%
    group_by(group) %>% summarise(lo = min(p), .groups = "drop") %>% filter(lo > 1) %>% pull(lo) - 0.5
  n <- length(PP_GENES)
  p5a <- ggplot(tri, aes(x, y, fill = rho)) + geom_tile(colour = "white", linewidth = 0.25) +
    geom_point(data = filter(tri, mark), size = 0.55, colour = INK) +
    geom_vline(xintercept = grp_breaks, linewidth = 0.25, colour = MUTED) +
    geom_hline(yintercept = grp_breaks, linewidth = 0.25, colour = MUTED) +
    annotate("segment", x = 0.5, y = 0.5, xend = n + 0.5, yend = n + 0.5, linewidth = 0.25, colour = MUTED) +
    scale_x_continuous(breaks = pos, labels = PP_GENES, expand = c(0, 0)) +
    scale_y_reverse(breaks = pos, labels = PP_GENES, expand = c(0, 0)) +
    scale_fill_gradient2(low = "#2166AC", mid = "white", high = ACCENT, midpoint = 0, limits = c(-0.6, 0.6),
                         oob = squish, name = expression("partial " * rho), breaks = c(-0.5, 0, 0.5)) +
    coord_fixed() + labs(x = NULL, y = NULL, title = "lower triangle: unadjusted    upper triangle: adjusted") + theme_ink +
    theme(axis.line = element_blank(), axis.ticks = element_blank(),
          axis.text.x = element_text(angle = 90, hjust = 1, vjust = 0.5, face = "italic", size = 5.5),
          axis.text.y = element_text(face = "italic", size = 5.5), legend.position = "bottom",
          legend.key.height = unit(4, "pt"), legend.key.width = unit(14, "pt"), legend.title = element_text(size = 7),
          legend.margin = margin(0, 0, 0, 0), plot.title = element_text(size = 6.5, colour = MUTED, hjust = 0.5))

  # ---- B: adjusted against unadjusted -----------------------------------------
  lab_pairs <- c("MDH1/SUCLG1", "ACACA/FASN", "ACLY/FASN", "FH/MDH1", "IDH2/MDH1", "ACO1/CS",
                 "ACO1/GLUD1", "FH/GLUD1", "ACLY/GLUD1", "PC/PDHA1", "GLUD1/OGDH")
  pb <- PAIRS %>% mutate(lab = paste(pmin(gene1, gene2), pmax(gene1, gene2), sep = "/"))
  pbl <- filter(pb, lab %in% lab_pairs)
  p5b <- ggplot(pb, aes(rho_unadjusted, rho_adjusted)) +
    geom_abline(linewidth = 0.25, colour = MUTED, linetype = "22") + zero_line("x") + zero_line("y") +
    geom_point(aes(colour = retained), size = 1, stroke = 0, alpha = 0.9) +
    scale_colour_manual(values = c(`FALSE` = "grey70", `TRUE` = ACCENT)) +
    coord_equal(xlim = c(-0.62, 0.62), ylim = c(-0.62, 0.62)) +
    labs(x = expression("Unadjusted " * rho), y = expression("Adjusted partial " * rho)) + theme_ink +
    theme(axis.text.x = element_text(size = 6.5), axis.text.y = element_text(size = 6.5))
  p5b <- p5b + if (has_repel) ggrepel::geom_text_repel(data = pbl, aes(label = lab), size = 2, colour = INK,
                     segment.size = 0.2, segment.colour = MUTED, min.segment.length = 0, box.padding = 0.25,
                     max.overlaps = Inf, seed = 1) else
    geom_text(data = pbl, aes(label = lab), size = 2, colour = INK, vjust = -0.6)

  # ---- C: modules (tier-1 panel pairs and the main ACO1 links) ----------------
  aco1_links <- ACO1_PART %>% filter(gene %in% c("GOT1", "MDH1", "FBXL5", "CS")) %>%
    transmute(from = "ACO1", to = gene, rho = rho_meta, tier1 = tier %in% "1 specific")
  edges <- bind_rows(PAIRS %>% filter(tier == "1 specific") %>%
                       transmute(from = gene1, to = gene2, rho = rho_adjusted, tier1 = TRUE),
                     aco1_links) %>% distinct(from, to, .keep_all = TRUE)
  # extra links to GOT1 from the oxidative module (tier-1 partners of those targets)
  got1 <- PART_ALL %>% filter(gene == "GOT1", target %in% c("MDH1", "SUCLG1", "CS"), tier %in% "1 specific") %>%
    transmute(from = target, to = "GOT1", rho = rho_meta, tier1 = TRUE)
  edges <- bind_rows(edges, got1)
  # fixed layout: oxidative/malate-shuttle module (left), lipogenic module (right), ACO1 (bottom)
  L <- tribble(~node, ~x, ~y,
    "MDH1", 0, 0, "SUCLG1", -1.1, 0.8, "FH", 0, 1.15, "IDH3G", 1.1, 0.8, "IDH2", 1.45, 0,
    "IDH3A", -1.3, -0.2, "PDHA1", 1.2, -0.9, "CS", -1.2, -1.3, "SLC25A11", -2.3, -1.65,
    "ACO2", -2.9, 0.4, "OGDH", -3.2, 1.15, "GLUD1", -3.2, -0.35,
    "ACLY", 3.0, 0.9, "ACACA", 4.1, 0.9, "FASN", 3.55, 0.05, "IDH1", 3.55, -0.8,
    "GOT1", -0.15, -1.68, "ACO1", 0.6, -2.5, "FBXL5", 1.9, -2.5)
  L <- filter(L, node %in% c(edges$from, edges$to))
  E <- edges %>% inner_join(L, by = c(from = "node")) %>% inner_join(L, by = c(to = "node"), suffix = c("", "end")) %>%
    mutate(sign = ifelse(rho > 0, "pos", "neg"))
  nodes <- L %>% mutate(panel = node %in% PP_GENES, aco1 = node == "ACO1")
  mods <- tribble(~x, ~y, ~lab,
    -1.0, 1.75, "Oxidative / malate shuttle", 3.55, 1.75, "Lipogenic (SREBP targets)", 0.6, -3.0, "ACO1 and its partners")
  p5c <- ggplot() +
    geom_segment(data = E, aes(x, y, xend = xend, yend = yend, linewidth = abs(rho), colour = sign,
                               linetype = tier1), lineend = "round") +
    geom_label(data = nodes, aes(x, y, label = node, fill = aco1, colour = aco1, fontface = ifelse(panel, "bold.italic", "italic")),
               size = 2.2, label.size = 0.2, label.r = unit(2, "pt"), label.padding = unit(1.6, "pt")) +
    geom_text(data = mods, aes(x, y, label = lab), size = 2.3, colour = MUTED, fontface = "italic") +
    scale_linewidth(range = c(0.3, 1.6), limits = c(0.15, 0.5)) +
    scale_colour_manual(values = c(pos = ACCENT, neg = "#2166AC", `FALSE` = INK, `TRUE` = "white")) +
    scale_fill_manual(values = c(`FALSE` = "white", `TRUE` = ACCENT)) +
    scale_linetype_manual(values = c(`TRUE` = "solid", `FALSE` = "22")) +
    coord_cartesian(xlim = c(-3.6, 4.7), ylim = c(-3.15, 1.95), clip = "off") + theme_void(base_size = 8) +
    theme(legend.position = "none", plot.tag = element_text(face = "bold", size = 11), plot.margin = margin(4, 4, 4, 4))

  # ---- D: ACO1 genome-wide volcano --------------------------------------------
  vd <- ACO1_PART %>% filter(is.finite(fdr)) %>%
    mutate(cls = case_when(tier %in% "1 specific" ~ "t1", tier %in% "2 broad axis" ~ "t2", TRUE ~ "ns"),
           y = -log10(pmax(fdr, 1e-20)))
  vlab <- filter(vd, gene %in% c("GOT1", "MDH1", "FBXL5", "NCOA4", "SLC25A37", "CP", "NDUFS1", "ANGPT1",
                                 "OXCT1", "INPP5D", "SLC25A12", "FTH1", "TFRC"))
  n1 <- table(factor(sign(vd$rho_meta[vd$cls == "t1"]), levels = c(-1, 1)))
  p5d <- ggplot(vd, aes(rho_meta, y)) +
    geom_hline(yintercept = -log10(0.05), linewidth = 0.25, colour = MUTED, linetype = "22") +
    geom_vline(xintercept = c(-0.2, 0.2), linewidth = 0.25, colour = MUTED, linetype = "22") +
    geom_point(data = filter(vd, cls == "ns"), colour = "grey85", size = 0.3, stroke = 0) +
    geom_point(data = filter(vd, cls == "t2"), colour = "grey60", size = 0.45, stroke = 0) +
    geom_point(data = filter(vd, cls == "t1"), colour = INK, size = 0.55, stroke = 0) +
    geom_point(data = vlab, colour = ACCENT, size = 1.1, stroke = 0) +
    annotate("text", x = c(-0.55, 0.55), y = 0.4, hjust = c(0, 1), size = 2.1, colour = INK,
             label = c(paste(n1[["-1"]], "tier 1"), paste(n1[["1"]], "tier 1"))) +
    scale_x_continuous(limits = c(-0.55, 0.55)) +
    labs(x = expression("Partial " * rho * " with " * italic(ACO1)), y = expression(-log[10] * " FDR")) + theme_ink
  p5d <- p5d + if (has_repel) ggrepel::geom_text_repel(data = vlab, aes(label = gene), size = 2, colour = INK,
                     fontface = "italic", segment.size = 0.2, segment.colour = MUTED, min.segment.length = 0,
                     box.padding = 0.3, max.overlaps = Inf, seed = 2) else
    geom_text(data = vlab, aes(label = gene), size = 2, vjust = -0.6)

save_fig((p5a | p5b) / (p5c | p5d) + plot_layout(heights = c(1.15, 1), widths = c(1.15, 1)) + plot_annotation(tag_levels = "A"), "MRfig4_donor_modules", 7.2, 7.4)
```

Figure 9: Donor-level co-variation beyond pseudoprogression. (A) Panel × panel partial Spearman rho: below the diagonal unadjusted, above the diagonal adjusted for CPS, covariates and hidden factors; dots, adjusted FDR < 0.05 and |rho| >= 0.2. (B) Adjusted against unadjusted rho for the 300 panel pairs; red, retained. (C) Panel pairs in tier 1 and the main ACO1 links; line width, |rho|; dashed, ACO1 links that are not tier 1. (D) Genome-wide partners of astrocytic ACO1.

Code

```
# ---- A: predefined gene sets x panel genes ----------------------------------------
gs <- PART_SETS %>% filter(target %in% PP_GENES) %>%
  mutate(target = factor(target, levels = PP_GENES),
         set = sub("^Malate.aspartate", "Malate\u2013aspartate", set),
         set = sub("^Fe.S ", "Fe\u2013S ", set),
         set = sub("^Glutamate.glutamine", "Glutamate\u2013glutamine", set))

ps5a <- ggplot(gs, aes(target, set, fill = median_rho)) +
  geom_tile(colour = "white", linewidth = 0.3) +
  geom_point(data = filter(gs, p < 0.05), size = 0.7, colour = INK) +
  scale_fill_gradient2(low = "#2166AC", mid = "white", high = ACCENT, midpoint = 0,
                       limits = c(-0.25, 0.25), oob = squish, name = expression("median " * rho)) +
  labs(x = NULL, y = NULL) + theme_ink +
  theme(axis.line = element_blank(), axis.ticks = element_blank(),
        axis.text.x = element_text(angle = 90, hjust = 1, vjust = 0.5, face = "italic", size = 7),
        axis.text.y = element_text(size = 7), legend.position = "right",
        legend.key.width = unit(5, "pt"), legend.title = element_text(size = 7),
        legend.text = element_text(size = 6.5))

# ---- B: GSEA, one plot per direction ------------------------------------------------
wrap <- function(x, w = 55) vapply(strwrap(x, w, simplify = FALSE), paste, character(1), collapse = "\n")
pg <- GSEA_TOP %>% mutate(label = sub("^Rna ", "RNA ", label), label = wrap(label))
x_lim <- c(-1, 1) * max(abs(pg$gsea_NES)) * 1.08
size_max <- max(pg$set_size)

gsea_panel <- function(dir, title, col, show_x_title) {
  d <- pg %>% filter(direction == dir) %>% arrange(abs(gsea_NES)) %>%
    mutate(label_f = factor(label, levels = unique(label)))
  if (!nrow(d)) return(NULL)
  ggplot(d, aes(gsea_NES, label_f)) + zero_line("x") +
    geom_segment(aes(x = 0, xend = gsea_NES, yend = label_f), linewidth = 0.35, colour = FAINT) +
    geom_point(aes(size = set_size), colour = col) +
    scale_size_area(max_size = 3.5, limits = c(0, size_max), breaks = c(100, 200, 300, 400), name = "Genes in set", guide = guide_legend(override.aes = list(colour = MUTED))) +
    scale_x_continuous(limits = x_lim) +
    labs(x = if (show_x_title) "Normalized enrichment score (rank-based, all genes)" else NULL,
         y = NULL, subtitle = title) +
    theme_ink +
    theme(axis.text.y = element_text(size = 7, lineheight = 0.85),
          plot.subtitle = element_text(size = 7.5, colour = INK, hjust = 0.5, margin = margin(0, 0, 3, 0)),
          plot.title.position = "panel",
          legend.position = "bottom", legend.key.size = unit(7, "pt"),
          legend.title = element_text(size = 7), legend.text = element_text(size = 6.5),
          legend.margin = margin(0, 0, 0, 0))
}
p_pos <- gsea_panel("positive", expression(bold("Positive co-variation with ") * bolditalic("ACO1")), ACCENT, FALSE)
p_neg <- gsea_panel("negative", expression(bold("Negative co-variation with ") * bolditalic("ACO1")), "#2166AC", TRUE)
n_pos <- sum(pg$direction == "positive"); n_neg <- sum(pg$direction == "negative")
blocks <- Filter(Negate(is.null), list(p_pos, p_neg))
ps5b <- wrap_plots(blocks, ncol = 1, heights = c(n_pos, n_neg)[c(!is.null(p_pos), !is.null(p_neg))]) +
  plot_layout(guides = "collect") & theme(legend.position = "bottom")

# ---- assemble and save ----------------------------------------------------------------
save_fig((ps5a / wrap_elements(full = ps5b) + plot_layout(heights = c(1, 1.8)) +
            plot_annotation(tag_levels = "A")) & theme(plot.tag = element_text(face = "bold", size = 11)),
         "MRfigS5_gene_sets", 7.2, 6.4)
```

Figure 10: (A) Median partial rho of predefined gene sets with each panel gene (adjusted model; a panel gene that belongs to a set is left out of it). Dots, Wilcoxon p < 0.05 against all other genes (exploratory). (B) Gene sets shifted towards positive or negative co-variation with astrocytic ACO1 in a preranked gene set enrichment analysis of the partial rho of all genes tested (up to six non-redundant terms per direction, FDR < 0.05; GO, Gene Ontology biological process; R, Reactome; K, KEGG). Point size, genes in the set. Over-representation among tier-1 partners was not significant (Table S23). p values are optimistic because genes within a set co-vary.

#### 8.4 Tables S18 to S24

Code

```
  TS17 <- PAIRS
  TS18 <- PART_OVERVIEW %>% arrange(match(target, PP_GENES))
  TS19 <- PART_ALL %>% filter(tier %in% "1 specific") %>% arrange(match(target, PP_GENES), desc(rho_meta))
  TS20 <- ACO1_PART
  TS21 <- PART_SETS %>% arrange(match(target, PP_GENES), set)
  write_res(TS18, "mrS18_partner_overview"); write_res(TS19, "mrS19_tier1_partners"); write_res(TS21, "mrS21_gene_sets")
  cat("S17:", nrow(TS17), "pairs | S18:", nrow(TS18), "genes | S19:", nrow(TS19), "tier-1 rows | S20:",
      nrow(TS20), "ACO1 partners | S21:", nrow(TS21), "set x gene rows\n")
```

```
S17: 300 pairs | S18: 25 genes | S19: 10542 tier-1 rows | S20: 17993 ACO1 partners | S21: 150 set x gene rows
```

### 9. Key numbers and archiving

The numbers below are the ones that go into the manuscript text. Tables and figures are copied to `results_multiregion/` and `figs_multiregion/` inside the project folder.

#### Supplementary tables

Every supplementary table of the manuscript is written here under its manuscript name, into `supplementary_tables/` in the project folder, so the tables cited in the paper come from this render. The comparison against the tables currently in `../manuscript_v03/supplementary_tables/` should show differences only at optimiser precision; the `note` column lists columns that are new in this version.

Code

```
# ---- Table S1: the 26-gene panel ---------------------------------------------------
TS_PANEL <- tibble::tribble(
  ~group, ~gene, ~protein, ~EC, ~compartment, ~function_in_citrate_handling,
  "Plasma-membrane transport", "SLC13A5", "Sodium-coupled citrate transporter (NaCT)", NA, "Plasma membrane", "High-affinity uptake of extracellular citrate",
  "Plasma-membrane transport", "SLC13A2", "Sodium-dependent dicarboxylate transporter 1 (NaDC1)", NA, "Plasma membrane", "Low-affinity uptake of dicarboxylates and citrate",
  "Plasma-membrane transport", "SLC13A3", "Sodium-dependent dicarboxylate transporter 3 (NaDC3)", NA, "Plasma membrane", "Uptake of dicarboxylates such as succinate and alpha-ketoglutarate",
  "Mitochondrial carriers", "SLC25A1", "Mitochondrial citrate carrier (CIC)", NA, "Inner mitochondrial membrane", "Exports citrate to the cytosol in exchange for malate",
  "Mitochondrial carriers", "SLC25A11", "2-Oxoglutarate/malate carrier (OGC)", NA, "Inner mitochondrial membrane", "Exchanges alpha-ketoglutarate for malate; malate-aspartate shuttle",
  "TCA cycle", "CS", "Citrate synthase", "2.3.3.1", "Mitochondrial matrix", "Forms citrate from acetyl-CoA and oxaloacetate",
  "TCA cycle", "ACO2", "Aconitase 2 (mitochondrial aconitase)", "4.2.1.3", "Mitochondrial matrix", "Converts citrate to isocitrate",
  "TCA cycle", "IDH3A", "NAD+-dependent isocitrate dehydrogenase, alpha subunit", "1.1.1.41", "Mitochondrial matrix", "Catalytic subunit; oxidizes isocitrate to alpha-ketoglutarate",
  "TCA cycle", "IDH3B", "NAD+-dependent isocitrate dehydrogenase, beta subunit", "1.1.1.41", "Mitochondrial matrix", "Structural subunit of IDH3",
  "TCA cycle", "IDH3G", "NAD+-dependent isocitrate dehydrogenase, gamma subunit", "1.1.1.41", "Mitochondrial matrix", "Regulatory subunit of IDH3; activated by ADP and citrate",
  "TCA cycle", "OGDH", "2-Oxoglutarate dehydrogenase, E1 subunit", "1.2.4.2", "Mitochondrial matrix", "Oxidizes alpha-ketoglutarate to succinyl-CoA",
  "TCA cycle", "SUCLG1", "Succinyl-CoA ligase, alpha subunit", "6.2.1.4; 6.2.1.5", "Mitochondrial matrix", "Converts succinyl-CoA to succinate",
  "TCA cycle", "SDHA", "Succinate dehydrogenase, flavoprotein subunit", "1.3.5.1", "Inner mitochondrial membrane (complex II)", "Oxidizes succinate to fumarate",
  "TCA cycle", "FH", "Fumarate hydratase", "4.2.1.2", "Mitochondrial matrix; cytosol", "Hydrates fumarate to malate",
  "TCA cycle", "MDH2", "Malate dehydrogenase, mitochondrial", "1.1.1.37", "Mitochondrial matrix", "Regenerates oxaloacetate for citrate synthesis",
  "Cytosolic and NADP+-dependent citrate metabolism", "ACO1", "Aconitase 1 (cytosolic aconitase); iron regulatory protein 1 (IRP1)", "4.2.1.3", "Cytosol", "Converts citrate to isocitrate; without its Fe-S cluster, regulates iron uptake and storage",
  "Cytosolic and NADP+-dependent citrate metabolism", "IDH1", "NADP+-dependent isocitrate dehydrogenase, cytosolic", "1.1.1.42", "Cytosol; peroxisome", "Oxidizes isocitrate to alpha-ketoglutarate, producing NADPH",
  "Cytosolic and NADP+-dependent citrate metabolism", "IDH2", "NADP+-dependent isocitrate dehydrogenase, mitochondrial", "1.1.1.42", "Mitochondrial matrix", "Oxidizes isocitrate to alpha-ketoglutarate, producing NADPH; reverse reaction forms citrate from alpha-ketoglutarate",
  "Cytosolic and NADP+-dependent citrate metabolism", "MDH1", "Malate dehydrogenase, cytosolic", "1.1.1.37", "Cytosol", "Reduces oxaloacetate from ATP-citrate lyase to malate; malate-aspartate shuttle",
  "Lipogenesis", "ACLY", "ATP-citrate lyase", "2.3.3.8", "Cytosol; nucleus", "Cleaves citrate into acetyl-CoA and oxaloacetate",
  "Lipogenesis", "ACACA", "Acetyl-CoA carboxylase 1", "6.4.1.2", "Cytosol", "Forms malonyl-CoA for fatty acid synthesis; allosterically activated by citrate",
  "Lipogenesis", "ACACB", "Acetyl-CoA carboxylase 2", "6.4.1.2", "Outer mitochondrial membrane", "Forms malonyl-CoA that inhibits fatty acid oxidation; activated by citrate",
  "Lipogenesis", "FASN", "Fatty acid synthase", "2.3.1.85", "Cytosol", "Synthesizes palmitate from acetyl-CoA and malonyl-CoA",
  "Anaplerotic and feeder reactions", "PC", "Pyruvate carboxylase", "6.4.1.1", "Mitochondrial matrix", "Forms oxaloacetate from pyruvate; enables net citrate synthesis",
  "Anaplerotic and feeder reactions", "PDHA1", "Pyruvate dehydrogenase E1, alpha subunit", "1.2.4.1", "Mitochondrial matrix", "Supplies acetyl-CoA for citrate synthesis",
  "Anaplerotic and feeder reactions", "GLUD1", "Glutamate dehydrogenase 1", "1.4.1.3", "Mitochondrial matrix", "Converts glutamate to alpha-ketoglutarate, replenishing the TCA cycle")
stopifnot(identical(TS_PANEL$gene, GENES))          # same genes, same order as the analysis

# ---- Table S2: cohort and nuclei by region ----------------------------------
ex1 <- expr %>% filter(gene == genes[1])          # nuclei counts before the >= 10-nuclei pseudobulk filter
TS1 <- donors %>% filter(region %in% regs, !is.na(CPS)) %>% group_by(region) %>%
  summarise(staging_rank = REGION_STAGE[region[1]], donors = n_distinct(donor_id),
            female = sum(Sex == "Female", na.rm = TRUE), APOE4_carriers = sum(APOE4 == "Y", na.rm = TRUE),
            CPS_type = first(cps_type), CPS_min = round(min(CPS), 3), CPS_median = round(median(CPS), 3),
            CPS_max = round(max(CPS), 3), .groups = "drop") %>%
  left_join(ex1 %>% filter(region != "ALL") %>% group_by(region) %>%
              summarise(nuclei = sum(n_cells), astrocyte_nuclei = sum(n_cells[Subclass == "Astrocyte"]), .groups = "drop"),
            by = "region") %>%
  left_join(pb_sub %>% group_by(region) %>% summarise(subclasses = n_distinct(Subclass), .groups = "drop"), by = "region") %>%
  arrange(match(region, REGION_ORDER))
ex_all <- filter(ex1, region == "ALL")
TS1 <- bind_rows(TS1, data.frame(region = "ALL", donors = n_distinct(donors$donor_id[!is.na(donors$CPS)]),
                                 nuclei = sum(ex_all$n_cells), astrocyte_nuclei = sum(ex_all$n_cells[ex_all$Subclass == "Astrocyte"]),
                                 subclasses = n_distinct(pb_sub$Subclass)))

# ---- Table S25: power of the within-region Spearman tests (was main Table 2) -------
md_rho_bw <- function(n, a, power = 0.8)
  uniroot(function(r) atanh(r) - (qnorm(1 - a / 2) + qnorm(power)) * sqrt((1 + r^2 / 2) / (n - 3)), c(1e-6, 0.999))$root
pw_rho <- function(n, a, rho = 0.35) pnorm(atanh(rho) * sqrt(n - 3) - qnorm(1 - a / 2))
TS_POWER <- TS1 %>% filter(region != "ALL") %>% select(region, donors) %>%
  left_join(S1 %>% filter(!is.na(p)) %>% count(region, name = "tests_m"), by = "region") %>%
  mutate(alpha_MTG_threshold = A_MTG,
         min_rho_alpha05_fisher       = md_rho(donors, 0.05),
         min_rho_alpha05_bonett_wright = vapply(donors, md_rho_bw, numeric(1), a = 0.05),
         min_rho_alpha_MTG_threshold  = md_rho(donors, A_MTG),
         min_rho_alpha05_over_m       = md_rho(donors, 0.05 / tests_m),
         power_rho035_alpha05         = pw_rho(donors, 0.05),
         power_rho035_alpha_MTG_threshold = pw_rho(donors, A_MTG)) %>%
  arrange(match(region, REGION_ORDER))

# ---- all supplementary tables under their manuscript names ------------------
SUPP <- list(
  TableS1_gene_panel                 = TS_PANEL,
  TableS2_samples_by_region          = TS1,
  TableS3_cps_assoc_region_subclass  = S1,
  TableS4_lmm_pooled_subclass        = LMM,
  TableS5_meta_analysis_descriptive  = META,
  TableS6_staging_metaregression     = GRAD,
  TableS7_cps_assoc_region_supertype = S2,
  TableS8_stratified_apoe4_sex       = STRAT %>% mutate(stratifier = recode(stratifier, sex = "Sex")) %>%
                                         select(stratifier, region, level, gene, n, rho, p),
  TableS8b_interaction_pooled_lmm    = INTER %>% select(gene, modifier, interaction_estimate = estimate, p),
  TableS9_neuropathology             = NP %>% select(region, measure, gene, n, rho, p),
  TableS10_functional_groups         = FG,
  TableS11_donor_gene_correlations   = GG,
  TableS12_nbglmm_per_region         = NB,
  TableS13_joint_nbglmm              = NBJ,
  TableS14_slc13a5pos_interaction    = POS,
  TableS15_slc13a5_specificity       = SPEC,
  TableS16_allen_gpboost_concordance = GP,
  TableS17_sensitivity_pooled_lmm    = SENS,
  # section 8: donor-level co-variation (NULL, and so skipped, when partner results are absent)
  TableS18_panel_pairs_adjusted      = if (exists("TS17")) TS17,
  TableS19_partner_overview          = if (exists("TS18")) TS18,
  TableS20_tier1_partners_panel      = if (exists("TS19")) TS19,
  TableS21_aco1_partners_genome_wide = if (exists("TS20")) TS20,
  TableS22_gene_sets_panel           = if (exists("TS21")) TS21,
  TableS23_aco1_partner_enrichment   = if (exists("ENR_TABLE")) ENR_TABLE,
  TableS24_aco1_partner_gsea         = if (exists("GSEA_TABLE")) GSEA_TABLE,
  TableS25_power_within_region       = TS_POWER)

SUPP <- SUPP[!vapply(SUPP, is.null, logical(1))]
SUPP_DIR <- file.path(PROJ, "supplementary_tables")
dir.create(SUPP_DIR, showWarnings = FALSE)
for (nm in names(SUPP)) write.csv(SUPP[[nm]], file.path(SUPP_DIR, paste0(nm, ".csv")), row.names = FALSE)

# ---- compare with the tables currently in the manuscript folder -------------
MS_DIR <- file.path(PROJ, "..", "manuscript_final", "supplementary_tables")   # 20 Oct package, old numbering
old_name <- function(nm) {                           # TableS12_x -> TableS11_x; S1 and S25 are new
  k <- as.integer(sub("^TableS(\\d+).*", "\\1", nm))
  paste0("TableS", k - 1, sub("^TableS\\d+", "", nm))
}
cmp_one <- function(nm) {
  new <- as.data.frame(SUPP[[nm]]); f <- file.path(MS_DIR, paste0(old_name(nm), ".csv"))
  if (!file.exists(f)) return(data.frame(table = nm, rows_new = nrow(new), rows_old = NA, max_abs_diff = NA, note = "not in manuscript folder"))
  old <- read.csv(f, check.names = FALSE, stringsAsFactors = FALSE)
  keys <- setdiff(intersect(names(new)[!vapply(new, is.numeric, logical(1))], names(old)), "model")
  num <- setdiff(intersect(names(new)[vapply(new, is.numeric, logical(1))], names(old)), keys)
  if (!length(keys) || !length(num)) return(data.frame(table = nm, rows_new = nrow(new), rows_old = nrow(old), max_abs_diff = NA, note = "no shared key/value columns"))
  new[keys] <- lapply(new[keys], as.character); old[keys] <- lapply(old[keys], as.character)
  m <- inner_join(new[c(keys, num)], old[c(keys, num)], by = keys, suffix = c(".new", ".old"), relationship = "many-to-many")
  d <- vapply(num, function(v) suppressWarnings(max(abs(m[[paste0(v, ".new")]] - m[[paste0(v, ".old")]]), na.rm = TRUE)), numeric(1))
  data.frame(table = nm, rows_new = nrow(new), rows_old = nrow(old), rows_matched = nrow(m),
             max_abs_diff = signif(max(d[is.finite(d)], 0), 2),
             note = paste(setdiff(names(new), names(old)), collapse = " "))
}
if (dir.exists(MS_DIR)) bind_rows(lapply(names(SUPP), cmp_one)) %>% kable(caption = "New tables against the manuscript folder (note: columns added in the new version)")
```

New tables against the manuscript folder (note: columns added in the new version)

| table | rows\_new | rows\_old | max\_abs\_diff | note | rows\_matched |
| --- | --- | --- | --- | --- | --- |
| TableS1\_gene\_panel | 26 | NA | NA | not in manuscript folder | NA |
| TableS2\_samples\_by\_region | 11 | 11 | 0.00 |  | 11 |
| TableS3\_cps\_assoc\_region\_subclass | 5941 | 5941 | 0.00 |  | 5941 |
| TableS4\_lmm\_pooled\_subclass | 650 | 650 | 0.00 |  | 650 |
| TableS5\_meta\_analysis\_descriptive | 1633 | 1633 | 0.00 |  | 1633 |
| TableS6\_staging\_metaregression | 624 | 624 | 0.00 |  | 624 |
| TableS7\_cps\_assoc\_region\_supertype | 30062 | 30062 | 0.00 |  | 30062 |
| TableS8\_stratified\_apoe4\_sex | 240 | 240 | 0.00 |  | 240 |
| TableS8b\_interaction\_pooled\_lmm | 12 | 12 | 0.00 |  | 12 |
| TableS9\_neuropathology | 120 | 120 | 0.00 |  | 120 |
| TableS10\_functional\_groups | 60 | 60 | 0.00 |  | 60 |
| TableS11\_donor\_gene\_correlations | 6760 | 6760 | 0.00 |  | 6760 |
| TableS12\_nbglmm\_per\_region | 520 | 220 | 0.41 | detection status | 220 |
| TableS13\_joint\_nbglmm | 26 | 6 | 0.21 | detection status | 6 |
| TableS14\_slc13a5pos\_interaction | 70 | 70 | 0.00 |  | 70 |
| TableS15\_slc13a5\_specificity | 11 | 11 | 0.00 |  | 11 |
| TableS16\_allen\_gpboost\_concordance | 29067 | 29067 | 0.00 |  | 29067 |
| TableS17\_sensitivity\_pooled\_lmm | 126 | 126 | 0.00 |  | 126 |
| TableS18\_panel\_pairs\_adjusted | 300 | 300 | 0.00 |  | 300 |
| TableS19\_partner\_overview | 25 | 25 | 0.00 |  | 25 |
| TableS20\_tier1\_partners\_panel | 10542 | 10542 | 0.00 |  | 10542 |
| TableS21\_aco1\_partners\_genome\_wide | 17993 | 17993 | 0.00 |  | 17993 |
| TableS22\_gene\_sets\_panel | 150 | 150 | 0.00 |  | 150 |
| TableS23\_aco1\_partner\_enrichment | 4221 | NA | NA | not in manuscript folder | NA |
| TableS24\_aco1\_partner\_gsea | 5886 | NA | NA | not in manuscript folder | NA |
| TableS25\_power\_within\_region | 10 | NA | NA | not in manuscript folder | NA |

Code

```
cat("Wrote", length(SUPP), "tables to", SUPP_DIR, "\n")
```

```
Wrote 26 tables to <project folder>/supplementary_tables
```

Code

```
key <- bind_rows(lapply(c("ACO1", "GLUD1", "MDH1", "SLC13A5", "MDH2", "SLC25A1", "ACLY", "FASN"), function(g) {
  m <- META %>% filter(Subclass == "Astrocyte", gene == g, set == "all_regions")
  l <- LMM %>% filter(Subclass == "Astrocyte", gene == g)
  gr <- GRAD %>% filter(Subclass == "Astrocyte", gene == g)
  data.frame(gene = g, pooled_rho = m$pooled_rho[1], CI = sprintf("[%.2f, %.2f]", m$lo[1], m$hi[1]), p_meta = m$p[1],
             I2 = m$I2[1], sig_regions = sprintf("%d/%d", m$n_sig_regions[1], m$k[1]),
             lmm_beta = l$beta_sd_per_cps[1], p_lmm = l$p[1], p_cps_x_region = l$p_cps_x_region[1], p_gradient = gr$p[1])
}))
write_res(key, "mr_key_numbers"); show(key)
```

| gene | pooled\_rho | CI | p\_meta | I2 | sig\_regions | lmm\_beta | p\_lmm | p\_cps\_x\_region | p\_gradient |
| --- | --- | --- | --- | --- | --- | --- | --- | --- | --- |
| ACO1 | -3.53e-01 | [-0.44, -0.26] | 0.00e+00 | 20.20 | 1/10 | -1.060 | 0.00007 | 0.034500 | 0.4120 |
| GLUD1 | -2.52e-01 | [-0.33, -0.17] | 0.00e+00 | 0.00 | 1/10 | -0.330 | 0.14200 | 0.019100 | 0.9220 |
| MDH1 | -1.98e-01 | [-0.28, -0.11] | 9.40e-06 | 0.00 | 0/10 | -0.526 | 0.06210 | 0.015600 | 0.3330 |
| SLC13A5 | -8.45e-02 | [-0.17, 0.00] | 6.39e-02 | 3.05 | 0/10 | -0.270 | 0.29500 | 0.038100 | 0.9070 |
| MDH2 | -1.32e-01 | [-0.22, -0.04] | 3.23e-03 | 0.00 | 0/10 | -0.576 | 0.02110 | 0.642000 | 0.9000 |
| SLC25A1 | -3.13e-05 | [-0.10, 0.10] | 9.99e-01 | 14.50 | 0/10 | 0.241 | 0.39100 | 0.138000 | 0.7890 |
| ACLY | -5.86e-04 | [-0.13, 0.13] | 9.93e-01 | 50.10 | 0/10 | -0.112 | 0.70000 | 0.005530 | 0.0558 |
| FASN | -1.33e-01 | [-0.22, -0.05] | 2.79e-03 | 0.00 | 0/10 | -0.625 | 0.01690 | 0.000467 | 0.3960 |

Code

```
dir.create(file.path(PROJ, "results_multiregion"), showWarnings = FALSE)
dir.create(file.path(PROJ, "figs_multiregion"), showWarnings = FALSE)
invisible(file.copy(list.files(RES_DIR, full.names = TRUE), file.path(PROJ, "results_multiregion"), overwrite = TRUE))
invisible(file.copy(list.files(FIG_DIR, full.names = TRUE), file.path(PROJ, "figs_multiregion"), overwrite = TRUE))
cat("Copied", length(list.files(RES_DIR)), "tables and", length(list.files(FIG_DIR)), "figure files to the project folder.\n")
```

```
Copied 25 tables and 20 figure files to the project folder.
```

Code

```
sessionInfo()
```

```
R version 4.5.3 (2026-03-11)
Platform: aarch64-apple-darwin20
Running under: macOS 27.2.1

Matrix products: default
BLAS:   /Library/Frameworks/R.framework/Versions/4.5-arm64/Resources/lib/libRblas.0.dylib 
LAPACK: /Library/Frameworks/R.framework/Versions/4.5-arm64/Resources/lib/libRlapack.dylib;  LAPACK version 3.12.1

locale:
[1] en_NZ.UTF-8/en_US.UTF-8/en_NZ.UTF-8/C/en_NZ.UTF-8/en_NZ.UTF-8

time zone: America/Sao_Paulo
tzcode source: internal

attached base packages:
[1] stats     graphics  grDevices utils     datasets  methods   base     

other attached packages:
 [1] msigdbr_26.1.1         clusterProfiler_4.18.4 scales_1.4.0          
 [4] patchwork_1.3.2        ggplot2_4.0.4          glmmTMB_1.1.15.2      
 [7] lmerTest_3.2-1         lme4_2.1-0             metafor_5.2-1         
[10] numDeriv_2016.8-1.1    metadat_1.6-0          Matrix_1.7-6          
[13] knitr_1.52             jsonlite_2.0.0         tidyr_1.3.2           
[16] dplyr_1.2.1           

loaded via a namespace (and not attached):
  [1] mathjaxr_2.0-0          RColorBrewer_1.1-3      tidydr_0.0.7           
  [4] magrittr_2.0.5          ggtangle_0.1.5          TH.data_1.1-5          
  [7] estimability_2.0.0      farver_2.1.2            nloptr_2.2.1           
 [10] rmarkdown_2.32          fs_2.1.0                ragg_1.5.2             
 [13] vctrs_0.7.3             memoise_2.0.1           minqa_1.2.8            
 [16] ellmer_0.5.2            ggtree_4.0.5            htmltools_0.5.9        
 [19] gridGraphics_0.5-1      htmlwidgets_1.6.4       plyr_1.8.9             
 [22] sandwich_3.1-3          httr2_1.3.0             emmeans_2.0.4          
 [25] zoo_1.9-1               cachem_1.1.0            TMB_1.9.25             
 [28] igraph_2.3.4            lifecycle_1.0.5         pkgconfig_2.0.3        
 [31] gson_0.2.2              R6_2.6.1                fastmap_1.2.0          
 [34] rbibutils_2.4.1         digest_0.6.39           aplot_0.3.2            
 [37] enrichplot_1.30.5       ggnewscale_0.5.2        AnnotationDbi_1.72.0   
 [40] S4Vectors_0.48.1        textshaping_1.1.0       RSQLite_3.53.3         
 [43] labeling_0.4.3          polyclip_1.10-7         httr_1.4.9             
 [46] mgcv_1.9-5              compiler_4.5.3          fontquiver_0.2.1       
 [49] bit64_4.8.6             withr_3.0.3             S7_1.0.0               
 [52] BiocParallel_1.44.0     DBI_1.3.0               ggforce_0.5.0          
 [55] R.utils_2.13.0          MASS_7.3-66             rappdirs_0.3.4         
 [58] tools_4.5.3             otel_0.3.0              scatterpie_0.2.6       
 [61] ape_5.8-1               R.oo_1.27.1             glue_1.8.1             
 [64] nlme_3.1-172            GOSemSim_2.36.0         grid_4.5.3             
 [67] cluster_2.1.8.3         reshape2_1.4.5          fgsea_1.36.2           
 [70] generics_0.1.4          gtable_0.3.6            R.methodsS3_1.8.2      
 [73] data.table_1.18.6.1     utf8_1.2.6              XVector_0.50.0         
 [76] BiocGenerics_0.56.0     ggrepel_0.9.8           pillar_1.11.1          
 [79] stringr_1.6.0           yulab.utils_0.2.6       splines_4.5.3          
 [82] tweenr_2.0.3            treeio_1.34.0           lattice_0.23-1         
 [85] survival_3.8-12         bit_4.6.0               tidyselect_1.2.1       
 [88] coro_1.1.0              fontLiberation_0.1.0    GO.db_3.22.0           
 [91] Biostrings_2.78.0       RTMB_2.0                fontBitstreamVera_0.1.1
 [94] reformulas_0.4.4        IRanges_2.44.0          Seqinfo_1.0.0          
 [97] stats4_4.5.3            xfun_0.62               Biobase_2.70.0         
[100] stringi_1.8.9           lazyeval_0.2.3          ggfun_0.2.2            
[103] yaml_2.3.12             boot_1.3-32             evaluate_1.0.5         
[106] codetools_0.2-20        gdtools_0.6.0           tibble_3.3.1           
[109] qvalue_2.42.0           ggplotify_0.1.4         cli_3.6.6              
[112] arrow_26.0.1.1          xtable_1.8-8            systemfonts_1.3.4      
[115] Rdpack_2.6.6            dichromat_2.0-1         Rcpp_1.1.2             
[118] coda_0.19-4.1           png_0.1-9               parallel_4.5.3         
[121] assertthat_0.2.1        blob_1.3.0              DOSE_4.4.0             
[124] tidytree_0.4.9          mvtnorm_1.4-2           ggiraph_0.9.7          
[127] purrr_1.2.2             crayon_1.5.3            rlang_1.3.0            
[130] cowplot_1.2.0           fastmatch_1.1-8         KEGGREST_1.50.0        
[133] multcomp_1.4-32
```


###### Source Code

```
---
title: "Supplementary notebook: SLC13A5 and citrate metabolism across ten SEA-AD brain regions"
subtitle: "Reproducible pipeline (Python + R): data extraction, statistics and figures"
author: "Hércules Rezende Freitas"
date: today
engine: knitr
format:
  html:
    toc: true
    toc-depth: 3
    toc-location: left
    code-fold: true
    code-summary: "Code"
    code-tools: true
    embed-resources: true
    df-print: kable
    fig-dpi: 150
    theme: cosmo
execute:
  error: true        # one failing chunk never stops the render
  warning: false
  message: false
params:
  work_dir: "~/SEAAD_multiregion_work"   # keep outside cloud-synced folders
  python: ""                             # empty = auto-detect
  regions: "all"                         # e.g. "MTG,DFC,HIP"
  run_extraction: true
  stream: false                          # true = remote read, no downloads
  max_files: 0                           # 0 = all; e.g. 3 for a quick trial
  max_passes: 8                          # supervisor passes
  max_attempts: 3                        # attempts per file
  pass_backoff_min: 2                    # wait between passes (min)
  network_wait_hours: 8                  # max wait while offline
  chunk_rows: 20000
  run_gpboost: true
  max_per_donor: 500                     # nuclei per donor in NB-GLMMs
  refresh_models: false                  # recompute cached models
  local_dir: ""                          # folder of pre-downloaded h5ad files
  partners_dir: "~/SEAAD_aco1_partners_work/results"   # output of Supplementary_File_3_panel_donor_partners.qmd (section 8)
---

::: {.callout-note collapse="false"}
## Reproducing this analysis

This notebook is the complete, executable record of the analysis. Python code (data extraction) and R code (statistics and figures) are interleaved; code is folded by default and can be expanded with **Code**. Rendering the notebook regenerates every table and figure from public data:

```bash
conda env create -f Supplementary_File_1_environment.yml        # Python 3.11, h5py, pandas, scipy, pyarrow, requests, tqdm
conda activate seaad-mr
quarto render Supplementary_File_1_SLC13A5_multiregion_supplementary.qmd
```

R ≥ 4.3 with dplyr, tidyr, ggplot2, patchwork, scales, ggrepel, metafor, lme4, lmerTest, glmmTMB, jsonlite and knitr is also required, together with clusterProfiler (Bioconductor) and msigdbr for the gene-set analyses (section 8.2b). Figures are saved as PDF with the Cairo device when available, so that Unicode characters (en dashes, Greek letters) are embedded correctly. The extraction step transfers 100 to 150 GB from the public SEA-AD bucket (`s3://sea-ad-single-cell-profiling/`) but never stores more than about 2 GB at once, and is restartable: completed donor objects are skipped on re-render, and slow model fits are cached. Parameters in the YAML header control the working folder, the regions analysed and the number of nuclei sampled per donor in the nucleus-level models.
:::


# 1. Aims and data

In the middle temporal gyrus (MTG) of the original SEA-AD release, the plasma-membrane citrate transporter SLC13A5 (NaCT) is expressed predominantly in astrocytes, is enriched in the homeostatic Astro_2 supertype, and shows stable prevalence across Alzheimer's pseudoprogression (Schuck et al., 2026, doi:10.3390/cimb48070691). Whether this holds across the cortical regions that pathology reaches at different stages, and how the downstream citrate-handling machinery behaves, has not been examined. The SEA-AD Multiregion release (Travaglini, Gabitto, Ding *et al.*, bioRxiv 2026, doi:10.64898/2026.07.01.734821) profiles ten neo- and allocortical regions: hippocampus (HIP), medial and lateral entorhinal cortex (MEC, LEC), inferior, middle and superior temporal gyri (ITG, MTG, STG), frontal insula (FI), dorsolateral prefrontal cortex (DFC, BA9), angular gyrus (AnG) and primary visual cortex (V1C). It holds about 7 million nuclei from 84 donors.

Three questions drive the analysis:

1. Does SLC13A5 remain astrocyte-specific in every region, and how do its expression and that of a 26-gene citrate-handling panel change with pseudoprogression?
2. Are pseudoprogression-associated changes uniform across regions, or do they follow canonical staging order (allocortex first, then temporal, association and finally V1C)?
3. Are the associations robust to region-native pseudoprogression scores (*Local CPS*), to covariate adjustment and to nucleus-level modelling?
4. Which panel genes co-vary across donors beyond pseudoprogression, and which genes co-vary with astrocytic *ACO1* (section 8)?

MTG, DFC and MEC were profiled in all 84 donors, including cases with severe comorbidities (Lewy body, LATE, vascular). The other seven regions were profiled in 43 donors without severe comorbidities. LEC has no quantitative neuropathology and therefore no Local CPS; there we use Global CPS, flagged in the tables.

# 2. Setup and preflight checks

This block loads packages, defines the study constants (regions, staging ranks, gene panel and functional groups) and writes the configuration read by the Python engine. Intermediate data are kept in a working folder outside cloud-synced storage, because synchronisation services may evict local copies during long runs. Final tables and figures are copied into the project folder at the end.

The preflight checks verify the Python environment, the R packages, access to the public bucket and free disk space before any long computation starts; they are the only point at which the notebook halts deliberately. On macOS the block also prevents idle sleep for the duration of the run.

```{r setup}
#| label: setup
suppressPackageStartupMessages({
  library(dplyr); library(tidyr); library(jsonlite); library(knitr)
})
invisible(suppressWarnings(Sys.setlocale("LC_CTYPE", "en_US.UTF-8")))   # accents and Greek letters in tables
### Inline `r ...` expressions are not covered by `error: true`; make them fail soft
### so a missing result prints "NA" instead of stopping the whole render.
knitr::knit_hooks$set(evaluate.inline = function(code, envir = knitr::knit_global()) {
  v <- tryCatch(withVisible(eval(xfun::parse_only(code), envir = envir)),
                error = function(e) withVisible("NA"))
  if (v$visible) knitr::knit_print(v$value, inline = TRUE, options = knitr::opts_chunk$get())
})
P <- params
PROJ <- normalizePath(getwd())                         # notebook folder (multiregion/)
WORK <- normalizePath(path.expand(P$work_dir), mustWork = FALSE)
MR_DIR  <- file.path(WORK, "mr_data")
RES_DIR <- file.path(WORK, "results")
FIG_DIR <- file.path(WORK, "figs")
LOG_DIR <- file.path(WORK, "logs")
CACHE_DIR <- file.path(WORK, "cache")
for (d in c(WORK, MR_DIR, RES_DIR, FIG_DIR, LOG_DIR, CACHE_DIR, file.path(PROJ, "engine")))
  dir.create(d, showWarnings = FALSE, recursive = TRUE)
ENGINE_PATH <- file.path(PROJ, "engine", "seaad_mr_engine.py")
CFG_PATH    <- file.path(WORK, "engine_config.json")
OLD_DATA_DIR <- normalizePath(file.path(PROJ, "..", "data"), mustWork = FALSE)

### macOS: prevent idle sleep while this R process runs (long extraction step).
if (Sys.info()[["sysname"]] == "Darwin" && nzchar(Sys.which("caffeinate")))
  system2("caffeinate", c("-dims", "-w", Sys.getpid()), wait = FALSE)

### ---- study definitions ------------------------------------------------------
REGION_FOLDERS <- c(HIP = "HIP", MEC = "MEC", LEC = "LEC", ITG = "ITG", MTG = "MTG",
                    STG = "STG", FI = "FI", PFC = "DFC", AnG = "AnG", V1C = "V1C")
REGION_ORDER <- c("HIP", "MEC", "LEC", "ITG", "MTG", "STG", "FI", "DFC", "AnG", "V1C")
REGION_STAGE <- c(HIP = 1, MEC = 1, LEC = 1, ITG = 2, MTG = 2, STG = 2,
                  FI = 3, DFC = 3, AnG = 3, V1C = 4)
ALLOCORTEX <- c("HIP", "MEC", "LEC")
FUNC_GROUPS <- list(
  "Plasma-membrane transport" = c("SLC13A5", "SLC13A2", "SLC13A3"),
  "Mitochondrial carriers"    = c("SLC25A1", "SLC25A11"),
  "TCA cycle"                 = c("CS", "ACO2", "IDH3A", "IDH3B", "IDH3G", "OGDH",
                                  "SUCLG1", "SDHA", "FH", "MDH2"),
  "Cytosolic citrate metab."  = c("ACO1", "IDH1", "IDH2", "MDH1"),
  "Lipogenesis"               = c("ACLY", "ACACA", "ACACB", "FASN"),
  "Anaplerosis/feeders"       = c("PC", "PDHA1", "GLUD1"))
GENES <- unlist(FUNC_GROUPS, use.names = FALSE)
GENE_GROUP <- data.frame(gene = GENES, group = rep(names(FUNC_GROUPS), lengths(FUNC_GROUPS)))
FOCUS <- GENES
MIN_DETECT <- 0.01
MIN_DONORS <- 8

regions_sel <- if (P$regions == "all") REGION_ORDER else trimws(strsplit(P$regions, ",")[[1]])

### ---- configuration handed to the Python engine ------------------------------
cfg <- list(
  work_dir = WORK, tmp_dir = file.path(WORK, "tmp_downloads"),
  bucket_url = "https://sea-ad-single-cell-profiling.s3.amazonaws.com",
  release_tag = "2026-06-22",
  cps_key = "Multiregion_2026/model_outputs/continuous_pseudo-progression_score/Global_and_Local_CPS.20260105.csv",
  gpboost_prefix = "Multiregion_2026/model_outputs/gpboost_differential_expression_modeling/",
  region_folders = as.list(REGION_FOLDERS), region_order = REGION_ORDER,
  region_stage = as.list(REGION_STAGE), regions = regions_sel,
  panel = GENES, nucleus_subclasses = list("Astrocyte"),
  chunk_rows = P$chunk_rows, min_nuclei = 10, stream = isTRUE(P$stream),
  max_files = P$max_files, max_attempts = P$max_attempts,
  network_wait_hours = P$network_wait_hours,
  local_dir = if (nzchar(P$local_dir)) normalizePath(path.expand(P$local_dir)) else "")
write_json(cfg, CFG_PATH, auto_unbox = TRUE, pretty = TRUE)

### ---- helpers ----------------------------------------------------------------
read_tab <- function(name) {
  pq <- file.path(MR_DIR, paste0(name, ".parquet")); cs <- file.path(MR_DIR, paste0(name, ".csv.gz"))
  if (requireNamespace("arrow", quietly = TRUE) && file.exists(pq)) as.data.frame(arrow::read_parquet(pq))
  else if (file.exists(cs)) read.csv(cs, check.names = FALSE, stringsAsFactors = FALSE)
  else stop("Missing table: ", name)
}
write_res <- function(df, name) { write.csv(df, file.path(RES_DIR, paste0(name, ".csv")), row.names = FALSE); invisible(df) }
DATA_FP <- "nodata"                        # fingerprint of the merged data; set after loading tables
cached <- function(name, expr) {           # re-renders reuse slow model fits, but only for the same data
  f <- file.path(CACHE_DIR, paste0(name, "__", DATA_FP, ".rds"))
  if (file.exists(f) && !isTRUE(P$refresh_models)) return(readRDS(f))
  val <- force(expr); saveRDS(val, f); val
}
getcol <- function(df, nm) if (nm %in% names(df)) df[[nm]] else rep(NA, nrow(df))
show <- function(df, n = 15, digits = 3) {
  df <- as.data.frame(df)
  num <- vapply(df, is.numeric, logical(1))
  df[num] <- lapply(df[num], function(x) signif(x, digits))
  kable(head(df, n))
}
fmt <- function(x, d = 2) if (length(x) == 0 || all(is.na(x))) "NA" else formatC(x, format = "f", digits = d)
fmtp <- function(x) if (length(x) == 0 || all(is.na(x))) "NA" else format.pval(x, digits = 2, eps = 1e-300)

### Spearman with Fisher-z CI (Bonett & Wright 2000 variance)
spearman_ci <- function(x, y) {
  ok <- is.finite(x) & is.finite(y); x <- x[ok]; y <- y[ok]; n <- length(x)
  if (n < MIN_DONORS || sd(x) == 0 || sd(y) == 0)
    return(data.frame(n = n, rho = NA, p = NA, lo = NA, hi = NA, z = NA, vz = NA))
  ct <- suppressWarnings(cor.test(x, y, method = "spearman", exact = FALSE))
  r <- unname(ct$estimate); z <- atanh(max(min(r, 0.9999), -0.9999)); vz <- (1 + r^2 / 2) / (n - 3)
  data.frame(n = n, rho = r, p = ct$p.value, lo = tanh(z - 1.96 * sqrt(vz)),
             hi = tanh(z + 1.96 * sqrt(vz)), z = z, vz = vz)
}
cat("Project:", PROJ, "\nWork dir:", WORK, "\nRegions:", paste(regions_sel, collapse = ", "), "\n")
```

```{r preflight}
#| label: preflight
#| error: false
### Find a Python that has the engine's dependencies.
find_python <- function() {
  cp <- Sys.getenv("CONDA_PREFIX")
  cands <- c(Sys.getenv("SEAAD_PYTHON"), P$python,
             if (nzchar(cp)) file.path(cp, "bin", "python"),
             path.expand(c("~/miniforge3/envs/seaad-mr/bin/python", "~/mambaforge/envs/seaad-mr/bin/python",
                           "~/miniconda3/envs/seaad-mr/bin/python", "~/anaconda3/envs/seaad-mr/bin/python",
                           "/opt/homebrew/Caskroom/miniforge/base/envs/seaad-mr/bin/python",
                           "/opt/miniconda3/envs/seaad-mr/bin/python")),
             Sys.which("python3"), Sys.which("python"))
  cands <- unique(cands[nzchar(cands) & file.exists(cands)])
  for (py in cands) {
    ok <- suppressWarnings(system2(py, c("-c", shQuote("import h5py, numpy, pandas, scipy, requests, pyarrow")),
                                   stdout = FALSE, stderr = FALSE))
    if (identical(ok, 0L)) return(py)
  }
  ""
}
PY <- find_python()
r_pkgs <- c("ggplot2", "patchwork", "scales", "metafor", "lme4", "lmerTest", "glmmTMB")
missing_r <- r_pkgs[!vapply(r_pkgs, requireNamespace, logical(1), quietly = TRUE)]
net_ok <- !nzchar(P$local_dir) && tryCatch({
  con <- url(paste0(cfg$bucket_url, "/Multiregion_2026/README.md")); on.exit(close(con))
  length(readLines(con, n = 1, warn = FALSE)) > 0 }, error = function(e) FALSE)
free_gb <- tryCatch(as.numeric(system2("df", c("-k", shQuote(WORK)), stdout = TRUE)[2] |>
                                 strsplit("\\s+") |> unlist() |> (\(v) v[4])()) / 1024^2, error = function(e) NA)
has_tqdm <- nzchar(PY) && identical(suppressWarnings(system2(PY, c("-c", shQuote("import tqdm")),
                                                             stdout = FALSE, stderr = FALSE)), 0L)
checks <- data.frame(
  check = c("Python with h5py/pandas/scipy/requests/pyarrow", "tqdm (progress bar)", "R packages",
            "Bucket reachable", "Free disk in work dir (GB)"),
  status = c(if (nzchar(PY)) paste("OK:", PY) else "MISSING",
             if (has_tqdm) "OK" else "not installed (plain-text bar used)",
             if (length(missing_r)) paste("MISSING:", paste(missing_r, collapse = ", ")) else "OK",
             if (nzchar(P$local_dir)) "skipped (local_dir)" else if (net_ok) "OK" else "NOT REACHABLE",
             fmt(free_gb, 1)))
kable(checks)
if (!nzchar(PY)) stop("No suitable Python. Run: conda env create -f Supplementary_File_1_environment.yml, then render again.")
if (length(missing_r)) stop("Install R packages: install.packages(c(", paste0('"', missing_r, '"', collapse = ", "), "))")
if (!nzchar(P$local_dir) && !net_ok) stop("Cannot reach the SEA-AD bucket. Check the internet connection.")
if (is.finite(free_gb) && free_gb < 3) stop("Less than 3 GB free in ", WORK)

run_engine <- function(cmd, extra = character(), log = file.path(LOG_DIR, paste0(cmd, ".log"))) {
  args <- c(shQuote(ENGINE_PATH), cmd, "--config", shQuote(CFG_PATH), extra)
  # system2() quotes the command itself; only the arguments need shQuote()
  st <- tryCatch(system2(PY, args, stdout = log, stderr = log), error = function(e) -1L)
  if (is.null(st)) st <- 0L
  as.integer(st)
}
tail_log <- function(log, n = 15) cat(tail(readLines(log, warn = FALSE), n), sep = "\n")
```

# 3. Extraction engine (Python)

The blocks in this section are not executed here: they **write** the file `engine/seaad_mr_engine.py`, which R then calls as a separate process. All code therefore lives in this notebook (single source), while the heavy step runs in isolation. If Python crashes, R just logs it, waits and restarts.

Fractional reading strategy. For each region the bucket holds one `.h5ad` per donor (20 to 500 MB). The engine downloads one file while processing the previous one, reads the matrix in slices of `chunk_rows` nuclei with `h5py`, keeps only the 26 panel columns, writes aggregates of a few kB and deletes the download. Disk use never exceeds about 1 GB.

## 3.1 Header, config, logging and progress bar

The progress bar is measured in bytes, not files, because processing time scales with size; the ETA is therefore realistic. It writes straight to the terminal (`/dev/tty`) when there is one, so it shows up even during `quarto render`. Without a terminal (e.g. in RStudio), progress goes to the log and to `progress.txt`.

```{cat}
#| label: engine-header
#| engine.opts: !expr list(file = ENGINE_PATH, lang = "python")
#!/usr/bin/env python3
# =============================================================================
### seaad_mr_engine.py
### GENERATED from the supplementary Quarto notebook. Edit the notebook, not this file.
#
### Subcommands: inventory | inspect | extract | merge | gpboost | status
# =============================================================================
import argparse
import json
import re
import shutil
import sys
import time
import traceback
import xml.etree.ElementTree as ET
from concurrent.futures import ThreadPoolExecutor
from datetime import datetime, timedelta
from pathlib import Path
from urllib.parse import quote, unquote, urlparse

import h5py
import numpy as np
import pandas as pd
import requests
import scipy.sparse as sp
from requests.adapters import HTTPAdapter
from urllib3.util.retry import Retry

CFG: dict = {}
WORK = PER_FILE = TMP = MR = LOGS = None


def load_config(path):
    """Read the JSON written by the notebook's setup chunk and set global paths."""
    global CFG, WORK, PER_FILE, TMP, MR, LOGS
    CFG = json.loads(Path(path).read_text())
    WORK = Path(CFG["work_dir"]).expanduser()
    PER_FILE = WORK / "per_file"          # one small set of outputs per donor object
    TMP = Path(CFG["tmp_dir"]).expanduser()
    MR = WORK / "mr_data"                 # merged analysis tables
    LOGS = WORK / "logs"
    for d in (WORK, PER_FILE, TMP, MR, LOGS):
        d.mkdir(parents=True, exist_ok=True)


def log(msg):
    """Timestamped line to stdout (the notebook redirects stdout to a log file)."""
    print(f"[{datetime.now():%Y-%m-%d %H:%M:%S}] {msg}", flush=True)


def atomic_write(path: Path, text: str):
    """Write via a temporary file so an interruption never leaves a half file."""
    tmp = path.with_suffix(path.suffix + ".tmp")
    tmp.write_text(text)
    tmp.replace(path)


### ---- progress bar -----------------------------------------------------------
def term_stream():
    """Return (stream, is_terminal). Prefer the controlling terminal so the bar
    is visible even when stdout/stderr are redirected by quarto/knitr."""
    try:
        return open("/dev/tty", "w"), True
    except OSError:
        return sys.stderr, sys.stderr.isatty()


class SimpleBar:
    """Fallback when tqdm is not installed."""

    def __init__(self, total, desc, stream, is_tty):
        self.total, self.desc, self.s, self.tty = max(total, 1), desc, stream, is_tty
        self.n, self.t0, self.last, self.post = 0, time.time(), -1, ""

    def update(self, k):
        self.n += k
        frac = min(self.n / self.total, 1)
        el = time.time() - self.t0
        eta = el / frac - el if frac > 0 else 0
        line = (f"{self.desc} [{'#' * int(30 * frac):<30}] {100 * frac:5.1f}%  "
                f"{self.n / 1e9:.1f}/{self.total / 1e9:.1f} GB  ETA {timedelta(seconds=int(eta))}  {self.post}")
        if self.tty:
            self.s.write("\r" + line[:150])
            self.s.flush()
        elif int(frac * 100) // 5 != self.last:            # every 5% when not a terminal
            self.last = int(frac * 100) // 5
            self.s.write(line + "\n")
            self.s.flush()

    def set_postfix_str(self, s):
        self.post = s

    def close(self):
        if self.tty:
            self.s.write("\n")
            self.s.flush()


def make_bar(total, desc, unit="B"):
    stream, is_tty = term_stream()
    try:
        from tqdm import tqdm
        return tqdm(total=total, desc=desc, unit=unit, unit_scale=True, unit_divisor=1000,
                    file=stream, dynamic_ncols=True, smoothing=0.05,
                    mininterval=1 if is_tty else 60, ascii=not is_tty)
    except ImportError:
        return SimpleBar(total, desc, stream, is_tty)
```

## 3.2 Chunked .h5ad reading

Instead of `anndata.read_h5ad` (which would load everything into memory), we read the HDF5 directly. A CSR matrix stores rows contiguously; a row slice only needs the matching stretch of `data` and `indices`, after which the 26 columns are selected. The code understands AnnData's different encodings (categoricals, nullable strings, older versions), so small format changes are tolerated. The raw-count layer is looked up by name (`UMIs`, `counts`, `raw`).

```{cat}
#| label: engine-h5ad
#| engine.opts: !expr list(file = ENGINE_PATH, lang = "python", append = TRUE)

# =============================================================================
### h5ad reading without anndata
# =============================================================================
def _norm(s):
    return re.sub(r"[\s_\-\.\(\)/]", "", str(s)).lower()


def _decode(arr):
    arr = np.asarray(arr)
    if arr.dtype.kind in ("S", "O"):
        return np.array([a.decode() if isinstance(a, (bytes, np.bytes_)) else a for a in arr], dtype=object)
    return arr


def read_array(node):
    """Any 1-D anndata element: dataset, categorical group or nullable group."""
    if isinstance(node, h5py.Dataset):
        return _decode(node[:])
    if "codes" in node and "categories" in node:
        codes = node["codes"][:]
        cats = _decode(node["categories"][:])
        out = np.empty(codes.shape[0], dtype=object)
        ok = codes >= 0
        out[ok] = cats[codes[ok]]
        out[~ok] = None
        return out
    if "values" in node:
        vals = _decode(node["values"][:]).astype(object)
        if "mask" in node:
            vals[node["mask"][:].astype(bool)] = None
        return vals
    raise ValueError(f"Unrecognised anndata encoding: {dict(node.attrs)}")


def obs_keys(f):
    return [k for k in f["obs"].keys() if not k.startswith("_")]


def read_obs_column(f, wanted):
    """Obs column by name (case/space-insensitive match), or None if absent."""
    keys = obs_keys(f)
    key = wanted if wanted in keys else {_norm(k): k for k in keys}.get(_norm(wanted))
    if key is None:
        return None
    item = f["obs"][key]
    if isinstance(item, h5py.Group):
        return read_array(item)
    vals = _decode(item[:])
    cats_ref = item.attrs.get("categories", None)          # anndata < 0.8
    if cats_ref is not None:
        cats = _decode(f[cats_ref][:])
        out = np.empty(vals.shape[0], dtype=object)
        ok = vals >= 0
        out[ok] = cats[vals[ok]]
        out[~ok] = None
        return out
    return vals


def resolve_genes(f, panel):
    """Map panel symbols to column indices; tries var index, then string var columns."""
    var = f["var"]
    idx_key = var.attrs.get("_index", "_index")
    idx_key = idx_key.decode() if isinstance(idx_key, bytes) else idx_key
    names = read_array(var[idx_key])
    candidates = [("index", names)]
    for k in var.keys():
        if k.startswith("_") or k == idx_key:
            continue
        try:
            col = read_array(var[k])
            if col.dtype == object:
                candidates.append((k, col))
        except Exception:  # noqa: BLE001
            pass
    best = None
    for label, col in candidates:
        pos = {g: i for i, g in enumerate(col)}
        hit = [g for g in panel if g in pos]
        if best is None or len(hit) > len(best[2]):
            best = (label, pos, hit)
    label, pos, hit = best
    return hit, np.array([pos[g] for g in hit], dtype=np.int64), [g for g in panel if g not in pos], label, len(names)


class Matrix:
    """Chunked access to an anndata matrix stored as CSR, CSC or dense."""

    def __init__(self, node):
        self.node = node
        self._indptr = None
        if isinstance(node, h5py.Dataset):
            self.fmt, self.shape = "dense", tuple(node.shape)
        else:
            enc = node.attrs.get("encoding-type", node.attrs.get("h5sparse_format", ""))
            enc = enc.decode() if isinstance(enc, bytes) else str(enc)
            self.fmt = "csc" if "csc" in enc else "csr"
            self.shape = tuple(int(x) for x in node.attrs.get("shape", node.attrs.get("h5sparse_shape")))

    @property
    def indptr(self):
        if self._indptr is None:
            self._indptr = self.node["indptr"][:].astype(np.int64)
        return self._indptr

    def row_chunk(self, s, e, cols):
        """(dense[e-s, len(cols)], row sums, row nnz) for rows s..e."""
        if self.fmt == "dense":
            b = np.asarray(self.node[s:e, :], dtype=np.float64)
            return b[:, cols], b.sum(1), (b != 0).sum(1)
        ip = self.indptr
        a, b = ip[s], ip[e]
        m = sp.csr_matrix((self.node["data"][a:b], self.node["indices"][a:b], ip[s:e + 1] - a),
                          shape=(e - s, self.shape[1]))
        return m[:, cols].toarray().astype(np.float64), np.asarray(m.sum(1)).ravel(), np.diff(ip[s:e + 1])

    def csc_columns(self, cols):
        out = np.zeros((self.shape[0], len(cols)))
        ip = self.indptr
        for j, c in enumerate(cols):
            out[self.node["indices"][ip[c]:ip[c + 1]], j] = self.node["data"][ip[c]:ip[c + 1]]
        return out

    def csc_row_totals(self, step=50_000_000):
        n = self.shape[0]
        sums, nnz = np.zeros(n), np.zeros(n, dtype=np.int64)
        for a in range(0, self.indptr[-1], step):
            b = min(a + step, self.indptr[-1])
            ind = self.node["indices"][a:b]
            sums += np.bincount(ind, weights=self.node["data"][a:b], minlength=n)
            nnz += np.bincount(ind, minlength=n)
        return sums, nnz


def find_count_matrix(f):
    if "layers" in f and len(f["layers"].keys()):
        keys = list(f["layers"].keys())
        for p in ["UMIs", "counts", "raw_counts", "raw", "UMI"]:
            for k in keys:
                if k.lower() == p.lower():
                    return f"layers/{k}"
        return f"layers/{keys[0]}"
    if "raw" in f and "X" in f["raw"]:
        return "raw/X"
    return None


def describe(f, panel):
    X = Matrix(f["X"])
    lines = [f"X: {X.fmt}, shape={X.shape}"]
    cm = find_count_matrix(f)
    lines.append(f"counts: '{cm}' ({Matrix(f[cm]).fmt})" if cm else "counts: NOT FOUND")
    if "layers" in f:
        lines.append(f"layers: {list(f['layers'].keys())}")
    lines.append(f"obs columns: {obs_keys(f)}")
    hit, _, missing, label, nvar = resolve_genes(f, panel)
    lines.append(f"var: {nvar} features; panel matched via '{label}': {len(hit)}/{len(panel)}"
                 + (f"; missing {missing}" if missing else ""))
    return "\n".join(lines)
```

## 3.3 Resilient networking and inventory

These measures let the multi-hour extraction run unattended:

- every request has a connect timeout (30 s) and a read timeout (120 s), so a "frozen" download is detected and resumed;
- downloads are resumable (HTTP `Range` header): a drop halfway through a 400 MB file continues from the byte where it stopped;
- if the internet goes down, the engine waits and tests the connection every minute for up to `network_wait_hours` hours before giving up;
- transient server errors (500 to 504) are retried with growing back-off.

The inventory uses the public S3 `ListObjectsV2` API (no credentials) and records every per-donor object in `manifest.csv`.

```{cat}
#| label: engine-net
#| engine.opts: !expr list(file = ENGINE_PATH, lang = "python", append = TRUE)

# =============================================================================
### networking
# =============================================================================
NS = {"s3": "http://s3.amazonaws.com/doc/2006-03-01/"}
FNAME_RE = re.compile(r"^(?P<donor>.+?)_SEAAD_(?P<region>[A-Za-z0-9]+)_RNAseq_final-nuclei\.(?P<tag>[\d-]+)\.h5ad$")
TIMEOUT = (30, 120)                     # (connect, read) seconds


def session():
    s = requests.Session()
    retry = Retry(total=6, connect=6, read=6, backoff_factor=2,
                  status_forcelist=(429, 500, 502, 503, 504), allowed_methods=("GET", "HEAD"))
    s.mount("https://", HTTPAdapter(max_retries=retry))
    s.mount("http://", HTTPAdapter(max_retries=retry))
    return s


SESSION = None


def S():
    global SESSION
    if SESSION is None:
        SESSION = session()
    return SESSION


def wait_for_network():
    """Block until the bucket answers again, up to network_wait_hours."""
    deadline = time.time() + 3600 * float(CFG.get("network_wait_hours", 8))
    first = True
    while time.time() < deadline:
        try:
            r = requests.head(CFG["bucket_url"] + "/Multiregion_2026/README.md", timeout=(15, 30))
            if r.status_code < 500:
                if not first:
                    log("network is back")
                return True
        except requests.RequestException:
            pass
        if first:
            log("network unreachable; waiting (checking every 60 s)")
            first = False
        time.sleep(60)
    return False


def list_prefix(prefix):
    token = None
    while True:
        params = {"list-type": "2", "prefix": prefix, "max-keys": "1000"}
        if token:
            params["continuation-token"] = token
        for attempt in range(10):
            try:
                r = S().get(CFG["bucket_url"] + "/", params=params, timeout=TIMEOUT)
                r.raise_for_status()
                break
            except requests.RequestException as e:
                log(f"listing retry {attempt + 1}: {e}")
                wait_for_network()
                time.sleep(10 * (attempt + 1))
        else:
            raise RuntimeError(f"could not list {prefix}")
        root = ET.fromstring(r.content)
        for c in root.findall("s3:Contents", NS):
            yield c.find("s3:Key", NS).text, int(c.find("s3:Size", NS).text)
        if root.findtext("s3:IsTruncated", default="false", namespaces=NS) == "true":
            token = root.findtext("s3:NextContinuationToken", namespaces=NS)
        else:
            return


def is_local(url):
    return url.startswith("file://")


def download(url, size, dest, max_attempts=8):
    """Resumable download with stall detection, back-off and network waiting."""
    if is_local(url):
        return Path(unquote(urlparse(url).path))
    dest.parent.mkdir(parents=True, exist_ok=True)
    if dest.exists() and dest.stat().st_size == size:
        return dest
    part = dest.with_suffix(dest.suffix + ".part")
    for attempt in range(1, max_attempts + 1):
        try:
            need = size - (part.stat().st_size if part.exists() else 0)
            free = shutil.disk_usage(dest.parent).free
            if free < need + 1e9:
                raise OSError(f"low disk: {free / 1e9:.1f} GB free, need {need / 1e9:.1f} GB")
            have = part.stat().st_size if part.exists() else 0
            headers = {"Range": f"bytes={have}-"} if have else {}
            with S().get(url, headers=headers, stream=True, timeout=TIMEOUT) as r:
                if r.status_code == 200 and have:          # server ignored Range: restart
                    have = 0
                r.raise_for_status()
                with open(part, "ab" if have else "wb") as fh:
                    for blk in r.iter_content(chunk_size=8 << 20):
                        fh.write(blk)
            got = part.stat().st_size
            if got == size:
                part.replace(dest)
                return dest
            if got > size:
                part.unlink()
            raise IOError(f"incomplete: {got} of {size} bytes")
        except (requests.ConnectionError, requests.Timeout) as e:
            log(f"    download attempt {attempt}/{max_attempts} ({type(e).__name__}); checking network")
            if not wait_for_network():
                raise
        except Exception as e:  # noqa: BLE001
            if attempt == max_attempts:
                raise
            wait = min(600, 15 * 2 ** (attempt - 1))
            log(f"    download attempt {attempt}/{max_attempts} failed ({e}); retry in {wait}s")
            time.sleep(wait)
    raise IOError(f"download failed after {max_attempts} attempts: {url}")


# =============================================================================
### inventory
# =============================================================================
def parse_name(name):
    m = FNAME_RE.match(name)
    return (m["donor"], m["region"], m["tag"]) if m else (None, None, None)


def cmd_inventory(args):
    rows = []
    if CFG.get("local_dir"):
        for p in sorted(Path(CFG["local_dir"]).rglob("*.h5ad")):
            donor, reg, tag = parse_name(p.name)
            if donor:
                rows.append(dict(region=reg, donor_id=donor, key=str(p), url=p.resolve().as_uri(),
                                 size_bytes=p.stat().st_size))
    else:
        for folder, region in CFG["region_folders"].items():
            n = 0
            for key, size in list_prefix(f"{folder}/RNAseq/donors_objects/"):
                donor, _, tag = parse_name(key.rsplit("/", 1)[-1])
                if donor and tag == CFG["release_tag"]:
                    rows.append(dict(region=region, donor_id=donor, key=key,
                                     url=f"{CFG['bucket_url']}/{quote(key)}", size_bytes=size))
                    n += 1
            log(f"{region:4s} ({folder}/): {n} donor objects")
    man = pd.DataFrame(rows).sort_values(["region", "donor_id"])
    man.to_csv(WORK / "manifest.csv", index=False)
    log(f"manifest: {len(man)} objects, {man.donor_id.nunique()} donors, {man.size_bytes.sum() / 1e9:.1f} GB")

    cps_out = MR / "cps_global_local.csv"
    if not cps_out.exists():
        if CFG.get("local_dir") and (Path(CFG["local_dir"]) / "Global_and_Local_CPS.csv").exists():
            shutil.copy(Path(CFG["local_dir"]) / "Global_and_Local_CPS.csv", cps_out)
        else:
            r = S().get(f"{CFG['bucket_url']}/{CFG['cps_key']}", timeout=TIMEOUT)
            r.raise_for_status()
            cps_out.write_bytes(r.content)
    log("CPS table ready")
    return 0
```

## 3.4 Extracting one donor object

For each object we accumulate per donor × subclass × supertype: number of nuclei, sum of log-normalised expression (`.X`, CP10K + log1p), sum of raw UMIs, number of nuclei with UMI > 0 (detection) and sum of library size. This later rebuilds the mean log-normalised value (the paper's metric), the detection fraction and an "aggregate then normalise" pseudobulk for sensitivity analysis. For astrocytes we also keep per-nucleus counts, used in the negative-binomial mixed models.

```{cat}
#| label: engine-extract-one
#| engine.opts: !expr list(file = ENGINE_PATH, lang = "python", append = TRUE)

# =============================================================================
### extraction of one donor object
# =============================================================================
OBS_DONOR_META = ["Sex", "Age at Death", "PMI", "APOE Genotype", "Thal", "Braak", "CERAD score",
                  "Overall AD neuropathological Change", "LATE", "Highest Lewy Body Disease",
                  "Cognitive Status", "Years of education"]
OBS_NUCLEUS_META = ["Method", "library_prep"]


def extract_one(f, region, donor_from_name):
    panel = CFG["panel"]
    hit, gidx, missing, _, _ = resolve_genes(f, panel)
    order = np.argsort(gidx)
    gidx, genes = gidx[order], [hit[i] for i in order]
    Xm = Matrix(f["X"])
    n = Xm.shape[0]
    donor = read_obs_column(f, "Donor ID")
    if donor is None:
        donor = np.array([donor_from_name] * n, dtype=object)
    subclass, supertype = read_obs_column(f, "Subclass"), read_obs_column(f, "Supertype")
    if subclass is None or supertype is None:
        raise KeyError(f"obs lacks Subclass/Supertype; has {obs_keys(f)}")
    subclass = np.where(pd.isna(subclass), "NA", subclass).astype(object)
    supertype = np.where(pd.isna(supertype), "NA", supertype).astype(object)
    cpath = find_count_matrix(f)
    Cm = Matrix(f[cpath]) if cpath else None

    xl = np.zeros((n, len(genes)))
    xc = np.zeros((n, len(genes))) if Cm else None
    lib, ngen = np.zeros(n), np.zeros(n, dtype=np.int64)
    if Xm.fmt == "csc":
        xl[:] = Xm.csc_columns(gidx)
    if Cm is not None and Cm.fmt == "csc":
        xc[:] = Cm.csc_columns(gidx)
        lib[:], ngen[:] = Cm.csc_row_totals()
    step = int(CFG.get("chunk_rows", 20000))
    for s in range(0, n, step):
        e = min(s + step, n)
        if Xm.fmt != "csc":
            xl[s:e], _, xnnz = Xm.row_chunk(s, e, gidx)
            if Cm is None:
                ngen[s:e] = xnnz
        if Cm is not None and Cm.fmt != "csc":
            xc[s:e], lib[s:e], ngen[s:e] = Cm.row_chunk(s, e, gidx)

    det_src = xc if xc is not None else xl
    df = pd.DataFrame({"donor_id": donor, "Subclass": subclass, "Supertype": supertype,
                       "n_nuclei": np.ones(n), "sum_libsize": lib, "sum_ngenes": ngen.astype(float)})
    for j, g in enumerate(genes):
        df[f"lognorm_sum__{g}"] = xl[:, j]
        df[f"det_n__{g}"] = (det_src[:, j] > 0).astype(float)
        if xc is not None:
            df[f"umi_sum__{g}"] = xc[:, j]
    agg = df.groupby(["donor_id", "Subclass", "Supertype"], sort=False).sum().reset_index()
    agg.insert(0, "region", region)

    nuc = None
    keep = np.isin(subclass, CFG["nucleus_subclasses"])
    if keep.any() and xc is not None:
        nuc = pd.DataFrame({"region": region, "donor_id": donor[keep], "Subclass": subclass[keep],
                            "Supertype": supertype[keep], "total_umi": lib[keep], "n_genes": ngen[keep]})
        for col in OBS_NUCLEUS_META:
            v = read_obs_column(f, col)
            if v is not None:
                nuc[col] = v[keep]
        for j, g in enumerate(genes):
            nuc[g] = xc[keep, j].astype(np.int32)

    meta = {"donor_id": donor}
    for col in OBS_DONOR_META:
        v = read_obs_column(f, col)
        if v is not None:
            meta[col] = v
    meta = pd.DataFrame(meta).groupby("donor_id", sort=False).first().reset_index()
    meta.insert(0, "region", region)
    return agg, nuc, meta, dict(region=region, n_nuclei=int(n), genes_found=len(genes),
                                genes_missing=missing, counts_matrix=cpath, x_format=Xm.fmt)


def open_h5(url, path):
    if CFG.get("stream") and not is_local(url):
        import fsspec  # noqa: PLC0415
        fobj = fsspec.filesystem("http").open(url, mode="rb", block_size=64 << 20, cache_type="readahead")
        return h5py.File(fobj, "r"), fobj
    return h5py.File(path, "r"), None


def stem(row):
    return f"{row.region}__{row.donor_id}"


def process_row(row, path):
    t0 = time.time()
    f, fobj = open_h5(row.url, path)
    try:
        agg, nuc, meta, info = extract_one(f, row.region, row.donor_id)
    finally:
        f.close()
        if fobj is not None:
            fobj.close()
    s = stem(row)
    agg.to_parquet(PER_FILE / f"{s}.agg.parquet", index=False)
    meta.astype(str).to_parquet(PER_FILE / f"{s}.donor.parquet", index=False)
    if nuc is not None:
        nuc.to_parquet(PER_FILE / f"{s}.nuclei.parquet", index=False)
    info.update(seconds=round(time.time() - t0, 1), key=row.key)
    atomic_write(PER_FILE / f"{s}.done", json.dumps(info))     # marker written last
    return info
```

## 3.5 Extraction loop with progress bar

The loop walks the objects from smallest to largest (the first result appears within seconds). A failing file stops nothing: the failure is logged, that file's attempt counter goes up and the loop moves on. On the supervisor's next pass the file is retried, up to `max_attempts` times; after that it is listed as "given up" in the report and can be reprocessed later. The `.done` marker is written only after all of a file's outputs are saved, so an interruption never leaves a half result. Exit code 3 tells the supervisor that work remains.

```{cat}
#| label: engine-extract-loop
#| engine.opts: !expr list(file = ENGINE_PATH, lang = "python", append = TRUE)

# =============================================================================
### extraction loop
# =============================================================================
def load_manifest():
    p = WORK / "manifest.csv"
    if not p.exists():
        raise SystemExit("manifest.csv missing: run 'inventory' first")
    man = pd.read_csv(p)
    if CFG.get("regions"):
        man = man[man.region.isin(CFG["regions"])]
    return man.sort_values("size_bytes").reset_index(drop=True)


def done_stems():
    return {p.name[:-5] for p in PER_FILE.glob("*.done")}


def load_attempts():
    p = WORK / "extract_attempts.json"
    return json.loads(p.read_text()) if p.exists() else {}


def write_progress(man, attempts, current="", rate=None):
    done = done_stems()
    st = man.apply(stem, axis=1)
    is_done = st.isin(done)
    gave_up = (~is_done) & st.map(lambda s: attempts.get(s, 0) >= CFG["max_attempts"])
    gb_tot, gb_done = man.size_bytes.sum() / 1e9, man.size_bytes[is_done].sum() / 1e9
    eta = ""
    if rate and rate > 0:
        eta = str(timedelta(seconds=int((gb_tot - gb_done) * 1e9 / rate)))
    txt = (f"updated   {datetime.now():%Y-%m-%d %H:%M:%S}\n"
           f"objects   {is_done.sum()}/{len(man)} done, {gave_up.sum()} given up\n"
           f"data      {gb_done:.1f}/{gb_tot:.1f} GB ({100 * gb_done / max(gb_tot, 1e-9):.1f}%)\n"
           f"eta       {eta}\ncurrent   {current}\n")
    atomic_write(WORK / "progress.txt", txt)
    return int((~is_done & ~gave_up).sum())


def clean_tmp(keep=()):
    for p in TMP.glob("*"):
        if p.name not in keep:
            p.unlink(missing_ok=True)


def cmd_extract(args):
    man = load_manifest()
    attempts = load_attempts()
    done = done_stems()
    todo = [r for r in man.itertuples(index=False)
            if stem(r) not in done and attempts.get(stem(r), 0) < CFG["max_attempts"]]
    if CFG.get("max_files"):
        todo = todo[: int(CFG["max_files"])]
    clean_tmp()
    log(f"{len(done)} done; {len(todo)} to process now ({sum(r.size_bytes for r in todo) / 1e9:.1f} GB)")
    if not todo:
        return 0 if write_progress(man, attempts) == 0 or CFG.get("max_files") else 3

    bar = make_bar(sum(r.size_bytes for r in todo), "SEA-AD")
    t0, bytes_done, n_ok, n_fail = time.time(), 0, 0, 0
    use_dl = not CFG.get("stream")
    dest = lambda r: TMP / Path(r.key).name  # noqa: E731
    with ThreadPoolExecutor(max_workers=1) as pool:
        nxt = pool.submit(download, todo[0].url, todo[0].size_bytes, dest(todo[0])) if use_dl else None
        for i, row in enumerate(todo):
            cur = nxt
            if use_dl and i + 1 < len(todo):                    # prefetch the next object
                r2 = todo[i + 1]
                nxt = pool.submit(download, r2.url, r2.size_bytes, dest(r2))
            path = None
            try:
                path = cur.result() if cur is not None else None
                info = process_row(row, path)
                n_ok += 1
                log(f"[{i + 1}/{len(todo)}] OK   {row.region:4s} {row.donor_id:12s} {info['n_nuclei']:>7,} nuclei "
                    f"{info['genes_found']}/{len(CFG['panel'])} genes {info['seconds']:.0f}s"
                    + (f" missing={info['genes_missing']}" if info["genes_missing"] else "")
                    + ("" if info["counts_matrix"] else " NO-COUNTS"))
            except Exception as e:  # noqa: BLE001
                n_fail += 1
                attempts[stem(row)] = attempts.get(stem(row), 0) + 1
                atomic_write(WORK / "extract_attempts.json", json.dumps(attempts, indent=1))
                log(f"[{i + 1}/{len(todo)}] FAIL {row.key} (attempt {attempts[stem(row)]}): {e!r}")
                log(traceback.format_exc())
            finally:
                if path is not None and not is_local(row.url):
                    Path(path).unlink(missing_ok=True)
                bytes_done += row.size_bytes
                bar.update(row.size_bytes)
                bar.set_postfix_str(f"{row.region} {row.donor_id} ok={n_ok} fail={n_fail}")
                rate = bytes_done / max(time.time() - t0, 1)
                write_progress(man, attempts, f"{row.region} {row.donor_id}", rate)
    bar.close()
    remaining = write_progress(man, attempts)
    log(f"pass finished: ok={n_ok} fail={n_fail}; still pending={remaining}")
    if CFG.get("max_files"):
        return 0
    return 0 if remaining == 0 else 3


def cmd_inspect(args):
    man = load_manifest()
    row = man.iloc[0]
    log(f"inspecting {row.key} ({row.size_bytes / 1e6:.0f} MB)")
    path = None if CFG.get("stream") else download(row.url, row.size_bytes, TMP / Path(row.key).name)
    f, fobj = open_h5(row.url, path)
    print(describe(f, CFG["panel"]), flush=True)
    f.close()
    if path is not None and not is_local(row.url):
        Path(path).unlink(missing_ok=True)
    return 0
```

## 3.6 Merging into pseudobulk

Per-file outputs are summed and turned into means per donor × region × cell (sub)type. Pseudobulk cells built from fewer than 10 nuclei are dropped. The donor table receives the region's own Local CPS (or Global in LEC), APOE4 status and numeric Braak/Thal.

```{cat}
#| label: engine-merge
#| engine.opts: !expr list(file = ENGINE_PATH, lang = "python", append = TRUE)

# =============================================================================
### merge
# =============================================================================
def _load(pattern):
    files = sorted(PER_FILE.glob(pattern))
    return pd.concat((pd.read_parquet(p) for p in files), ignore_index=True) if files else pd.DataFrame()


def _save(df, name):
    df.to_parquet(MR / f"{name}.parquet", index=False)
    df.to_csv(MR / f"{name}.csv.gz", index=False)


def _finalize(agg, keys):
    agg = agg.groupby(keys, sort=False).sum(numeric_only=True).reset_index()
    out = agg[keys + ["n_nuclei"]].copy()
    out["mean_libsize"] = agg["sum_libsize"] / agg["n_nuclei"]
    genes = [c.split("__", 1)[1] for c in agg.columns if c.startswith("lognorm_sum__")]
    cols = {}
    lib = agg["sum_libsize"].replace(0, np.nan)
    for g in genes:
        cols[g] = agg[f"lognorm_sum__{g}"] / agg["n_nuclei"]
        cols[f"{g}__det"] = agg[f"det_n__{g}"] / agg["n_nuclei"]
        if f"umi_sum__{g}" in agg:
            cols[f"{g}__umi"] = agg[f"umi_sum__{g}"]
            cols[f"{g}__cpm"] = np.log1p(1e4 * agg[f"umi_sum__{g}"] / lib)
    return pd.concat([out, pd.DataFrame(cols)], axis=1), genes


def _stage(x, kind):
    if x is None or pd.isna(x):
        return np.nan
    s = str(x)
    if kind == "Braak":
        m = re.search(r"Braak\s+([0IVX]+)", s)
        return {"0": 0, "I": 1, "II": 2, "III": 3, "IV": 4, "V": 5, "VI": 6}.get(m.group(1), np.nan) if m else np.nan
    m = re.search(r"(\d)", s)
    return float(m.group(1)) if m else np.nan


def cmd_merge(args):
    raw = _load("*.agg.parquet")
    if raw.empty:
        log("no per-file outputs yet")
        return 1
    log(f"merging {raw.region.nunique()} regions, {raw.donor_id.nunique()} donors, {int(raw.n_nuclei.sum()):,} nuclei")
    sup, genes = _finalize(raw, ["region", "donor_id", "Subclass", "Supertype"])
    sub, _ = _finalize(raw.drop(columns="Supertype"), ["region", "donor_id", "Subclass"])

    rows = []
    for scope, d in [("region", raw), ("ALL", raw.assign(region="ALL"))]:
        g_ = d.drop(columns=["Supertype", "donor_id"]).groupby(["region", "Subclass"]).sum(numeric_only=True)
        for (reg, scl), r in g_.iterrows():
            for g in genes:
                rows.append(dict(region=reg, Subclass=scl, gene=g, n_cells=int(r["n_nuclei"]),
                                 mean_lognorm=r[f"lognorm_sum__{g}"] / r["n_nuclei"],
                                 pct_detected=100 * r[f"det_n__{g}"] / r["n_nuclei"]))
    pd.DataFrame(rows).to_csv(MR / "mr_expression_summary.csv", index=False)

    meta = _load("*.donor.parquet").replace({"None": np.nan, "nan": np.nan})
    meta = meta.groupby(["region", "donor_id"], sort=False).first().reset_index()
    cps = pd.read_csv(MR / "cps_global_local.csv").rename(columns={"Donor ID": "donor_id", "Brain Region": "region"})
    cps = cps.drop(columns=[c for c in cps.columns if c.startswith("Unnamed")])
    donors = meta.merge(cps, on=["region", "donor_id"], how="left")
    glob = cps.groupby("donor_id")[["CPS_Global", "CPS_Global_ABeta", "CPS_Global_pTau"]].first()
    for c in glob.columns:
        donors[c] = donors[c].fillna(donors.donor_id.map(glob[c]))
    donors["cps_type"] = np.where(donors["CPS_Local"].notna(), "Local", "Global")
    donors["CPS"] = donors["CPS_Local"].fillna(donors["CPS_Global"])
    gt = donors["APOE Genotype"] if "APOE Genotype" in donors else pd.Series(np.nan, index=donors.index)
    donors["APOE4"] = gt.map(lambda x: np.nan if pd.isna(x) else ("Y" if "4" in str(x) else "N"))
    for c, k in [("Braak", "Braak"), ("Thal", "Thal")]:
        donors[f"{c}_num"] = donors[c].map(lambda x: _stage(x, k)) if c in donors else np.nan
    for c in ["Age at Death", "PMI", "Years of education"]:
        if c in donors:
            donors[c] = pd.to_numeric(donors[c].astype(str).str.replace("+", "", regex=False), errors="coerce")
    donors["region_stage"] = donors.region.map(CFG["region_stage"])
    _save(donors, "mr_donor_table")

    qc = []
    for name, df in [("subclass", sub), ("supertype", sup)]:
        keep = df.n_nuclei >= CFG["min_nuclei"]
        qc.append(dict(level=name, total=len(df), removed_lt_min_nuclei=int((~keep).sum())))
        _save(df[keep].merge(donors[["region", "donor_id", "CPS", "cps_type"]], on=["region", "donor_id"], how="left"),
              f"mr_pseudobulk_{name}")
    pd.DataFrame(qc).to_csv(MR / "mr_qc_summary.csv", index=False)
    nuc = _load("*.nuclei.parquet")
    if not nuc.empty:
        _save(nuc.merge(donors[["region", "donor_id", "CPS", "cps_type"]], on=["region", "donor_id"], how="left"),
              "mr_nuclei_astrocyte")
    log("merge done")
    return 0
```

## 3.7 Allen GPBoost results

Allen published, per supertype, a nucleus-level mixed model (GPBoost): expression ~ Region × Local PS + sex + age + APOE4 + PMI + chemistry, with random intercepts for region and donor. Each file holds all genes (15 to 50 MB); we read it in blocks over the network and keep only panel rows. Each finished file is saved separately, so an interruption resumes where it stopped.

```{cat}
#| label: engine-gpboost
#| engine.opts: !expr list(file = ENGINE_PATH, lang = "python", append = TRUE)

# =============================================================================
### Allen GPBoost panel extract
# =============================================================================
def cmd_gpboost(args):
    out_dir = WORK / "gpboost_parts"
    out_dir.mkdir(exist_ok=True)
    keys = [(k, z) for k, z in list_prefix(CFG["gpboost_prefix"]) if k.endswith(".csv")]
    if args.models:
        keys = [(k, z) for k, z in keys if k[len(CFG["gpboost_prefix"]):].split("/")[0] in args.models]
    panel = set(CFG["panel"])
    todo = [(k, z) for k, z in keys if not (out_dir / (k[len(CFG["gpboost_prefix"]):].replace("/", "__"))).exists()]
    log(f"GPBoost: {len(keys)} files, {len(todo)} to stream")
    bar = make_bar(sum(z for _, z in todo), "GPBoost")
    for k, z in todo:
        rel = k[len(CFG["gpboost_prefix"]):]
        for attempt in range(1, 6):
            try:
                with S().get(f"{CFG['bucket_url']}/{quote(k)}", stream=True, timeout=TIMEOUT) as r:
                    r.raise_for_status()
                    r.raw.decode_content = True
                    hits = []
                    for chunk in pd.read_csv(r.raw, chunksize=5000, low_memory=False):
                        gcol = "gene_name" if "gene_name" in chunk else chunk.columns[0]
                        sel = chunk[chunk[gcol].isin(panel)]
                        if len(sel):
                            hits.append(sel.rename(columns={gcol: "gene"}))
                df = pd.concat(hits, ignore_index=True) if hits else pd.DataFrame(columns=["gene"])
                df.insert(0, "model", rel.split("/")[0])
                df.to_csv(out_dir / rel.replace("/", "__"), index=False)
                break
            except Exception as e:  # noqa: BLE001
                log(f"  {rel} attempt {attempt}: {e!r}")
                if isinstance(e, (requests.ConnectionError, requests.Timeout)):
                    wait_for_network()
                time.sleep(10 * attempt)
        bar.update(z)
    bar.close()

    parts = [pd.read_csv(p) for p in sorted(out_dir.glob("*.csv"))]
    parts = [p for p in parts if len(p)]
    if not parts:
        return 1
    wide = pd.concat(parts, ignore_index=True)
    wide.to_csv(MR / "allen_gpboost_panel_wide.csv", index=False)
    stat_re = re.compile(r"^(?P<region>%s)_(?P<term>.+)_(?P<stat>coef|se|p|z|p_adj)$" % "|".join(CFG["region_order"]))
    id_cols = [c for c in ["model", "gene", "Subclass", "Supertype", "fit_error"] if c in wide]
    long = []
    for c in wide.columns:
        m = stat_re.match(c)
        if m:
            t = wide[id_cols + [c]].rename(columns={c: "value"})
            t["region"], t["term"], t["stat"] = m["region"], m["term"], m["stat"]
            long.append(t)
    if long:
        lg = pd.concat(long, ignore_index=True).dropna(subset=["value"])
        lg = lg.pivot_table(index=id_cols + ["region", "term"], columns="stat", values="value",
                            aggfunc="first").reset_index()
        lg.to_csv(MR / "allen_gpboost_panel_long.csv", index=False)
        log(f"GPBoost long table: {len(lg)} rows")
    return 0
```

## 3.8 Command line

```{cat}
#| label: engine-main
#| engine.opts: !expr list(file = ENGINE_PATH, lang = "python", append = TRUE)

# =============================================================================
### command line
# =============================================================================
def main():
    ap = argparse.ArgumentParser(description="SEA-AD multiregion engine")
    ap.add_argument("command", choices=["inventory", "inspect", "extract", "merge", "gpboost", "status"])
    ap.add_argument("--config", required=True)
    ap.add_argument("--models", nargs="*", default=None)
    ap.add_argument("--reset-attempts", action="store_true")
    args = ap.parse_args()
    load_config(args.config)
    if args.reset_attempts:
        (WORK / "extract_attempts.json").unlink(missing_ok=True)
    if args.command == "status":
        print((WORK / "progress.txt").read_text() if (WORK / "progress.txt").exists() else "no progress yet")
        return 0
    return {"inventory": cmd_inventory, "inspect": cmd_inspect, "extract": cmd_extract,
            "merge": cmd_merge, "gpboost": cmd_gpboost}[args.command](args)


if __name__ == "__main__":
    try:
        sys.exit(main())
    except KeyboardInterrupt:
        log("interrupted by user")
        sys.exit(130)
```

# 4. Running the extraction

## 4.1 Inventory and structure check

The inventory lists the per-donor objects of each region. The smallest object is then opened to confirm the count-layer name, the `obs` columns and whether all 26 genes are found. If "counts: NOT FOUND" or missing genes appear, the file format has changed and the extraction should be reviewed before proceeding.

```{r inventory}
#| label: inventory
#| error: false
if (!file.exists(file.path(WORK, "manifest.csv")) || isTRUE(P$refresh_models)) {
  st <- run_engine("inventory")
  if (st != 0) { tail_log(file.path(LOG_DIR, "inventory.log")); stop("Inventory failed") }
}
man <- read.csv(file.path(WORK, "manifest.csv")) %>% filter(region %in% regions_sel)
man %>% group_by(region) %>% summarise(donor_objects = n(), GB = round(sum(size_bytes) / 1e9, 1)) %>%
  arrange(match(region, REGION_ORDER)) %>%
  bind_rows(summarise(., region = "TOTAL", donor_objects = sum(donor_objects), GB = sum(GB))) %>% kable()
```

```{r inspect}
#| label: inspect
st <- run_engine("inspect")
tail_log(file.path(LOG_DIR, "inspect.log"), 8)
```

## 4.2 Supervised extraction

The supervisor calls the engine in successive passes. Each pass processes everything still pending; if the Python process exits with an error or crashes, R logs it, waits a few minutes and starts another pass. Finished files carry a `.done` marker, so nothing is redone. The loop ends when nothing is pending or after `max_passes` passes. Each pass has its own log in `logs/extract_passNN.log`.

```{r extract}
#| label: extract
pass_log <- data.frame()
if (isTRUE(P$run_extraction)) {
  for (pass in seq_len(P$max_passes)) {
    lg <- file.path(LOG_DIR, sprintf("extract_pass%02d.log", pass))
    t0 <- Sys.time()
    message(sprintf("[%s] extraction pass %d (log: %s)", format(t0, "%H:%M"), pass, lg))
    st <- run_engine("extract", log = lg)
    pass_log <- rbind(pass_log, data.frame(pass = pass, exit_code = st,
      minutes = round(as.numeric(difftime(Sys.time(), t0, units = "mins")), 1)))
    if (st == 0) break
    if (st %in% c(2L, 126L, 127L)) {                         # engine cannot start: retrying is pointless
      tail_log(lg); warning("Extraction engine could not start (exit ", st, ")"); break
    }
    if (pass < P$max_passes) Sys.sleep(min(900, 60 * P$pass_backoff_min * pass))   # back-off before next pass
  }
}
kable(pass_log)
cat(readLines(file.path(WORK, "progress.txt"), warn = FALSE), sep = "\n")
att <- file.path(WORK, "extract_attempts.json")
if (file.exists(att)) {
  a <- unlist(fromJSON(att)); a <- a[a >= P$max_attempts]
  if (length(a)) cat("\nGiven up after", P$max_attempts, "attempts:", names(a), sep = "\n  ")
}
```

## 4.3 Merge and GPBoost

```{r merge}
#| label: merge
st <- run_engine("merge"); tail_log(file.path(LOG_DIR, "merge.log"), 4)
if (isTRUE(P$run_gpboost) && !nzchar(P$local_dir) && P$max_files == 0) {   # trials (max_files > 0) skip the ~7 GB stream
  st <- run_engine("gpboost", c("--models", "CPS_Local")); tail_log(file.path(LOG_DIR, "gpboost.log"), 3)
}
read.csv(file.path(MR_DIR, "mr_qc_summary.csv")) %>% kable()
```

# 5. Donor-pseudobulk statistics

```{r trial-note}
#| label: trial-note
#| results: asis
#| echo: false
if (P$max_files > 0) cat('::: {.callout-warning}\n## Trial run\n\nWith `max_files` > 0 only a few donors per region are processed, so no test reaches the minimum of 8 donors and the statistics sections below are empty or show NA. A trial validates download, extraction and merging only.\n:::\n')
```

```{r load-tables}
#| label: load-tables
suppressPackageStartupMessages({ library(metafor); library(lme4); library(lmerTest) })
pb_sub <- read_tab("mr_pseudobulk_subclass"); pb_sup <- read_tab("mr_pseudobulk_supertype")
donors <- read_tab("mr_donor_table")
expr <- read.csv(file.path(MR_DIR, "mr_expression_summary.csv"), check.names = FALSE)
covars <- data.frame(region = donors$region, donor_id = donors$donor_id,
                     sex = getcol(donors, "Sex"), age = getcol(donors, "Age at Death"),
                     pmi = getcol(donors, "PMI"), APOE4 = getcol(donors, "APOE4"),
                     Braak_num = getcol(donors, "Braak_num"), Thal_num = getcol(donors, "Thal_num"))
pb_sub <- left_join(pb_sub, covars, by = c("region", "donor_id")) %>% filter(!is.na(CPS))
pb_sup <- left_join(pb_sup, covars, by = c("region", "donor_id")) %>% filter(!is.na(CPS))
genes <- intersect(GENES, names(pb_sub))
regs  <- intersect(REGION_ORDER, unique(pb_sub$region))
### Cache key: changes whenever the extracted data change (e.g. trial run -> full run)
DATA_FP <- sprintf("%d_%d_%.0f", nrow(pb_sub), nrow(pb_sup), sum(pb_sub$n_nuclei))
donors %>% group_by(region) %>%
  summarise(donors = n_distinct(donor_id), with_CPS = sum(!is.na(CPS)), CPS = first(cps_type),
            APOE4_carriers = sum(APOE4 == "Y", na.rm = TRUE), .groups = "drop") %>%
  arrange(match(region, REGION_ORDER)) %>% kable()
```

## 5.1 CPS association within each region

Within each region: Spearman ρ between donor-mean expression and the region's Local CPS, Benjamini-Hochberg FDR within region; subclasses with fewer than 8 donors are skipped. Two sensitivity analyses accompany each test: (i) an "aggregate then normalise" pseudobulk (`rho_cpm`), less sensitive to low-count nuclei; (ii) a linear model adjusted for sex, age, APOE4 and PMI (`adj_beta_sd`), the same covariates Allen used. The excess of negative associations among significant ones now gets a formal binomial test, as requested in the review.

```{r assoc}
#| label: assoc
adj_lm <- function(d, g) {
  d <- d[is.finite(d[[g]]) & is.finite(d$CPS), ]
  if (nrow(d) < MIN_DONORS + 4 || sd(d[[g]]) == 0) return(c(NA, NA))
  d$y <- as.numeric(scale(d[[g]])); terms <- "CPS"
  for (v in c("sex", "age", "APOE4", "pmi"))
    if (sum(!is.na(d[[v]])) > 0.8 * nrow(d) && length(unique(na.omit(d[[v]]))) > 1) terms <- c(terms, v)
  fit <- try(lm(reformulate(terms, "y"), data = d), silent = TRUE)
  if (inherits(fit, "try-error")) return(c(NA, NA))
  co <- summary(fit)$coefficients
  if ("CPS" %in% rownames(co)) co["CPS", c("Estimate", "Pr(>|t|)")] else c(NA, NA)
}
assoc_table <- function(df, group_cols) {
  out <- df %>% group_by(across(all_of(c("region", group_cols)))) %>%
    group_modify(function(d, key) {
      if (n_distinct(d$donor_id) < MIN_DONORS) return(data.frame())
      bind_rows(lapply(genes, function(g) {
        s <- spearman_ci(d$CPS, d[[g]])
        cg <- paste0(g, "__cpm"); sc <- if (cg %in% names(d)) spearman_ci(d$CPS, d[[cg]]) else s
        slope <- if (!is.na(s$rho)) unname(coef(lm(d[[g]] ~ d$CPS))[2]) else NA
        a <- adj_lm(d, g)
        data.frame(gene = g, n_donors = s$n, spearman_rho = s$rho, p = s$p, rho_lo = s$lo, rho_hi = s$hi,
                   z = s$z, vz = s$vz, ols_slope = slope, rho_cpm = sc$rho, p_cpm = sc$p,
                   adj_beta_sd = a[1], adj_p = a[2], cps_type = d$cps_type[1])
      }))
    }) %>% ungroup()
  if (!"spearman_rho" %in% names(out)) {
    warning("No region x cell type has >= ", MIN_DONORS, " donors yet (expected in a max_files trial).")
    return(data.frame(region = character(), Subclass = character(), Supertype = character(), gene = character(),
                      n_donors = integer(), spearman_rho = numeric(), p = numeric(), rho_lo = numeric(),
                      rho_hi = numeric(), z = numeric(), vz = numeric(), ols_slope = numeric(), rho_cpm = numeric(),
                      p_cpm = numeric(), adj_beta_sd = numeric(), adj_p = numeric(), cps_type = character(),
                      FDR = numeric(), FDR_cpm = numeric(), adj_FDR = numeric())[, c("region", group_cols,
                      setdiff(c("gene", "n_donors", "spearman_rho", "p", "rho_lo", "rho_hi", "z", "vz", "ols_slope",
                      "rho_cpm", "p_cpm", "adj_beta_sd", "adj_p", "cps_type", "FDR", "FDR_cpm", "adj_FDR"), group_cols))])
  }
  out %>% filter(!is.na(spearman_rho)) %>%
    group_by(region) %>% mutate(FDR = p.adjust(p, "BH"), FDR_cpm = p.adjust(p_cpm, "BH"),
                                adj_FDR = p.adjust(adj_p, "BH")) %>% ungroup()
}
S1 <- cached("S1", assoc_table(pb_sub, "Subclass")); write_res(S1, "mrS1_cps_assoc_subclass")
sig <- filter(S1, FDR < 0.05)
bt <- binom.test(sum(sig$spearman_rho < 0), max(nrow(sig), 1), 0.5)
astro <- filter(S1, Subclass == "Astrocyte")
S1 %>% group_by(region) %>%
  summarise(tests = n(), FDR_lt_0.05 = sum(FDR < 0.05),
            pct_negative = round(100 * mean(spearman_rho[FDR < 0.05] < 0)), .groups = "drop") %>%
  arrange(match(region, REGION_ORDER)) %>% kable()
astro %>% filter(gene %in% c("SLC13A5", "MDH1", "MDH2", "SLC25A1", "ACLY", "FASN")) %>%
  transmute(region, gene, cell = sprintf("%+.2f%s", spearman_rho, ifelse(FDR < 0.05, "*", ""))) %>%
  pivot_wider(names_from = gene, values_from = cell) %>% arrange(match(region, REGION_ORDER)) %>%
  kable(caption = "Astrocytes: ρ vs CPS (* FDR < 0.05)")
```

`r nrow(S1)` tests were run; `r nrow(sig)` reached FDR < 0.05, of which `r fmt(100*mean(sig$spearman_rho<0),0)`% were negative (binomial P = `r fmtp(bt$p.value)`). Sign agreement with the alternative pseudobulk: `r fmt(100*mean(sign(S1$spearman_rho)==sign(S1$rho_cpm),na.rm=TRUE),0)`%; with the covariate-adjusted model: `r fmt(100*mean(sign(S1$spearman_rho)==sign(S1$adj_beta_sd),na.rm=TRUE),0)`%.

## 5.2 Supertype level

All 26 genes in every supertype, including the six astrocyte supertypes.

```{r supertype}
#| label: supertype
S2 <- cached("S2", assoc_table(pb_sup, c("Subclass", "Supertype"))); write_res(S2, "mrS2_cps_assoc_supertype")
S2 %>% filter(Subclass == "Astrocyte", gene %in% c("SLC13A5", "MDH1")) %>%
  transmute(region, Supertype, gene, cell = sprintf("%+.2f%s", spearman_rho, ifelse(FDR < 0.05, "*", ""))) %>%
  pivot_wider(names_from = region, values_from = cell) %>% arrange(gene, Supertype) %>%
  select(gene, Supertype, any_of(REGION_ORDER)) %>% kable()
```

## 5.3 Pooling across regions

We use two complementary approaches.

**Random-effects meta-analysis** (REML) of Fisher-z ρ, for all regions, neocortex only and allocortex only. It gives between-region heterogeneity (I², τ²). Limitation: it treats regions as independent, but the same donors appear in several regions, which makes the CI too narrow.

**Linear mixed model**, `z ~ CPS + region + (1 | donor)`, with expression standardised within each region. The donor random intercept absorbs the dependence between regions from the same donor. This is therefore the primary pooled test. The likelihood-ratio test for CPS × region says whether the slope differs between regions.

```{r pooled}
#| label: pooled
meta_one <- function(d) {
  d <- d[is.finite(d$z) & is.finite(d$vz), ]
  if (nrow(d) < 3) return(data.frame())
  m <- try(rma(yi = d$z, vi = d$vz, method = "REML"), silent = TRUE)
  if (inherits(m, "try-error")) m <- try(rma(yi = d$z, vi = d$vz, method = "DL"), silent = TRUE)
  if (inherits(m, "try-error")) return(data.frame())
  data.frame(k = m$k, pooled_rho = tanh(m$b[1]), lo = tanh(m$ci.lb), hi = tanh(m$ci.ub), p = m$pval,
             I2 = m$I2, tau2 = m$tau2, Q_p = m$QEp, n_neg = sum(d$z < 0), n_sig_regions = sum(d$FDR < 0.05))
}
meta_tab <- function(label, rg) S1 %>% filter(region %in% rg) %>% group_by(Subclass, gene) %>%
  group_modify(~ meta_one(.x)) %>% ungroup() %>% mutate(set = label)
META <- bind_rows(meta_tab("all_regions", REGION_ORDER), meta_tab("neocortex", setdiff(REGION_ORDER, ALLOCORTEX)),
                  meta_tab("allocortex", ALLOCORTEX)) %>% group_by(set) %>% mutate(FDR = p.adjust(p, "BH")) %>% ungroup()
write_res(META, "mrS3_meta_across_regions")

lmm_one <- function(d, g) {
  d <- d[is.finite(d[[g]]), ] %>% group_by(region) %>% filter(n() >= MIN_DONORS, sd(.data[[g]]) > 0) %>%
    mutate(y = as.numeric(scale(.data[[g]]))) %>% ungroup()
  if (n_distinct(d$region) < 2) return(NULL)
  f1 <- try(lmerTest::lmer(y ~ CPS + region + (1 | donor_id), data = d), silent = TRUE)
  if (inherits(f1, "try-error")) return(NULL)
  co <- summary(f1)$coefficients["CPS", ]
  m0 <- try(lme4::lmer(y ~ CPS + region + (1 | donor_id), data = d, REML = FALSE), silent = TRUE)
  m1 <- try(lme4::lmer(y ~ CPS * region + (1 | donor_id), data = d, REML = FALSE), silent = TRUE)
  p_int <- if (!inherits(m0, "try-error") && !inherits(m1, "try-error")) anova(m0, m1)$`Pr(>Chisq)`[2] else NA
  data.frame(gene = g, n_obs = nrow(d), n_donors = n_distinct(d$donor_id), n_regions = n_distinct(d$region),
             beta_sd_per_cps = co[["Estimate"]], se = co[["Std. Error"]], p = co[["Pr(>|t|)"]], p_cps_x_region = p_int)
}
LMM <- cached("LMM", pb_sub %>% group_by(Subclass) %>%
  group_modify(function(d, key) bind_rows(lapply(genes, function(g) lmm_one(d, g)))) %>% ungroup() %>%
  mutate(FDR = p.adjust(p, "BH"), FDR_interaction = p.adjust(p_cps_x_region, "BH")))
write_res(LMM, "mrS4_lmm_across_regions")
full_join(META %>% filter(Subclass == "Astrocyte", set == "all_regions") %>%
            select(gene, pooled_rho, lo, hi, p_meta = p, I2, n_sig_regions, k),
          LMM %>% filter(Subclass == "Astrocyte") %>% select(gene, beta_sd_per_cps, p_lmm = p, FDR_lmm = FDR, p_cps_x_region),
          by = "gene") %>% arrange(p_lmm) %>% show(26)
```

### Sensitivity of the pooled astrocytic models

The pooled LMM is the basis for inference, so for the astrocytic genes discussed in the paper we refit it four further ways: with the donor's Global CPS instead of the Local score; on rank-inverse-normal transformed expression (within region); adjusted for log mean library size and the Astro_2 fraction of astrocytes (both standardised within region); and leaving out each region in turn. Leaving out MTG matters because MTG data also entered the earlier single-region study. These models form Table S17.

```{r sensitivity}
#| label: sensitivity
SENS_GENES <- c("ACO1", "GLUD1", "MDH1", "MDH2", "IDH3G", "FASN", "SLC13A5", "SLC25A1", "ACLY")
astro_pb <- filter(pb_sub, Subclass == "Astrocyte")
sens_dat <- astro_pb %>%
  left_join(distinct(donors, region, donor_id, CPS_Global), by = c("region", "donor_id")) %>%
  left_join(pb_sup %>% filter(Subclass == "Astrocyte") %>% group_by(region, donor_id) %>%
              summarise(astro2_frac = sum(n_nuclei[Supertype == "Astro_2"]) / sum(n_nuclei), .groups = "drop"),
            by = c("region", "donor_id")) %>%
  group_by(region) %>%
  mutate(log_lib_z = as.numeric(scale(log(mean_libsize))), astro2_z = as.numeric(scale(astro2_frac))) %>% ungroup()
sens_fit <- function(d, g, rhs, trans = c("z", "rint")) {
  trans <- match.arg(trans)
  d <- d[is.finite(d[[g]]), ] %>% group_by(region) %>% filter(n() >= MIN_DONORS, sd(.data[[g]]) > 0) %>%
    mutate(y = if (trans == "z") as.numeric(scale(.data[[g]]))
               else qnorm((rank(.data[[g]], ties.method = "average") - 0.5) / n())) %>% ungroup()
  f <- try(lmerTest::lmer(reformulate(c(rhs, "(1 | donor_id)"), "y"), data = d), silent = TRUE)
  if (inherits(f, "try-error")) return(c(beta = NA, se = NA, p = NA))
  co <- summary(f)$coefficients[rhs[1], ]
  c(beta = co[["Estimate"]], se = co[["Std. Error"]], p = co[["Pr(>|t|)"]])
}
SENS <- cached("SENS", bind_rows(lapply(intersect(SENS_GENES, genes), function(g) {
  specs <- list(
    "primary (Local CPS)"                            = list(d = sens_dat, rhs = c("CPS", "region"), t = "z"),
    "Global CPS"                                     = list(d = sens_dat, rhs = c("CPS_Global", "region"), t = "z"),
    "rank-inverse-normal expression"                 = list(d = sens_dat, rhs = c("CPS", "region"), t = "rint"),
    "adjusted for library size and Astro_2 fraction" = list(d = sens_dat, rhs = c("CPS", "region", "log_lib_z", "astro2_z"), t = "z"))
  for (r in regs) specs[[paste("leave out", r)]] <- list(d = filter(sens_dat, region != r), rhs = c("CPS", "region"), t = "z")
  bind_rows(lapply(names(specs), function(nm) {
    s <- specs[[nm]]; v <- sens_fit(s$d, g, s$rhs, s$t)
    data.frame(gene = g, analysis = nm, beta = v[["beta"]], se = v[["se"]], p = v[["p"]])
  }))
})))
write_res(SENS, "mrS16_sensitivity_pooled_lmm")
SENS %>% filter(!grepl("^leave out", analysis)) %>%
  transmute(gene, analysis, cell = sprintf("%+.2f (P = %s)", beta, vapply(p, fmtp, ""))) %>%
  pivot_wider(names_from = analysis, values_from = cell) %>% kable()
SENS %>% filter(grepl("^leave out", analysis)) %>% group_by(gene) %>%
  summarise(beta_min = min(beta), beta_max = max(beta), p_max = max(p), .groups = "drop") %>% show(9)
```

## 5.4 Regional gradient

If the astrocytic declines (ACO1 above all) follow disease progression, they may be stronger where pathology arrives first. A meta-regression of each region's ρ on canonical staging rank (1 allocortex, 2 temporal, 3 association, 4 V1C) tests this directly. Remember that ranks 2 to 4 (apart from MTG and DFC) have 43 donors, so precision varies; the meta-regression weights by it.

```{r gradient}
#| label: gradient
GRAD <- S1 %>% mutate(stage = REGION_STAGE[region]) %>% group_by(Subclass, gene) %>%
  group_modify(function(d, key) {
    d <- d[is.finite(d$z), ]
    if (nrow(d) < 4 || length(unique(d$stage)) < 3) return(data.frame())
    m <- try(rma(yi = z, vi = vz, mods = ~ stage, data = d, method = "REML"), silent = TRUE)
    if (inherits(m, "try-error")) return(data.frame())
    data.frame(k = m$k, slope_z_per_stage = m$b[2], se = m$se[2], p = m$pval[2], R2 = m$R2,
               rho_stage = suppressWarnings(cor(d$stage, d$spearman_rho, method = "spearman")))
  }) %>% ungroup() %>% mutate(FDR = p.adjust(p, "BH"))
write_res(GRAD, "mrS5_regional_gradient")
GRAD %>% filter(Subclass == "Astrocyte") %>% arrange(p) %>% show(10)
```

## 5.5 APOE4, sex and neuropathology

We stratify by APOE4 carrier status and by sex in each region and test the CPS × APOE4 and CPS × sex interactions in a mixed model across all regions. Within a single region APOE4 carriers number about 25 at most, so per-region strata are underpowered; the pooled interaction model uses all regions and donors at once. Braak and Thal are donor-level (not regional) stages and serve as external validation of CPS.

```{r strat}
#| label: strat
focus_strat <- c("ACO1", "GLUD1", "MDH1", "SLC13A5", "MDH2", "FASN")
astro_pb <- filter(pb_sub, Subclass == "Astrocyte")
strat <- function(var) astro_pb %>% filter(!is.na(.data[[var]])) %>%
  group_by(region, level = .data[[var]]) %>%
  group_modify(function(d, k) bind_rows(lapply(focus_strat, function(g) cbind(gene = g, spearman_ci(d$CPS, d[[g]]))))) %>%
  ungroup() %>% filter(!is.na(rho)) %>% mutate(stratifier = var)
STRAT <- bind_rows(strat("APOE4"), strat("sex")); write_res(STRAT, "mrS6_stratified")
INTER <- bind_rows(lapply(focus_strat, function(g) bind_rows(lapply(c("APOE4", "sex"), function(v) {
  d <- astro_pb %>% filter(!is.na(.data[[v]]), is.finite(.data[[g]])) %>% group_by(region) %>%
    mutate(y = as.numeric(scale(.data[[g]]))) %>% ungroup()
  d$mod <- factor(d[[v]])
  if (nlevels(d$mod) < 2) return(NULL)
  f <- try(lmerTest::lmer(y ~ CPS * mod + region + (1 | donor_id), data = d), silent = TRUE)
  if (inherits(f, "try-error")) return(NULL)
  co <- summary(f)$coefficients; r <- grep("^CPS:mod", rownames(co))
  if (!length(r)) return(NULL)
  data.frame(gene = g, modifier = v, term = rownames(co)[r], estimate = co[r, "Estimate"], p = co[r, "Pr(>|t|)"])
}))))
write_res(INTER, "mrS6b_interaction_pooled"); show(INTER)
STRAT %>% filter(gene == "MDH1", stratifier == "APOE4") %>%
  transmute(region, level, cell = sprintf("%+.2f (n=%d)", rho, n)) %>%
  pivot_wider(names_from = level, values_from = cell) %>% arrange(match(region, REGION_ORDER)) %>%
  kable(caption = "MDH1 ρ by APOE4 carrier status")
NP <- bind_rows(lapply(c("Braak_num", "Thal_num"), function(v) astro_pb %>% group_by(region) %>%
  group_modify(function(d, k) bind_rows(lapply(focus_strat, function(g) cbind(gene = g, spearman_ci(d[[v]], d[[g]]))))) %>%
  ungroup() %>% mutate(measure = sub("_num", "", v))))
write_res(NP, "mrS7_neuropath")
```

## 5.6 Functional groups, gene–gene correlations and specificity

```{r fg}
#| label: fg
FG <- astro %>% inner_join(GENE_GROUP, by = "gene") %>% group_by(region, group) %>%
  summarise(n_genes = n(), mean_rho = mean(spearman_rho), se = sd(spearman_rho) / sqrt(n()),
            prop_negative = mean(spearman_rho < 0), n_sig = sum(FDR < 0.05), .groups = "drop")
write_res(FG, "mrS8_functional_groups")
FG %>% transmute(region, group, mean_rho = round(mean_rho, 2)) %>% pivot_wider(names_from = region, values_from = mean_rho) %>%
  select(group, any_of(REGION_ORDER)) %>% kable(caption = "Mean ρ per functional group (astrocytes)")
GG <- bind_rows(lapply(regs, function(reg) {
  m <- suppressWarnings(cor(filter(astro_pb, region == reg)[, genes], method = "spearman", use = "pairwise.complete.obs"))
  setNames(data.frame(reg, as.data.frame(as.table(m))), c("region", "gene1", "gene2", "rho"))
}))
write_res(GG, "mrS9_donor_gene_cor")
SPEC <- expr %>% filter(gene == "SLC13A5") %>% group_by(region) %>% arrange(desc(mean_lognorm), .by_group = TRUE) %>%
  summarise(astro_mean = mean_lognorm[Subclass == "Astrocyte"][1], astro_pct = pct_detected[Subclass == "Astrocyte"][1],
            next_subclass = Subclass[Subclass != "Astrocyte"][1], next_mean = mean_lognorm[Subclass != "Astrocyte"][1],
            fold = astro_mean / next_mean, astro_rank = which(Subclass == "Astrocyte")[1], .groups = "drop")
write_res(SPEC, "mrS10_slc13a5_specificity")
left_join(SPEC, GG %>% filter(gene1 == "SLC13A5", gene2 %in% c("ACO1", "MDH1")) %>% select(region, gene2, rho) %>%
            pivot_wider(names_from = gene2, names_prefix = "rho_SLC13A5_", values_from = rho), by = "region") %>%
  arrange(match(region, c(REGION_ORDER, "ALL"))) %>% show(12)
```

The table above checks, in each region, that SLC13A5 is highest in astrocytes (`astro_rank` = 1), and reports the donor-level correlation of SLC13A5 with ACO1 and MDH1, which indicates whether transporter and enzyme expression covary across donors.

## 5.7 External concordance

Donor-level results are compared with the Allen Institute nucleus-level GPBoost model (expression ~ Region × Local PS + covariates, random intercepts for region and donor), per supertype and region.

```{r concordance}
#| label: concordance
GP <- NULL
gp_path <- file.path(MR_DIR, "allen_gpboost_panel_long.csv")
if (file.exists(gp_path)) {
  GP <- read.csv(gp_path) %>% filter(term == "CPS_Local") %>%
    select(region, Supertype, gene, gp_coef = coef, gp_p_adj = p_adj) %>%
    inner_join(S2 %>% select(region, Subclass, Supertype, gene, spearman_rho, FDR), by = c("region", "Supertype", "gene"))
  write_res(GP, "mr_concordance_allen_gpboost")
  cat(sprintf("GPBoost vs pseudobulk: n = %d, sign agreement %.0f%%, Spearman r = %.2f\n", nrow(GP),
              100 * mean(sign(GP$gp_coef) == sign(GP$spearman_rho), na.rm = TRUE),
              cor(GP$gp_coef, GP$spearman_rho, method = "spearman", use = "complete.obs")))
} else cat("No GPBoost extract.\n")
```

# 6. Nucleus-level models (astrocytes)

We fit negative-binomial GLMMs, `count ~ CPS + offset(log total UMI) + (1 | donor)`, for all 26 panel genes in each region, for all astrocytes and Astro_2 only, plus a joint cross-region model. A gene is fitted in a region only if it is detected (≥ 1 UMI) in at least `r 100*MIN_DETECT`% of the region's astrocytic nuclei (pooled across regions for the joint model). Non-converged fits (non-positive-definite Hessian) are reported in the `status` column and excluded from the Benjamini–Hochberg FDR, which is computed across genes within each region and level. We also test whether the decline of metabolic genes differs between SLC13A5+ and SLC13A5− nuclei (CPS × SLC13A5+ interaction). Up to `r P$max_per_donor` nuclei per donor and region are sampled (fixed seed); set `max_per_donor: .inf` for all. Fits run in parallel and are cached, so later renders are fast.

```{r nbglmm}
#| label: nbglmm
suppressPackageStartupMessages(library(glmmTMB))
N_CORES       <- max(1L, min(8L, parallel::detectCores() - 2L))   # per-region fits
N_CORES_JOINT <- min(4L, N_CORES)                                  # joint fits use more memory
set.seed(20261014)
nuc <- read_tab("mr_nuclei_astrocyte") %>% filter(!is.na(CPS), total_umi > 0)
NB_GENES <- intersect(FOCUS, names(nuc))
if (length(NB_GENES) != length(FOCUS))
  warning("Genes missing from the nucleus table: ", paste(setdiff(FOCUS, NB_GENES), collapse = ", "))
### Detection = fraction of astrocytic nuclei with >= 1 UMI, on ALL nuclei (before subsampling).
### No random numbers are drawn here, so the subsample below is identical to earlier renders.
DET <- nuc %>% group_by(region) %>%
  summarise(across(all_of(NB_GENES), ~ mean(.x > 0)), .groups = "drop") %>%
  pivot_longer(-region, names_to = "gene", values_to = "detection")
DET_ALL <- nuc %>% summarise(across(all_of(NB_GENES), ~ mean(.x > 0))) %>%
  pivot_longer(everything(), names_to = "gene", values_to = "detection")
if (is.finite(P$max_per_donor)) nuc <- nuc %>% group_by(region, donor_id) %>% slice_sample(n = P$max_per_donor) %>% ungroup()
nuc$log_lib <- log(nuc$total_umi)
nuc$slc_pos <- factor(ifelse(nuc$SLC13A5 > 0, "pos", "neg"), levels = c("neg", "pos"))
cat(sprintf("Astrocyte nuclei used: %s | cores: %d (joint %d)\n", format(nrow(nuc), big.mark = ","), N_CORES, N_CORES_JOINT))

fit_nb <- function(d, g, form) {
  d$count <- d[[g]]
  if (sum(d$count > 0) < 30) return(NULL)
  f <- tryCatch(suppressWarnings(glmmTMB(form, data = d, family = nbinom2,
                                         control = glmmTMBControl(parallel = 1))),   # 1 thread per fit
                error = function(e) NULL)
  if (is.null(f)) return(NULL)
  co <- tryCatch(summary(f)$coefficients$cond, error = function(e) NULL)
  if (is.null(co) || !"CPS" %in% rownames(co)) return(NULL)
  list(co = co, ok = isTRUE(f$sdr$pdHess))
}
nb_status <- function(r) if (is.null(r)) "not fitted" else if (r$ok) "converged" else "not converged"
nb_vals <- function(r) if (is.null(r)) list(est = NA_real_, se = NA_real_, p = NA_real_, ok = NA) else
  list(est = r$co["CPS", "Estimate"], se = r$co["CPS", "Std. Error"], p = r$co["CPS", "Pr(>|z|)"], ok = r$ok)
bh_ok <- function(p, ok) { f <- rep(NA_real_, length(p)); ok <- ok %in% TRUE; f[ok] <- p.adjust(p[ok], "BH"); f }
run_par <- function(X, FUN, cores) {
  res <- parallel::mclapply(X, FUN, mc.cores = cores, mc.preschedule = FALSE)
  bad <- vapply(res, function(x) inherits(x, "try-error") || is.null(x), logical(1))
  if (any(bad)) stop(sum(bad), " parallel jobs failed; set N_CORES <- 1 and rerun to see the error")
  res
}

### ---- per region x level x gene -------------------------------------------------
NB <- cached(paste0("NB26_", P$max_per_donor, "_", MIN_DETECT), {
  jobs <- expand.grid(gene = NB_GENES, level = c("Astrocytes", "Astro_2"),
                      region = intersect(REGION_ORDER, unique(nuc$region)), stringsAsFactors = FALSE)
  rows <- run_par(seq_len(nrow(jobs)), function(i) {
    reg <- jobs$region[i]; lv <- jobs$level[i]; g <- jobs$gene[i]
    det <- DET$detection[DET$region == reg & DET$gene == g]
    d <- nuc[nuc$region == reg, ]; if (lv == "Astro_2") d <- d[d$Supertype == "Astro_2", ]
    below <- length(det) == 0 || is.na(det) || det < MIN_DETECT
    r <- if (below) NULL else fit_nb(d, g, count ~ CPS + offset(log_lib) + (1 | donor_id))
    v <- nb_vals(r)
    data.frame(level = lv, region = reg, gene = g, n_nuclei = nrow(d), detection = det,
               status = if (below) "below detection" else nb_status(r),
               nb_glmm_log_coef = v$est, se = v$se, p = v$p, converged = v$ok)
  }, N_CORES)
  bind_rows(rows) %>% group_by(level, region) %>%
    mutate(nb_glmm_FDR = bh_ok(p, status == "converged")) %>% ungroup() %>%
    arrange(match(level, c("Astrocytes", "Astro_2")), match(region, REGION_ORDER), match(gene, GENES))
})
pbk <- bind_rows(astro %>% mutate(level = "Astrocytes"),
                 S2 %>% filter(Supertype == "Astro_2") %>% mutate(level = "Astro_2")) %>%
  select(level, region, gene, pseudobulk_rho = spearman_rho, pseudobulk_FDR = FDR)
NB <- left_join(NB, pbk, by = c("level", "region", "gene")) %>%
  mutate(direction_agree = sign(nb_glmm_log_coef) == sign(pseudobulk_rho))
write_res(NB, "mrS11_nbglmm_per_region")
kable(table(NB$status, NB$level), caption = "NB-GLMM fits by status")
NB %>% filter(gene %in% c("ACO1", "MDH1", "SLC13A5")) %>% arrange(gene, level, match(region, REGION_ORDER)) %>% show(60)

### ---- joint model across regions ---------------------------------------------------
### Same donors contribute to several regions: donor-level and donor-within-region random intercepts.
### A gene enters the joint model if detected in >= MIN_DETECT of all astrocytic nuclei pooled.
NBJ <- cached(paste0("NBJ26_", P$max_per_donor, "_", MIN_DETECT), bind_rows(run_par(NB_GENES, function(g) {
  det <- DET_ALL$detection[DET_ALL$gene == g]
  below <- is.na(det) || det < MIN_DETECT
  r <- if (below) NULL else
    fit_nb(nuc, g, count ~ CPS + region + offset(log_lib) + (1 | donor_id) + (1 | region:donor_id))
  v <- nb_vals(r)
  data.frame(gene = g, detection = det, status = if (below) "below detection" else nb_status(r),
             coef = v$est, se = v$se, p = v$p, converged = v$ok)
}, N_CORES_JOINT)))
NBJ <- NBJ %>%
  mutate(model = sprintf("count ~ CPS + region + offset(log library size) + (1|donor) + (1|region:donor), nbinom2, <=%s nuclei/donor/region, seed 20261014", P$max_per_donor),
         FDR = bh_ok(p, status == "converged")) %>%
  arrange(match(gene, GENES))
write_res(NBJ, "mrS12_nbglmm_joint"); show(NBJ %>% select(-model), 26)

POS <- cached(paste0("POS3_", P$max_per_donor), {
  out <- list()
  for (reg in intersect(REGION_ORDER, unique(nuc$region))) for (g in c("ACO1", "GLUD1", "MDH1", "MDH2", "FASN", "SLC25A1", "ACLY")) {
    d <- filter(nuc, region == reg)
    r <- fit_nb(d, g, count ~ CPS * slc_pos + offset(log_lib) + (1 | donor_id)); if (is.null(r)) next
    co <- r$co
    out[[length(out) + 1]] <- data.frame(region = reg, gene = g, n_pos = sum(d$slc_pos == "pos"), n_neg = sum(d$slc_pos == "neg"),
      cps_coef_in_neg = co["CPS", "Estimate"], pos_vs_neg = co["slc_pospos", "Estimate"],
      cps_x_pos = co["CPS:slc_pospos", "Estimate"], p_interaction = co["CPS:slc_pospos", "Pr(>|z|)"], converged = r$ok)
  }
  bind_rows(out) %>% mutate(FDR_interaction = p.adjust(p_interaction, "BH"))
})
write_res(POS, "mrS13_slc13a5pos_interaction")
POS %>% filter(gene == "MDH1") %>% show(12)
```

Direction agreement between NB-GLMM and pseudobulk (converged fits): `r fmt(100*mean(NB$direction_agree[NB$status=="converged"],na.rm=TRUE),0)`% (`r sum(NB$direction_agree[NB$status=="converged"],na.rm=TRUE)`/`r sum(!is.na(NB$direction_agree[NB$status=="converged"]))`); disagreements significant in the GLMM: `r sum(!NB$direction_agree & NB$nb_glmm_FDR<0.05, na.rm=TRUE)`.

# 7. Figures

Figures follow a minimal-ink style: no panel boxes or background grids, one accent colour for the primary result and for FDR < 0.05, grey for everything else, and direct labels instead of legends wherever possible. Main figures are numbered as in the manuscript (1 overview, 2 region-level associations, 3 robustness; Figure 4, donor-level co-variation, is drawn in section 8); supplementary figures carry an S, and the power and regional-pattern figure is Figure S6.

```{r fig-setup}
#| label: fig-setup
suppressPackageStartupMessages({ library(ggplot2); library(patchwork); library(scales) })
has_repel <- requireNamespace("ggrepel", quietly = TRUE)
fr <- function(x) factor(x, levels = regs)
### Minimal-ink theme: no panel box, no background grid, thin grey axes, plain strip labels.
INK <- "grey20"; MUTED <- "grey55"; FAINT <- "grey85"
ACCENT <- "#B2182B"                                   # one accent colour: the key result / FDR < 0.05
theme_ink <- theme_classic(base_size = 8) + theme(
  axis.line = element_line(linewidth = 0.25, colour = MUTED), axis.ticks = element_line(linewidth = 0.25, colour = MUTED),
  axis.text = element_text(colour = INK), axis.title = element_text(colour = INK),
  strip.background = element_blank(), strip.text = element_text(size = 8, face = "bold", hjust = 0),
  legend.position = "none", plot.tag = element_text(face = "bold", size = 11),
  panel.spacing = unit(8, "pt"), plot.margin = margin(4, 6, 4, 4))
zero_line <- function(axis = "x") if (axis == "x") geom_vline(xintercept = 0, linewidth = 0.25, colour = MUTED) else
  geom_hline(yintercept = 0, linewidth = 0.25, colour = MUTED)
div <- scale_fill_gradient2(low = "#2166AC", mid = "white", high = ACCENT, midpoint = 0,
                            limits = c(-0.7, 0.7), oob = squish, name = expression(rho))
stage_fill <- c("1" = "grey80", "2" = "grey60", "3" = "grey40", "4" = "grey20")
FIG_GENES <- c("ACO1", "GLUD1", "MDH1", "SLC13A5")    # primary, two supporting, transporter
save_fig <- function(p, name, w, h) {
  pdf_dev <- if (capabilities("cairo")) cairo_pdf else "pdf"
  ggsave(file.path(FIG_DIR, paste0(name, ".png")), p, width = w, height = h, dpi = 600, bg = "white")
  ggsave(file.path(FIG_DIR, paste0(name, ".pdf")), p, width = w, height = h, device = pdf_dev, bg = "white")
  p
}
### Largest raw P declared significant within MTG: the effective BH threshold when many tests carry signal
A_MTG <- max(S1$p[S1$region == "MTG" & S1$FDR < 0.05], na.rm = TRUE)
md_rho <- function(n, a, power = 0.8) tanh((qnorm(1 - a / 2) + qnorm(power)) / sqrt(n - 3))
```

```{r fig1}
#| label: fig-1
#| fig-width: 7.2
#| fig-height: 3.6
#| fig-cap: "Overview of the key result. (A) Mean within-region z of astrocytic ACO1 by CPS quartile in each region; n, donors; right, Spearman rho (* within-region FDR < 0.05). (B) All donor-region samples: astrocytic ACO1 (z within region) against CPS, with a descriptive linear fit; the annotation gives the pooled LMM estimate. (C) Pooled LMM slope of ACO1 in each subclass (95% CI); red, FDR < 0.05 across 650 models."
### Figure 1. Descriptive overview of the key result
aco <- astro_pb %>% filter(is.finite(ACO1)) %>% group_by(region) %>%
  mutate(z = as.numeric(scale(ACO1)), q = ntile(CPS, 4)) %>% ungroup()
heat <- aco %>% group_by(region, q) %>% summarise(z = mean(z), n = n(), .groups = "drop") %>% mutate(region = fr(region))
lab <- astro %>% filter(gene == "ACO1") %>% transmute(region = fr(region), n = n_donors,
  txt = sprintf("%.2f%s", spearman_rho, ifelse(FDR < 0.05, "*", "")))
p1a <- ggplot(heat, aes(q, region, fill = z)) + geom_tile(colour = "white", linewidth = 0.6) +
  scale_fill_gradient2(low = "#2166AC", mid = "white", high = ACCENT, midpoint = 0, limits = c(-0.8, 0.8), oob = squish,
                       name = "Mean z", breaks = c(-0.5, 0, 0.5)) +
  geom_text(data = lab, aes(x = 4.75, y = region, label = txt), inherit.aes = FALSE, hjust = 0, size = 2.4, colour = INK) +
  geom_text(data = lab, aes(x = 0.25, y = region, label = n), inherit.aes = FALSE, hjust = 1, size = 2.4, colour = MUTED) +
  annotate("text", x = 4.75, y = length(regs) + 0.9, label = "rho", parse = TRUE, hjust = 0, size = 2.6) +
  annotate("text", x = 0.25, y = length(regs) + 0.9, label = "n", hjust = 1, size = 2.6, colour = MUTED) +
  scale_x_continuous(breaks = 1:4, labels = c("Q1\nlow", "Q2", "Q3", "Q4\nhigh"), expand = expansion(add = c(0.9, 0.9))) +
  scale_y_discrete(limits = rev(regs)) + coord_cartesian(clip = "off") +
  labs(x = "CPS quartile within region", y = NULL) +
  theme_ink + theme(axis.line = element_blank(), axis.ticks = element_blank(), legend.position = "bottom",
                    legend.key.height = unit(5, "pt"), legend.key.width = unit(12, "pt"), legend.margin = margin(0, 0, 0, 0), legend.title = element_text(size = 7))
lm_aco <- LMM %>% filter(Subclass == "Astrocyte", gene == "ACO1")
p1b <- ggplot(aco, aes(CPS, z)) + zero_line("y") +
  geom_point(size = 0.5, colour = MUTED, alpha = 0.6, stroke = 0) +
  geom_smooth(method = "lm", formula = y ~ x, colour = ACCENT, fill = ACCENT, alpha = 0.15, linewidth = 0.6) +
  annotate("text", x = 0, y = c(3.1, 2.55, 2.0), hjust = 0, vjust = 1, size = 2.4, colour = INK, parse = TRUE,
           label = c(sprintf('"%d samples, %d donors"', nrow(aco), n_distinct(aco$donor_id)),
                     sprintf('beta == "%.2f SD per CPS unit"', lm_aco$beta_sd_per_cps),
                     if (lm_aco$p < 0.001) sprintf('italic(P) == "%.1f" %%*%% 10^%d', lm_aco$p / 10^floor(log10(lm_aco$p)), floor(log10(lm_aco$p)))
                     else sprintf('italic(P) == "%s"', fmtp(lm_aco$p)))) +
  scale_x_continuous(breaks = c(0, 0.5, 1), limits = c(0, 1)) + coord_cartesian(ylim = c(-3, 3.1)) +
  labs(x = "Local CPS (Global for LEC)", y = "Astrocytic ACO1 (z within region)")
p1b <- p1b + theme_ink
cell <- LMM %>% filter(gene == "ACO1") %>% mutate(lo = beta_sd_per_cps - 1.96 * se, hi = beta_sd_per_cps + 1.96 * se,
  sig = FDR < 0.05, Subclass = reorder(Subclass, beta_sd_per_cps))
p1c <- ggplot(cell, aes(beta_sd_per_cps, Subclass)) + zero_line("x") +
  geom_linerange(aes(xmin = lo, xmax = hi, colour = sig), linewidth = 0.35) +
  geom_point(aes(colour = sig), size = 1.2) + scale_colour_manual(values = c(`FALSE` = MUTED, `TRUE` = ACCENT)) +
  scale_y_discrete(labels = function(x) lapply(x, function(s) if (s == "Astrocyte") bquote(bold(.(s))) else s)) +
  labs(x = "ACO1 slope (SD per CPS unit)", y = NULL) + theme_ink + theme(axis.text.y = element_text(size = 6.5))
save_fig((p1a | p1b | p1c) + plot_layout(widths = c(1.05, 1, 1)) + plot_annotation(tag_levels = "A"), "MRfig1_overview", 7.2, 3.6)
```

```{r fig2}
#| label: fig-2
#| fig-width: 7.2
#| fig-height: 3
#| fig-cap: "Region-level Spearman rho (95% CI) of astrocytic ACO1, GLUD1, MDH1 and SLC13A5 with CPS. Circles: regions, red when within-region FDR < 0.05. Diamonds: random-effects pooled rho, red when the donor-level LMM reaches FDR < 0.05. I2: between-region heterogeneity."
### Figure 2. Region-level associations for the four focus genes
m2 <- META %>% filter(Subclass == "Astrocyte", set == "all_regions", gene %in% FIG_GENES) %>%
  left_join(LMM %>% filter(Subclass == "Astrocyte") %>% select(gene, FDR_lmm = FDR), by = "gene")
f2 <- bind_rows(astro %>% filter(gene %in% FIG_GENES) %>%
                  transmute(gene, region, rho = spearman_rho, lo = rho_lo, hi = rho_hi, sig = FDR < 0.05, pooled = FALSE),
                m2 %>% transmute(gene, region = "Pooled", rho = pooled_rho, lo, hi, sig = FDR_lmm < 0.05, pooled = TRUE)) %>%
  mutate(region = factor(region, levels = rev(c(regs, "Pooled"))), gene = factor(gene, levels = FIG_GENES))
p2 <- ggplot(f2, aes(rho, region)) + zero_line("x") +
  geom_linerange(aes(xmin = lo, xmax = hi, colour = sig), linewidth = 0.35) +
  geom_hline(yintercept = 1.5, linewidth = 0.25, colour = FAINT) +
  geom_point(aes(shape = pooled, fill = sig, colour = sig), size = 1.6, stroke = 0.4) +
  scale_shape_manual(values = c(`FALSE` = 21, `TRUE` = 23)) +
  scale_fill_manual(values = c(`FALSE` = "white", `TRUE` = ACCENT)) +
  scale_colour_manual(values = c(`FALSE` = INK, `TRUE` = ACCENT)) +
  geom_text(data = m2 %>% mutate(gene = factor(gene, levels = FIG_GENES)),
            aes(x = 0.55, y = 1, label = sprintf("I^2 == %.0f*'%%'", I2)), parse = TRUE,
            inherit.aes = FALSE, size = 2.2, colour = MUTED, hjust = 1) +
  facet_wrap(~ gene, nrow = 1) + scale_x_continuous(breaks = c(-0.5, 0, 0.5)) + coord_cartesian(xlim = c(-0.8, 0.6)) +
  labs(x = expression("Spearman " * rho * " with CPS (95% CI)"), y = NULL) + theme_ink +
  theme(strip.text = element_text(face = "bold.italic"))
save_fig(p2, "MRfig2_forest", 7.2, 3)
```

```{r fig3}
#| label: fig-3
#| fig-width: 7.2
#| fig-height: 7
#| fig-cap: "Robustness. (A) Pooled LMM slope under each sensitivity analysis (95% CI); ticks, the ten leave-one-region-out estimates; red, P < 0.05. (B) Nucleus-level NB-GLMM coefficients in astrocytes of each region (95% CI; red, FDR < 0.05 within region); dashed line and band, joint cross-region model. (C) Local-CPS coefficients of the GPBoost model released with the data for astrocyte supertype x region combinations; red, its FDR < 0.05."
### Figure 3. Robustness: sensitivity models, nucleus-level models and the data generators' model
s3 <- SENS %>% filter(gene %in% FIG_GENES) %>%
  mutate(lo = beta - 1.96 * se, hi = beta + 1.96 * se, loro = grepl("^leave out", analysis),
         row = case_when(analysis == "primary (Local CPS)" ~ "Primary (Local CPS)",
                         analysis == "Global CPS" ~ "Global CPS",
                         analysis == "rank-inverse-normal expression" ~ "Rank-inverse-normal",
                         grepl("^adjusted", analysis) ~ "Adjusted: library size, Astro_2",
                         TRUE ~ "Leave one region out"),
         row = factor(row, levels = rev(c("Primary (Local CPS)", "Global CPS", "Rank-inverse-normal",
                                          "Adjusted: library size, Astro_2", "Leave one region out"))),
         gene = factor(gene, levels = FIG_GENES), sig = p < 0.05)
p3a <- ggplot(s3, aes(beta, row)) + zero_line("x") +
  geom_linerange(data = filter(s3, !loro), aes(xmin = lo, xmax = hi, colour = sig), linewidth = 0.35) +
  geom_point(data = filter(s3, !loro), aes(colour = sig), size = 1.4) +
  geom_point(data = filter(s3, loro), aes(colour = sig), size = 0.9, shape = 124) +
  scale_colour_manual(values = c(`FALSE` = MUTED, `TRUE` = ACCENT)) +
  scale_y_discrete(limits = levels(s3$row)) +
  facet_wrap(~ gene, nrow = 1) + scale_x_continuous(breaks = c(-2, -1, 0, 1)) +
  labs(x = "Pooled LMM slope (SD per CPS unit, 95% CI)", y = NULL) + theme_ink +
  theme(strip.text = element_text(face = "bold.italic"))
n3 <- NB %>% filter(level == "Astrocytes", gene %in% FIG_GENES) %>%
  mutate(lo = nb_glmm_log_coef - 1.96 * se, hi = nb_glmm_log_coef + 1.96 * se, region = fr(region),
         gene = factor(gene, levels = FIG_GENES), sig = nb_glmm_FDR < 0.05)
j3 <- NBJ %>% filter(gene %in% FIG_GENES) %>% mutate(gene = factor(gene, levels = FIG_GENES),
  lo = coef - 1.96 * se, hi = coef + 1.96 * se, sig = p < 0.05)
p3b <- ggplot(n3, aes(nb_glmm_log_coef, region)) + zero_line("x") +
  geom_linerange(aes(xmin = lo, xmax = hi, colour = sig), linewidth = 0.3) +
  geom_point(aes(colour = sig), size = 1.1) +
  geom_rect(data = j3, aes(xmin = lo, xmax = hi, ymin = -Inf, ymax = Inf), inherit.aes = FALSE, fill = ACCENT, alpha = 0.08) +
  geom_vline(data = j3, aes(xintercept = coef), colour = ACCENT, linewidth = 0.35, linetype = "22") +
  scale_colour_manual(values = c(`FALSE` = MUTED, `TRUE` = ACCENT)) + scale_y_discrete(limits = rev(regs)) +
  facet_wrap(~ gene, nrow = 1, scales = "free_x") +
  labs(x = "Nucleus-level NB-GLMM log rate ratio per CPS unit (95% CI)", y = NULL) + theme_ink +
  theme(strip.text = element_text(face = "bold.italic"))
pl3 <- list(p3a, p3b)
if (!is.null(GP)) {
  g3 <- GP %>% filter(Subclass == "Astrocyte", gene %in% FIG_GENES) %>%
    mutate(gene = factor(gene, levels = rev(FIG_GENES)), sig = gp_p_adj < 0.05)
  g3n <- g3 %>% group_by(gene) %>% summarise(txt = sprintf("%s (%d/%d < 0)", gene[1], sum(gp_coef < 0), n()), .groups = "drop")
  pl3[[3]] <- ggplot(g3, aes(gp_coef, gene)) + zero_line("x") +
    geom_jitter(aes(colour = sig), height = 0.18, width = 0, size = 0.9, alpha = 0.8, stroke = 0) +
    scale_y_discrete(labels = setNames(g3n$txt, as.character(g3n$gene))) +
    scale_colour_manual(values = c(`FALSE` = MUTED, `TRUE` = ACCENT)) +
    labs(x = "GPBoost Local-CPS coefficient (astrocyte supertype x region)", y = NULL) + theme_ink +
    theme(axis.text.y = element_text(size = 7))
}
save_fig(wrap_plots(pl3, ncol = 1, heights = c(1, 1.6, 0.8)[seq_along(pl3)]) + plot_annotation(tag_levels = "A"),
         "MRfig3_robustness", 7.2, 7)
```

```{r fig4}
#| label: fig-4
#| fig-width: 7.2
#| fig-height: 3
#| fig-cap: "Power and the regional pattern. (A) Smallest true |rho| detectable with 80% power by donors per region (Fisher z) at three two-sided alpha levels: uncorrected, the largest raw P declared significant in MTG, and the Bonferroni level that Benjamini-Hochberg approaches when one association is present among about 600 tests. Points: observed astrocytic ACO1 |rho| (red, within-region FDR < 0.05). (B) Region-level astrocytic rho against canonical staging rank with meta-regression P and the minimum detectable slope (MDE, Fisher z per rank, 80% power)."
### Figure 4. Power and the regional pattern
nn <- 30:90
pw <- bind_rows(lapply(list(c("alpha = 0.05", 0.05), c(sprintf("alpha = %.4f (MTG FDR threshold)", A_MTG), A_MTG),
                            c("alpha = 0.05/600 (single association)", 0.05 / 600)), function(a)
  data.frame(n = nn, md = md_rho(nn, as.numeric(a[2])), thr = a[1])))
pw$thr <- factor(pw$thr, levels = unique(pw$thr))
obs <- astro %>% filter(gene == "ACO1") %>% transmute(region, n = n_donors, r = abs(spearman_rho), sig = FDR < 0.05)
ends <- pw %>% group_by(thr) %>% filter(n == max(n))
p4a <- ggplot(pw, aes(n, md)) +
  geom_line(aes(linetype = thr), colour = INK, linewidth = 0.4) +
  scale_linetype_manual(values = c("solid", "42", "12")) +
  geom_text(data = ends, aes(label = c("alpha == 0.05", sprintf("alpha == %.4f", A_MTG), "alpha == 0.05/600")),
            parse = TRUE, hjust = 0, nudge_x = 1, size = 2.3, colour = INK) +
  geom_point(data = obs, aes(n, r, colour = sig), size = 1.4) +
  scale_colour_manual(values = c(`FALSE` = MUTED, `TRUE` = ACCENT)) +
  { if (has_repel) ggrepel::geom_text_repel(data = obs, aes(n, r, label = region), size = 2.2, colour = MUTED,
                                            min.segment.length = 0, segment.size = 0.2, seed = 1)
    else geom_text(data = obs, aes(n, r, label = region), size = 2.2, colour = MUTED, vjust = -0.8) } +
  scale_x_continuous(breaks = c(34, 43, 60, 84)) + scale_y_continuous(limits = c(0, 0.8)) +
  coord_cartesian(xlim = c(30, 90), clip = "off") +
  labs(x = "Donors in region", y = expression("Minimum detectable |" * rho * "| (80% power)")) + theme_ink +
  theme(plot.margin = margin(4, 48, 4, 4))
g4 <- astro %>% filter(gene %in% FIG_GENES) %>% mutate(stage = REGION_STAGE[region], gene = factor(gene, levels = FIG_GENES)) %>%
  left_join(GRAD %>% filter(Subclass == "Astrocyte") %>% transmute(gene = factor(gene, levels = FIG_GENES), p_grad = p, se_grad = se), by = "gene")
p4b <- ggplot(g4, aes(stage, spearman_rho)) + zero_line("y") +
  geom_smooth(method = "lm", formula = y ~ x, colour = INK, fill = FAINT, linewidth = 0.4) +
  geom_point(aes(colour = FDR < 0.05), size = 1.2) + scale_colour_manual(values = c(`FALSE` = MUTED, `TRUE` = ACCENT)) +
  geom_text(data = distinct(g4, gene, p_grad, se_grad),
            aes(x = 0.6, y = 0.55, label = sprintf("P = %.2f\nMDE = %.2f", p_grad, 2.8 * se_grad)),
            hjust = 0, vjust = 1, size = 2.2, colour = INK, inherit.aes = FALSE) +
  facet_wrap(~ gene, nrow = 1) + coord_cartesian(ylim = c(-0.8, 0.6)) +
  scale_x_continuous(breaks = 1:4, expand = expansion(add = 0.4)) +
  labs(x = "Staging rank (1 allocortex, 2 temporal, 3 association, 4 V1C)", y = expression("Astrocytic " * rho * " with CPS")) + theme_ink +
  theme(strip.text = element_text(face = "bold.italic"))
save_fig(p4a + p4b + plot_layout(widths = c(1, 2.1)) + plot_annotation(tag_levels = "A"), "MRfigS6_power_gradient", 7.2, 3)
```

## Supplementary figures

```{r fig-supp}
#| label: fig-supp
#| fig-width: 7.2
#| fig-height: 6
### Supplementary figures
### S1. SLC13A5 cellular specificity
e1 <- expr %>% filter(gene == "SLC13A5", region %in% regs) %>% mutate(region = fr(region))
e1$Subclass <- factor(e1$Subclass, levels = expr %>% filter(gene == "SLC13A5", region == "ALL") %>% arrange(pct_detected) %>% pull(Subclass))
ps1a <- ggplot(e1, aes(region, Subclass, fill = pct_detected)) + geom_tile(colour = "white", linewidth = 0.3) +
  scale_fill_gradient(low = "grey97", high = ACCENT, name = "% nuclei\ndetected") + labs(x = NULL, y = NULL) + theme_ink +
  theme(axis.line = element_blank(), axis.ticks = element_blank(), axis.text.x = element_text(angle = 45, hjust = 1),
        legend.position = "right", legend.key.width = unit(5, "pt"), axis.text.y = element_text(size = 6.5))
asup <- pb_sup %>% filter(Subclass == "Astrocyte") %>% group_by(region, Supertype) %>%
  summarise(pct = 100 * sum(SLC13A5__det * n_nuclei) / sum(n_nuclei), .groups = "drop") %>% mutate(region = fr(region))
spread <- function(y, gap) { o <- order(y); v <- y[o]; for (i in seq_along(v)[-1]) v[i] <- max(v[i], v[i - 1] + gap); y[o] <- v; y }
ends1 <- asup %>% filter(region == tail(regs, 1)) %>% mutate(ylab = spread(pct, 0.06 * diff(range(asup$pct))))
ps1b <- ggplot(asup, aes(region, pct, group = Supertype)) +
  geom_line(aes(colour = Supertype == "Astro_2"), linewidth = 0.4) + geom_point(aes(colour = Supertype == "Astro_2"), size = 0.9) +
  geom_text(data = ends1, aes(x = length(regs) + 0.35, y = ylab, label = Supertype), hjust = 0, size = 2.1, colour = INK, inherit.aes = FALSE) +
  scale_colour_manual(values = c(`FALSE` = MUTED, `TRUE` = ACCENT)) + coord_cartesian(clip = "off") +
  scale_x_discrete(expand = expansion(add = c(0.6, 0.6))) +
  labs(x = NULL, y = "SLC13A5 % detected") + theme_ink + theme(axis.text.x = element_text(angle = 45, hjust = 1), plot.margin = margin(4, 52, 4, 4))
ps1c <- ggplot(SPEC %>% filter(region %in% regs) %>% mutate(region = fr(region)), aes(region, fold)) +
  geom_col(width = 0.6, fill = "grey60") + geom_hline(yintercept = 1, linewidth = 0.25, colour = INK, linetype = "22") +
  geom_text(aes(label = sprintf("%.1f", fold)), vjust = -0.4, size = 2.1, colour = INK) +
  scale_y_continuous(expand = expansion(mult = c(0, 0.12))) +
  labs(x = NULL, y = "Astrocyte / next subclass (mean)") + theme_ink + theme(axis.text.x = element_text(angle = 45, hjust = 1))
save_fig((ps1a | (ps1b / ps1c)) + plot_layout(widths = c(1.2, 1)) + plot_annotation(tag_levels = "A"),
         "MRfigS1_slc13a5_specificity", 7.2, 6)

### S2. All 26 genes in astrocytes
a <- bind_rows(astro %>% select(region, gene, rho = spearman_rho, FDR),
               META %>% filter(Subclass == "Astrocyte", set == "all_regions") %>%
                 left_join(LMM %>% filter(Subclass == "Astrocyte") %>% select(gene, FDR_lmm = FDR), by = "gene") %>%
                 transmute(region = "Pooled", gene, rho = pooled_rho, FDR = FDR_lmm)) %>%
  left_join(GENE_GROUP, by = "gene") %>%
  mutate(region = factor(region, levels = c(regs, "Pooled")), gene = factor(gene, levels = rev(GENES)),
         group = factor(group, levels = names(FUNC_GROUPS)))
save_fig(ggplot(a, aes(region, gene, fill = rho)) + geom_tile(colour = "white", linewidth = 0.4) +
  geom_point(data = filter(a, FDR < 0.05), size = 0.8, colour = INK) + div +
  facet_grid(group ~ ., scales = "free_y", space = "free_y", switch = "y") + labs(x = NULL, y = NULL) + theme_ink +
  theme(axis.line = element_blank(), axis.ticks = element_blank(), axis.text.x = element_text(angle = 45, hjust = 1),
        axis.text.y = element_text(face = "italic", size = 6.5), strip.placement = "outside",
        strip.text.y.left = element_text(angle = 0, size = 6, face = "plain", hjust = 1), legend.position = "right",
        legend.key.width = unit(5, "pt")),
  "MRfigS2_astro_heatmap", 5.5, 7)

### S3. Donor-level trajectories
t5 <- astro_pb %>% select(region, donor_id, CPS, all_of(FIG_GENES)) %>%
  pivot_longer(all_of(FIG_GENES), names_to = "gene", values_to = "expr") %>%
  mutate(region = fr(region), gene = factor(gene, levels = FIG_GENES))
save_fig(ggplot(t5, aes(CPS, expr)) + geom_point(size = 0.5, colour = MUTED, stroke = 0) +
  geom_smooth(method = "loess", formula = y ~ x, span = 1, colour = ACCENT, fill = ACCENT, alpha = 0.12, linewidth = 0.5) +
  facet_grid(gene ~ region, scales = "free_y") + scale_x_continuous(breaks = c(0, 0.5), limits = c(0, 1)) +
  labs(x = "Local CPS (Global for LEC)", y = "Donor-mean log-normalised expression") + theme_ink +
  theme(strip.text.y = element_text(face = "bold.italic", angle = 0, hjust = 0), strip.text.x = element_text(hjust = 0.5),
        panel.spacing = unit(4, "pt"), axis.text = element_text(size = 6)),
  "MRfigS3_trajectories", 9, 5.6)

### S4. Agreement between analytical approaches
ps4a <- ggplot(filter(NB, status == "converged"), aes(pseudobulk_rho, nb_glmm_log_coef)) + zero_line("x") + zero_line("y") +
  geom_point(aes(colour = gene == "ACO1"), size = 0.9, stroke = 0) +
  scale_colour_manual(values = c(`FALSE` = MUTED, `TRUE` = ACCENT)) +
  labs(x = expression("Donor-pseudobulk " * rho), y = "NB-GLMM log rate ratio") + theme_ink
ps4b <- ggplot(S1, aes(spearman_rho, rho_cpm)) + geom_abline(linewidth = 0.25, colour = MUTED, linetype = "22") +
  geom_point(size = 0.3, alpha = 0.25, stroke = 0, colour = INK) +
  labs(x = expression(rho * ", mean log-normalised"), y = expression(rho * ", aggregate-then-normalise")) + theme_ink
pl4 <- list(ps4a, ps4b)
if (!is.null(GP)) pl4[[3]] <- ggplot(GP, aes(spearman_rho, gp_coef)) + zero_line("x") + zero_line("y") +
  geom_point(size = 0.3, alpha = 0.25, stroke = 0, colour = INK) +
  geom_point(data = filter(GP, gene == "ACO1", Subclass == "Astrocyte"), colour = ACCENT, size = 1) +
  labs(x = expression("Donor-pseudobulk " * rho * " (supertype)"), y = "GPBoost coefficient") + theme_ink
save_fig(wrap_plots(pl4, ncol = 3) + plot_annotation(tag_levels = "A"), "MRfigS4_method_agreement", 7.2, 2.6)
```

# 8. Donor-level co-variation beyond pseudoprogression

Table S11 reports donor-level correlations between panel genes without any adjustment. Two genes that both fall with CPS, or that both follow a technical factor such as RNA quality or astrocyte composition, correlate even if nothing else links them. This section asks which panel genes co-vary across donors **beyond** pseudoprogression, and which genes across the genome co-vary with *ACO1*.

The partial correlations are computed by a separate notebook, `Supplementary_File_3_panel_donor_partners.qmd` (Supplementary File 3), because it reads Allen's astrocyte pseudobulk for all 36,601 genes rather than the 26-gene extract used here. In brief, for each region:

1. Astrocyte UMI sums per donor × region (≥ 10 nuclei), genes kept if CPM ≥ 1 in at least half of the region's donors, median-of-ratios normalisation, log2(x + 1).
2. Ranks of every gene regressed on rank(CPS), sex, age, post-mortem interval, log number of nuclei, 10x chemistry, RIN, sequencing depth, intronic fraction, astrocyte supertype fractions and the top three principal components of the residuals (hidden factors). The correlation of two genes' residuals is their partial Spearman ρ. The same is done without the hidden factors (CPS and covariates only) and without any adjustment.
3. Fisher-z random-effects meta-analysis across regions (DerSimonian–Laird), Benjamini–Hochberg FDR over genes for each target gene, and a donor-averaged check (each donor's residuals averaged over regions, one correlation over independent donors).

**Tiers** (|ρ| ≥ 0.2 and the same sign in at least two thirds of regions): *tier 1, specific* passes FDR < 0.05 with hidden factors removed and in the donor-averaged check; *tier 2, broad axis* passes only without hidden factors. Regions share donors, so meta-analytic P values are optimistic; removing hidden factors can also remove real biology when a gene's partners form a dominant axis.

This section only reads the result tables of that notebook. Set `partners_dir` in the YAML header to their folder; if the folder is missing, the section is skipped and Figure 4, Figure S5 and Tables S18 to S24 are not written.

```{r partners-load}
#| label: partners-load
PARTNERS_DIR <- path.expand(if (is.null(P$partners_dir)) "~/SEAAD_aco1_partners_work/results" else P$partners_dir)
HAS_PARTNERS <- file.exists(file.path(PARTNERS_DIR, "panel_x_panel_adjusted.csv"))
if (!HAS_PARTNERS) {
  cat("Partner results not found in", PARTNERS_DIR, "- section skipped.\n")
} else {
  PP_GENES <- intersect(GENES, read.csv(file.path(PARTNERS_DIR, "panel_overview.csv"))$target)  # panel order
  PXP <- read.csv(file.path(PARTNERS_DIR, "panel_x_panel_adjusted.csv"), stringsAsFactors = FALSE)
  PART_OVERVIEW <- read.csv(file.path(PARTNERS_DIR, "panel_overview.csv"), stringsAsFactors = FALSE)
  PART_SETS <- read.csv(file.path(PARTNERS_DIR, "gene_sets_all_targets.csv"), stringsAsFactors = FALSE)
  PART_SHARED <- read.csv(file.path(PARTNERS_DIR, "shared_partners.csv"), stringsAsFactors = FALSE)
  read_target <- function(g) {
    f <- file.path(PARTNERS_DIR, g, "partners_meta.csv")
    if (file.exists(f)) read.csv(f, stringsAsFactors = FALSE) else NULL
  }
  PART_ALL <- bind_rows(lapply(PP_GENES, read_target))
  cat(length(PP_GENES), "panel genes analysed (", paste(setdiff(GENES, PP_GENES), collapse = ", "),
      "below the expression filter );", nrow(PART_ALL), "target x gene rows\n")
}
```

## 8.1 Panel × panel: unadjusted and adjusted

Each pair of panel genes appears twice in the source table (once with each gene as target). The partial ρ is the same in both rows; the FDR differs because it is computed over all genes for each target, so the larger of the two is kept.

```{r partners-pairs}
#| label: partners-pairs
#| eval: !expr HAS_PARTNERS
  PAIRS <- PXP %>% filter(target %in% PP_GENES, gene %in% PP_GENES, target != gene) %>%
    mutate(i = match(target, PP_GENES), j = match(gene, PP_GENES),
           gene1 = ifelse(i < j, target, gene), gene2 = ifelse(i < j, gene, target)) %>%
    group_by(gene1, gene2) %>%
    summarise(k = max(k), rho_unadjusted = mean(rho_raw_mean), rho_cps_covariates = mean(rho_meta_no_pcs),
              fdr_cps_covariates = max(fdr_no_pcs), rho_adjusted = mean(rho_meta), I2 = max(I2),
              same_sign = min(same_sign), fdr = max(fdr), rho_donor_avg = mean(rho_donor_avg),
              fdr_donor_avg = max(fdr_donor_avg),
              tier = if (any(tier == "1 specific", na.rm = TRUE)) "1 specific" else
                     if (any(tier == "2 broad axis", na.rm = TRUE)) "2 broad axis" else "",
              .groups = "drop") %>%
    mutate(retained = fdr < 0.05 & abs(rho_adjusted) >= 0.2) %>%
    arrange(match(gene1, PP_GENES), match(gene2, PP_GENES))
  PAIR_SUM <- with(PAIRS, data.frame(
    pairs = nrow(PAIRS),
    median_abs_rho_unadjusted = median(abs(rho_unadjusted)),
    median_abs_rho_cps_covariates = median(abs(rho_cps_covariates)),
    median_abs_rho_adjusted = median(abs(rho_adjusted)),
    adjusted_fdr05 = sum(fdr < 0.05), retained_fdr05_rho02 = sum(retained), tier1 = sum(tier == "1 specific"),
    unadjusted_abs03 = sum(abs(rho_unadjusted) >= 0.3),
    unadjusted_abs03_retained = sum(abs(rho_unadjusted) >= 0.3 & retained),
    new_after_adjustment = sum(retained & abs(rho_unadjusted) < 0.1)))
  write_res(PAIRS, "mrS17_panel_pairs_adjusted")
kable(data.frame(statistic = names(PAIR_SUM), value = signif(unlist(PAIR_SUM), 3)), row.names = FALSE,
      caption = "Panel pairs before and after adjustment")
  PAIRS %>% filter(retained) %>% arrange(desc(rho_adjusted)) %>%
    transmute(pair = paste(gene1, gene2, sep = "–"), unadjusted = round(rho_unadjusted, 2),
              `CPS + covariates` = round(rho_cps_covariates, 2), adjusted = round(rho_adjusted, 2),
              FDR = signif(fdr, 2), `donor-avg` = round(rho_donor_avg, 2), tier) %>%
    kable(caption = "Panel pairs retained after adjustment (FDR < 0.05, |ρ| ≥ 0.2)")
```

## 8.2 Genome-wide partners of each panel gene and of *ACO1*

```{r partners-aco1}
#| label: partners-aco1
#| eval: !expr HAS_PARTNERS
  PART_OVERVIEW %>% arrange(match(target, PP_GENES)) %>%
    select(target, rho_with_CPS, tier1_pos, tier1_neg, tier2, max_hidden) %>%
    kable(caption = "Genome-wide partners per panel gene (tier 1 positive / negative, tier 2; max |ρ| with a hidden factor)")
  ACO1_PART <- PART_ALL %>% filter(target == "ACO1") %>% arrange(p_meta)
  ACO1_FOCUS <- c("GOT1", "MDH1", "SLC25A12", "GOT2", "FBXL5", "NCOA4", "SLC25A37", "CP", "IREB2",
                  "FTH1", "FTL", "TFRC", "NDUFS1", "LYRM2", "ANGPT1", "OXCT1", "INPP5D")
  ACO1_PART %>% filter(gene %in% ACO1_FOCUS) %>% arrange(desc(rho_meta)) %>%
    transmute(gene, unadjusted = round(rho_raw_mean, 2), `CPS + covariates` = round(rho_meta_no_pcs, 2),
              adjusted = round(rho_meta, 2), FDR = signif(fdr, 2), `donor-avg` = round(rho_donor_avg, 2),
              `same sign` = same_sign, tier) %>%
    kable(caption = "ACO1: selected partners (malate–aspartate shuttle, iron handling, strongest tier 1)")
  PART_SETS %>% filter(target == "ACO1") %>% mutate(median_rho = round(median_rho, 3), p = signif(p, 2)) %>%
    kable(caption = "ACO1: median partial ρ of predefined gene sets (Wilcoxon against all genes)")
  write_res(ACO1_PART, "mrS20_aco1_partners_genome_wide")
```

## 8.2b Pathways among the genome-wide partners of *ACO1*

Over-representation analysis (ORA) of tier-1 partners of *ACO1*, positive and negative separately, against all genes tested for co-variation (the background). Gene sets: MSigDB GO biological process, Reactome and KEGG (legacy), each tested separately with Benjamini–Hochberg FDR within collection and direction; sets of 10 to 500 background genes (Table S23). A preranked gene set enrichment analysis (GSEA) of the partial ρ of all genes, on the same collections, describes shifts that do not depend on the tier-1 threshold (Table S24; Figure S5B). Redundant terms (Jaccard overlap ≥ 0.5 with a more significant term, on partner genes for ORA and leading-edge genes for GSEA) are pruned for display only. GSEA *p* values are optimistic because genes within a set co-vary; both analyses are exploratory.

```{r partners-enrich}
#| label: partners-enrich
#| eval: !expr HAS_PARTNERS
suppressPackageStartupMessages({ library(clusterProfiler); library(msigdbr) })
cat("clusterProfiler", as.character(packageVersion("clusterProfiler")),
    "| msigdbr", as.character(packageVersion("msigdbr")), "\n")

UNIVERSE <- unique(ACO1_PART$gene[is.finite(ACO1_PART$rho_meta)])
PARTNER_SETS <- list(
  positive = ACO1_PART %>% filter(tier %in% "1 specific", rho_meta > 0) %>% pull(gene) %>% unique(),
  negative = ACO1_PART %>% filter(tier %in% "1 specific", rho_meta < 0) %>% pull(gene) %>% unique())
cat(sprintf("Background: %d genes | tier-1 partners: %d positive, %d negative\n",
            length(UNIVERSE), length(PARTNER_SETS$positive), length(PARTNER_SETS$negative)))

COLLECTIONS <- list(`GO BP` = c("C5", "GO:BP"), Reactome = c("C2", "CP:REACTOME"), KEGG = c("C2", "CP:KEGG_LEGACY"))
T2G <- lapply(COLLECTIONS, function(cc) {
  m <- msigdbr(species = "Homo sapiens", collection = cc[1], subcollection = cc[2])
  if (!nrow(m)) stop("No gene sets for ", cc[1], " / ", cc[2], "; check msigdbr_collections()")
  as.data.frame(distinct(m, term = gs_name, gene = gene_symbol))
})
vapply(T2G, function(t) length(unique(t$term)), integer(1))   # number of sets per collection

ratio <- function(x) vapply(strsplit(x, "/"), function(v) as.numeric(v[1]) / as.numeric(v[2]), numeric(1))
clean_term <- function(x) {
  x <- sub("^(GOBP|REACTOME|KEGG)_", "", x); x <- tolower(gsub("_", " ", x))
  paste0(toupper(substr(x, 1, 1)), substring(x, 2))
}
ENR_FP <- sprintf("%d_%.6f", nrow(ACO1_PART), sum(ACO1_PART$rho_meta, na.rm = TRUE))

ENR <- cached(paste0("ENR_", ENR_FP), bind_rows(lapply(names(T2G), function(cn) bind_rows(lapply(names(PARTNER_SETS), function(dir) {
  e <- enricher(PARTNER_SETS[[dir]], universe = UNIVERSE, TERM2GENE = T2G[[cn]], pAdjustMethod = "BH",
                pvalueCutoff = 1, qvalueCutoff = 1, minGSSize = 10, maxGSSize = 500)
  if (is.null(e) || !nrow(as.data.frame(e))) return(NULL)
  as.data.frame(e) %>% transmute(collection = cn, direction = dir, ID, GeneRatio, BgRatio,
                                 fold_enrichment = ratio(GeneRatio) / ratio(BgRatio),
                                 Count, pvalue, p.adjust, geneID)
})))))

set.seed(20261122)
RANKS <- ACO1_PART %>% filter(is.finite(rho_meta), gene != "ACO1") %>% distinct(gene, .keep_all = TRUE) %>%
  arrange(desc(rho_meta)) %>% { setNames(.$rho_meta, .$gene) }
GSEA_RES <- cached(paste0("GSEA3_", ENR_FP), bind_rows(lapply(names(T2G), function(cn) {
  g <- GSEA(RANKS, TERM2GENE = T2G[[cn]], minGSSize = 10, maxGSSize = 500, pvalueCutoff = 1,
            pAdjustMethod = "BH", eps = 0, seed = TRUE, verbose = FALSE)
  as.data.frame(g) %>% transmute(collection = cn, ID, set_size = setSize, gsea_NES = NES,
                                 gsea_FDR = p.adjust, core_enrichment)
})))
GSEA_SLIM <- select(GSEA_RES, collection, ID, gsea_NES, gsea_FDR)

### Prune redundant terms: walk down by significance, keep a term only if its partner genes
### overlap < 0.5 (Jaccard) with every term already kept (within direction, across collections).
prune_terms <- function(df, max_jaccard = 0.5) {
  if (!nrow(df)) return(df)
  df <- df[order(df$p.adjust, df$pvalue), ]; sets <- strsplit(df$geneID, "/"); keep <- logical(nrow(df))
  for (i in seq_len(nrow(df))) {
    jac <- vapply(which(keep), function(j) length(intersect(sets[[i]], sets[[j]])) / length(union(sets[[i]], sets[[j]])), numeric(1))
    keep[i] <- !length(jac) || all(jac < max_jaccard)
  }
  df[keep, ]
}
ENR_SIG <- ENR %>% filter(p.adjust < 0.05) %>% group_by(direction) %>%
  group_modify(~ prune_terms(as.data.frame(.x))) %>% ungroup()
ENR_TABLE <- ENR %>% left_join(GSEA_SLIM, by = c("collection", "ID")) %>%
  mutate(term = clean_term(ID), kept_after_pruning = paste(direction, ID) %in% paste(ENR_SIG$direction, ENR_SIG$ID)) %>%
  arrange(direction, collection, p.adjust)
write_res(ENR_TABLE, "mrS22_aco1_partner_enrichment")

### Manual label fixes for the figure (lower-casing loses acronyms): add pairs as needed
TERM_LABELS <- c(`Tca cycle` = "TCA cycle", `Citrate cycle tca cycle` = "Citrate (TCA) cycle", `Rna localization` = "RNA localization")
ENR_TOP <- ENR_SIG %>% group_by(direction) %>% slice_min(p.adjust, n = 6, with_ties = FALSE) %>% ungroup() %>%
  left_join(GSEA_SLIM, by = c("collection", "ID")) %>%
  mutate(term = clean_term(ID), term = ifelse(term %in% names(TERM_LABELS), TERM_LABELS[term], term),
         tag = c(`GO BP` = "GO", Reactome = "R", KEGG = "K")[collection],
         label = sprintf("%s [%s]", term, tag))

cat("Significant terms (FDR < 0.05) before / after pruning:\n")
print(ENR %>% filter(p.adjust < 0.05) %>% count(direction, collection, name = "significant"))
print(count(ENR_SIG, direction, name = "after_pruning"))
ENR_TOP %>% transmute(direction, collection, term, Count, fold = round(fold_enrichment, 2),
                      FDR = signif(p.adjust, 2), GSEA_NES = round(gsea_NES, 2), GSEA_FDR = signif(gsea_FDR, 2)) %>%
  kable(caption = "Top over-representation terms (ORA)")

### GSEA: prune redundant terms on leading-edge genes, keep up to 6 per direction
GSEA_SIG <- GSEA_RES %>% filter(gsea_FDR < 0.05) %>%
  mutate(direction = ifelse(gsea_NES > 0, "positive", "negative"),
         geneID = core_enrichment, p.adjust = gsea_FDR, pvalue = gsea_FDR) %>%
  group_by(direction) %>% group_modify(~ prune_terms(as.data.frame(.x))) %>% ungroup()
GSEA_TOP <- GSEA_SIG %>% group_by(direction) %>% slice_min(gsea_FDR, n = 6, with_ties = FALSE) %>% ungroup() %>%
  mutate(term = clean_term(ID), term = ifelse(term %in% names(TERM_LABELS), TERM_LABELS[term], term),
         tag = c(`GO BP` = "GO", Reactome = "R", KEGG = "K")[collection],
         label = sprintf("%s [%s]", term, tag))
GSEA_TABLE <- GSEA_RES %>% mutate(term = clean_term(ID),
  kept_after_pruning = paste(collection, ID) %in% paste(GSEA_SIG$collection, GSEA_SIG$ID)) %>%
  arrange(gsea_FDR)
write_res(GSEA_TABLE, "mrS23_aco1_partner_gsea")
cat("GSEA terms FDR < 0.05 before / after pruning:\n")
print(GSEA_RES %>% filter(gsea_FDR < 0.05) %>% count(direction = ifelse(gsea_NES > 0, "positive", "negative")))
print(count(GSEA_SIG, direction))
GSEA_TOP %>% transmute(direction, collection, term, set_size, NES = round(gsea_NES, 2), FDR = signif(gsea_FDR, 2)) %>%
  kable(caption = "GSEA terms shown in Figure S5B")
```

## 8.3 Figure 4 and Figure S5

```{r fig5}
#| label: fig-5
#| eval: !expr HAS_PARTNERS
#| fig-width: 7.2
#| fig-height: 7.4
#| fig-cap: "Donor-level co-variation beyond pseudoprogression. (A) Panel × panel partial Spearman rho: below the diagonal unadjusted, above the diagonal adjusted for CPS, covariates and hidden factors; dots, adjusted FDR < 0.05 and |rho| >= 0.2. (B) Adjusted against unadjusted rho for the 300 panel pairs; red, retained. (C) Panel pairs in tier 1 and the main ACO1 links; line width, |rho|; dashed, ACO1 links that are not tier 1. (D) Genome-wide partners of astrocytic ACO1."
  # ---- A: raw (lower) and adjusted (upper) triangles --------------------------
  pos <- setNames(seq_along(PP_GENES), PP_GENES)
  tri <- bind_rows(
    PAIRS %>% transmute(x = pos[gene2], y = pos[gene1], rho = rho_adjusted, mark = retained),   # upper
    PAIRS %>% transmute(x = pos[gene1], y = pos[gene2], rho = rho_unadjusted, mark = FALSE))   # lower
  grp_breaks <- GENE_GROUP %>% filter(gene %in% PP_GENES) %>% mutate(p = pos[gene]) %>%
    group_by(group) %>% summarise(lo = min(p), .groups = "drop") %>% filter(lo > 1) %>% pull(lo) - 0.5
  n <- length(PP_GENES)
  p5a <- ggplot(tri, aes(x, y, fill = rho)) + geom_tile(colour = "white", linewidth = 0.25) +
    geom_point(data = filter(tri, mark), size = 0.55, colour = INK) +
    geom_vline(xintercept = grp_breaks, linewidth = 0.25, colour = MUTED) +
    geom_hline(yintercept = grp_breaks, linewidth = 0.25, colour = MUTED) +
    annotate("segment", x = 0.5, y = 0.5, xend = n + 0.5, yend = n + 0.5, linewidth = 0.25, colour = MUTED) +
    scale_x_continuous(breaks = pos, labels = PP_GENES, expand = c(0, 0)) +
    scale_y_reverse(breaks = pos, labels = PP_GENES, expand = c(0, 0)) +
    scale_fill_gradient2(low = "#2166AC", mid = "white", high = ACCENT, midpoint = 0, limits = c(-0.6, 0.6),
                         oob = squish, name = expression("partial " * rho), breaks = c(-0.5, 0, 0.5)) +
    coord_fixed() + labs(x = NULL, y = NULL, title = "lower triangle: unadjusted    upper triangle: adjusted") + theme_ink +
    theme(axis.line = element_blank(), axis.ticks = element_blank(),
          axis.text.x = element_text(angle = 90, hjust = 1, vjust = 0.5, face = "italic", size = 5.5),
          axis.text.y = element_text(face = "italic", size = 5.5), legend.position = "bottom",
          legend.key.height = unit(4, "pt"), legend.key.width = unit(14, "pt"), legend.title = element_text(size = 7),
          legend.margin = margin(0, 0, 0, 0), plot.title = element_text(size = 6.5, colour = MUTED, hjust = 0.5))

  # ---- B: adjusted against unadjusted -----------------------------------------
  lab_pairs <- c("MDH1/SUCLG1", "ACACA/FASN", "ACLY/FASN", "FH/MDH1", "IDH2/MDH1", "ACO1/CS",
                 "ACO1/GLUD1", "FH/GLUD1", "ACLY/GLUD1", "PC/PDHA1", "GLUD1/OGDH")
  pb <- PAIRS %>% mutate(lab = paste(pmin(gene1, gene2), pmax(gene1, gene2), sep = "/"))
  pbl <- filter(pb, lab %in% lab_pairs)
  p5b <- ggplot(pb, aes(rho_unadjusted, rho_adjusted)) +
    geom_abline(linewidth = 0.25, colour = MUTED, linetype = "22") + zero_line("x") + zero_line("y") +
    geom_point(aes(colour = retained), size = 1, stroke = 0, alpha = 0.9) +
    scale_colour_manual(values = c(`FALSE` = "grey70", `TRUE` = ACCENT)) +
    coord_equal(xlim = c(-0.62, 0.62), ylim = c(-0.62, 0.62)) +
    labs(x = expression("Unadjusted " * rho), y = expression("Adjusted partial " * rho)) + theme_ink +
    theme(axis.text.x = element_text(size = 6.5), axis.text.y = element_text(size = 6.5))
  p5b <- p5b + if (has_repel) ggrepel::geom_text_repel(data = pbl, aes(label = lab), size = 2, colour = INK,
                     segment.size = 0.2, segment.colour = MUTED, min.segment.length = 0, box.padding = 0.25,
                     max.overlaps = Inf, seed = 1) else
    geom_text(data = pbl, aes(label = lab), size = 2, colour = INK, vjust = -0.6)

  # ---- C: modules (tier-1 panel pairs and the main ACO1 links) ----------------
  aco1_links <- ACO1_PART %>% filter(gene %in% c("GOT1", "MDH1", "FBXL5", "CS")) %>%
    transmute(from = "ACO1", to = gene, rho = rho_meta, tier1 = tier %in% "1 specific")
  edges <- bind_rows(PAIRS %>% filter(tier == "1 specific") %>%
                       transmute(from = gene1, to = gene2, rho = rho_adjusted, tier1 = TRUE),
                     aco1_links) %>% distinct(from, to, .keep_all = TRUE)
  # extra links to GOT1 from the oxidative module (tier-1 partners of those targets)
  got1 <- PART_ALL %>% filter(gene == "GOT1", target %in% c("MDH1", "SUCLG1", "CS"), tier %in% "1 specific") %>%
    transmute(from = target, to = "GOT1", rho = rho_meta, tier1 = TRUE)
  edges <- bind_rows(edges, got1)
  # fixed layout: oxidative/malate-shuttle module (left), lipogenic module (right), ACO1 (bottom)
  L <- tribble(~node, ~x, ~y,
    "MDH1", 0, 0, "SUCLG1", -1.1, 0.8, "FH", 0, 1.15, "IDH3G", 1.1, 0.8, "IDH2", 1.45, 0,
    "IDH3A", -1.3, -0.2, "PDHA1", 1.2, -0.9, "CS", -1.2, -1.3, "SLC25A11", -2.3, -1.65,
    "ACO2", -2.9, 0.4, "OGDH", -3.2, 1.15, "GLUD1", -3.2, -0.35,
    "ACLY", 3.0, 0.9, "ACACA", 4.1, 0.9, "FASN", 3.55, 0.05, "IDH1", 3.55, -0.8,
    "GOT1", -0.15, -1.68, "ACO1", 0.6, -2.5, "FBXL5", 1.9, -2.5)
  L <- filter(L, node %in% c(edges$from, edges$to))
  E <- edges %>% inner_join(L, by = c(from = "node")) %>% inner_join(L, by = c(to = "node"), suffix = c("", "end")) %>%
    mutate(sign = ifelse(rho > 0, "pos", "neg"))
  nodes <- L %>% mutate(panel = node %in% PP_GENES, aco1 = node == "ACO1")
  mods <- tribble(~x, ~y, ~lab,
    -1.0, 1.75, "Oxidative / malate shuttle", 3.55, 1.75, "Lipogenic (SREBP targets)", 0.6, -3.0, "ACO1 and its partners")
  p5c <- ggplot() +
    geom_segment(data = E, aes(x, y, xend = xend, yend = yend, linewidth = abs(rho), colour = sign,
                               linetype = tier1), lineend = "round") +
    geom_label(data = nodes, aes(x, y, label = node, fill = aco1, colour = aco1, fontface = ifelse(panel, "bold.italic", "italic")),
               size = 2.2, label.size = 0.2, label.r = unit(2, "pt"), label.padding = unit(1.6, "pt")) +
    geom_text(data = mods, aes(x, y, label = lab), size = 2.3, colour = MUTED, fontface = "italic") +
    scale_linewidth(range = c(0.3, 1.6), limits = c(0.15, 0.5)) +
    scale_colour_manual(values = c(pos = ACCENT, neg = "#2166AC", `FALSE` = INK, `TRUE` = "white")) +
    scale_fill_manual(values = c(`FALSE` = "white", `TRUE` = ACCENT)) +
    scale_linetype_manual(values = c(`TRUE` = "solid", `FALSE` = "22")) +
    coord_cartesian(xlim = c(-3.6, 4.7), ylim = c(-3.15, 1.95), clip = "off") + theme_void(base_size = 8) +
    theme(legend.position = "none", plot.tag = element_text(face = "bold", size = 11), plot.margin = margin(4, 4, 4, 4))

  # ---- D: ACO1 genome-wide volcano --------------------------------------------
  vd <- ACO1_PART %>% filter(is.finite(fdr)) %>%
    mutate(cls = case_when(tier %in% "1 specific" ~ "t1", tier %in% "2 broad axis" ~ "t2", TRUE ~ "ns"),
           y = -log10(pmax(fdr, 1e-20)))
  vlab <- filter(vd, gene %in% c("GOT1", "MDH1", "FBXL5", "NCOA4", "SLC25A37", "CP", "NDUFS1", "ANGPT1",
                                 "OXCT1", "INPP5D", "SLC25A12", "FTH1", "TFRC"))
  n1 <- table(factor(sign(vd$rho_meta[vd$cls == "t1"]), levels = c(-1, 1)))
  p5d <- ggplot(vd, aes(rho_meta, y)) +
    geom_hline(yintercept = -log10(0.05), linewidth = 0.25, colour = MUTED, linetype = "22") +
    geom_vline(xintercept = c(-0.2, 0.2), linewidth = 0.25, colour = MUTED, linetype = "22") +
    geom_point(data = filter(vd, cls == "ns"), colour = "grey85", size = 0.3, stroke = 0) +
    geom_point(data = filter(vd, cls == "t2"), colour = "grey60", size = 0.45, stroke = 0) +
    geom_point(data = filter(vd, cls == "t1"), colour = INK, size = 0.55, stroke = 0) +
    geom_point(data = vlab, colour = ACCENT, size = 1.1, stroke = 0) +
    annotate("text", x = c(-0.55, 0.55), y = 0.4, hjust = c(0, 1), size = 2.1, colour = INK,
             label = c(paste(n1[["-1"]], "tier 1"), paste(n1[["1"]], "tier 1"))) +
    scale_x_continuous(limits = c(-0.55, 0.55)) +
    labs(x = expression("Partial " * rho * " with " * italic(ACO1)), y = expression(-log[10] * " FDR")) + theme_ink
  p5d <- p5d + if (has_repel) ggrepel::geom_text_repel(data = vlab, aes(label = gene), size = 2, colour = INK,
                     fontface = "italic", segment.size = 0.2, segment.colour = MUTED, min.segment.length = 0,
                     box.padding = 0.3, max.overlaps = Inf, seed = 2) else
    geom_text(data = vlab, aes(label = gene), size = 2, vjust = -0.6)

save_fig((p5a | p5b) / (p5c | p5d) + plot_layout(heights = c(1.15, 1), widths = c(1.15, 1)) + plot_annotation(tag_levels = "A"), "MRfig4_donor_modules", 7.2, 7.4)
```

```{r figS5}
#| label: fig-S5
#| eval: !expr HAS_PARTNERS
#| fig-width: 7.2
#| fig-height: 6.4
#| fig-cap: "(A) Median partial rho of predefined gene sets with each panel gene (adjusted model; a panel gene that belongs to a set is left out of it). Dots, Wilcoxon p < 0.05 against all other genes (exploratory). (B) Gene sets shifted towards positive or negative co-variation with astrocytic ACO1 in a preranked gene set enrichment analysis of the partial rho of all genes tested (up to six non-redundant terms per direction, FDR < 0.05; GO, Gene Ontology biological process; R, Reactome; K, KEGG). Point size, genes in the set. Over-representation among tier-1 partners was not significant (Table S23). p values are optimistic because genes within a set co-vary."
### ---- A: predefined gene sets x panel genes ----------------------------------------
gs <- PART_SETS %>% filter(target %in% PP_GENES) %>%
  mutate(target = factor(target, levels = PP_GENES),
         set = sub("^Malate.aspartate", "Malate\u2013aspartate", set),
         set = sub("^Fe.S ", "Fe\u2013S ", set),
         set = sub("^Glutamate.glutamine", "Glutamate\u2013glutamine", set))

ps5a <- ggplot(gs, aes(target, set, fill = median_rho)) +
  geom_tile(colour = "white", linewidth = 0.3) +
  geom_point(data = filter(gs, p < 0.05), size = 0.7, colour = INK) +
  scale_fill_gradient2(low = "#2166AC", mid = "white", high = ACCENT, midpoint = 0,
                       limits = c(-0.25, 0.25), oob = squish, name = expression("median " * rho)) +
  labs(x = NULL, y = NULL) + theme_ink +
  theme(axis.line = element_blank(), axis.ticks = element_blank(),
        axis.text.x = element_text(angle = 90, hjust = 1, vjust = 0.5, face = "italic", size = 7),
        axis.text.y = element_text(size = 7), legend.position = "right",
        legend.key.width = unit(5, "pt"), legend.title = element_text(size = 7),
        legend.text = element_text(size = 6.5))

### ---- B: GSEA, one plot per direction ------------------------------------------------
wrap <- function(x, w = 55) vapply(strwrap(x, w, simplify = FALSE), paste, character(1), collapse = "\n")
pg <- GSEA_TOP %>% mutate(label = sub("^Rna ", "RNA ", label), label = wrap(label))
x_lim <- c(-1, 1) * max(abs(pg$gsea_NES)) * 1.08
size_max <- max(pg$set_size)

gsea_panel <- function(dir, title, col, show_x_title) {
  d <- pg %>% filter(direction == dir) %>% arrange(abs(gsea_NES)) %>%
    mutate(label_f = factor(label, levels = unique(label)))
  if (!nrow(d)) return(NULL)
  ggplot(d, aes(gsea_NES, label_f)) + zero_line("x") +
    geom_segment(aes(x = 0, xend = gsea_NES, yend = label_f), linewidth = 0.35, colour = FAINT) +
    geom_point(aes(size = set_size), colour = col) +
    scale_size_area(max_size = 3.5, limits = c(0, size_max), breaks = c(100, 200, 300, 400), name = "Genes in set", guide = guide_legend(override.aes = list(colour = MUTED))) +
    scale_x_continuous(limits = x_lim) +
    labs(x = if (show_x_title) "Normalized enrichment score (rank-based, all genes)" else NULL,
         y = NULL, subtitle = title) +
    theme_ink +
    theme(axis.text.y = element_text(size = 7, lineheight = 0.85),
          plot.subtitle = element_text(size = 7.5, colour = INK, hjust = 0.5, margin = margin(0, 0, 3, 0)),
          plot.title.position = "panel",
          legend.position = "bottom", legend.key.size = unit(7, "pt"),
          legend.title = element_text(size = 7), legend.text = element_text(size = 6.5),
          legend.margin = margin(0, 0, 0, 0))
}
p_pos <- gsea_panel("positive", expression(bold("Positive co-variation with ") * bolditalic("ACO1")), ACCENT, FALSE)
p_neg <- gsea_panel("negative", expression(bold("Negative co-variation with ") * bolditalic("ACO1")), "#2166AC", TRUE)
n_pos <- sum(pg$direction == "positive"); n_neg <- sum(pg$direction == "negative")
blocks <- Filter(Negate(is.null), list(p_pos, p_neg))
ps5b <- wrap_plots(blocks, ncol = 1, heights = c(n_pos, n_neg)[c(!is.null(p_pos), !is.null(p_neg))]) +
  plot_layout(guides = "collect") & theme(legend.position = "bottom")

### ---- assemble and save ----------------------------------------------------------------
save_fig((ps5a / wrap_elements(full = ps5b) + plot_layout(heights = c(1, 1.8)) +
            plot_annotation(tag_levels = "A")) & theme(plot.tag = element_text(face = "bold", size = 11)),
         "MRfigS5_gene_sets", 7.2, 6.4)
```

## 8.4 Tables S18 to S24

```{r partners-tables}
#| label: partners-tables
#| eval: !expr HAS_PARTNERS
  TS17 <- PAIRS
  TS18 <- PART_OVERVIEW %>% arrange(match(target, PP_GENES))
  TS19 <- PART_ALL %>% filter(tier %in% "1 specific") %>% arrange(match(target, PP_GENES), desc(rho_meta))
  TS20 <- ACO1_PART
  TS21 <- PART_SETS %>% arrange(match(target, PP_GENES), set)
  write_res(TS18, "mrS18_partner_overview"); write_res(TS19, "mrS19_tier1_partners"); write_res(TS21, "mrS21_gene_sets")
  cat("S17:", nrow(TS17), "pairs | S18:", nrow(TS18), "genes | S19:", nrow(TS19), "tier-1 rows | S20:",
      nrow(TS20), "ACO1 partners | S21:", nrow(TS21), "set x gene rows\n")
```

# 9. Key numbers and archiving

The numbers below are the ones that go into the manuscript text. Tables and figures are copied to `results_multiregion/` and `figs_multiregion/` inside the project folder.

## Supplementary tables

Every supplementary table of the manuscript is written here under its manuscript name, into `supplementary_tables/` in the project folder, so the tables cited in the paper come from this render. The comparison against the tables currently in `../manuscript_v03/supplementary_tables/` should show differences only at optimiser precision; the `note` column lists columns that are new in this version.

```{r supp-tables}
#| label: supp-tables
### ---- Table S1: the 26-gene panel ---------------------------------------------------
TS_PANEL <- tibble::tribble(
  ~group, ~gene, ~protein, ~EC, ~compartment, ~function_in_citrate_handling,
  "Plasma-membrane transport", "SLC13A5", "Sodium-coupled citrate transporter (NaCT)", NA, "Plasma membrane", "High-affinity uptake of extracellular citrate",
  "Plasma-membrane transport", "SLC13A2", "Sodium-dependent dicarboxylate transporter 1 (NaDC1)", NA, "Plasma membrane", "Low-affinity uptake of dicarboxylates and citrate",
  "Plasma-membrane transport", "SLC13A3", "Sodium-dependent dicarboxylate transporter 3 (NaDC3)", NA, "Plasma membrane", "Uptake of dicarboxylates such as succinate and alpha-ketoglutarate",
  "Mitochondrial carriers", "SLC25A1", "Mitochondrial citrate carrier (CIC)", NA, "Inner mitochondrial membrane", "Exports citrate to the cytosol in exchange for malate",
  "Mitochondrial carriers", "SLC25A11", "2-Oxoglutarate/malate carrier (OGC)", NA, "Inner mitochondrial membrane", "Exchanges alpha-ketoglutarate for malate; malate-aspartate shuttle",
  "TCA cycle", "CS", "Citrate synthase", "2.3.3.1", "Mitochondrial matrix", "Forms citrate from acetyl-CoA and oxaloacetate",
  "TCA cycle", "ACO2", "Aconitase 2 (mitochondrial aconitase)", "4.2.1.3", "Mitochondrial matrix", "Converts citrate to isocitrate",
  "TCA cycle", "IDH3A", "NAD+-dependent isocitrate dehydrogenase, alpha subunit", "1.1.1.41", "Mitochondrial matrix", "Catalytic subunit; oxidizes isocitrate to alpha-ketoglutarate",
  "TCA cycle", "IDH3B", "NAD+-dependent isocitrate dehydrogenase, beta subunit", "1.1.1.41", "Mitochondrial matrix", "Structural subunit of IDH3",
  "TCA cycle", "IDH3G", "NAD+-dependent isocitrate dehydrogenase, gamma subunit", "1.1.1.41", "Mitochondrial matrix", "Regulatory subunit of IDH3; activated by ADP and citrate",
  "TCA cycle", "OGDH", "2-Oxoglutarate dehydrogenase, E1 subunit", "1.2.4.2", "Mitochondrial matrix", "Oxidizes alpha-ketoglutarate to succinyl-CoA",
  "TCA cycle", "SUCLG1", "Succinyl-CoA ligase, alpha subunit", "6.2.1.4; 6.2.1.5", "Mitochondrial matrix", "Converts succinyl-CoA to succinate",
  "TCA cycle", "SDHA", "Succinate dehydrogenase, flavoprotein subunit", "1.3.5.1", "Inner mitochondrial membrane (complex II)", "Oxidizes succinate to fumarate",
  "TCA cycle", "FH", "Fumarate hydratase", "4.2.1.2", "Mitochondrial matrix; cytosol", "Hydrates fumarate to malate",
  "TCA cycle", "MDH2", "Malate dehydrogenase, mitochondrial", "1.1.1.37", "Mitochondrial matrix", "Regenerates oxaloacetate for citrate synthesis",
  "Cytosolic and NADP+-dependent citrate metabolism", "ACO1", "Aconitase 1 (cytosolic aconitase); iron regulatory protein 1 (IRP1)", "4.2.1.3", "Cytosol", "Converts citrate to isocitrate; without its Fe-S cluster, regulates iron uptake and storage",
  "Cytosolic and NADP+-dependent citrate metabolism", "IDH1", "NADP+-dependent isocitrate dehydrogenase, cytosolic", "1.1.1.42", "Cytosol; peroxisome", "Oxidizes isocitrate to alpha-ketoglutarate, producing NADPH",
  "Cytosolic and NADP+-dependent citrate metabolism", "IDH2", "NADP+-dependent isocitrate dehydrogenase, mitochondrial", "1.1.1.42", "Mitochondrial matrix", "Oxidizes isocitrate to alpha-ketoglutarate, producing NADPH; reverse reaction forms citrate from alpha-ketoglutarate",
  "Cytosolic and NADP+-dependent citrate metabolism", "MDH1", "Malate dehydrogenase, cytosolic", "1.1.1.37", "Cytosol", "Reduces oxaloacetate from ATP-citrate lyase to malate; malate-aspartate shuttle",
  "Lipogenesis", "ACLY", "ATP-citrate lyase", "2.3.3.8", "Cytosol; nucleus", "Cleaves citrate into acetyl-CoA and oxaloacetate",
  "Lipogenesis", "ACACA", "Acetyl-CoA carboxylase 1", "6.4.1.2", "Cytosol", "Forms malonyl-CoA for fatty acid synthesis; allosterically activated by citrate",
  "Lipogenesis", "ACACB", "Acetyl-CoA carboxylase 2", "6.4.1.2", "Outer mitochondrial membrane", "Forms malonyl-CoA that inhibits fatty acid oxidation; activated by citrate",
  "Lipogenesis", "FASN", "Fatty acid synthase", "2.3.1.85", "Cytosol", "Synthesizes palmitate from acetyl-CoA and malonyl-CoA",
  "Anaplerotic and feeder reactions", "PC", "Pyruvate carboxylase", "6.4.1.1", "Mitochondrial matrix", "Forms oxaloacetate from pyruvate; enables net citrate synthesis",
  "Anaplerotic and feeder reactions", "PDHA1", "Pyruvate dehydrogenase E1, alpha subunit", "1.2.4.1", "Mitochondrial matrix", "Supplies acetyl-CoA for citrate synthesis",
  "Anaplerotic and feeder reactions", "GLUD1", "Glutamate dehydrogenase 1", "1.4.1.3", "Mitochondrial matrix", "Converts glutamate to alpha-ketoglutarate, replenishing the TCA cycle")
stopifnot(identical(TS_PANEL$gene, GENES))          # same genes, same order as the analysis

### ---- Table S2: cohort and nuclei by region ----------------------------------
ex1 <- expr %>% filter(gene == genes[1])          # nuclei counts before the >= 10-nuclei pseudobulk filter
TS1 <- donors %>% filter(region %in% regs, !is.na(CPS)) %>% group_by(region) %>%
  summarise(staging_rank = REGION_STAGE[region[1]], donors = n_distinct(donor_id),
            female = sum(Sex == "Female", na.rm = TRUE), APOE4_carriers = sum(APOE4 == "Y", na.rm = TRUE),
            CPS_type = first(cps_type), CPS_min = round(min(CPS), 3), CPS_median = round(median(CPS), 3),
            CPS_max = round(max(CPS), 3), .groups = "drop") %>%
  left_join(ex1 %>% filter(region != "ALL") %>% group_by(region) %>%
              summarise(nuclei = sum(n_cells), astrocyte_nuclei = sum(n_cells[Subclass == "Astrocyte"]), .groups = "drop"),
            by = "region") %>%
  left_join(pb_sub %>% group_by(region) %>% summarise(subclasses = n_distinct(Subclass), .groups = "drop"), by = "region") %>%
  arrange(match(region, REGION_ORDER))
ex_all <- filter(ex1, region == "ALL")
TS1 <- bind_rows(TS1, data.frame(region = "ALL", donors = n_distinct(donors$donor_id[!is.na(donors$CPS)]),
                                 nuclei = sum(ex_all$n_cells), astrocyte_nuclei = sum(ex_all$n_cells[ex_all$Subclass == "Astrocyte"]),
                                 subclasses = n_distinct(pb_sub$Subclass)))

### ---- Table S25: power of the within-region Spearman tests (was main Table 2) -------
md_rho_bw <- function(n, a, power = 0.8)
  uniroot(function(r) atanh(r) - (qnorm(1 - a / 2) + qnorm(power)) * sqrt((1 + r^2 / 2) / (n - 3)), c(1e-6, 0.999))$root
pw_rho <- function(n, a, rho = 0.35) pnorm(atanh(rho) * sqrt(n - 3) - qnorm(1 - a / 2))
TS_POWER <- TS1 %>% filter(region != "ALL") %>% select(region, donors) %>%
  left_join(S1 %>% filter(!is.na(p)) %>% count(region, name = "tests_m"), by = "region") %>%
  mutate(alpha_MTG_threshold = A_MTG,
         min_rho_alpha05_fisher       = md_rho(donors, 0.05),
         min_rho_alpha05_bonett_wright = vapply(donors, md_rho_bw, numeric(1), a = 0.05),
         min_rho_alpha_MTG_threshold  = md_rho(donors, A_MTG),
         min_rho_alpha05_over_m       = md_rho(donors, 0.05 / tests_m),
         power_rho035_alpha05         = pw_rho(donors, 0.05),
         power_rho035_alpha_MTG_threshold = pw_rho(donors, A_MTG)) %>%
  arrange(match(region, REGION_ORDER))

### ---- all supplementary tables under their manuscript names ------------------
SUPP <- list(
  TableS1_gene_panel                 = TS_PANEL,
  TableS2_samples_by_region          = TS1,
  TableS3_cps_assoc_region_subclass  = S1,
  TableS4_lmm_pooled_subclass        = LMM,
  TableS5_meta_analysis_descriptive  = META,
  TableS6_staging_metaregression     = GRAD,
  TableS7_cps_assoc_region_supertype = S2,
  TableS8_stratified_apoe4_sex       = STRAT %>% mutate(stratifier = recode(stratifier, sex = "Sex")) %>%
                                         select(stratifier, region, level, gene, n, rho, p),
  TableS8b_interaction_pooled_lmm    = INTER %>% select(gene, modifier, interaction_estimate = estimate, p),
  TableS9_neuropathology             = NP %>% select(region, measure, gene, n, rho, p),
  TableS10_functional_groups         = FG,
  TableS11_donor_gene_correlations   = GG,
  TableS12_nbglmm_per_region         = NB,
  TableS13_joint_nbglmm              = NBJ,
  TableS14_slc13a5pos_interaction    = POS,
  TableS15_slc13a5_specificity       = SPEC,
  TableS16_allen_gpboost_concordance = GP,
  TableS17_sensitivity_pooled_lmm    = SENS,
  # section 8: donor-level co-variation (NULL, and so skipped, when partner results are absent)
  TableS18_panel_pairs_adjusted      = if (exists("TS17")) TS17,
  TableS19_partner_overview          = if (exists("TS18")) TS18,
  TableS20_tier1_partners_panel      = if (exists("TS19")) TS19,
  TableS21_aco1_partners_genome_wide = if (exists("TS20")) TS20,
  TableS22_gene_sets_panel           = if (exists("TS21")) TS21,
  TableS23_aco1_partner_enrichment   = if (exists("ENR_TABLE")) ENR_TABLE,
  TableS24_aco1_partner_gsea         = if (exists("GSEA_TABLE")) GSEA_TABLE,
  TableS25_power_within_region       = TS_POWER)

SUPP <- SUPP[!vapply(SUPP, is.null, logical(1))]
SUPP_DIR <- file.path(PROJ, "supplementary_tables")
dir.create(SUPP_DIR, showWarnings = FALSE)
for (nm in names(SUPP)) write.csv(SUPP[[nm]], file.path(SUPP_DIR, paste0(nm, ".csv")), row.names = FALSE)

### ---- compare with the tables currently in the manuscript folder -------------
MS_DIR <- file.path(PROJ, "..", "manuscript_final", "supplementary_tables")   # 20 Oct package, old numbering
old_name <- function(nm) {                           # TableS12_x -> TableS11_x; S1 and S25 are new
  k <- as.integer(sub("^TableS(\\d+).*", "\\1", nm))
  paste0("TableS", k - 1, sub("^TableS\\d+", "", nm))
}
cmp_one <- function(nm) {
  new <- as.data.frame(SUPP[[nm]]); f <- file.path(MS_DIR, paste0(old_name(nm), ".csv"))
  if (!file.exists(f)) return(data.frame(table = nm, rows_new = nrow(new), rows_old = NA, max_abs_diff = NA, note = "not in manuscript folder"))
  old <- read.csv(f, check.names = FALSE, stringsAsFactors = FALSE)
  keys <- setdiff(intersect(names(new)[!vapply(new, is.numeric, logical(1))], names(old)), "model")
  num <- setdiff(intersect(names(new)[vapply(new, is.numeric, logical(1))], names(old)), keys)
  if (!length(keys) || !length(num)) return(data.frame(table = nm, rows_new = nrow(new), rows_old = nrow(old), max_abs_diff = NA, note = "no shared key/value columns"))
  new[keys] <- lapply(new[keys], as.character); old[keys] <- lapply(old[keys], as.character)
  m <- inner_join(new[c(keys, num)], old[c(keys, num)], by = keys, suffix = c(".new", ".old"), relationship = "many-to-many")
  d <- vapply(num, function(v) suppressWarnings(max(abs(m[[paste0(v, ".new")]] - m[[paste0(v, ".old")]]), na.rm = TRUE)), numeric(1))
  data.frame(table = nm, rows_new = nrow(new), rows_old = nrow(old), rows_matched = nrow(m),
             max_abs_diff = signif(max(d[is.finite(d)], 0), 2),
             note = paste(setdiff(names(new), names(old)), collapse = " "))
}
if (dir.exists(MS_DIR)) bind_rows(lapply(names(SUPP), cmp_one)) %>% kable(caption = "New tables against the manuscript folder (note: columns added in the new version)")
cat("Wrote", length(SUPP), "tables to", SUPP_DIR, "\n")
```

```{r key-numbers}
#| label: key-numbers
key <- bind_rows(lapply(c("ACO1", "GLUD1", "MDH1", "SLC13A5", "MDH2", "SLC25A1", "ACLY", "FASN"), function(g) {
  m <- META %>% filter(Subclass == "Astrocyte", gene == g, set == "all_regions")
  l <- LMM %>% filter(Subclass == "Astrocyte", gene == g)
  gr <- GRAD %>% filter(Subclass == "Astrocyte", gene == g)
  data.frame(gene = g, pooled_rho = m$pooled_rho[1], CI = sprintf("[%.2f, %.2f]", m$lo[1], m$hi[1]), p_meta = m$p[1],
             I2 = m$I2[1], sig_regions = sprintf("%d/%d", m$n_sig_regions[1], m$k[1]),
             lmm_beta = l$beta_sd_per_cps[1], p_lmm = l$p[1], p_cps_x_region = l$p_cps_x_region[1], p_gradient = gr$p[1])
}))
write_res(key, "mr_key_numbers"); show(key)
dir.create(file.path(PROJ, "results_multiregion"), showWarnings = FALSE)
dir.create(file.path(PROJ, "figs_multiregion"), showWarnings = FALSE)
invisible(file.copy(list.files(RES_DIR, full.names = TRUE), file.path(PROJ, "results_multiregion"), overwrite = TRUE))
invisible(file.copy(list.files(FIG_DIR, full.names = TRUE), file.path(PROJ, "figs_multiregion"), overwrite = TRUE))
cat("Copied", length(list.files(RES_DIR)), "tables and", length(list.files(FIG_DIR)), "figure files to the project folder.\n")
```

```{r session}
#| label: session
#| code-fold: true
sessionInfo()
```
```
