## Supplemental Data 3 for "Astrocytic aconitase 1 (*ACO1*) expression declines with the progression of Alzheimer’s disease neuropathology across ten regions of the human cerebral cortex": Supplementary_File_2_power_calculations.py

```
"""Supplementary File 2. Power calculations for the SEA-AD multiregion ACO1 manuscript.

Inputs (current numbering): Supplementary Tables S3 (within-region tests), S4 (pooled LMM),
S5 (random-effects meta-analysis) and S6 (staging meta-regression). They are read from the CSV files
written by Supplementary File 1 (supplementary_tables/ next to this script or one level up) or,
if those are absent, from the sheets of Supplementary_Tables_S1-S25.xlsx (this folder or one level up).
Requires Python >= 3.9 with numpy, pandas and scipy (and openpyxl to read the workbook).
The within-region power table printed below is Supplementary Table S25.

Within-region Spearman tests: smallest true |rho| detectable with 80% power, two-sided alpha,
  Fisher z:       |rho|min = tanh((z_{1-a/2} + z_{0.80}) / sqrt(n - 3))
  Bonett-Wright:  solve atanh(r) = (z_{1-a/2} + z_{0.80}) * sqrt((1 + r^2/2) / (n - 3))
Alpha levels: 0.05; 0.05/m (m = tests in the region); and the largest raw P with FDR < 0.05 in MTG.
Pooled LMM and meta-regression: minimum detectable effect = (z_{0.975} + z_{0.80}) * SE.
"""
import os
import numpy as np
import pandas as pd
from scipy.stats import norm
from scipy.optimize import brentq

_here = os.path.dirname(os.path.abspath(__file__))
TABLES = {  # sheet in the workbook: CSV written by Supplementary File 1
    "S3": "TableS3_cps_assoc_region_subclass.csv",
    "S4": "TableS4_lmm_pooled_subclass.csv",
    "S5": "TableS5_meta_analysis_descriptive.csv",
    "S6": "TableS6_staging_metaregression.csv",
}

def load_tables():
    for d in (os.path.join(_here, "supplementary_tables"), os.path.join(_here, "..", "supplementary_tables")):
        if all(os.path.isfile(os.path.join(d, f)) for f in TABLES.values()):
            print(f"Reading CSV tables from {os.path.normpath(d)}")
            return {k: pd.read_csv(os.path.join(d, f)) for k, f in TABLES.items()}
    for d in (_here, os.path.join(_here, "..")):
        x = os.path.join(d, "Supplementary_Tables_S1-S25.xlsx")
        if os.path.isfile(x):
            print(f"Reading workbook {os.path.normpath(x)}")
            # each sheet: title in row 1, blank row 2, column names in row 3
            return {k: pd.read_excel(x, sheet_name=k, header=2) for k in TABLES}
    raise SystemExit("Tables not found: put supplementary_tables/ (CSV) or Supplementary_Tables_S1-S25.xlsx "
                     "next to this script or one folder up.")

_t = load_tables()
s_assoc, s_lmm, s_meta, s_grad = _t["S3"], _t["S4"], _t["S5"], _t["S6"]

ZB = norm.ppf(0.80)
def za(a): return norm.ppf(1 - a / 2)
K = za(0.05) + ZB  # 2.80

def md_rho(n, a, bw=False):
    if not bw:
        return np.tanh((za(a) + ZB) / np.sqrt(n - 3))
    return brentq(lambda r: np.arctanh(r) - (za(a) + ZB) * np.sqrt((1 + r * r / 2) / (n - 3)), 1e-6, 0.999)

def crit_rho(n, a):
    return np.tanh(za(a) / np.sqrt(n - 3))

def power(rho, n, a):
    d = np.arctanh(abs(rho)) * np.sqrt(n - 3)
    return norm.cdf(d - za(a)) + norm.cdf(-d - za(a))

m = s_assoc.groupby("region").size()
a_mtg = s_assoc[(s_assoc.region == "MTG") & (s_assoc.FDR < 0.05)].p.max()
print(f"Largest raw P with FDR < 0.05 in MTG: {a_mtg:.4g}")

rows = []
for n, regs in [(84, ["MTG"]), (81, ["MEC"]), (80, ["DFC"]), (43, ["ITG", "STG", "AnG", "V1C"]),
                (41, ["FI"]), (40, ["HIP"]), (34, ["LEC"])]:
    mm = m[regs].max()
    rows.append(dict(donors=n, regions=",".join(regs), tests=f"{m[regs].min()}-{mm}",
                     md_a05=md_rho(n, 0.05), md_a05_bonett_wright=md_rho(n, 0.05, True),
                     md_a_mtg=md_rho(n, a_mtg), md_bonferroni=md_rho(n, 0.05 / mm),
                     crit_rho_bonferroni=crit_rho(n, 0.05 / mm),
                     power_rho035_a05=power(0.35, n, 0.05), power_rho035_a_mtg=power(0.35, n, a_mtg)))
print("\nTable S25 (within-region power)\n", pd.DataFrame(rows).round(3).to_string(index=False))

print("\nPooled LMM, astrocytes: 95% CI and minimum detectable slope (SD per CPS unit)")
for g in ["ACO1", "GLUD1", "MDH1", "SLC13A5", "IDH3G", "MDH2"]:
    r = s_lmm[(s_lmm.Subclass == "Astrocyte") & (s_lmm.gene == g)].iloc[0]
    d = abs(r.beta_sd_per_cps) / r.se
    pw = norm.cdf(d - za(0.05)) + norm.cdf(-d - za(0.05))
    print(f"{g:8s} beta {r.beta_sd_per_cps:6.2f}  CI {r.beta_sd_per_cps - 1.96 * r.se:6.2f} to {r.beta_sd_per_cps + 1.96 * r.se:5.2f}"
          f"  MDE {K * r.se:.2f}  power at own estimate {pw:.2f}")

print("\nStaging meta-regression, astrocytes: minimum detectable slope (Fisher z per rank)")
a5 = s_grad[s_grad.Subclass == "Astrocyte"]
for g in ["ACO1", "GLUD1", "MDH1", "SLC13A5"]:
    se = a5[a5.gene == g].se.iloc[0]
    pr = s_meta[(s_meta.Subclass == "Astrocyte") & (s_meta.gene == g) & (s_meta.set == "all_regions")].pooled_rho.iloc[0]
    d3 = 3 * K * se; zc = np.arctanh(pr)
    print(f"{g:8s} SE {se:.3f}  MDE {K * se:.3f}  over 3 ranks {d3:.2f}; around pooled rho {pr:.2f}: "
          f"{np.tanh(zc - d3 / 2):.2f} to {np.tanh(zc + d3 / 2):.2f}")
print(f"All astrocytic genes: MDE {K * a5.se.min():.3f} to {K * a5.se.max():.3f}")
```
