## Supplemental Data 3 for "Astrocytic aconitase 1 (*ACO1*) expression declines with the progression of Alzheimer’s disease neuropathology across ten regions of the human cerebral cortex": Supplementary_File_3_panel_donor_partners.qmd

````
---
title: "Supplementary File 3: donor-level co-variation of the citrate-handling panel in astrocytes"
subtitle: "Genome-wide partial correlations adjusted for pseudoprogression (CPS), covariates and hidden factors; 26 panel genes, 10 SEA-AD regions"
author: "Hércules Rezende Freitas"
date: today
engine: knitr
format:
  html:
    toc: true
    toc-depth: 3
    toc-location: left
    code-fold: true
    code-summary: "Code"
    code-tools: true
    embed-resources: true
    df-print: kable
    fig-dpi: 130
execute:
  error: true        # a failing chunk is shown in the report but never stops the render
  warning: false
  message: false
params:
  targets: "panel"                    # "panel" = the 26 citrate-handling genes, or e.g. "ACO1,MDH1,GOT1"
  h5ad: ""                            # astrocyte pseudobulk .h5ad; empty = look in input_dir, else download
  cps_csv: ""                         # Global_and_Local_CPS.20260105.csv; empty = look in input_dir, else download
  input_dir: "../../data/partners_input"   # relative to this notebook; files shipped with the package
  work_dir: "~/SEAAD_aco1_partners_work"   # outside cloud-synced folders: cached pseudobulk and result tables
  regions: "all"
  min_nuclei: 10                      # donor x region units with fewer astrocyte nuclei are dropped (as in the paper)
  min_cpm: 1                          # a gene is analysed in a region if CPM >= min_cpm ...
  min_frac_donors: 0.5                # ... in at least this fraction of that region's donors (targets too)
  min_regions: 5                      # meta-analysis only for genes analysed in >= this many regions
  covariates: "sex,age,pmi,log_nuclei,chemistry,rin,depth,intronic,composition"   # adjusted in addition to CPS
  n_pcs: 3                            # hidden factors removed: top principal components of the residuals
  min_abs_rho: 0.2                    # minimum |partial rho| (meta) for a tier-1 or tier-2 partner
  exclude_severely_affected: false
  n_enrich: 200                       # top tier-1 partners per direction sent to Enrichr
  enrichment: true                    # needs internet; skipped silently when Enrichr is unreachable
  chunk_rows: 250
---

## What this analysis asks

For each gene of the citrate-handling panel: across donors, which genes rise
and fall together with it in astrocytes **beyond what pseudoprogression (CPS)
and technical factors explain**? All panel genes are analysed in one run,
because the expensive step (adjusting every gene for CPS, covariates and hidden
factors) does not depend on the target.

Table S11 of the paper gives donor-level correlations among the panel genes
without adjustment: two genes that both change with CPS, or that both follow
RNA quality or astrocyte composition, correlate even if nothing else links
them. This notebook produces the adjusted version (Tables S18 to S24, Figure 4
and Figure S5 of the paper are drawn from its output by Supplementary File 1).

**Data.** The astrocyte pseudobulk released with the SEA-AD Multiregion data
(raw UMI sums for all 36,601 genes, one row per library × astrocyte supertype ×
region), summed into one profile per donor × region, and the continuous
pseudoprogression scores (`Global_and_Local_CPS.20260105.csv`). Both are
shipped with the package in `../../data/partners_input/` (parameter
`input_dir`); if absent there, they are downloaded from the public bucket
`s3://sea-ad-single-cell-profiling/`.

**Method, per region.**

1. Genes kept if CPM ≥ `min_cpm` in ≥ `min_frac_donors` of the region's donors
   (a panel gene below this in a region is not analysed there); median-of-ratios
   normalisation, log2(x + 1).
2. Ranks of every gene are regressed on rank(CPS), donor covariates (sex, age,
   PMI), technical covariates (log nuclei, chemistry, RIN, sequencing depth,
   intronic fraction), astrocyte supertype composition and the top `n_pcs`
   hidden factors (principal components of the residuals). The correlation of
   two genes' residuals is their partial Spearman ρ. ρ without hidden factors
   and unadjusted ρ are kept for comparison.
3. Across regions: random-effects meta-analysis (DerSimonian–Laird) of Fisher z
   for genes analysed in ≥ `min_regions` regions, BH FDR over genes, separately
   for each target.

**Partner tiers** (|ρ| ≥ `min_abs_rho`, same sign in ≥ 2/3 of regions):

* **Tier 1, specific:** FDR < 0.05 with hidden factors removed, and FDR < 0.05
  with the same sign in the donor-averaged check (each donor's standardised
  residuals averaged over regions, one correlation over independent donors).
* **Tier 2, broad axis:** not tier 1, but meets the criteria without hidden
  factors; these genes move with the target along a broad donor-level axis,
  technical or biological.

**Caveats.** Regions share donors, so meta-analytic P values are optimistic
(hence the donor-averaged check). Removing hidden factors can remove real
biology when a gene's partners form a dominant axis (hence tier 2) and can also
induce correlations. Correlation does not establish regulation.

## How to run

```bash
bash Supplementary_File_3_run_partners.sh                              # all 26 panel genes (as in the paper)
bash Supplementary_File_3_run_partners.sh -P targets:ACO1,MDH1,GOT1    # any list of genes
```

R ≥ 4.3 with data.table, Matrix, rhdf5 (Bioconductor), ggplot2 and ggrepel;
enrichR is optional. The report is `Supplementary_File_3_panel_donor_partners.html`; result tables go
to `<work_dir>/results/` (one folder per gene plus panel-level files), which is
the `partners_dir` read by Supplementary File 1.

## Setup

```{r setup}
suppressPackageStartupMessages({
  library(data.table)
  library(Matrix)
  library(rhdf5)
  library(ggplot2)
})
source("Supplementary_File_3_partner_helpers.R")   # plotting theme and Enrichr helper

split_csv <- function(x) trimws(strsplit(x, ",")[[1]])
REGION_ORDER <- c("HIP", "MEC", "LEC", "ITG", "MTG", "STG", "FI", "DFC", "AnG", "V1C")
## Panel in functional-group order (as in the paper)
PANEL <- c("SLC13A5", "SLC13A2", "SLC13A3", "SLC25A1", "SLC25A11",
           "CS", "ACO2", "IDH3A", "IDH3B", "IDH3G", "OGDH", "SUCLG1", "SDHA", "FH", "MDH2",
           "ACO1", "IDH1", "IDH2", "MDH1", "ACLY", "ACACA", "ACACB", "FASN", "PC", "PDHA1", "GLUD1")
TARGETS <- if (params$targets == "panel") PANEL else split_csv(params$targets)
WORK <- path.expand(params$work_dir)
RES <- file.path(WORK, "results")
dir.create(RES, recursive = TRUE, showWarnings = FALSE)
REGIONS <- if (params$regions == "all") REGION_ORDER else intersect(REGION_ORDER, split_csv(params$regions))
COVS <- split_csv(params$covariates)
```

## Input files

The two input files are taken from the parameters when given, otherwise from
`input_dir`; when absent they are downloaded once from the public SEA-AD
bucket. The pseudobulk file is located by listing the bucket, so a change in
folder layout does not break the download. Downloads go to a temporary name
and are renamed only when complete.

```{r inputs}
BUCKET <- "https://sea-ad-single-cell-profiling.s3.amazonaws.com"
CPS_KEY <- "Multiregion_2026/model_outputs/continuous_pseudo-progression_score/Global_and_Local_CPS.20260105.csv"
PB_PATTERN <- "Astrocyte.*RNAseq_final-nuclei_pseudobulked\\.2026-06-22\\.h5ad$"
INPUT_DIR <- normalizePath(path.expand(params$input_dir), mustWork = FALSE)
dir.create(INPUT_DIR, recursive = TRUE, showWarnings = FALSE)

## List bucket keys under a prefix (S3 ListObjectsV2, paginated) and keep those matching a pattern
s3_find <- function(prefix, pattern) {
  keys <- character(); token <- NULL
  repeat {
    u <- paste0(BUCKET, "/?list-type=2&max-keys=1000&prefix=", utils::URLencode(prefix, reserved = TRUE),
                if (!is.null(token)) paste0("&continuation-token=", utils::URLencode(token, reserved = TRUE)) else "")
    x <- paste(readLines(url(u), warn = FALSE), collapse = "")
    keys <- c(keys, regmatches(x, gregexpr("(?<=<Key>)[^<]+(?=</Key>)", x, perl = TRUE))[[1]])
    if (!grepl("<IsTruncated>true</IsTruncated>", x, fixed = TRUE)) break
    token <- regmatches(x, regexpr("(?<=<NextContinuationToken>)[^<]+", x, perl = TRUE))
    if (!length(token)) break
  }
  grep(pattern, keys, value = TRUE)
}
fetch <- function(key) {
  dest <- file.path(INPUT_DIR, basename(key))
  if (!file.exists(dest)) {
    old <- options(timeout = max(3600, getOption("timeout"))); on.exit(options(old))
    cat("Downloading", key, "...\n")
    tmp <- paste0(dest, ".part")
    st <- utils::download.file(paste0(BUCKET, "/", utils::URLencode(key)), tmp, mode = "wb", quiet = TRUE)
    if (st != 0) stop("Download failed: ", key)
    file.rename(tmp, dest)
  }
  dest
}
pick_input <- function(param, local_pattern, key_fun) {
  if (nzchar(param)) { p <- path.expand(param); if (file.exists(p)) return(p); stop("File not found: ", p) }
  hit <- list.files(INPUT_DIR, pattern = local_pattern, full.names = TRUE)
  hit <- hit[!grepl("\\.part$", hit)]
  if (length(hit)) return(hit[1])
  fetch(key_fun())
}
## The pseudobulk file (large) is needed only until the donor x region profiles are cached
get_h5 <- function() pick_input(params$h5ad, PB_PATTERN, function() {
  k <- s3_find("Multiregion_2026/", PB_PATTERN)
  if (!length(k)) stop("Astrocyte pseudobulk file not found in the bucket; download it manually into ", INPUT_DIR)
  k[1]
})
CPS_CSV <- pick_input(params$cps_csv, "^Global_and_Local_CPS\\.20260105\\.csv$", function() CPS_KEY)
cat("CPS:", CPS_CSV, "\n")
cat(length(TARGETS), "targets | regions:", paste(REGIONS, collapse = ", "), "| covariates: CPS +",
    paste(COVS, collapse = ", "), "+", params$n_pcs, "hidden factors\n")
```

## Donor × region pseudobulk

```{r pseudobulk}
## The h5ad holds one row per library x supertype x region (raw UMI sums).
## Here they are summed into one profile per donor x region. /X is a dense
## array, read in blocks of chunk_rows rows: each block (genes x rows) is
## multiplied by a 0/1 matrix (rows x donor-region units), which adds every row
## to its unit. The result is cached, so later runs start here in seconds.
f_pb <- file.path(WORK, "astro_pseudobulk_donor_region_v2.rds")
if (!file.exists(f_pb)) {
  H5 <- get_h5(); cat("Pseudobulk:", H5, "\n")
  kids <- h5ls(H5, recursive = TRUE, datasetinfo = FALSE)
  full <- ifelse(kids$group == "/", paste0("/", kids$name), paste0(kids$group, "/", kids$name))
  n_obs <- length(h5read(H5, paste0("/obs/", h5readAttributes(H5, "/obs")[["_index"]])))
  rd <- function(path) {                 # one obs/var column (plain or categorical); NA if absent
    if (!path %in% full) return(rep(NA, n_obs))
    if (paste0(path, "/codes") %in% full) {
      codes <- as.integer(h5read(H5, paste0(path, "/codes")))
      cats <- as.vector(h5read(H5, paste0(path, "/categories")))
      out <- rep(NA_character_, length(codes)); ok <- codes >= 0
      out[ok] <- as.character(cats[codes[ok] + 1L]); out
    } else as.vector(h5read(H5, path))
  }
  obs <- data.table(region = rd("/obs/Brain Region"), donor_id = rd("/obs/Donor ID"),
                    n_nuclei = rd("/obs/Number of nuclei"), sex = rd("/obs/Sex"),
                    age = rd("/obs/Age at Death"), pmi = rd("/obs/PMI"),
                    chemistry = rd("/obs/method"), severe = rd("/obs/Severely Affected Donor"),
                    supertype = rd("/obs/Supertype"), rin = as.numeric(rd("/obs/RIN")),
                    median_umi = as.numeric(rd("/obs/GEX_Median_UMI_counts_per_cell")),
                    intronic = as.numeric(rd("/obs/GEX_Reads_mapped_confidently_to_intronic_regions")))
  var_index <- h5readAttributes(H5, "/var")[["_index"]]   # name of the gene-name column
  if (is.null(var_index)) var_index <- "_index"
  genes <- make.unique(as.vector(h5read(H5, paste0("/var/", var_index))))
  obs[, unit := paste(region, donor_id, sep = "|")]
  units <- unique(obs$unit)
  ui <- match(obs$unit, units)
  acc <- matrix(0, length(genes), length(units), dimnames = list(genes, units))
  n <- nrow(obs); step <- params$chunk_rows
  t0 <- Sys.time()
  for (s in seq(1, n, by = step)) {
    e <- min(n, s + step - 1)
    # rhdf5 sees the (rows x genes) array transposed: genes x rows
    B <- h5read(H5, "/X", start = c(1, s), count = c(length(genes), e - s + 1))
    I <- sparseMatrix(i = seq_len(e - s + 1), j = ui[s:e], x = 1, dims = c(e - s + 1, length(units)))
    acc <- acc + as.matrix(B %*% I)
    cat(sprintf("\r  rows %d-%d of %d (%.0f s)", s, e, n, as.numeric(difftime(Sys.time(), t0, units = "secs"))),
        file = stderr())
  }
  # per-unit metadata: nuclei summed; chemistry = the one contributing most
  # nuclei; library-quality metrics averaged weighting by nuclei
  obs[, n_nuclei := as.numeric(n_nuclei)]
  meta <- obs[, .(region = region[1], donor_id = donor_id[1], n_nuclei = sum(n_nuclei),
                  sex = sex[1], age = age[1], pmi = pmi[1], severe = severe[1],
                  chemistry = chemistry[which.max(n_nuclei)],
                  rin = weighted.mean(rin, n_nuclei, na.rm = TRUE),
                  depth = log10(weighted.mean(median_umi, n_nuclei, na.rm = TRUE)),
                  intronic = weighted.mean(intronic, n_nuclei, na.rm = TRUE)), by = unit]
  # astrocyte supertype composition: fraction of the unit's nuclei in each supertype
  comp <- dcast(obs[, .(n = sum(n_nuclei)), by = .(unit, supertype)], unit ~ supertype,
                value.var = "n", fill = 0)
  cc <- setdiff(names(comp), "unit")
  comp[, (cc) := lapply(.SD, function(x) x / rowSums(comp[, ..cc])), .SDcols = cc]
  setnames(comp, cc, paste0("frac_", make.names(cc)))
  meta <- merge(meta, comp, by = "unit")
  meta <- meta[match(units, unit)]
  saveRDS(list(counts = acc, meta = meta), paste0(f_pb, ".part"))
  file.rename(paste0(f_pb, ".part"), f_pb)
}
PB <- readRDS(f_pb)
missing_targets <- setdiff(TARGETS, rownames(PB$counts))
if (length(missing_targets)) cat("Not in the data:", paste(missing_targets, collapse = ", "), "\n")
TARGETS <- intersect(TARGETS, rownames(PB$counts))
# numeric covariates may be stored as text in some files
PB$meta[, `:=`(age = suppressWarnings(as.numeric(as.character(age))),
               pmi = suppressWarnings(as.numeric(as.character(pmi))),
               n_nuclei = as.numeric(as.character(n_nuclei)))]

## CPS per donor x region: region-Local CPS when available, else Global (as in the paper)
cps <- fread(CPS_CSV)
cps <- cps[, .(donor_id = `Donor ID`, region = `Brain Region`, CPS_Local, CPS_Global)]
glob <- cps[!is.na(CPS_Global), .(CPS_Global = CPS_Global[1]), by = donor_id]
meta <- merge(PB$meta, cps[, .(donor_id, region, CPS_Local)], by = c("donor_id", "region"), all.x = TRUE)
meta <- merge(meta, glob, by = "donor_id", all.x = TRUE)
meta[, CPS := fcoalesce(CPS_Local, CPS_Global)]
meta <- meta[match(PB$meta$unit, unit)]
meta[, keep := !is.na(CPS) & n_nuclei >= params$min_nuclei & region %in% REGIONS]
if (isTRUE(params$exclude_severely_affected)) meta[severe %in% c("Y", "Yes", "TRUE"), keep := FALSE]
meta[(keep), .(donors = .N, nuclei_median = median(n_nuclei), cps_type = if (all(is.na(CPS_Local))) "Global" else "Local"),
     by = region][order(match(region, REGION_ORDER))]
```

## Partial correlations, region by region

```{r partial}
## For each region (all targets at once):
##   E   log2 normalised expression of the genes passing the expression filter
##   Rk  ranks of every gene across donors (donors x genes)
##   X0  design: intercept, rank(CPS), covariates (dropped when constant)
##   X   X0 + top n_pcs hidden factors
##   residuals of Rk on X (and on X0, and on the intercept only = raw)
##   partial rho of target t with gene g = correlation of their residuals
build_design <- function(m, covs) {
  d <- data.frame(cps = rank(m$CPS))
  if ("sex" %in% covs && uniqueN(m$sex) > 1) d$sex <- factor(m$sex)
  if ("age" %in% covs && isTRUE(sd(m$age, na.rm = TRUE) > 0))
    d$age <- fifelse(is.na(m$age), median(m$age, na.rm = TRUE), m$age)
  if ("pmi" %in% covs && isTRUE(sd(m$pmi, na.rm = TRUE) > 0))
    d$pmi <- fifelse(is.na(m$pmi), median(m$pmi, na.rm = TRUE), m$pmi)
  if ("log_nuclei" %in% covs) d$log_nuclei <- log10(m$n_nuclei)
  if ("chemistry" %in% covs && uniqueN(m$chemistry) > 1) d$chemistry <- factor(m$chemistry)
  for (v in intersect(c("rin", "depth", "intronic"), covs))   # skipped when absent or constant
    if (isTRUE(sd(m[[v]], na.rm = TRUE) > 0)) d[[v]] <- fifelse(is.na(m[[v]]), median(m[[v]], na.rm = TRUE), m[[v]])
  if ("composition" %in% covs) {
    # supertype fractions; the most abundant supertype is the reference (left out),
    # and rare supertypes (mean < 2 %) are skipped to avoid unstable estimates
    fr <- grep("^frac_", names(m), value = TRUE)
    fr <- fr[colMeans(as.data.frame(m)[, fr, drop = FALSE]) >= 0.02]
    fr <- setdiff(fr, fr[which.max(colMeans(as.data.frame(m)[, fr, drop = FALSE]))])
    for (v in fr) if (isTRUE(sd(m[[v]]) > 0)) d[[v]] <- m[[v]]
  }
  model.matrix(~ ., d)
}
## Hidden factors: top principal components of all genes' residual ranks
add_pcs <- function(X, Rk, n_pcs) {
  if (n_pcs < 1) return(X)
  R0 <- qr.resid(qr(X), Rk)
  R0 <- R0[, apply(R0, 2, sd) > 0, drop = FALSE]
  cbind(X, prcomp(R0, center = TRUE, scale. = TRUE, rank. = n_pcs)$x)
}
## Correlations of the target columns with every column, plus t-test p and Fisher z
cor_block <- function(Rres, tg, k) {
  r <- cor(Rres[, tg, drop = FALSE], Rres)           # targets x genes
  n <- nrow(Rres); df <- n - 2 - k
  list(r = r, p = 2 * pt(-abs(r * sqrt(df / pmax(1 - r^2, 1e-12))), df),
       z = atanh(pmin(pmax(r, -0.9999), 0.9999)), se = 1 / sqrt(max(n - 3 - k, 1)))
}
long_of <- function(M, name) {                       # targets x genes matrix -> long table
  d <- as.data.table(as.table(M)); setnames(d, c("target", "gene", name)); d
}

by_region <- list(); resid_std <- list(); diag_rows <- list(); target_cps <- list()
for (reg in REGIONS) {
  m <- meta[(keep) & region == reg]
  if (nrow(m) < 15) { cat("skip", reg, "(", nrow(m), "donors)\n"); next }
  C <- PB$counts[, m$unit, drop = FALSE]
  cpm <- t(t(C) / colSums(C)) * 1e6
  ok <- rowMeans(cpm >= params$min_cpm) >= params$min_frac_donors
  Ck <- C[ok, , drop = FALSE]
  pos <- rowSums(Ck == 0) == 0
  lg <- log(Ck[pos, , drop = FALSE])
  sf <- exp(apply(lg - rowMeans(lg), 2, median))       # median-of-ratios size factors
  E <- log2(t(t(Ck) / sf) / mean(colSums(Ck) / sf) * 1e6 + 1)
  Rk <- apply(t(E), 2, rank)
  tg <- intersect(TARGETS, colnames(Rk))                # targets expressed in this region
  if (!length(tg)) next
  X0 <- build_design(m, COVS)
  X  <- add_pcs(X0, Rk, params$n_pcs)
  R1 <- qr.resid(qr(X), Rk); R0 <- qr.resid(qr(X0), Rk); Rr <- scale(Rk, scale = FALSE)
  a1 <- cor_block(R1, tg, ncol(X) - 1); a0 <- cor_block(R0, tg, ncol(X0) - 1)
  ar <- cor(Rr[, tg, drop = FALSE], Rr)
  d <- long_of(a1$r, "rho_partial")
  d[, `:=`(p_partial = as.vector(a1$p), z = as.vector(a1$z), se = a1$se,
           rho_no_pcs = as.vector(a0$r), z0 = as.vector(a0$z), se0 = a0$se,
           rho_raw = as.vector(ar), region = reg, n_donors = nrow(m))]
  by_region[[reg]] <- d[as.character(target) != as.character(gene)]
  target_cps[[reg]] <- data.table(region = reg, target = tg,
                                  rho_target_cps = as.vector(cor(Rk[, tg, drop = FALSE], rank(m$CPS))))
  # diagnostics: target residuals (no hidden factors) vs hidden factors and quality metrics
  pcs <- if (params$n_pcs > 0) X[, (ncol(X) - params$n_pcs + 1):ncol(X), drop = FALSE] else NULL
  qm <- c("rin", "depth", "intronic", grep("^frac_", names(m), value = TRUE))
  Q <- cbind(pcs, sapply(qm, function(v) rank(m[[v]], na.last = "keep")))
  if (!is.null(pcs)) colnames(Q)[seq_len(ncol(pcs))] <- paste0("hidden factor ", seq_len(ncol(pcs)))
  dq <- suppressWarnings(cor(R0[, tg, drop = FALSE], Q, use = "pairwise.complete.obs"))
  diag_rows[[reg]] <- long_of(dq, "rho")[, region := reg]
  # standardised residuals per donor (for the donor-averaged check)
  S <- scale(R1); rownames(S) <- m$donor_id
  resid_std[[reg]] <- S
  cat(sprintf("%s: %d donors, %d genes, %d targets\n", reg, nrow(m), ncol(Rk), length(tg)))
}
BR <- rbindlist(by_region)
BR[, `:=`(target = as.character(target), gene = as.character(gene))]
saveRDS(BR, file.path(RES, "partners_by_region_all_targets.rds"))   # compressed, all targets
TC <- rbindlist(target_cps)
```

## Meta-analysis across regions

```{r meta}
## Random-effects (DerSimonian-Laird) meta-analysis of Fisher z, for every
## target x gene pair at once (vectorised with data.table sums).
dl <- function(D, zc, sec, rc) {
  D <- D[, .(target, gene, z = get(zc), se = get(sec), rho = get(rc))]
  D[, w := 1 / se^2]
  A <- D[, .(k = .N, sw = sum(w), swz = sum(w * z), swz2 = sum(w * z^2), sw2 = sum(w^2),
             pos = sum(rho > 0), neg = sum(rho < 0)), by = .(target, gene)]
  A[, Q := swz2 - swz^2 / sw]
  A[, tau2 := pmax(0, (Q - (k - 1)) / (sw - sw2 / sw))]
  D <- merge(D, A[, .(target, gene, tau2)], by = c("target", "gene"))
  B <- D[, .(swr = sum(1 / (se^2 + tau2)), swrz = sum(z / (se^2 + tau2))), by = .(target, gene)]
  A <- merge(A, B, by = c("target", "gene"))
  A[, `:=`(zr = swrz / swr, ser = 1 / sqrt(swr))]
  A[, .(target, gene, k, rho = tanh(zr), p = 2 * pnorm(-abs(zr / ser)),
        I2 = round(100 * fifelse(Q > 0, pmax(0, (Q - (k - 1)) / Q), 0)), same_sign = pmax(pos, neg))]
}
M1 <- dl(BR, "z", "se", "rho_partial");    setnames(M1, c("rho", "p"), c("rho_meta", "p_meta"))
M0 <- dl(BR, "z0", "se0", "rho_no_pcs");   setnames(M0, c("rho", "p", "I2", "same_sign", "k"),
                                        c("rho_meta_no_pcs", "p_meta_no_pcs", "I2_no_pcs", "same_sign_no_pcs", "k0"))
MA <- merge(M1, M0, by = c("target", "gene"))
MA <- merge(MA, BR[, .(rho_raw_mean = mean(rho_raw)), by = .(target, gene)], by = c("target", "gene"))
MA <- MA[k >= params$min_regions]
MA[, fdr := p.adjust(p_meta, "BH"), by = target]
MA[, fdr_no_pcs := p.adjust(p_meta_no_pcs, "BH"), by = target]

## Donor-averaged check: each donor's standardised residuals averaged over the
## regions where measured, then one correlation per target x gene over donors.
genes_needed <- unique(c(TARGETS, MA$gene))
long <- rbindlist(lapply(names(resid_std), function(r) {
  S <- resid_std[[r]][, intersect(colnames(resid_std[[r]]), genes_needed), drop = FALSE]
  data.table(donor = rownames(S), S)
}), fill = TRUE)
avg <- long[, lapply(.SD, mean, na.rm = TRUE), by = donor]
A <- as.matrix(avg[, -1]); A[is.nan(A)] <- NA
tg_all <- intersect(TARGETS, colnames(A))
DA <- rbindlist(lapply(tg_all, function(t) {
  ok_t <- !is.na(A[, t])
  r <- suppressWarnings(as.vector(cor(A[ok_t, t], A[ok_t, ], use = "pairwise.complete.obs")))
  n <- colSums(!is.na(A[ok_t, , drop = FALSE]))
  data.table(target = t, gene = colnames(A), rho_donor_avg = r,
             p_donor_avg = 2 * pt(-abs(r * sqrt((n - 2) / pmax(1 - r^2, 1e-12))), pmax(n - 2, 1)))
}))
MA <- merge(MA, DA, by = c("target", "gene"), all.x = TRUE)
MA[, fdr_donor_avg := p.adjust(p_donor_avg, "BH"), by = target]

## Tiers (see "What this analysis asks")
MA[, robust := fcoalesce(fdr < 0.05 & fdr_donor_avg < 0.05 & sign(rho_meta) == sign(rho_donor_avg) &
                         same_sign >= ceiling(2 * k / 3) & abs(rho_meta) >= params$min_abs_rho, FALSE)]
MA[, broad_axis := !robust & fcoalesce(fdr_no_pcs < 0.05 & abs(rho_meta_no_pcs) >= params$min_abs_rho &
                                       same_sign_no_pcs >= ceiling(2 * k / 3), FALSE)]
MA[, tier := fifelse(robust, "1 specific", fifelse(broad_axis, "2 broad axis", ""))]
setorder(MA, target, p_meta)
for (t in unique(MA$target)) {
  dir.create(file.path(RES, t), showWarnings = FALSE)
  fwrite(MA[target == t], file.path(RES, t, "partners_meta.csv"))
}
fwrite(MA[target %in% TARGETS & gene %in% PANEL], file.path(RES, "panel_x_panel_adjusted.csv"))
cat(nrow(MA), "target x gene pairs meta-analysed\n")
```

## Panel overview

### Summary per panel gene

```{r overview}
## One row per target: regions analysed, its own association with CPS (median
## over regions), partner counts per tier, the strongest tier-1 partners, and how
## strongly its residual variation lines up with a hidden factor (max |rho|).
dg <- rbindlist(diag_rows)
fwrite(dg, file.path(RES, "diagnostics_all_targets.csv"))
setnames(dg, "gene", "factor")
hf <- dg[grepl("^hidden", factor), .(max_hidden = round(max(abs(rho), na.rm = TRUE), 2)), by = target]
top_str <- function(d, s) { d <- d[sign(rho_meta) == s][order(-abs(rho_meta))]
  paste(head(sprintf("%s (%+.2f)", d$gene, d$rho_meta), 5), collapse = ", ") }
OV <- MA[, .(regions = max(k), tier1_pos = sum(robust & rho_meta > 0), tier1_neg = sum(robust & rho_meta < 0),
             tier2 = sum(broad_axis),
             top_positive = top_str(.SD[(robust)], 1), top_negative = top_str(.SD[(robust)], -1)), by = target]
OV <- merge(OV, TC[, .(rho_with_CPS = round(median(rho_target_cps), 2)), by = target], by = "target", all.x = TRUE)
OV <- merge(OV, hf, by = "target", all.x = TRUE)
OV[, target := factor(target, levels = PANEL)]
setorder(OV, target)
setcolorder(OV, c("target", "regions", "rho_with_CPS", "tier1_pos", "tier1_neg", "tier2", "max_hidden"))
fwrite(OV, file.path(RES, "panel_overview.csv"))
not_run <- setdiff(TARGETS, as.character(OV$target))
if (length(not_run)) cat("Below the expression filter in too many regions (not analysed):",
                         paste(not_run, collapse = ", "), "\n")
OV
```

### Panel × panel: raw vs CPS-adjusted (Table S11 revisited)

```{r panel-matrix, fig.width = 11, fig.height = 5.6}
## Left: raw donor-level correlation (mean over regions), as in Table S11.
## Right: partial correlation adjusted for CPS, covariates and hidden factors
## (meta-analysis). Dot = FDR < 0.05. Pairs that fade from left to right
## correlated mainly because both genes change with disease stage or share a
## broad donor axis. Green negative, ink positive.
pp <- MA[target %in% PANEL & gene %in% PANEL]
if (nrow(pp)) {
  ord <- intersect(PANEL, unique(c(pp$target, pp$gene)))
  long2 <- rbind(pp[, .(target, gene, rho = rho_raw_mean, sig = FALSE, panel = "Raw (mean over regions)")],
                 pp[, .(target, gene, rho = rho_meta, sig = fdr < 0.05, panel = "Adjusted for CPS + covariates + hidden factors")])
  long2[, `:=`(target = factor(target, levels = rev(ord)), gene = factor(gene, levels = ord),
               panel = factor(panel, levels = c("Raw (mean over regions)", "Adjusted for CPS + covariates + hidden factors")))]
  ggplot(long2, aes(gene, target, fill = rho)) +
    geom_tile(colour = "white", linewidth = 0.3) +
    geom_point(data = long2[(sig)], size = 0.6, colour = "white") +
    scale_fill_gradient2(low = "#1b7f6a", mid = "#f5f5f5", high = INK, midpoint = 0, limits = c(-0.8, 0.8),
                         oob = scales::squish, name = "rho") +
    facet_wrap(~panel) + coord_equal() +
    labs(title = "Donor-level correlations among panel genes, astrocytes", x = NULL, y = NULL) +
    theme_knk(grid = "none", base_size = 8) +
    theme(axis.text.x = element_text(angle = 90, hjust = 1, vjust = 0.5, face = "italic", colour = INK),
          axis.text.y = element_text(face = "italic", colour = INK), legend.position = "right")
}
```

```{r panel-pairs}
## The panel pairs that remain significant after adjustment (FDR < 0.05),
## each pair once, with the raw value for comparison.
if (nrow(pp)) {
  pr <- pp[fdr < 0.05 & match(target, PANEL) < match(gene, PANEL)]
  pr[order(-abs(rho_meta)), .(pair = paste(target, gene, sep = " - "), rho_raw = round(rho_raw_mean, 2),
                               rho_adjusted = round(rho_meta, 2), fdr = signif(fdr, 2),
                               regions_same_sign = paste0(same_sign, "/", k), tier)]
}
```

### Hypothesis-driven gene sets × panel genes

```{r gene-sets, fig.width = 9, fig.height = 5}
## For each panel gene and each curated set: median partial rho of the set's
## genes, and a Wilcoxon test against all other genes (exploratory: genes are
## not independent). Dot = p < 0.05. Green negative, ink positive.
IRON <- c("FTH1", "FTL", "TFRC", "TFR2", "SLC40A1", "SLC11A2", "CP", "HEPH", "NCOA4", "IREB2",
          "FBXL5", "PCBP1", "PCBP2", "STEAP3", "HMOX1", "HMOX2", "SLC25A37", "SLC25A28")
FES  <- c("NFS1", "ISCU", "FXN", "HSCB", "HSPA9", "GLRX5", "LYRM4", "ISCA1", "ISCA2", "IBA57",
          "NFU1", "BOLA3", "CIAO1", "CIAO2B", "MMS19", "NUBP1", "NUBP2", "CIAPIN1", "CIAO3", "ABCB7")
SETS <- list(
  "Iron handling (IRP targets)" = IRON,
  "Fe-S cluster assembly" = FES,
  "Malate-aspartate shuttle" = c("GOT1", "GOT2", "MDH1", "MDH2", "SLC25A11", "SLC25A12", "SLC25A13"),
  "Glutamate-glutamine cycle" = c("SLC1A2", "SLC1A3", "GLUL", "GLS", "GLUD1", "GLUD2", "SLC38A1", "SLC38A2"),
  "Oxidative stress (NRF2 targets)" = c("NQO1", "HMOX1", "GCLM", "GCLC", "TXNRD1", "SRXN1", "GPX4",
                                        "SOD1", "SOD2", "CAT", "PRDX1", "G6PD"),
  "Complex I" = c("NDUFS1", "NDUFS2", "NDUFS3", "NDUFS7", "NDUFS8", "NDUFV1", "NDUFV2", "NDUFA9", "NDUFB8")
)
GS <- rbindlist(lapply(unique(MA$target), function(t) {
  d <- MA[target == t]
  rbindlist(lapply(names(SETS), function(s) {
    g <- setdiff(intersect(SETS[[s]], d$gene), t)
    if (length(g) < 3) return(NULL)
    data.table(target = t, set = s, n = length(g), median_rho = median(d[gene %in% g]$rho_meta),
               p = wilcox.test(d[gene %in% g]$rho_meta, d[!gene %in% g]$rho_meta)$p.value)
  }))
}))
fwrite(GS, file.path(RES, "gene_sets_all_targets.csv"))
if (nrow(GS)) {
  GS[, `:=`(target = factor(target, levels = rev(intersect(PANEL, unique(target)))),
            set = factor(set, levels = names(SETS)))]
  ggplot(GS, aes(set, target, fill = median_rho)) +
    geom_tile(colour = "white", linewidth = 0.4) +
    geom_point(data = GS[p < 0.05], size = 0.8, colour = "white") +
    scale_fill_gradient2(low = "#1b7f6a", mid = "#f5f5f5", high = INK, midpoint = 0, name = "median rho") +
    labs(title = "Pathway genes: median partial correlation with each panel gene",
         subtitle = "Dot: Wilcoxon p < 0.05 vs all other genes (exploratory)", x = NULL, y = NULL) +
    theme_knk(grid = "none", base_size = 8) +
    theme(axis.text.x = element_text(angle = 30, hjust = 1, colour = INK),
          axis.text.y = element_text(face = "italic", colour = INK), legend.position = "right")
}
```

### Partners shared by several panel genes

```{r shared}
## Genes that are tier-1 partners of at least 3 panel genes: candidates for a
## common donor-level program around the citrate pathway.
sh <- MA[(robust) & target %in% PANEL, .(n_panel_genes = .N,
         panel_genes = paste(sprintf("%s(%+.2f)", target, rho_meta), collapse = ", ")), by = gene][
  n_panel_genes >= 3][order(-n_panel_genes)]
fwrite(sh, file.path(RES, "shared_partners.csv"))
head(sh, 30)
```

## Per gene

```{r per-gene, results = "asis", fig.width = 8, fig.height = 5}
## One tab per panel gene: volcano-type plot (partial rho vs FDR, tier 1 in ink
## / green, tier 2 grey ring), tables of the strongest partners, and Enrichr
## terms for its tier-1 partners (when reachable).
volcano <- function(d, t) {
  d <- copy(d)[, `:=`(y = -log10(pmax(fdr, 1e-30)),
                      cls = fifelse(robust & rho_meta > 0, "pos", fifelse(robust & rho_meta < 0, "neg", "ns")))]
  lab <- unique(rbind(head(d[(robust)][order(-abs(rho_meta))], 14), d[gene %in% PANEL & fdr < 0.05]), by = "gene")
  ggplot(d, aes(rho_meta, y)) +
    geom_vline(xintercept = 0, colour = FAINT, linewidth = 0.4) +
    geom_point(data = d[cls == "ns" & !broad_axis], colour = FAINT, size = 0.45) +
    geom_point(data = d[(broad_axis)], shape = 21, colour = MUTED, size = 0.9, stroke = 0.3) +
    geom_point(data = d[cls != "ns"], aes(colour = cls), size = 1.2) +
    ggrepel::geom_text_repel(data = lab, aes(label = gene), size = 2.5, fontface = "italic", colour = INK,
                             segment.size = 0.2, segment.colour = MUTED, max.overlaps = Inf, seed = 1) +
    scale_colour_manual(values = c(pos = INK, neg = "#1b7f6a"),
                        labels = c(pos = "Tier 1, positive", neg = "Tier 1, negative")) +
    labs(title = sprintf("Donor-level partners of %s (adjusted for CPS)", t),
         subtitle = "Grey rings: tier 2 (broad axis); labelled: strongest tier 1 and significant panel genes",
         x = sprintf("Partial Spearman rho with %s (meta-analysis)", t), y = "-log10 FDR") +
    theme_knk(grid = "none") + theme(axis.line = element_line(colour = FAINT, linewidth = 0.3))
}
fmt <- function(d) knitr::kable(d[, .(gene, rho = round(rho_meta, 2), rho_raw = round(rho_raw_mean, 2),
                                      donor_avg = round(rho_donor_avg, 2), regions = paste0(same_sign, "/", k),
                                      fdr = signif(fdr, 2))], format = "html")
cat("::: {.panel-tabset}\n\n")
for (t in intersect(PANEL, unique(MA$target)) |> c(setdiff(unique(MA$target), PANEL))) {
  d <- MA[target == t]
  cat("#### ", t, "\n\n", sep = "")
  o <- OV[target == t]
  if (nrow(o)) cat(sprintf("Regions analysed: %d. Median rho with CPS: %+.2f. Tier 1: %d positive, %d negative; tier 2: %d.\n\n",
                           o$regions, o$rho_with_CPS, o$tier1_pos, o$tier1_neg, o$tier2))
  print(volcano(d, t))
  cat("\n\n**Strongest tier-1 partners, positive**\n\n"); cat(fmt(head(d[(robust) & rho_meta > 0][order(-rho_meta)], 12)))
  cat("\n\n**Strongest tier-1 partners, negative**\n\n"); cat(fmt(head(d[(robust) & rho_meta < 0][order(rho_meta)], 12)))
  if (isTRUE(params$enrichment)) {
    pos <- head(d[(robust) & rho_meta > 0][order(-rho_meta)]$gene, params$n_enrich)
    neg <- head(d[(robust) & rho_meta < 0][order(rho_meta)]$gene, params$n_enrich)
    E <- run_enrichment(list(low = pos, high = neg))
    if (!is.null(E) && nrow(E)) {
      E[, direction := fifelse(group == "low", "positive", "negative")]
      fwrite(E, file.path(RES, t, "enrichment.csv"))
      e <- E[order(Adjusted.P.value)][!duplicated(paste(direction, Genes))][, head(.SD, 5), by = direction]
      cat("\n\n**Enrichr, top terms (adjusted P < 0.05)**\n\n")
      cat(knitr::kable(e[, .(direction, term = Term, genes = n_genes, adj_p = signif(Adjusted.P.value, 2))], format = "html"))
    } else cat("\n\n*Enrichr: no term with adjusted P < 0.05, or not reachable.*\n\n")
  }
  cat("\n\n")
}
cat(":::\n")
```

## Session

```{r session}
sessionInfo()
```
````
