## Supplemental Data 3 for "Astrocytic aconitase 1 (*ACO1*) expression declines with the progression of Alzheimer’s disease neuropathology across ten regions of the human cerebral cortex": Supplementary_File_3_partner_helpers.R

```
## =============================================================================
## Supplementary_File_3_partner_helpers.R -- plotting theme and Enrichr helper for Supplementary_File_3_panel_donor_partners.qmd
## (Supplementary File 3). Extracted from the authors' plotting library; only the
## parts used by the co-variation notebook are kept.
## Required: data.table, ggplot2. Optional: enrichR (needs internet).
## =============================================================================
suppressPackageStartupMessages({
  library(data.table)
  library(ggplot2)
})

## ---- Palette and theme -----------------------------------------------------------
## Group colours: categorical slots validated with the dataviz checker
## (CVD separation dE 29, normal-vision dE 35, contrast >= 3:1 on white).
GROUP_COLS   <- c(low = "#6250d6", high = "#eb6834")
GROUP_LABELS <- c(low = "Low CPS", high = "High CPS")
INK   <- "#2b2b2b"   # text and emphasised marks
MUTED <- "#7a7a7a"   # secondary text, guides
FAINT <- "#d9d9d9"   # background data (non-significant genes, context edges)

## theme_knk(): minimal theme. Only faint major gridlines on the value axis
## (set with `grid`), no panel border, no background, left-aligned titles.
theme_knk <- function(base_size = 9, grid = c("x", "y", "none")) {
  grid <- match.arg(grid)
  t <- theme_minimal(base_size = base_size) +
    theme(
      text = element_text(colour = INK),
      axis.text = element_text(colour = MUTED, size = rel(0.9)),
      axis.title = element_text(colour = MUTED, size = rel(0.95)),
      panel.grid = element_blank(),
      plot.title = element_text(face = "bold", size = rel(1.1), hjust = 0),
      plot.title.position = "plot",
      plot.subtitle = element_text(colour = MUTED, size = rel(0.9), hjust = 0),
      plot.caption = element_text(colour = MUTED, size = rel(0.8), hjust = 0),
      plot.caption.position = "plot",
      legend.position = "top", legend.justification = "left",
      legend.title = element_blank(), legend.key.size = unit(8, "pt"),
      legend.margin = margin(0, 0, 0, 0), legend.box.margin = margin(-4, 0, -4, -4),
      strip.text = element_text(face = "bold", hjust = 0, colour = INK),
      plot.margin = margin(6, 8, 6, 6)
    )
  if (grid == "x") t <- t + theme(panel.grid.major.x = element_line(colour = "#ececec", linewidth = 0.3))
  if (grid == "y") t <- t + theme(panel.grid.major.y = element_line(colour = "#ececec", linewidth = 0.3))
  t
}

## ---- F. Enrichment of the perturbed genes (Enrichr; needs internet) -----------------
## genes_by_group: named list (low, high) of perturbed genes. Returns a table of
## terms with adjusted P < fdr, or NULL when Enrichr cannot be reached. Libraries
## follow plotKO(), in their current versions.
ENRICHR_LIBS <- c("GO_Biological_Process_2025", "Reactome_Pathways_2024", "KEGG_2021_Human",
                  "WikiPathways_2024_Human")
run_enrichment <- function(genes_by_group, fdr = 0.05, libs = ENRICHR_LIBS) {
  if (!requireNamespace("enrichR", quietly = TRUE)) return(NULL)
  op <- options(enrichR.base.address = "https://maayanlab.cloud/Enrichr/", enrichR.live = TRUE,
                enrichR.quiet = TRUE); on.exit(options(op))
  avail <- tryCatch(enrichR::listEnrichrDbs()$libraryName, error = function(e) NULL)
  if (is.null(avail)) return(NULL)
  # use the newest available version of each library family
  pick <- vapply(sub("_[0-9]{4}.*$", "", libs), function(f) {
    hits <- sort(grep(paste0("^", f, "_[0-9]{4}"), avail, value = TRUE), decreasing = TRUE)
    if (length(hits)) hits[1] else NA_character_ }, "")
  pick <- unique(na.omit(pick))
  out <- rbindlist(lapply(names(genes_by_group), function(g) {
    gg <- genes_by_group[[g]]
    if (length(gg) < 3) return(NULL)
    E <- tryCatch(suppressMessages(enrichR::enrichr(gg, pick)), error = function(e) NULL)
    if (is.null(E)) return(NULL)
    rbindlist(lapply(names(E), function(l) if (NROW(E[[l]])) data.table(group = g, library = l, E[[l]])),
              fill = TRUE)
  }), fill = TRUE)
  if (!nrow(out)) return(NULL)
  out <- out[Adjusted.P.value < fdr]
  if (!nrow(out)) return(out)
  out[, n_genes := lengths(strsplit(Genes, ";"))]
  out[, Term := sub(" \\(GO:[0-9]+\\)$| R-HSA-[0-9]+$| WP[0-9]+$", "", Term)]
  out[]
}

## Dot matrix: terms (rows) x CPS group (columns). Dot area = number of perturbed
```
