## Supplemental Data 3 for "Astrocytic aconitase 1 (*ACO1*) expression declines with the progression of Alzheimer’s disease neuropathology across ten regions of the human cerebral cortex": Supplementary_File_3_run_partners.sh

```
#!/usr/bin/env bash
# Supplementary_File_3_run_partners.sh -- Supplementary File 3: donor-level co-variation of the panel genes.
#   bash Supplementary_File_3_run_partners.sh                                   # all 26 panel genes (as in the paper)
#   bash Supplementary_File_3_run_partners.sh -P targets:ACO1,MDH1,GOT1         # any list of genes
#   bash Supplementary_File_3_run_partners.sh -P h5ad:/path/to/pseudobulk.h5ad -P cps_csv:/path/to/Global_and_Local_CPS.20260105.csv
# Safe to re-run: the donor x region pseudobulk is cached in the work folder.
set -uo pipefail
cd "$(dirname "$0")"
mkdir -p render_logs
LOG="render_logs/render_$(date +%Y%m%d_%H%M).log"
echo "Rendering Supplementary_File_3_panel_donor_partners.qmd -- full log in $LOG"
KEEP_AWAKE=""; command -v caffeinate >/dev/null 2>&1 && KEEP_AWAKE="caffeinate -ims"
$KEEP_AWAKE quarto render Supplementary_File_3_panel_donor_partners.qmd "$@" >>"$LOG" 2>&1 \
  && echo "Finished. Open Supplementary_File_3_panel_donor_partners.html; tables in ~/SEAAD_aco1_partners_work/results/" \
  || { echo "Render ended with an error -- see $LOG"; exit 1; }
```
